# Acid chloride-based proximity labeling maps dynamic protein neighborhoods

**DOI:** 10.64898/2026.12.14.773933

**Authors:** Jelena Momirov, Shubhashree Pani, Tian Qiu, Kanokpol Aphicho, Rachel Shu Ting Chan, Ryan A. McClure, Bryan C. Dickinson

**Affiliations:** Department of Chemistry, University of Chicago, 5735 S. Ellis Ave., Chicago, IL 60637, USA; Biohub, Chicago, IL 60642, USA

## Abstract

Protein function depends on local neighborhoods that are transient, crowded and destroyed by the cell disruption often required to analyze them. Existing proximity labeling methods either act too slowly to capture minute-scale dynamics or impose oxidative or photochemical stress. Here we introduce BAP-ID (Bioorthogonal Acylating agents for Proximity labeling and IDentification), which pairs a targetable bacterial esterase (BS2) with a masked acid chloride probe. Local enzymatic unmasking generates a short-lived acid chloride that acylates solvent-exposed nucleophiles on nearby proteins within seconds to minutes, without radicals, oxidants or illumination. Genetically encoded, compartment-targeted BS2 resolved the proteomes of intracellular compartments, including the membraneless nucleolus, assigning >97% of nuclear-enriched and 83–89% of nucleolar-enriched proteins correctly. Fusing BS2 to high-affinity binders directed labeling to endogenous HER2 and EGFR without modifying the target cell, resolving their surface neighborhoods and remodeling within minutes of growth factor stimulation or stress response. This revealed stimulus-specific GTPase regulators and surface-exposed histone H1-0 on HER2-positive extracellular vesicles.

---

Protein function depends on local context: receptors assemble into laterally confined neighborhoods at the plasma membrane^1^, intracellular proteins partition into compartments that may be membrane-bound, diffuse or phase-separated^2,3^, and in both settings composition is set by weak, rapidly exchanging associations that shift within seconds to minutes of a stimulus^4–7^. Dysregulation of these neighborhoods contributes to cancer^8^, autoimmunity^9^ and neurological disease^10–12^, yet they are destroyed by the methods that have historically defined compartment composition, each of which begins by taking the compartment apart^13–16^. Proximity labeling instead tags proteins within nanometer-scale distances of a localized catalyst in intact cells^17–23^, but each available chemistry imposes a trade-off. The biotin ligases BioID^24^ and TurboID^25^ require no exogenous reagent but need labeling windows of tens of minutes to hours^26^; APEX2^27–29^ and horseradish peroxidase^30^ reach minute-scale resolution but require an exogenous oxidant and react predominantly with tyrosine; and photocatalytic platforms^31–36^ broaden residue scope and sharpen the labeling radius yet introduce phototoxicity and local redox stress^37–40^, often alongside the dissociation and washes that perturb the glycocalyx and extracellular matrix. What is missing is a chemistry that labels rapidly and locally without imposing oxidative or photochemical stress — a particular concern wherever the pathway under study is itself redox-responsive^41^ — and that is directable to any compartment, membrane-bounded or not (**Supplementary Table 1**).

Masked acid chlorides are an appealing chemical labeling solution for four reasons. They can in principle acylate a broad range of solvent-exposed nucleophiles, extending residue coverage well beyond tyrosine. They are quenched by water on a timescale that confines labeling to a short diffusion distance, so the reactive species is terminated by the aqueous environment itself rather than by an added quencher. Their generation and consumption require no oxidant, radical intermediate or photon, leaving redox-sensitive pathways unperturbed and permitting hydrogen peroxide itself to be used as a stimulus. And they can be delivered as a stable masked precursor, which places spatial control entirely with the unmasking enzyme. We recently established such a system for RNA: a *Bacillus subtilis* esterase (BS2) cleaves a bioorthogonal 1-methylcyclopropyl ester to release a short-lived acid chloride in living cells, labeling proximal RNA^42^. Whether this chemistry is competent for protein labeling, how broadly it modifies protein nucleophiles, and whether it can be directed both to intracellular compartments and to endogenous cell-surface receptors were unknown.

Here we develop BAP-ID (Bioorthogonal Acylating agents for Proximity labeling and IDentification), a two-component chemoenzymatic platform for mapping protein neighborhoods on either side of the plasma membrane. BS2-released acid chlorides acylate lysine, tyrosine, serine, threonine, histidine and cysteine on model proteins *in vitro*, and label subcellular proteomes in live cells within windows of 3 min to 20 sec. Genetically encoded BS2 targeted to the cytosol, nucleoplasm or nucleolus yields compartment-specific proteomes, assigning over 97% of nuclear-enriched and 83-89% of nucleolar-enriched proteins to their annotated location. Fusing BS2 to a high-affinity binder and applying it as a purified protein directs labeling to an endogenous receptor with no genetic modification of the target cell; paired with the cell-impermeable probe AC-6, this resolves the HER2 and EGFR surface neighborhoods and their remodeling within minutes of stimulation with growth factors or hydrogen peroxide, a reactive oxygen species stimulus inaccessible to peroxidase-based labeling. These experiments identify stimulus-specific recruitment of distinct GTPase regulators, a stimulus-dependent association between linker histone H1-0 and HER2, and surface-exposed H1-0 on HER2-positive extracellular vesicles.

## Proximity-dependent protein labeling by BS2-released acid chlorides

To determine whether BAP labeling could be extended to protein substrates (**Fig. 1a**), we first used bovine serum albumin (BSA) as a model substrate to establish that BS2-released acid chlorides are chemically competent to acylate protein nucleophiles in vitro. **AC-2**, an alkyne-bearing masked acid chloride probe, was incubated with BSA in the presence or absence of BS2 (**Fig. 1b**), and labeled proteins were subsequently detected by copper-catalyzed azide-alkyne cycloaddition with a fluorophore. Robust BSA labeling was observed only when both AC-2 and BS2 were present, with minimal background signal in controls (**Fig. 1c**). Dose-response analysis revealed that labeling efficiency increases with AC-2 concentration, indicating that under the tested conditions, labeling is rate-limited by unmasked probe availability rather than enzyme activity (**Supplementary Fig. 1**). In addition to intermolecular labeling of BSA, we observed efficient self-labeling of BS2. To assess whether self-modification compromises catalytic function, we measured BS2 esterase activity following AC-2 treatment. Despite robust self-labeling, BS2 retained full activity after incubation with up to 400 µM AC-2 for 15 minutes, as measured by the unmasking of mCP-Fluorescein (**Supplementary Fig. 2**).

**Figure 1:**
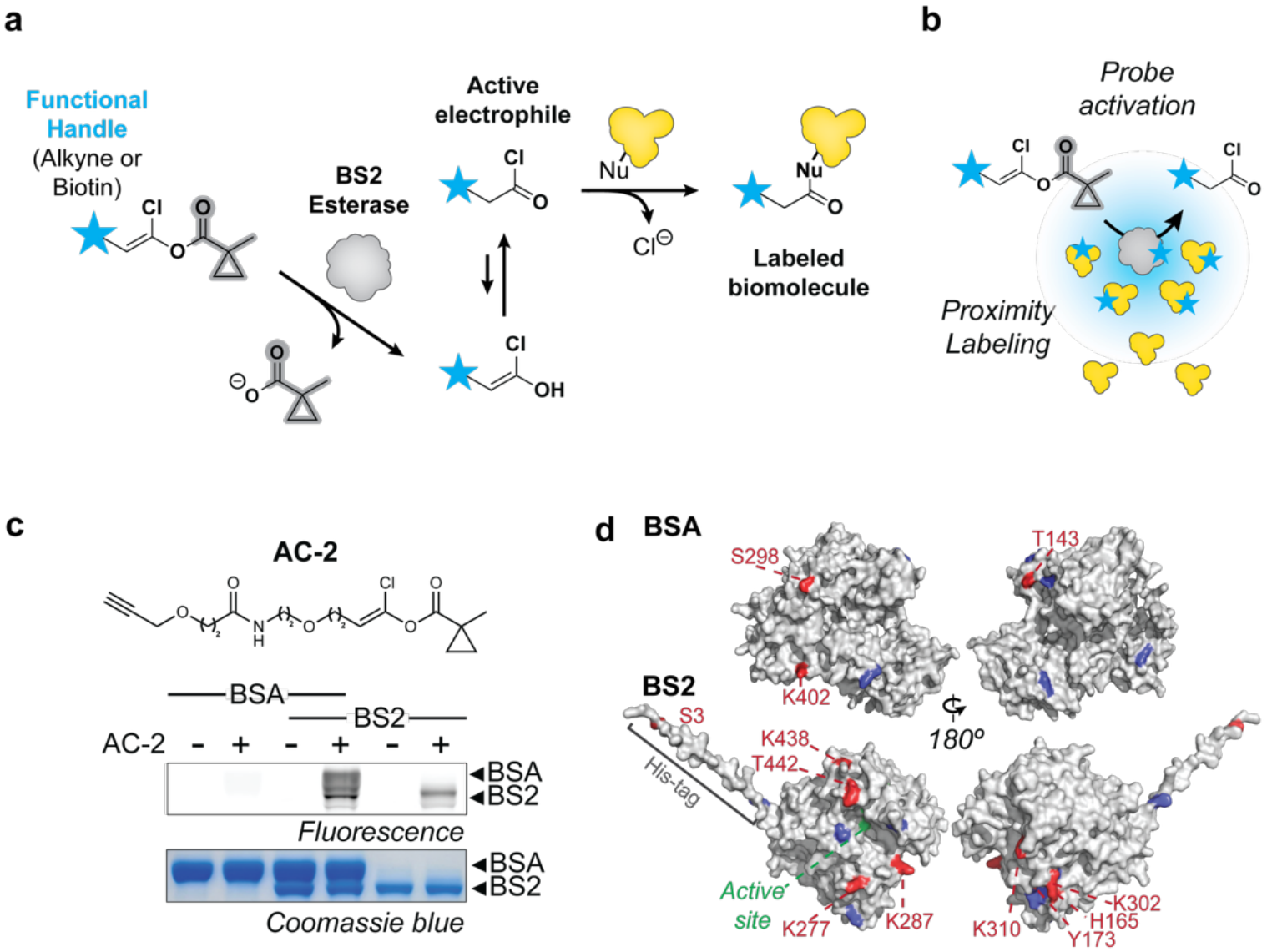
BS2-dependent proximity labelling of proteins by masked acyl chloride probes. **a**, A masked acylating agent containing a bioorthogonal 1-methylcyclopropyl (mCP) ester is selectively unmasked by the BS2 esterase, cleaving the mCP group to generate an enol intermediate, which rapidly tautomerizes to a reactive acyl chloride. This transient acylating species covalently modifies proximal nucleophilic residues on nearby biomolecules, including proteins. The resulting covalent adduct installs a visualization or affinity handle (e.g., biotin), enabling downstream detection, enrichment, and proteomic identification of labeled proteins. **b**, Schematic representation of BS2-mediated *in vitro* protein labeling. Bovine serum albumin (BSA, yellow) is incubated with BS2 (gray) and the alkyne-containing masked acylating probe, AC-2. The acyl chloride covalently modifies both BS2 and BSA. **c**, Enzyme-dependent labeling of BSA by AC-2. BSA (9 µM) is incubated with BS2 (200 nM) and the AC-2 probe (50 µM) in PBS for 5 min at 37 °C. Post-labeling proteins is conjugated to a fluorophore via click chemistry reaction and resolved by SDS-PAGE gel. Fluorescence gel shows labeling, and Coomassie Blue staining shows total protein loading. **d**, AC-2 labeled BSA and BS2 are analyzed by LC-MS/MS to identify probe-labeled sites. Labeling frequencies are mapped onto AlphaFold-predicted structures in gray. Labeled residues detected in ≥3 unique peptides are colored in blue, and the highest-frequency labeling sites (≥10 unique peptides) are further highlighted.

To assess proximity dependence, we varied BSA concentration while holding BS2 and AC-2 concentration constant. Gel loading was normalized to load equal amounts of BSA across all conditions. The average intermolecular distance was calculated from the BSA molar concentration, assuming a uniform random distribution of molecules in solution. Thus, differences in labeling signal reflect changes in labeling efficiency per BSA molecule rather than differences in the total amount of BSA available for labeling. Because protein concentration inversely correlates with average intermolecular distance, which ranged from 130 to 47 nm across the concentrations tested (0.75-15 µM), this experiment provides a tractable proxy for distance dependence. Consistent with a proximity-dependent mechanism, labeling efficiency increased as the average intermolecular distance between BS2 and BSA decreased, with a significant boost in BSA labeling when the intermolecular distance fell below 100 nm (**Supplementary Fig. 3**).

To identify modification sites, we performed LC-MS/MS analysis of AC-2-labeled BSA and BS2 without enrichment for labeled peptides and looked for AC-2 adducts in total protein digests (**Fig. 1d**) Modification-site frequencies by residue type and representative MS/MS spectra for confidently assigned modified peptides are provided in (**Supplementary Table 2** and **Supplementary Fig. 4),** respectively. In an open search against all residues, lysine was the most frequently modified residue, with additional adducts detected on Tyr, Ser, Thr, His, and Cys, consistent with the broad nucleophile reactivity of acid chlorides. Crucially, modification at the BS2 serine active site was detected in only a single peptide fragment, thus assigned a low confidence score. Since the active site serine of a serine hydrolase is highly nucleophilic, it is unsurprising that it reacts with acid-chloride. However, active site acylation generates the native ester intermediate that BS2 evolved to hydrolyze, which is therefore rapidly turned over rather than accumulated as a stable adduct. This offers a plausible explanation for the preserved esterase activity we observe (**Supplementary Fig. 2**), although the low spectral counts preclude firm mechanistic conclusions. A labeled lysine (K287) was also detected near the substrate entry site, highlighting a potentially tunable structural feature for future esterase engineering to enhance labeling efficiency.

### BAP-ID maps intracellular compartment proteomes in live cells

Compartment-targeted BS2 has previously been paired with masked acylating agents to map local RNA populations in transiently transfected HEK293T cells^42^. Because we now found this chemistry also acylates proteins *in vitro* (**Fig. 1**), the same delivery strategy should report on protein neighborhoods, including those of a membraneless organelle. To test this, MDA-MB-231 lines stably expressing BS2 in the cytosol, nucleoplasm, or nucleolus were generated by lentiviral transduction and antibiotic selection, using nuclear export (NES), nuclear localization (NLS), and NIK-derived nucleolar targeting (NIK3x) signals, respectively (**Fig. 2a**). Confocal imaging confirmed that a 3 min treatment with 100 µM AC-2 produced compartment-specific labeling that co-localized with BS2 in each line (**Fig. 2b**).

**Figure 2:**
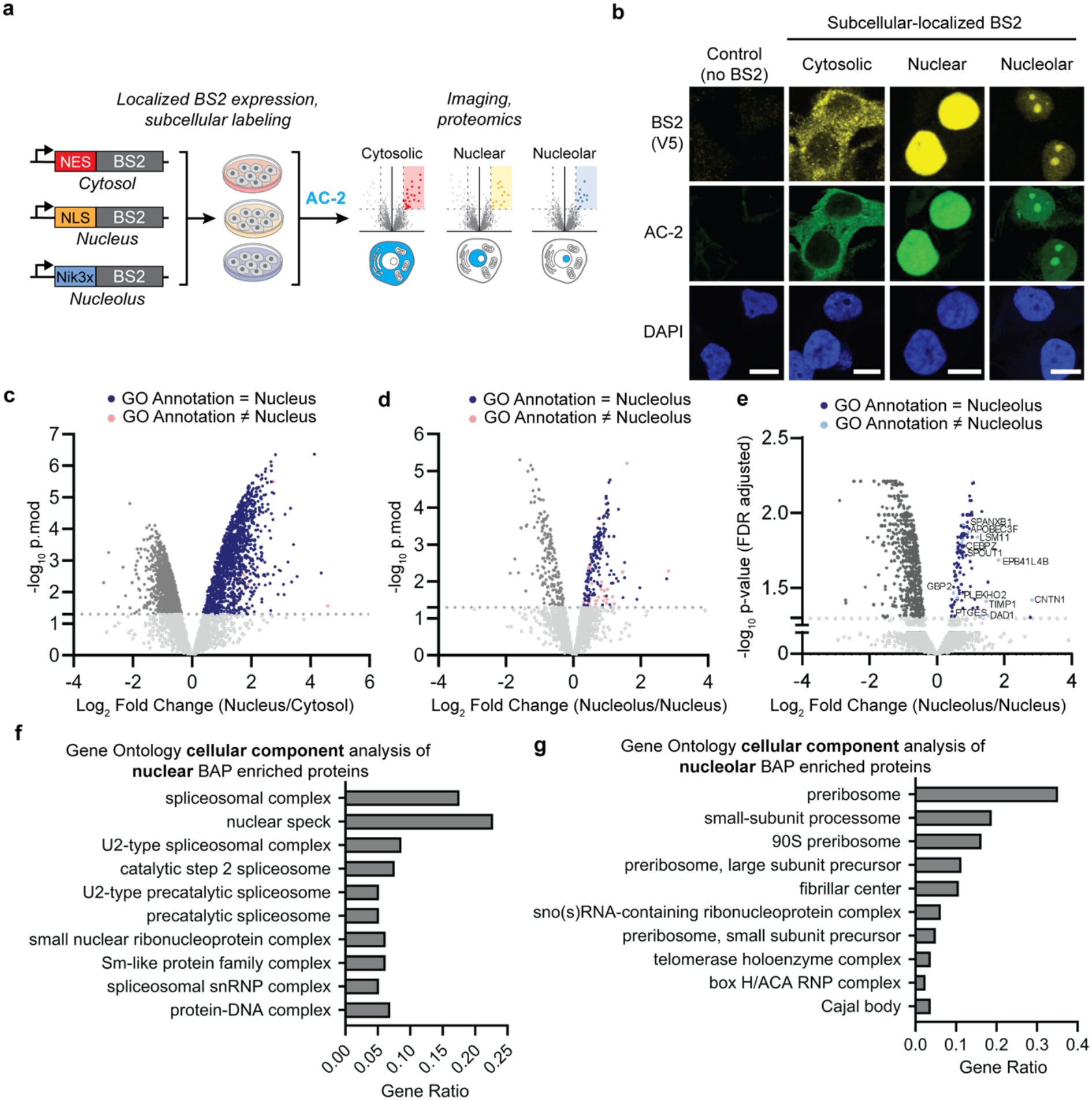
Intracellular BAP-ID maps subcellular proteomes of different cellular compartments. **a**, Schematic workflow of the BAP labeling intracellularly **b,** Confocal microscopy showing BS2 colocalized AC-2 labeling in the cytosol (NES), nucleus (NLS), and nucleolus (Nik3x) in MDA-MB-231 cells stably expressing BS2 in different cellular compartments. 100 µM AC-2 was treated for 3 min before fixation. BS2 expression was visualized with V5 antibody; labeling activity was visualized after click reaction with azide-Alexa488. DAPI is a nuclear marker. The scale bar represents 10 µmA. **c**, Volcano plot showing BAP-ID nuclear-enriched proteins relative to cytosol, with cut-offs of |log_2_(fold change) | > 0 and moderated p value < 0.05. **d-e**. Volcano plot showing BAP-ID nucleolar-enriched proteins relative to nucleus, after filtering background proteins, log_2_fold change (NucleolarBS2 - no BS2) > 0.9. The cut-offs of |log_2_(fold change) | > 0. **d**, y-axis is moderated p-value, cutoff is < 0.05. **e,** y-axis is false discovery rate adjusted p-value, cutoff is < 0.05. **f-g**. Gene Ontology cellular component analysis of **f**, nuclear (negatively enriched) and **g**, nucleolar (positively enriched) and proteins in volcano plot **d**. Top 10 terms with the lowest adj. p-value are plotted, all p.adj < 0.05.

To identify the labeled proteome of each compartment, cells were treated with 100 µM AC-2 for 3 min, lysed, conjugated to biotin by copper-catalyzed azide-alkyne cycloaddition, and enriched on streptavidin beads before label-free quantitative LC-MS/MS. Comparing nuclear with cytosolic BAP-ID enriched 1,475 proteins, 1,444 of which carry an annotated nuclear localization^43,44^, corresponding to over 97% specificity for nuclear BAP-ID (**Fig. 2c**). Resolving the nucleolus, a membraneless subcompartment of the nucleus, was a more demanding test. Because the nucleolus occupies a small fraction of the nuclear volume, background hydrolysis of AC-2^45^ contributes proportionally more signal, so enriched proteins were first filtered against a no-BS2 control (log2 fold change [nucleolar BS2 - no BS2] > 0.9). With this filter, 189 proteins were enriched by nucleolar over nuclear BS2, 156 of which (83%) are annotated nucleolar proteins. A more stringent FDR-adjusted threshold raised specificity to 89% (99 of 111 enriched proteins annotated nucleolar), at the cost of roughly 30% of the enriched set (**Fig. 2d**).

Gene Ontology analysis of the nucleolar- and nuclear-enriched sets recovered the expected separation across cellular component, molecular function, and biological process terms (**Supplementary Fig. 5**). For context, reported nucleolar specificities for BioID-MS, APEX2-MS, and µMAP-MS range from 25% to 70%, with 49–160 enriched proteins^36,46^; we note that these published values are not matched to ours for cell line, enrichment workflow, or statistical treatment, and that our nucleolar comparison required background filtering, so this context is indicative rather than a head-to-head benchmark. Together, these data show that a single acid-chloride chemistry, directed by genetically encoded BS2, resolves nested intracellular compartments down to a membranelles organelle without radical intermediates or oxidant supplementation, established the BAP-ID workflow.

### Development of AC-6 for extracellular BAP-ID

Having established BAP-ID *in vitro* and in intracellular compartments, we next sought to advance the platform for extracellular protein proximity labeling in living cells. To this end, we synthesized a second-generation probe, **AC-6**, in which a biotin moiety is covalently tethered to the masked acid chloride probe (**Fig. 3a**), enabling direct streptavidin-based enrichment. *In vitro* labeling of BSA showed that AC-6 is efficiently unmasked by BS2 and yields slightly higher apparent biotinylation than AC-2 under matched conditions (**Supplementary Fig. 6**); we note that this comparison is confounded by the different detection chemistries used for the two probes. Consistent with the well-established membrane impermeability of biotin-conjugated probes ^47^, **AC-6** exhibited markedly reduced cell permeability relative to **AC-2** in live HEK293T cells expressing cytosolic BS2 (**Supplementary Fig. 7**). Importantly, this impermeability is advantageous for extracellular surface labeling, as it restricts probe access to the cell exterior and thereby minimizes background from intracellular labeling.

**Figure 3:**
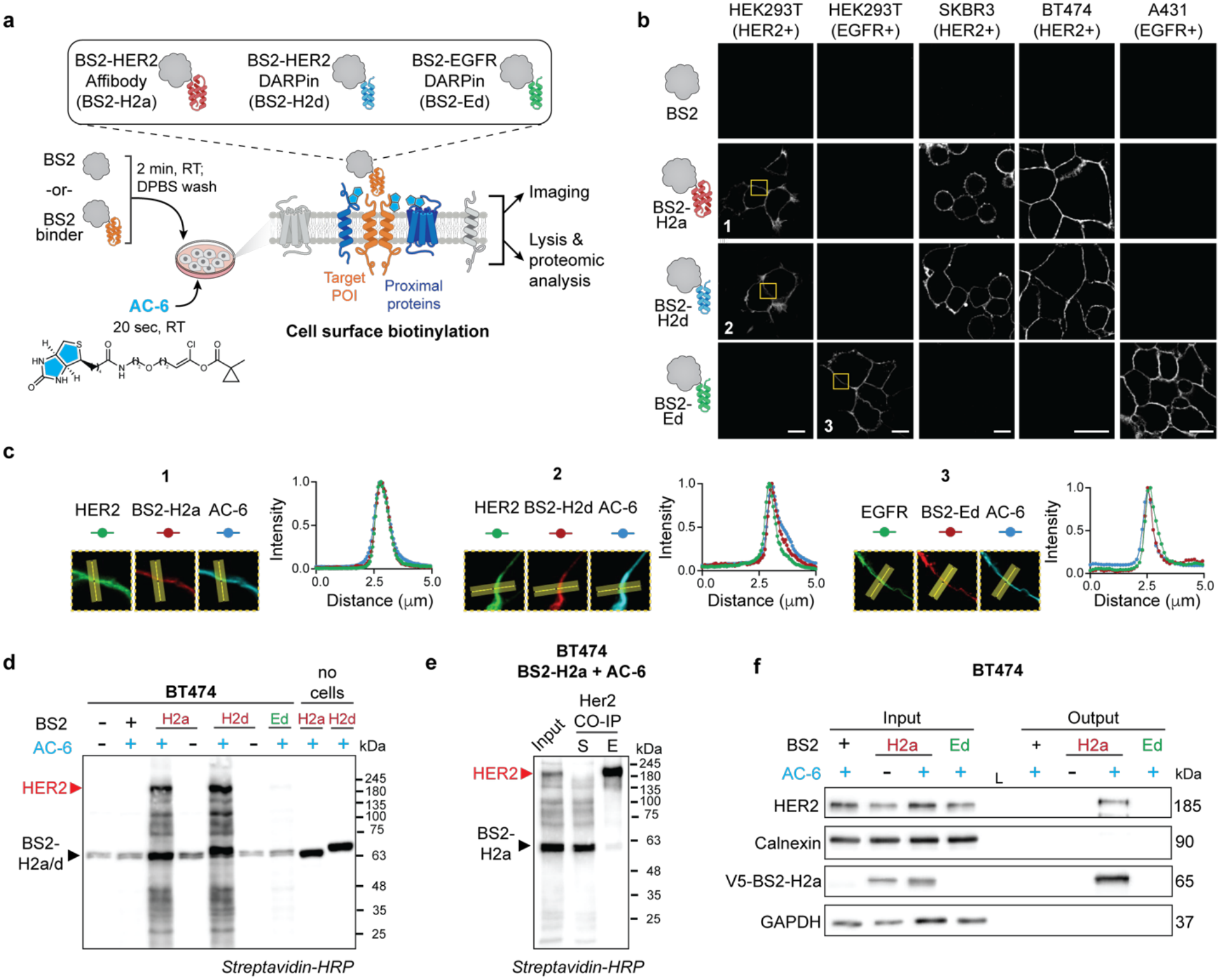
A modular BAP labeling platform for targeting and labeling the cell surfaceome. **a**, Schematic workflow of the BAP labeling on extracellular surface. Modular BS2-POI-binder fusions achieve targeted surface localization followed by proximity-dependent labeling with AC-6 probe. **b**, BAP-labeling with multiple BS2-binders (HER2-affibody: H2a, HER2-DARPin: H2d, and EGFR-DARPin: Ed) and cell lines (HEK293T, SKBR3, BT474, and A431). 200 nM of BS2-binders was incubated on cells for 2 min, followed by 50 µM AC-6 probe labeling for 20 s. BS2 localization and probe labeling were visualized with immunofluorescence imaging with V5 and Streptavidin-647 antibody, respectively. Additional analysis is shown in **Figs. S10-12, S14-25**. **c**, High-resolution line plots show target POI in green, BS2-binder fusion in red, and AC-6 labeling in cyan. Zoomed in regions from the Fig. 2b represent 3 different binders (annotated 1-3). Additional analysis is shown in **Figs. S26-30**. **d**, Streptavidin-Western blot showing BAP-labeling with 200 nM BS2-binders and 50 µM AC-6 in BT474. *In vitro* AC-6 labeled BS2-H2a and BS2-H2d were added to the right lanes for size reference. **e**, Streptavidin-Western blot of HER2 Immunoprecipitated BAP-labeled BT474 lysates. BT474 cells were labeled with 200 nM BS2-H2a and 50 µM AC-6, followed by HER2 pull-down from the labeled lysates. Lane ‘S’ shows supernatant, and lane ‘E’ shows eluate of HER2 IP. **f**, Western-blot showing streptavidin immunoprecipitation of BAP-labelled BT474 cell lysates. Abbreviations: H2a= HER2-affibody; H2d= HER2-DARPin; Ed= EGFR-DARPin; L= molecular weight ladder.

### Cell surface labeling with BAP-ID

To extend AC-6 labeling to the cell surface, a panel of BS2 fusions was engineered in which modular targeting domains ("binders") direct the enzyme to defined extracellular epitopes: two against HER2 (HER2-affibody, H2a^48^; HER2-DARPin, H2d^49^) and one against EGFR (EGFR-DARPin, Ed^49^) (**Supplementary Fig. 8a**). All fusions were purified from E. coli in high yield (∼8–10 mg per 500 mL culture) (**Supplementary Fig. 8b**) and retained esterase activity in a fluorogenic coumarin assay (**Supplementary Fig. 9**), indicating that BS2 tolerates fusion to a targeting domain. A 2 min incubation of HER2-expressing HEK293T cells with BS2-H2a, a single wash, and 20 s of AC-6 produced robust surface biotinylation that required both the HER2 binder and HER2 expression. The fusion itself was detected at the surface by its V5 tag and co-localized with the biotin signal **(Supplementary Fig. 10-12).** One versus three washes gave comparable total biotinylation, indicating that bulk non-specific BS2 adsorption is limited (**Supplementary Fig. 13**).

Applying the same 2 min / 20 s protocol across cell systems established target selectivity. In HEK293T cells transiently expressing HER2 or EGFR, HER2-targeted fusions labeled only HER2⁺ cells and EGFR-targeted fusions only EGFR⁺ cells (**Fig. 3b; Supplementary Fig. 10-12, 14-16**). Receptor-specific labeling, with the full set of binder- and receptor-dependence controls, was likewise observed in cancer lines expressing these receptors endogenously: SKBR3 and BT474 (HER2-overexpressing breast cancer) and A431 (EGFR-overexpressing squamous carcinoma) (**Supplementary Fig. 17-25**).

To assess spatial confinement, we examined the co-localization of receptor (POI) signal, BS2-binder localization, and AC-6 biotinylation by confocal microscopy. In both exogenous and endogenous HER2-expressing cells, all three signals were tightly co-localized at the plasma membrane (**Fig. 3c, Supplementary Fig. 26-29**), consistent with the short diffusion radius expected for the acid chloride intermediate. An equivalent pattern of membrane-restricted, three-channel co-localization was observed for EGFR-targeted BS2 labeling **(Supplementary Fig. 30**).

To benchmark BAP-ID against orthogonal extracellular proximity-labeling methods, we compared it with commercially available trastuzumab-HRP for side-by-side comparison of BS2- and HRP-mediated labeling. Cells were labeled either by incubation with trastuzumab-HRP and subsequent addition of biotin-tyramide and H_2_O_2_, or by the BAP-ID workflow described above. Quantification of surface biotinylation across all acquired fields showed ∼1.9-fold higher signal with BAP-ID than with the HRP-based approach (**Supplementary Fig. 31-32**). Streptavidin western blot analysis compared the two workflows across a range of probe concentrations; signal with 5 µM AC-6 was lower than that produced by 500 µM biotin-tyramide under HRP conditions and increasing AC-6 to 50 µM yielded additional signal (**Supplementary Fig. 33**). Having established the efficiency and target-dependence of BAP-ID cell-surface labeling, we next sought to characterize its selectivity and generalizability.

### The target receptor and BS2 are the predominant substrates of BAP-ID labeling

To characterize the labeling specificity of BAP-ID in endogenous receptor-expressing systems, we performed streptavidin blotting, immunoprecipitation, and streptavidin pull-down analyses following cell-surface labeling. In BT474 cells treated with HER2-targeted BS2 fusions, either BS2-H2a or BS2-H2d, followed by AC-6 treatment, streptavidin blotting revealed a pattern of discrete biotinylated bands (**Fig. 3d**). The most intense band corresponded to the BS2 fusion protein itself, consistent with the efficient self-labeling observed *in vitro*, while the second most prominent band was size equivalent to HER2. Additional lower-intensity bands likely represent proteins residing proximal to HER2 at the plasma membrane. To confirm the identity of the second most labeled band, HER2 was immunoprecipitated from labeled lysates using Protein A Dynabeads conjugated to anti-HER2 antibodies. Streptavidin blotting of the resulting fractions showed efficient depletion of this band from the supernatant and its selective enrichment in the bead-bound fraction (**Fig. 3e**), confirming HER2 as one of the primary biotinylation target.

To further assess labeling selectivity, streptavidin pull-down was performed on labeled BT474 lysates. Selective enrichment of HER2 and BS2 was observed in the AC-6-treated condition, while abundant intracellular proteins (including calnexin and GAPDH) were not enriched (**Fig. 3f**), confirming that labeling is confined to the cell surface rather than reflecting nonspecific intracellular biotinylation. Equivalent results were obtained in SKBR3 cells, where HER2 again emerged as the predominantly labeled species alongside BS2 **(Supplementary Fig. 34-35**). To evaluate generalizability across receptor targets, we applied BAP-ID to EGFR-overexpressing A431 cells using an EGFR-targeted DARPin fusion (BS2-Ed), which produced robust surface biotinylation (Supplementary Fig. 36-37) Collectively, these data establish BAP-ID as a proximity-restricted cell-surface labeling platform that selectively enriches targeted receptors across diverse cellular contexts without requiring genetic manipulation of the target cell

### BAP-ID enables proteomic mapping of the HER2-associated surfaceome

To evaluate the capacity of BAP-ID to enable unbiased proteomic profiling of the HER2 microenvironment, we performed *in situ* labeling in BT474 cells followed by streptavidin enrichment and quantitative mass spectrometry (**Fig. 4a**). As a pilot study to distinguish specific labeling from background, we employed stable isotope dimethyl labeling to compare BS2-H2a and BS2-only control conditions. Efficient and selective biotinylation was confirmed in BS2-H2a-treated samples relative to the BS2 control (**Supplementary Fig. 38**). Proteomic intensity values were median centered across three biological replicates and normalized across experimental conditions before analysis. Across all samples, 947 proteins were detected and stratified into four categories based on quantification frequency (**Supplementary Fig. 39**): (i) 260 proteins quantified in all six samples; (ii) 143 proteins detected exclusively across all three BS2-H2a replicates; (iii) 47 proteins detected exclusively across all three BS2 control replicates; and (iv) 497 proteins with missing intensity values in at least one sample. Proteins in each category were cross-referenced against BioGRID ^50^ for reported HER2 interactions and subjected to Gene Ontology (GO) analysis to assess subcellular localization, biological processes, and molecular functions. Notably, HER3, a well-established HER2 co-receptor, was among the 143 BS2-H2a-exclusive proteins, together with 27 additional known HER2 interactors, and 125 of these 143 proteins (87%) were annotated as membrane-associated (**Supplementary Fig. 39**). GO analysis confirmed the expected enrichment of cell-surface and extracellular annotations among these hits (**Supplementary Fig. 40**). Some low-abundant known HER2 interactors, including EGFR, were quantified in only two of three BS2-H2a replicates and were therefore classified in the miscellaneous group of 497 proteins. Seven of the 47 proteins detected only in BS2 control samples carry prior HER2 interaction annotations; all are annotated as intracellular, consistent with background capture, although detection in controls alone places an upper bound on sensitivity for low-abundance interactors.

**Figure 4:**
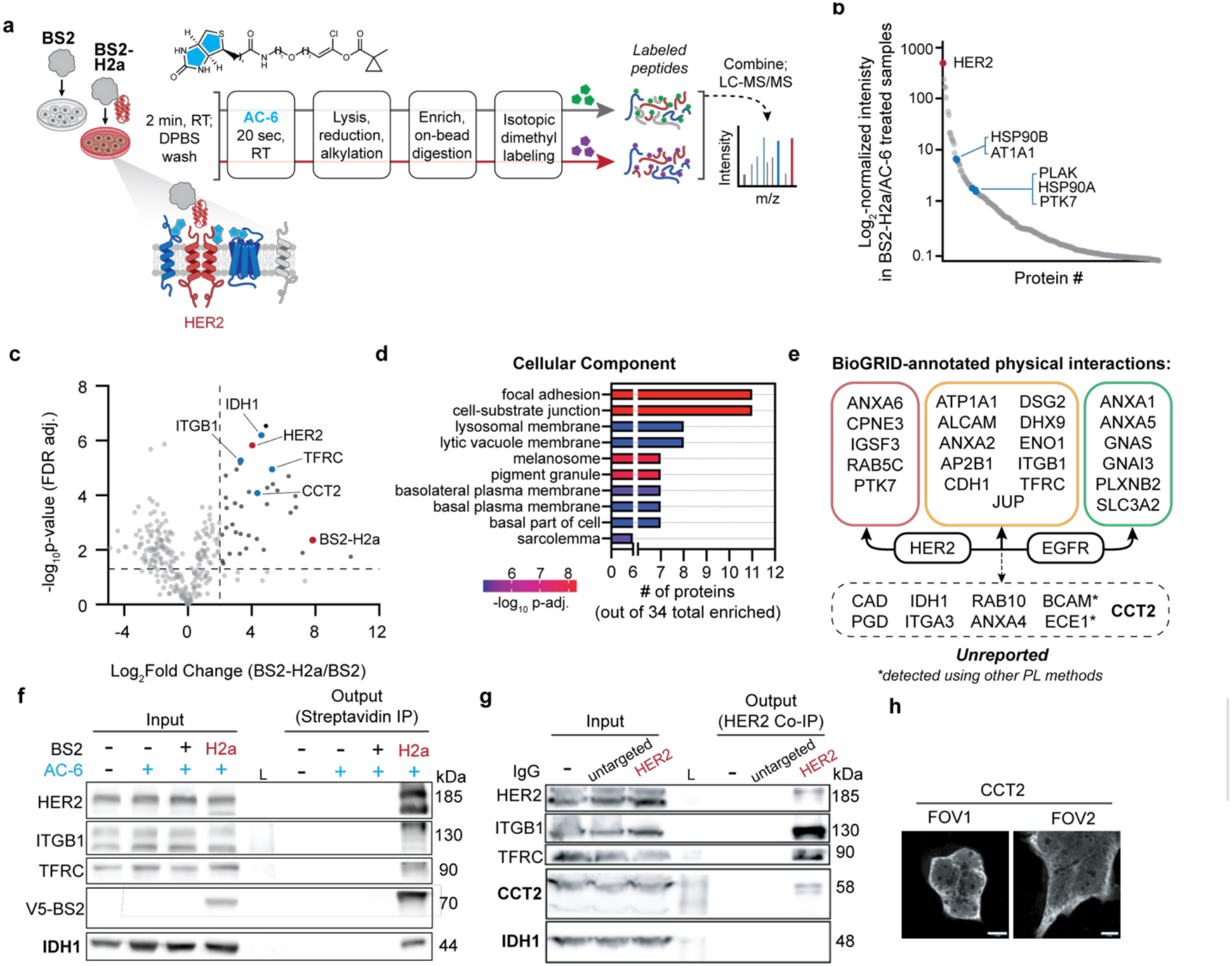
BAP-ID enables proteomic mapping of the HER2-associated surfaceome. **a**, BAP-ID workflow for mapping the HER2-associated neighborhood. **b**, Waterfall analysis of average median-normalized LC-MS/MS intensities for BS2-H2a and AC-6 labeled samples. Known HER2 physical interactors from BioGRID are highlighted in blue. **c**, Volcano plot of BAP-ID enriched proteins detected across all samples (n=3 each for BS2 and BS2-H2a labeled samples). Cut-offs represent P<0.05, fold change ≥4. Unique peptide count >1. **d**, Top 10 Gene-Ontology Cellular components (GOCC) based on p-values of 34 enriched HER2 neighborhood proteins are shown. **e**, Categorization of 34 BAP-ID enriched proteins based on BioGRID annotations. Proteins in the red box represent HER2 physical interactors, the yellow box represents interactors shared by HER2 and EGFR, and the green box represents EGFR interactors. Proteins marked with * are detected in other HER2 proximity labeling datasets. **f**, Western-blot showing streptavidin immunoprecipitation of BAP-labelled BT474 cell lysates, blotted for proteins shown on the left. Abbreviations: H2a = BS2 fused to HER2-affibody; L = molecular weight ladder. **g**, HER2 co-immunoprecipitation (co-IP) of BT474 cell lysates. Normal rabbit IgG was added as a control, shown in the 2nd and the 6th lane. L = molecular weight ladder. **h**, Confocal immunofluorescence imaging of CCT2 in BT474 cells, showing putative membrane localization. Scale bars on the bottom right show 10 µm.

For differential enrichment analysis, the dataset was filtered to proteins quantified across all six samples, yielding 260 high-confidence proteins for comparative analysis. Following normalization, HER2 emerged as the most abundantly detected protein in BS2-H2a samples and ranked highest among known HER2 interactors in waterfall analysis (**Fig. 4b**). Volcano plot analysis identified 34 significantly enriched proteins (unique peptide count >1, P <0.05, fold change ≥4) (**Fig. 4c**) and GO analysis confirmed the expected enrichment of cell-surface and extracellular annotations among these hits (**Fig. 4d, Supplementary Fig. 41**). Comparison with published HER2 proximity-labeling datasets ^35,51,52^ (**Supplementary Fig. 42**) revealed that BAP-ID yielded a higher proportion of membrane- and extracellular vesicle-associated proteins relative to intracellular proteins according to GO, UniProt and Surfy datasets (**Supplementary Fig. 43**), as well as greater overlap with annotated HER2 interactors (**Supplementary Fig. 44**).

BioGRID ^50^ analysis indicated that 5 of the 34 enriched proteins have documented physical interactions with HER2, while an additional 11 interact with both HER2 and EGFR, and 6 are established EGFR interactors that may influence HER2 association through receptor heterodimerization ^53–55^ (**Fig. 4d**). To validate a subset of previously unreported hits, we performed streptavidin pull-down and HER2 co-immunoprecipitation (co-IP). ITGB1 has been previously validated to have physical association with HER2 ^56^ which was reflected in our co-IP data **(Fig. 4e)**. While TFRC-HER2 physical interaction has not been reported, we were able to pull down TFRC in BT474 cells via HER2 co-IP **(Fig. 4e)**. IDH1 was recovered by streptavidin pull-down but not by HER2 co-IP, suggesting proximity without strong physical interaction or the HER2 antibody interfering with the protein-protein interaction. Among the 9 enriched proteins with no prior HER2 or EGFR interaction annotation, BCAM and ECE1 have appeared in other HER2 proximity-labeling datasets ^51^, lending independent support to their identification. Although ANXA4 and ITGA3 have not been previously reported as HER2 interactors, their recovery is consistent with the established presence of annexin and integrin family members in HER2- and EGFR-associated interactomes. CCT2 and RAB10, while lacking direct HER2 interaction annotations, have genetic links to EGFR signaling via effects on RTK-dependent survival ^50^. CCT2 is canonically cytosolic, functioning both as a subunit of the T-complex protein Ring (TRiC) chaperonin and as an intracellular aggrephagy receptor^57^; its recovery here was therefore unexpected. Consistent with an extracellular role, CCT2 was recovered by HER2 co-IP, and its surface localization in BT474 cells was confirmed by immunofluorescence imaging (**Fig. 4f-h, Supplementary Fig. 45**), consistent with a surface-accessible CCT2 pool in BT474 cells; whether this pool is functionally linked to HER2 remains to be determined.

### BAP-ID enables proteomic mapping of the EGFR-associated surfaceome

To further explore the general application of BAP-ID platform, we profiled the EGFR-associated cell-surface proteome in A431 cells with a label-free quantitative (LFQ) proteomics strategy **(Fig. 5a).** LFQ methods reduced the required starting material and minimized sample handling steps while providing enhanced sensitivity and quantitative dynamic range relative to the isotope-labeling approach used for HER2. Before the proteomics run, efficient and selective biotinylation was confirmed in BS2-Ed-treated samples relative to the BS2 control (**Supplementary Fig. 46**). Following this validation, across all eight samples (four BS2-Ed-treated and four BS2 control), 3,206 proteins were consistently detected. Satisfyingly, EGFR emerged as one of the most abundantly detected protein in BS2-Ed samples and ranked highest among known EGFR interactors in waterfall analysis (**Fig. 5b**), suggesting that the LFQ proteomics is compatible with BAP-ID platform. Volcano plot analysis identified 181 significantly enriched proteins (unique peptide count >1, P <0.01, fold change ≥5.6), of which 169 were annotated as membrane-associated (**Fig. 5c**). The remaining 2,673 proteins, of which 1,353 were also membrane-associated, were classified as background (**Supplementary Fig. 47**). To validate a subset of proteomics hits, we performed streptavidin pull-down. ITGB1 ^58^, TFRC ^59^, and CD44 ^60^ have all been previously validated by Co-IP, supporting their physical association with EGFR **(Supplementary Fig. 48)**.

**Figure 5.**
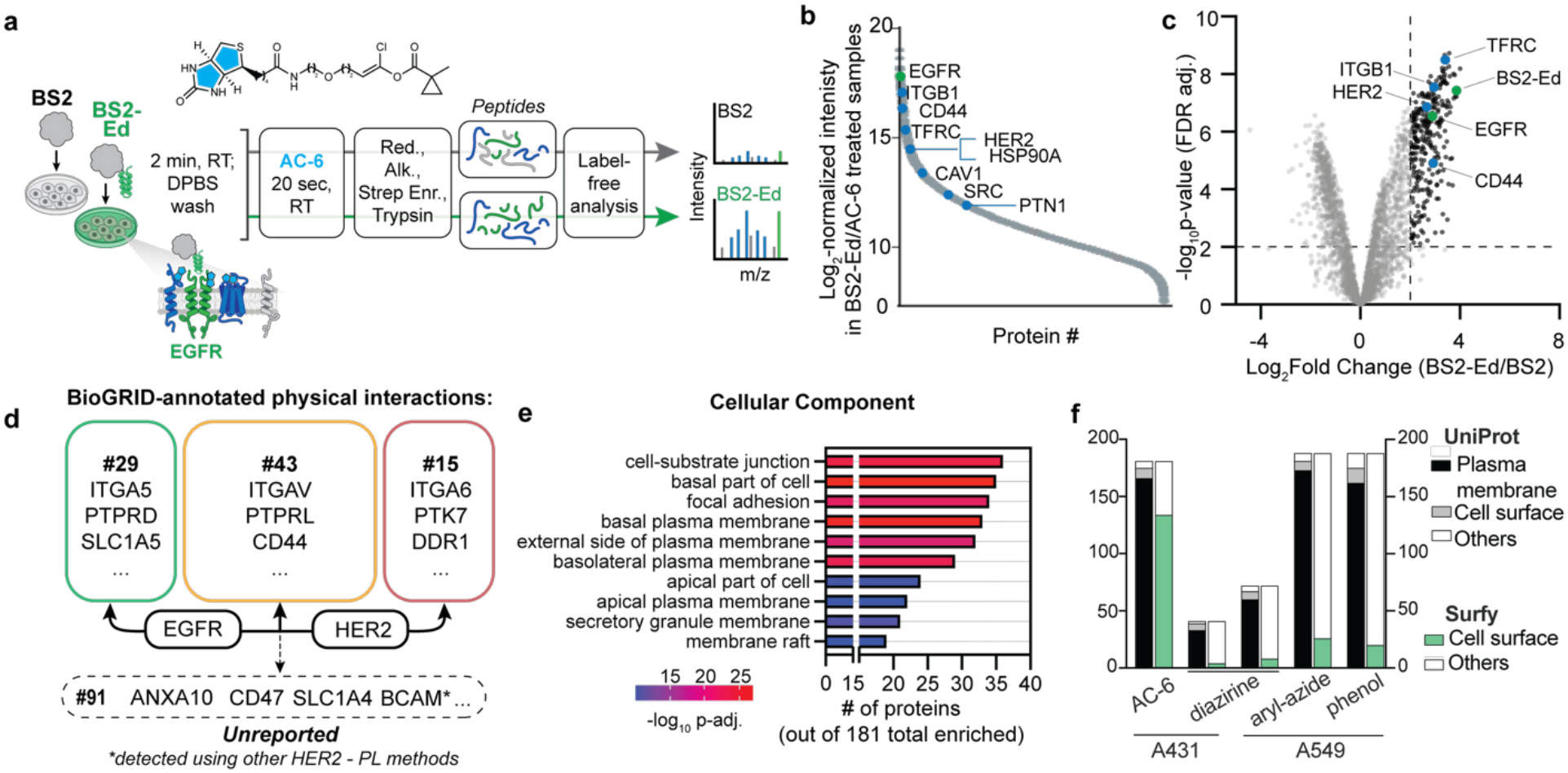
BAP-ID enables proteomic mapping of the EGFR-associated surfaceome. **a**, BAP-ID workflow for mapping in EGFR neighborhood in A431 cells, highlighting label-free quantitative (LFQ) proteomics strategy. **b**, Waterfall analysis of LC-MS/MS median-normalized intensities obtained in BS2-Ed and AC-6 treated samples. Proteins highlighted in blue are BioGRID-annotated EGFR interactors. **c**, Volcano plot analysis of 3206 consistently detected proteins in the EGFR neighborhood in A431 cells. 181 significantly enriched hits (cut off: P<0.01, fold change ≥5.6). Unique peptide count >1, n=4 each for BS2 and BS2-Ed labelled samples. **d**, Categorization of all 181 enriched EGFR neighborhood proteins based on BioGRID annotation of physical interactors of EGFR and HER2. The green box denotes EGFR interactors; the yellow box shows interactors shared by HER2 and EGFR and the red box shows interactors of HER2. Proteins marked with * are detected in other HER2 proximity labeling datasets. **e**, Top 10 cellular components of Gene Ontology (GOCC) based on p-values of 181 enriched proteins in the EGFR neighborhood in A431 cells. **f**, Comparison of proteins identified in our dataset and published MultiMap datasets, categorized by cellular localization as plasma membrane, cell surface, extracellular, or other intracellular proteins (including cytosolic and mitochondrial proteins). Localization annotations were assigned using UniProt and Surfy in A431 and A549 cells. MultiMap probes included diazirine-biotin, aryl azide-biotin, and phenol-biotin.

Enriched proteins were cross-referenced against BioGRID to assess prior receptor interaction annotations: 29 had documented physical interactions with EGFR, 15 with HER2, and 43 with both receptors. The remaining 91 of 181 enriched proteins lacked any prior annotation for interaction with either receptor (**Fig. 5d**), representing candidates for novel components of the EGFR surface microenvironment.

GO analysis of the 181 enriched proteins confirmed the expected extracellular localization, receptor activity, and protein-binding annotations (**Fig. 5e, Supplementary Fig. 49**). Comparison with published EGFR proximity-labeling datasets ^33^ revealed that BAP-ID yielded a higher proportion of membrane- and extracellular vesicle-associated proteins relative to intracellular proteins (**Fig. 5f, Supplementary Fig. 50**), consistent with the surface-restricted labeling activity of AC-6. Notably, the BAP-ID EGFR dataset showed the greatest overlap with curated EGFR interactors in BioGRID among all compared datasets (**Supplementary Fig. 51**), providing independent support for the high fidelity and labeling efficiency of the BS2/AC-6 platform. Comparing datasets generated by different proximity-labeling technologies (**Supplementary Fig. 52**) revealed limited overlap. Differences in labeling chemistry, reactive intermediate lifetime, and substrate preference are expected to contribute, but method-specific false discovery cannot be excluded.

### Time-resolved proximity labeling captures dynamic remodeling of the HER2 neighborhood

A key advantage of BAP-ID is its rapid labeling kinetics, enabling covalent capture of cell-surface protein neighborhoods within seconds of stimulus application. To investigate stimulus-dependent remodeling of the HER2-associated surface proteome, we employed an A431 cell line engineered for stable HER2 overexpression on a backdrop of high endogenous EGFR expression **(Supplementary Fig. 53-54)**. This dual-receptor model allowed us to follow ligand-induced changes in the HER2 surface neighborhood downstream of EGFR activation (**Fig. 6a**); we note that this reports on the HER2 neighborhood, which overlaps with but is not identical to that of EGFR. In the basal state, BAP-ID identified 157 HER2-proximal proteins, 98% of which were annotated as cell-surface proteins, including established HER2-associated proteins such as EGFR, CD44, ATP1A1, EPHA2, TFRC, and PRNP ^50^ (**Supplementary Fig. 55**). Consistent with known HER2-EGFR heterodimerization ^53–55^, 71.5% of the HER2 neighborhood proteome overlapped with the EGFR-associated surfaceome obtained using BS2-Ed in parental A431 cells (**Supplementary Fig. 56**). The substantial overlap between the A431 and A431-HER2 surfaceomes indicates that HER2 overexpression did not grossly remodel the plasma membrane proteome. We note that high overlap between receptor neighborhoods in the same cell line is also expected from the shared surface environment, and we therefore interpret enrichment relative to the binder-free BS2 control rather than overlap alone.

**Figure 6:**
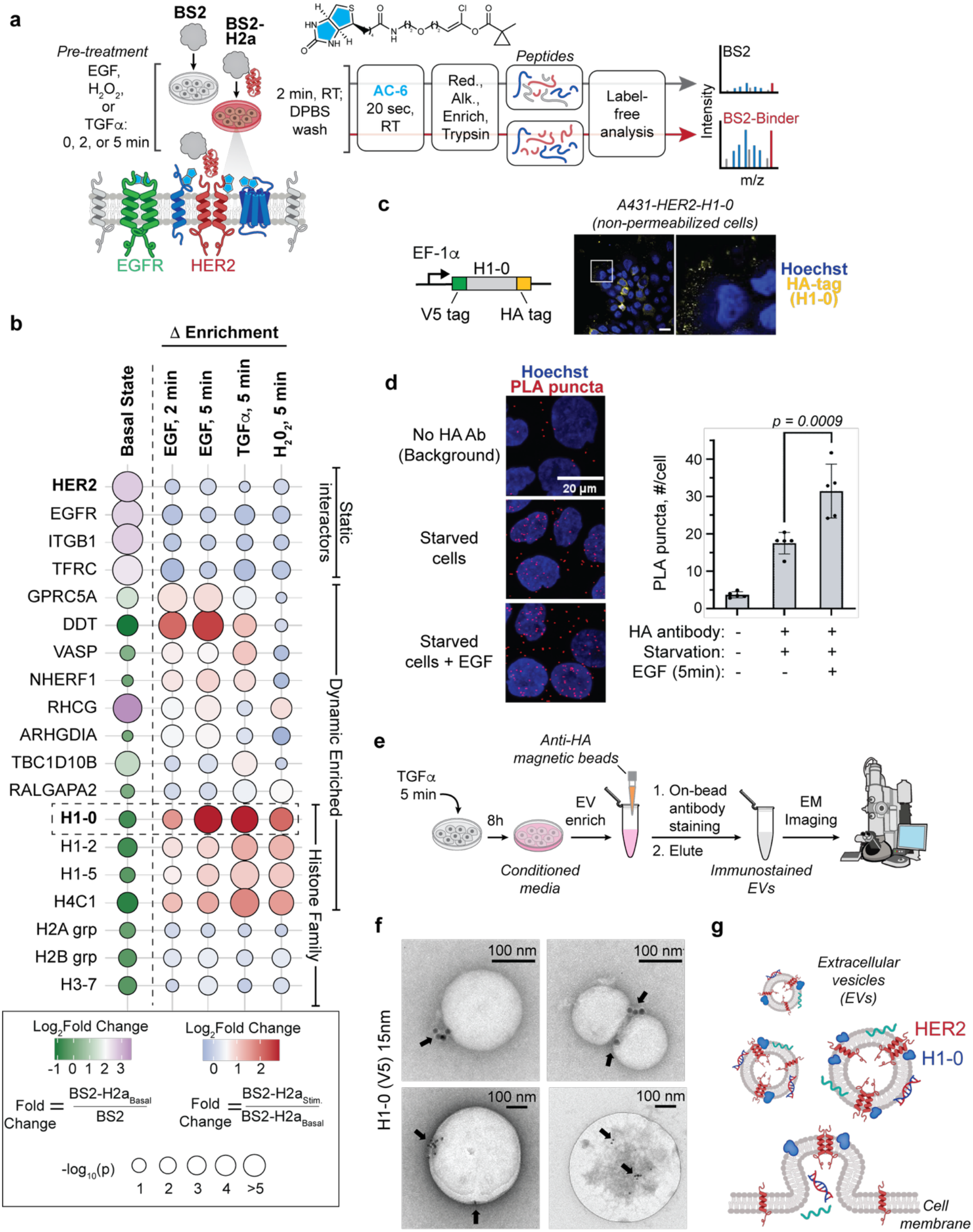
Time-resolved proximity labeling captures dynamic remodeling of the HER2 neighborhood. **a**, BAP-ID workflow for identifying dynamic changes in HER2-EGFR neighborhood post stimulation with growth factors or H_2_O_2_. **b**, the bubble plot distinguishes between “basal state” and “dynamic hits.” The basal state represents a comparison between unstimulated negative control samples (BS2-only) and unstimulated positive control samples (BS2-H2a). Dynamic hits are defined as proteins that show significant changes upon stimulation (EGF, TGFɑ, or H_2_O_2_) relative to unstimulated cell surface conditions, with all samples treated with BS2-H2a. Hits were selected using thresholds of P < 0.05 and a fold change ≥ 1.5 across all conditions. **c,** Schematic of the lentiviral construct used in A431-HER2-H1-0 cells to stably express dual-tagged H1-0. Immunofluorescence imaging of HA-tagged H1-0 in non-permeabilized A431-HER2-H1-0 cells following 5 minutes EGF stimulation. Images represent a single z-plane. Scale bar corresponds to 20 µm. The boxed region shows the area of interest with a corresponding zoomed-in view to the right. **d**, Proximity-Ligation Assay (PLA) measuring HER2 and H1-0 (HA-tag) proximity in A431 cells stably expressing HER2. Red puncta represent PLA signal. HA antibody was omitted for the background control. Cells were starved for 16 hours followed by 5 minutes EGF stimulation prior to fixation and subsequent PLA. Hoechst is a nuclear marker. Scale bar shows 20 µm. The graph on the right shows quantification of PLA puncta. **e**, Schematic workflow of H1-0+ extracellular-vesicle (EV) isolation from A431-HER2 cells stably expressing HA and V5-tagged H10 and immunostaining. **f**. Transmission Electron Microscopy (TEM) images of immuno-gold labelled extracellular vesicles. H1-0 (V5) were tagged with 15 nm gold nanoparticles. **g,** Schematic representation of extracellular vesicles providing a shared neighborhood for HER2 and H1-0.

The primary ligands of EGFR, Epidermal Growth Factor (EGF) and Transforming Growth Factor-alpha (TGFα), are key drivers of tumor growth, survival, and metastasis in several EGFR-associated cancers ^61^. To capture dynamic remodeling, cells were stimulated with growth factors EGF, TGFα, or H_2_O_2_ (a ROS stimulus and byproduct of EGFR signaling) ^62^, and BAP labeling was performed after 2 or 5 minutes of stimulation. Importantly, neither growth factor stimulation nor oxidative stress perturbed proximity-dependent surface biotin labeling, as assessed by immunofluorescence **(Supplementary Fig. 57)**. Consistent with this, efficient and selective biotinylation in BS2-H2a-treated samples relative to the BS2 control was further confirmed by streptavidin blotting across all stimulation conditions **(Supplementary Fig. 58)**. Functional EGFR activation was confirmed by robust ERK phosphorylation following ligand treatment and trace levels of pERK after H_2_O_2_ treatment, a known activator of EGFR^63,64^ (**Supplementary Fig. 59**). Dynamic hits were defined as proteins significantly enriched relative to both the unstimulated HER2 baseline and the BS2-only background control (unique peptide count > 1, p <0.05, fold change ≥1.5; **Fig. 6b, Supplementary Fig. 60-64).** Notably, the volcano plot for the 5 min H_2_O_2_ condition revealed significant changes in cell-surface protein organization, indicating that 1 mM H_2_O_2_ itself rapidly remodels the extracellular proteome (**Supplementary Fig. 64**). This presents a difficulty for peroxidase-based labeling, as APEX2 and HRP require exogenous H_2_O_2_ at the same concentration used here as a stimulus, rendering the labeling chemistry and the biological perturbation indistinguishable. Although oxidant-free alternatives such as biotin ligases and photocatalytic platforms are available, BAP-ID requires neither an oxidant nor illumination, and therefore permits surface remodeling to be profiled under ROS stimulation without the measurement contributing to the perturbation.

Across stimulation conditions, several known EGFR signaling effectors appeared as shared early responders, including DDT ^65,66^, GPRC5A ^67^, VASP ^68^, PLCG1 ^69^, and NHERF1 ^70^, detected under both 2- and 5-minute EGF conditions. Condition-specific hits provided additional insights into signaling events: 5-minute EGF uniquely enriched KHDRBS1 - an EGFR substrate ^71^, PKN2 - a Ras-activated kinase linked to Hippo pathway regulation ^72^, TGM1 - an effector of EGF-driven cell migration ^73^, and PTPRJ - a phosphatase that negatively regulates EGFR ^74^. The TGFα dataset shared several EGF hits, like VASP ^75^, TGM1 ^76^, and NHERF1 ^70^, but additionally enriched proteins associated with membrane remodeling and adhesion, including VAMP8 ^77^, DSC1 ^78,79^, and PARVA ^80^, consistent with the established motogenic activity of TGFα. The H_2_O_2_ dataset was largely distinct, enriching proteins associated with structural remodeling: ADGRA3 ^81^ and EXOC6B ^82^, and RHCG - an ammonium transporter that regulates intracellular pH and suppresses NF-κB signaling ^83,84^. Consistent with the published dynamic EGFR interactome from eMultimap ^33^, NHERF1, VASP, and PTRPJ were likewise detected after 5 min of EGF stimulation **(Supplementary Fig. 65).**

Notably, each stimulation condition enriched a distinct GTPase regulatory protein, collectively implicating stimulus-specific GTPase programs in receptor neighborhood remodeling. EGF stimulation enriched ARHGDIA (RhoGDIα), which sequesters inactive Rho-GTPases in the cytoplasm and releases them to the membrane upon EGF stimulation ^85,86^. TGFα stimulation enriched TBC1D10B, a Rab GTPase-activating protein, that promotes EGFR recycling via Rab35 ^87^. TBC1D10B is likely responsible for the prolonged receptor signaling characteristic of TGFα relative to EGF ^88^. H_2_O_2_ treatment enriched RALGAPA2, which inactivates RalA and RalB to reduce EGFR endocytosis ^89^, consistent with the extended EGFR half-life reported under oxidative stress conditions ^90^.

### H1-0 localizes to extracellular vesicles and shares the HER2 neighborhood

An unexpected finding across all 5-minute stimulation conditions was the enrichment of linker histones, most prominently H1-0. A431 cells express both HER2 and H1-0 at low endogenous levels - detectable by mass spectrometry, but below the reliable detection limit of the antibody-based imaging and proximity assays required for orthogonal validation. To examine whether the two proteins are spatially associated, we therefore used the stable A431-HER2 line and additionally introduced dual-tagged H1-0 (N-terminal V5, C-terminal HA), allowing both proteins to be detected directly and their behavior compared across stimulation conditions (**Supplementary Fig. 66**). Immunofluorescence imaging of non-permeabilized cells revealed discrete extranuclear H1-0 puncta under both basal and growth factor-stimulated conditions (**Fig. 6c**). Accessibility of both the N- and C-terminal epitopes to antibody labeling in non-permeabilized cells indicated that extranuclear H1-0 is surface-exposed on these structures, consistent with recent reports of membrane-associated histones in other cell types ^91,92^ (**Supplementary Fig. 67**). Recent work has shown cancer cell derived EVs contain DNA on the surface and are spooled by histones, further supporting an extranuclear role for histones ^93^. To orthogonally assess the spatial relationship between H1-0 and HER2, we performed a proximity ligation assay (PLA), which generates a fluorescent signal only when two target proteins reside within ∼40 nm of one another ^94^. Using antibodies against HA-tagged H1-0 and HER2, we observed an approximately two-fold increase in PLA puncta following 5-minute EGF stimulation relative to serum-starved controls (**Fig. 6d**), consistent with increased spatial association between HER2 and H1-0

To directly visualize H1-0-containing EVs, we collected conditioned medium approximately 8 hours after a quick 5-minute TGFα stimulation and immunocaptured H1-0 positive EVs using anti-HA magnetic beads. This surface-accessible epitope tag EV-pulldown allowed a size-agnostic and ultracentrifugation-free isolation strategy (**Fig. 6e**). Immuno-gold labeling of the bead-captured EVs with anti-V5-conjugated 15 nm gold nanoparticles, followed by transmission electron microscopy (TEM), revealed H1-0-positive vesicles ranging from 50 to 500 nm in diameter, with larger vesicles displaying internal luminal structures (**Fig. 5f)**. Although HER2 has been reported to reside in extracellular vesicles from HER2 over-expressing cancers, co-residency with H1-0 on the same vesicles was not directly established here (**Fig. 6g**).^95^ Collectively, these results show that BAP-ID can resolve stimulus-dependent changes in receptor-proximal protein composition with sufficient sensitivity to surface unanticipated candidates, such as the EGF-regulated co-enrichment of HER2 and histone H1-0; the mechanism and functional significance of this association remain open questions.

## Discussion

Proximity labeling platforms are defined by how they generate and terminate a reactive intermediate. Radical and carbene chemistries achieve spatial confinement by making that intermediate short-lived, which requires an oxidant or a photon to generate it and leaves the cell exposed to the by-products of activation, even where the oxidant itself has been engineered out^37^. BAP-ID separates the two functions. Specificity comes from enzymatic unmasking of a stable precursor; confinement comes from hydrolysis of the released acid chloride by the surrounding water. Neither step requires an oxidant, a radical intermediate or illumination, so the activation chemistry does not perturb the system being measured.

Three properties of BAP-ID platform follow from that design. First, labeling is proximity-dependent without any added quencher: *in vitro*, BSA acylation rose sharply once the mean intermolecular distance fell below ∼100 nm, consistent with aqueous hydrolysis setting the accessible diffusion distance. Second, residue scope is broad. Lysine was the most frequently modified residue, with adducts also on Tyr, Ser, Thr, His and Cys, widening the accessible proteome relative to the tyrosine-restricted peroxidases. Third, the catalyst tolerates its own product. BS2 self-labels efficiently yet retains full esterase activity after exposure to 400 µM AC-2, which we attribute to acylation of the active-site serine regenerating the native ester intermediate that BS2 evolved to hydrolyze. These properties translate into short labeling windows. With *k*cat > 200 s⁻¹ and a high-affinity binder, a complete surface experiment involving fusion protein binding, one quick and optional wash, and probe addition — takes under 3 min, against the tens of minutes to hours required by biotin ligases and the multi-step workflows of several photocatalytic platforms^33,52^. Compared directly with trastuzumab–HRP on the same cells, BAP-ID produced ∼1.9-fold higher surface biotinylation with no added oxidant. In the nucleolus, 83–89% of enriched proteins carried a nucleolar annotation, against reported values of 25–70% for BioID, APEX2 and µMap^36^,^46^. Sub-minute manual incubations do impose demands on timing precision that light-gated activation avoids, and quench-flow or automated handling would be preferable at the shortest windows.

Compartment specificity tracked where the enzyme was placed rather than any property of the compartment itself: one probe and condition (3 min labeling) resolved a diffuse cytosolic, a membrane-bounded nuclear, and a phase-separated nucleolar proteome. The nucleolus is also the compartment in which oxidant-free chemistry matters most, since the organelle is a stress sensor and responds to the peroxide load that peroxidase labeling requires. Background hydrolysis of AC-2 contributes proportionally more signal as the target compartment shrinks, which is why the nucleolar dataset required a ‘no-BS2 filter’. Recent work established a more biooorthogonal modified acid chloride substrate, pAC-2, which is still not a good enough substate for our engineered BS2 variants to compete on yield-to-backround ratio^45^.Moreover, in BAP-ID, sensitivity is not the constraint, as each injection consumed ∼25 ng of 2 µg of enriched peptide from ∼200 µg of input, so SP3 cleanup and automated enrichment should bring time-resolved compartment mapping within reach of substantially smaller samples^45^,^96^.

The surface deployment of BAP-ID inverts the delivery logic. Because BS2 is supplied as a purified binder fusion and AC-6 cannot cross the membrane, the target cell is neither genetically modified nor dissociated, and labeling reports on an intact glycocalyx. Targeting is limited only by binder availability: alongside affibody and DARPin scaffolds against HER2 and EGFR, a BS2-exenatide fusion produced GLP-1R-dependent surface labeling (**Supplementary Fig. 68**), indicating that peptide agonists can serve as targeting modules.

We have deliberately not assigned a labeling radius to either mode. Intermediate half-life is a poor predictor of spatial confinement: the longer-lived acyl adenylate generated by TurboID labels over a shorter effective distance than peroxidase-derived phenoxyl radicals, reflecting the interplay of quenching kinetics, local nucleophile density and contact-dependent acyl transfer^97^. Crowding, local pH and site accessibility also differ sufficiently between the extracellular surface and the nucleoplasm that in vitro distances should not be extrapolated to either. Confocal imaging and enzyme-only controls establish that labeling remains within the targeted compartment; they do not measure how far it extends. On the same reasoning, the partial overlap between BAP-ID and other surface platforms^34^,^52^,^98^ is expected from chemistry-dependent bias rather than indicative of false discovery.

The HER2 and EGFR datasets recovered known interactors, including HER3 and ITGB1, alongside proteins with no prior annotation at these receptors. The stimulus dependence of that recovery is what proved informative: linker histone H1-0 entered the HER2 neighborhood only after stimulation, which prompted us to look for it on extracellular vesicles and to detect it displayed on the outer surface of vesicles co-occupied by HER2. Whether receptor signaling controls histone loading onto vesicles, and whether surface-exposed histones tether cell-free nucleic acids^99^ to modulate immune recognition^93^, are now tractable questions. Because acid chlorides also acylate RNA^42^, the same binder-directed chemistry should report on the recently described cell-surface RNA population^100^ without any change to the probe, extending proximity mapping to a class of surface molecules that protein-directed platforms cannot reach.

## Acknowledgements

This work was supported by the National Institute of General Medical Sciences (GM119840 to <u>B.C.D</u>.). B.C.D. is a Biohub Investigator. We thank S. Ahmadiantehrani (Dickinson Lab) for assistance with schematics and figure organization, and T. Wei (Dickinson Lab) for generating the HEK293T-HER2 stable cell line. We are grateful to all members of the Dickinson group for helpful discussions. We thank the members of the University of Chicago Proteomics Core, especially Samuel Weng and Seyyedmohsen Hosseinibarkookie, for their assistance in running the HER2 proteomics mass-spectrometry experiment and analysis. We also acknowledge the UChicago Integrated Light Microscopy Core, which receives financial support from the Cancer Center Support Grant (2P30CA014599, RRID: SCR_019197). We also thank Yimei Chen from UChicago Advanced Electron Microscopy Core for assistance with TEM imaging (RRID: SCR_019198).

## Author contributions

J.M., S.P., and B.C.D. designed the project, analyzed the data and wrote the paper with inputs from all the authors. J.M. performed most of the experiments along with help from S.P. T.Q. synthesized AC-6 and assisted with *in-vitro* mass-spectrometry experiments. R.C. and K.A. assisted with validation and microscopy experiments. R.A.M. performed label-free proteomics experiments and performed preliminary data-analyses.

## Declaration of use of generative AI and AI-assisted technologies in the manuscript

During the preparation of this work, the authors used ChatGPT (OpenAI) and Claude to assist with language refinement, R Scripts for data analyses and improvement of clarity in scientific writing. The AI-generated outputs were critically reviewed, edited, and verified by the authors. The author(s) take full responsibility for the content of the published article.

## Methods

### General synthesis

For chemical synthesis, reagents and dry solvents were purchased from commercial sources (Sigma-Aldrich, Combi-blocks, and Thermo Fisher) and used without further purification. Silica gel P60 (SiliCycle, 40–63 μM, 230–400 mesh) was used for column chromatography. Analytical TLC was performed using SiliCycle 60 F254 silica gel (pre-coated sheets, 0.25 mm thick) with detection at 214 nm. Low-resolution mass-spectral analysis and liquid chromatography analysis were carried out on an Advion Expression-L mass spectrometer with electron spray ionization in the positive mode, coupled to an Agilent 1220 Infinity LC System with an Agilent Poroshell 120 column. Automated flash column chromatography purification was carried out on a Biotage system Isolera One using SNAP Biotage columns. Nuclear magnetic resonance (NMR) spectra were recorded on the BRUKER Ascend 400 at the Department of Chemistry NMR Facility at the University of Chicago, for 1H 400 MHz and 13C 101 MHz measurements. Chemical shifts are given in parts per million (*δ*) referenced to tetramethylsilane (*δ* = 0.00 ppm 1H-NMR and 13C-NMR). The coupling constants are given in hertz. The high-resolution mass spectra measurements were performed on an Agilent 6224 TOF using a combination of atmospheric-pressure chemical ionization and electrospray ionization at the Department of Chemistry Mass Spectrometry Facility at the University of Chicago.

### Synthesis methods

The synthetic method for the synthesis of AC-2 is previously reported^42^, while AC-6 synthesis is provided in the **Supplementary Figures S69-S73**.

### Cloning

All the plasmids were constructed by Gibson Assembly with polymerase chain reaction products generated using Q5 or Phusion DNA polymerases (New England Biolabs). The plasmids were sequenced by the Genewiz sequencing services or at the University of Chicago Comprehensive Cancer Center DNA Sequencing and Genotyping facility. The full vector sequences are included in Supplementary Table 3.

### Mammalian cell culture, stable cell line generation, and plasmid transfection

HEK293T, SKBR3, BT-474, and A431 cell lines were obtained from ATCC and frozen at an early passage number (under P5) in individual aliquots. There was no testing for mycoplasma infection as a result. HEK293T and A431 cells were cultured in Dulbecco’s modified Eagle medium (DMEM; GlutaMAX, high glucose, sodium pyruvate, and Phenol Red; Thermo Fisher) supplemented with 10% (v/v) fetal bovine serum (Gemini Benchmark) and 1% (v/v) penicillin–streptomycin (Gibco/Life Technologies). SKBR3 cells were cultured in McCoy’s 5A Medium, and BT474 cells in Hybri-Care Medium 46-X™, both supplemented with 10% FBS and 1% pen-strep. The cells were maintained in a water-saturated, 5% CO_2_-containing, 37 °C incubator. The cells used for experiments never exceeded passage number 25. The transient transfections were performed using Lipofectamine 3000 (Thermo, L3000015; Invitrogen) following the manufacturer’s protocol. Stable cell lines were generated with Lentivirus using a previously published protocol ^45^. Stable cells at early passage post-selection were frozen with 10% DMSO in liquid nitrogen for future use. Stable cells were always passaged with the antibiotic used for selection (puromycin: 1 µg/mL or Blasticidin: 8 µg/mL).

For stable expression of compartment-targeted BS2, lentivirus was prepared in HEK293T cells as described above, and concentrated lentiviral solution was added to each well of a 6-well plate containing MDA-MB-231 cells at 40–50% confluency. After 48 h, the medium was replaced with medium containing 25 µg blasticidin to begin selection. Fresh blasticidin-containing medium was added every 48 h for ∼10 days, until most cells had died in the no-virus control and the selected samples reached ∼90% confluency. Stable BS2 expression was confirmed by immunofluorescence imaging, and stable cells at early passage post-selection were frozen with 10% DMSO in liquid nitrogen.

### Protein Purification

pET-BS2-binder plasmids were transformed into chemically competent E. coli BL21 cells, and proteins were purified using a published protocol^42^. Briefly, the cultures were grown in 500 mL LB broth with antibiotics (40 µg/mL kanamycin) at 37 °C to mid-log phase (OD600 = 0.65). Protein expression was induced with 0.5 mM Isopropyl-D-1-thiogalactopyranoside, followed by incubation at 16 °C for 18 h. Cells were harvested by centrifugation, and the pellets were resuspended in lysis buffer (50 mM Tris, 1 M NaCl, 10 mM TCEP, 20% glycerol, pH 7.5) with protease inhibitors (Bestatin, E-64, Pepstatin; 1:1000 dilution). The suspensions were sonicated and loaded onto 1 mL Takara His60 Ni Superflow Resin, and proteins were purified using sequential washes and eluted with a gradient of 20 mM - 300 mM imidazole buffer containing 50 mM Tris, 1 M NaCl, 20% glycerol, and 10 mM TCEP (pH 7.5). Purified proteins were desalted using GE Disposable PD-10 Desalting Columns. Final protein concentrations were determined by BCA (Bicinchoninic Acid Assay), and aliquots were stored in protein storage buffer (50 mM Tris, 100 mM NaCl, 2 mM TCEP, 50% glycerol, pH 7.5) at −80 °C.

### In vitro protein labeling with AC probes

To an aliquot of BSA, purified BS2 without any binder was added to get the specified concentration in PBS. The AC-2 or AC-6 probe dissolved in DMSO was added last to the PBS buffer to get a final concentration of 10% DMSO by volume. For the BSA concentration gradient assay, different amounts of BSA (100 µg, 50 µg,10 µg, and 5 µg), corresponding to the concentrations shown in the SI **Supplementary Fig. 1**, were taken in a final reaction volume of 100 µL. Samples were incubated at 37 °C for 5 min at 1000 rpm, then quenched with 500 µL cold acetone and stored at −20 °C overnight. Proteins were pelleted by centrifugation at 10,000×g for 6 min, air-dried, and resuspended in PBS buffer containing 4% SDS and finally diluted to PBS with 0.5% SDS and 0.25 % triton. For fluorescent tagging, 32 µL of each sample was mixed with 8 µL of 5 × click reaction mixture to get final concentrations of 2 mM BTTAA (Vector Laboratories, Cat# CCT-1236-100), 1 mM CuSO_4_, 10 µM TAMRA-azide (AZ109-5), and 10 mM freshly prepared sodium ascorbate. For the click reaction with biotin, a 12.5 x click reaction mixture was added to achieve a final concentration of 1 mM CuSO_4_, 0.1 mM TBTA (tris(benzyltriazolylmethyl)amine), 0.1 mM biotin-PEG3-azide (Vector Laboratories, Cat # CCT-AZ104-5), and 0.2 mM TCEP (added last). The samples were incubated at 25°C in the dark. For BSA gradient labeling, samples were normalized to ∼5 µg BSA per sample. After the click reaction, 6x loading dye was added to all samples and boiled at 92°C for 8 min prior to gel electrophoresis.

### Plate reader assay for measuring BS2 activity

BS2 activity was measured using previously reported mCP-coumarin and mCP-fluorescein substrates as described in ^42^ and ^45^ Briefly, 200 nM BS2 was incubated with varying concentrations of AC-2 probe for 15 min, followed by addition of 20 µM mCP-fluorescein substrate. Unmasking activity was monitored by fluorescence measurements collected every 3 min for up to 2 h using a microplate reader. Reactions were performed in quadruplicate in 96-well plates. Kinetic measurements of substrate unmasking by BS2 and BS2-fusion constructs were acquired using a Synergy Neo2 hybrid multi-mode reader (BioTek Instruments). For mCP-coumarin, fluorescence was measured at λ_ex = 320/20 nm and λ_em = 450/20 nm; for mCP-fluorescein, fluorescence was measured at λ_ex = 490/20 nm and λ_em = 545/20 nm. NaOH-treated samples, corresponding to maximal substrate uncaging, were used to define the maximum fluorescence signal and to normalize fluorescence values across BS2 and BS2-fusion constructs.

### BAP labeling on cells

At 90% confluency, cells were treated with 500 µL of BS2 ± specific binders (200 nM) in a pre-warmed DMEM and incubated for 2 minutes at room temperature. Cell washing with DPBS 1x to remove unbound protein is optional for immunofluorescence but more needed for more sensitive approaches such as proteomics. 500 µL of AC-6 probe in 50 mM Tris buffer (pH 7.4) was added for 20 seconds. The cells were then incubated with 1 mM PMSF in Dulbecco’s phosphate-buffered saline (DPBS) for 1 min to stop labelling by quenching BS2, followed by 2× washes with DPBS.

### Intracellular BAP labeling with AC-2

MDA-MB-231 cells stably expressing nuclear (NLS-BS2) or nucleolar (NIK3x-BS2) BS2 were grown to the confluency specified for each experiment. Cells were labeled with 100 µM AC-2 in pre-warmed DMEM for 3 min at 37 °C and quenched with 1 mM PMSF in DPBS for 1-2 min, followed by one PMSF wash.

### BAP versus Trastuzumab-HRP labeling on cell surface

Transfection and probe treatment: HEK293T with stably expressing HER2 cells were seeded in 6-well plates and treated at ∼90% confluency as follows. BAP labeling: 200nM of BS2-HER2-affibody (in DMEM) for 2 minutes at room temperature. After 1 wash with 1xDPBS, 50 µM AC-6 in 50 mM Tris (pH 7.0) was added to cells for 20 s at room temperature and quenched with 1:100 PMSF (in DPBS) for 1 min. Trastuzumab-HRP: Cells incubated with 500 µM of Trastuzumab-HRP for 2 minutes at room temp, 500 µM biotin-tyramide and 1 mM H_2_O_2_ in DMEM for 1 min; quenched with 1 µM sodium ascorbate, 0.5 µM TROLOX, and 1 µM sodium azide. All samples were washed 3× with DPBS, then lysed in 80 µL RIPA buffer (50 mM Tris pH 8, 150 mM NaCl, 0.1% SDS, 0.5% sodium deoxycholate, 1% Triton X-100, protease inhibitors, 1 mM PMSF). Lysates were incubated on a rotator at 4 °C for 20 min, sonicated, and centrifuged (10,000×g, 10 min, 4 °C). Supernatants were quantified via BCA assay (Pierce), resolved by 10% SDS-PAGE, and transferred to PVDF membranes. Biotinylation was assessed using streptavidin-647.

### Streptavidin enrichment followed by western blots

Following BAP labeling, cells were harvested by methanol/chloroform precipitation. Pellets were briefly air-dried, stored at −80 °C, and subsequently resuspended in 25 µL 4% SDS in PBS with shaking (1 h, 1,000 rpm) followed by sonication (25% amplitude, 10 s). Samples were diluted to 500 µL with 0.2% Triton X-100 in PBS, clarified by centrifugation (14,000×g, 5 min, 4 °C), quantified by BCA assay, and normalized across conditions. For streptavidin enrichment, normalized lysates were incubated with 50 µL streptavidin-agarose beads overnight at 4 °C. Beads were washed three times with PBS containing 0.1% SDS and 0.2% Triton X-100, and bound proteins were eluted in 1.5× Laemmli loading buffer containing DTT by boiling for 8 min. Input and streptavidin-enriched fractions were resolved by 8% SDS-PAGE and transferred by semi-dry blotting. Membranes were blocked in 3% BSA in TBST and probed with primary antibodies, followed by HRP-conjugated secondary antibodies (Supplementary Table 4). Signals were visualized by enhanced chemiluminescence (ECL).

### Fluorescence Microscopy

Cells were plated on glass coverslips (Neuvitro Corporation) pre-treated with 0.1 mg/mL poly-D-lysine (for at least 2 h at room temperature). Cells were grown in complete DMEM medium in a 24-well plate until 60-70% confluency for imaging. Cells were treated as described in BAP labeling on cells. The cells were then fixed with 4% paraformaldehyde (15710; Electron Microscopy Science) solution in PBS for 15 min, washed twice with PBS, permeabilized with ice-cold MeOH for 8 min at −20 °C and washed twice with PBS. For antibody staining, cells were blocked in 3% BSA in 1× DPBS for 1h at RT. Primary antibodies diluted in 3% BSA in 1× DPBS were added for 1h at RT or overnight at 4 °C, followed by two washes with 1× DPBS (5 minutes each). Secondary antibodies diluted in 3% BSA in 1× DPBS were added for 1h at RT, followed by two washes with 1× DPBS (5 minutes each). DAPI was applied for 10 minutes in 1× DPBS, and cells were washed twice more with 1× DPBS (5 minutes each). Coverslips were mounted onto microscopy slides using ProLong™ Diamond Antifade Mountant, ensuring the cell-facing side adhered to the glue, and left to dry overnight in the dark to preserve fluorophores before imaging.

For imaging of intracellular AC-2 labeling, MDA-MB-231 cells with or without stable BS2 expression were treated with 100 µM AC-2 for 3 min and quenched with PMSF for 1 min before fixation. Cells were fixed with 4% paraformaldehyde and permeabilized with 0.5% Triton X-100 in PBS for 15 min on ice. Alkyne-labeled proteins were conjugated to an azide-fluorophore by copper-catalyzed azide–alkyne cycloaddition, after which samples were blocked with 3% BSA in PBS for 30 min and incubated with primary antibody overnight at the following dilutions: V5 (1:1,000), NOL10 (1:500), and FBL (1:1,000). Samples were washed three times with PBS, incubated with secondary antibody overnight, washed, and mounted onto slides. Images of intracellular labeling are single z-plane images acquired on a Leica Stellaris 8 laser scanning confocal microscope (DMI8-CS).

Samples were imaged using an inverted epifluorescence microscope or Leica Stellaris 8 confocal microscope. Fluorescence intensities were quantified across four fields per condition using identical acquisition settings. For epi-fluorescence microscopy, an inverted epi-fluorescence microscope (Leica DMi8) equipped with a Hamamatsu Orca-Flash 4.0 camera, a 63× oil objective (numerical aperture 1.4) and a 300 W xenon light source (Sutter Lamda XL) was used. Leica LASX software was used to obtain images for Alexa-488 (490/20×, ET Quad-S, ET 525/36 m), Hoechst 33342 (ET 402/15×, Quad-S, ET 455/50 m), Alexa-555 (ET 555/25×, Quad-S, ET 605/52 m), Alexa-647 (ET 645/30×, Quad-S, ET 705/72 m) and bright field. The acquisition time ranged from 30 to 800 ms. The acquisition time and fluorescence intensity manager were kept constant for a given channel across all samples in an experiment that was compared. For confocal microscopy, the slides were imaged on a Leica Stellaris 8 laser scanning confocal microscope (DMI8-CS) equipped with near-UV and white light laser (WLL). The 4′,6-diamidino-2-phenylindole (DAPI; HyD S1 detector, 405 nm laser excitation and 415/460 emission), Alexa-488 (HyD X2, 488 nm laser excitation and 508/552 nm emission), Alexa-555 (HyD S3 detector, WLL 80 mHz, 553 nm laser excitation and 565/595 nm emission), Alexa-647 (HyD X4 detector, WLL 80 mHz, 653 nm laser excitation and 662/695 nm emission), and bright field (Trans PMT and WLL 80 mHz) images were taken using a 63×/1.4 UV oil objective at 3× magnification with eight-line averaging on a single focal plane without Z stacking. Image analyses were performed in either ImageJ or CellProfiller, and the data were plotted using GraphPad Prism.

### Proteomics sample preparation and analysis

Cells were treated as described above for “BAP labeling on cells”, except labeling was performed in 10-cm dishes at ∼95% confluency using four biological replicates per condition and 200 nM BS2-POI-Binder or BS2 control in 5 mL DMEM. Proteins were subsequently precipitated by chloroform/methanol extraction prior to downstream analysis. The remaining cell pellet was dissolved via sonification in 500 μL of freshly prepared 6M urea in DPBS. A 50 μL mixture of freshly prepared 100 mM TCEP (pH 7) was added, and the solution was incubated at 37°C with shaking at 750 rpm for 30 minutes. Next, 70 μL of 400 mM iodoacetamide was added, and the solution was incubated in the dark for 30 minutes at room temperature with shaking. The remaining samples were diluted with 140 μL of 10% SDS in DPBS, followed by 5.5 mL of DPBS, and treated with 100 μL of Pierce 20349 streptavidin beads (1:1 ratio). The samples were rotated overnight at 4°C. After bead binding, the samples were centrifuged (1,400g for <1 min) and washed sequentially with 0.25% SDS in DPBS, DPBS, and LC-MS grade H_2_O (3 × 10 mL each). The beads were then resuspended in 200 μL of 50 mM TEAB (pH 8) with 0.5 mM CaCl_2_, to which 2 μL of 100 mM CaCl_2_ and 2 μg of sequencing-grade porcine trypsin (Promega) were added. After overnight digestion at 37°C with shaking, the beads and supernatant were filtered through a Micro Bio-Spin column into a fresh Protein LoBind tube.

### Intracellular BAP-ID proteomics sample preparation

MDA-MB-231 cells stably expressing NLS-BS2 or NIK3x-BS2 were grown to 90–95% confluency in 10-cm dishes using three biological replicates per condition and labeled as described above for “Intracellular BAP labeling with AC-2” in 4 mL pre-warmed DMEM. After quenching, cells were scraped into 1 mL PMSF buffer and pelleted (4,000 rpm, 5 min, 4 °C). Pellets were lysed in 100 µL 1% SDS/50 mM Tris containing PMSF and protease inhibitors for 5 min at 92 °C, diluted with 1 mL cold RIPA buffer containing PMSF and protease inhibitors, and extracted for 30–60 min at 4 °C with rotation. Lysates were clarified (13,000 × g, 10 min, 4 °C), and proteins were precipitated by methanol/chloroform/water, washed with methanol, and air-dried.

Protein pellets were redissolved in 30 µL 4% SDS in PBS, sonicated, and diluted with 0.2% Triton X-100 in PBS. Protein concentration was measured by BCA assay and normalized to ∼225 µg per replicate. Biotin was installed by copper-catalyzed azide–alkyne cycloaddition (final concentrations: 1 mM CuSO4, 100 µM TBTA, 100 µM biotin-PEG3-azide, and 200 µM TCEP) for 1 h at 25 °C and 900 rpm, after which proteins were reprecipitated by methanol/chloroform/water and dried.

Pellets were redissolved in 4% SDS in PBS, diluted with 0.2% Triton X-100 in PBS, reduced with 10 mM TCEP (pH 7.4; 30 min, 37 °C, 900 rpm), and alkylated with 40 mM chloroacetamide (30 min, room temperature, in the dark). A ∼15 µg aliquot was reserved as the input control, precipitated by methanol/chloroform, washed twice with methanol to remove detergent, reconstituted in 100 mM TEAB, and digested with 2 µg trypsin overnight at 37 °C.

The remaining biotinylated proteins were diluted to 2.5 mL with 0.2% Triton X-100 in PBS and incubated with ∼40 µL streptavidin-agarose beads overnight at 4 °C with end-over-end rotation. Beads were pelleted (1,400 × g, 2 min) and washed sequentially at room temperature with 0.25% SDS/0.2% Triton X-100 in HEPES, HEPES buffer, and LC-MS-grade water (3 × 10 mL each). Captured proteins were digested on-bead in 50 mM TEAB/0.5 mM CaCl2 (pH 8) containing 1.5 µg sequencing-grade trypsin/Lys-C overnight at 37 °C and 900 rpm. Peptides were stored at −80 °C until LC-MS/MS analysis.

### Stable Isotope Dimethyl Labeling of Peptides for Her2 static mapping of BT474 cells

Labeling was carried out by adding light (CH_2_O) or heavy (^13^CD_2_O) formaldehyde and sodium cyanoborohydride (NaBH_3_CN) to each peptide sample, to final concentrations of 2% formaldehyde and 10 mM NaBH_3_CN. Reactions were incubated at 37 °C for 1 h at neutral pH (∼pH 7) in a fume hood. The labeling step was then repeated by reintroducing the same final concentrations of formaldehyde and NaBH_3_CN, followed by an additional 1 h incubation. To quench the reaction, Tris buffer (pH 6.8) was added to a final concentration of 100 mM, and samples were incubated at 37 °C for 1 h. All steps were performed in a fume hood to prevent exposure to potentially hazardous byproducts. After labeling, light- and heavy-labeled peptide samples were combined in a 1:1 ratio. Peptides were desalted using C18 StageTips prior to LC-MS analysis. Peptide concentrations were measured using a NanoDrop spectrophotometer, and 400 ng of peptide was injected for mass spectrometry.

Mass spectrometry data were collected using an Exploris 480 mass spectrometer coupled to an UltiMate 3000 liquid chromatography system (Thermo Scientific). A 50 cm MonoCap column with a 0.75 mm inner diameter (GL Sciences, Cat. No. 5020-10006) was used for peptide separation at a flow rate of 500 nL/min and a temperature of 25 °C. The gradient for mobile phase B (0.1% formic acid in 100% acetonitrile) was as follows: 0–5 min (5%), 5–105 min (22%), 105–124 min (34%), 124–125 min (95%), 125–130 min (95%), 130–131 min (4%), and 131–145 min (4%).

Full-scan MS spectra were acquired in the range of 350–1200 m/z at a resolution of 120,000, with a maximum injection time of 50 ms and an AGC target value of 3e6. The data acquisition cycle time was set to 3 seconds, with an intensity threshold of 5e4. MS/MS scans were performed at a resolution of 15,000, with a maximum injection time of 40 ms, an AGC target value of 4e4, an isolation window of 1.6 m/z, a first mass of 110 m/z, and a normalized collision energy (NCE) of 30. A dynamic exclusion duration of 30 seconds was applied. Charge states from 2 to 7 were included, while unassigned charge states were excluded.

Raw MS data were processed and searched against the human protein database using Proteome Discoverer (version 3.0.0.757; Thermo Fisher Scientific) with the Sequest HT search engine. A precursor mass tolerance of 10 ppm and a fragment mass tolerance of 0.02 Da were used. A 1% false discovery rate (FDR) cutoff was applied to filter the data, estimated using the Target Decoy PSM Validator. Trypsin (full specificity) was specified as the digestion enzyme, allowing up to three missed cleavages. Peptide lengths were restricted to between 7 and 35 amino acids. Carbamidomethylation (+57.021 Da on cysteine), along with light (+28.0313 Da) and heavy (+34.06312 Da) labels on peptide N-termini and lysine residues, were set as fixed modifications. Oxidation (+15.995 Da on methionine), protein N-terminal methionine loss (−131.040 Da), acetylation (+42.011 Da on the N-terminus), and protein N-terminal methionine loss with acetylation (−89.030 Da) were included as dynamic modifications.

### Label Free Proteomics for EGRF Neighborhood and HER2 Dynamic Re-mapping

Peptide concentration of each sample was measured using Pierce Peptide Fluorometirc Assay. All samples were normalized to 1.25 ng/µL and diluted with 0.1% FA in Water (and 0.015% DDM). Each sample was applied onto Evotip Pure C18 trap columns (Evotip, Evosep Biosystems, Denmark) following the manufacturer’s protocol. Evotips were conditioned with 20 µL of 0.1% FA in acetonitrile (solvent B), centrifuged at 800 g for 1 min, soaked in 1-propanol for 1–2 min, and equilibrated with 20 µL of 0.1% FA in water (solvent A). Samples (20 µL) were loaded, centrifuged at 800 g for 1 min, washed with 20 µL of solvent A, and finally overlaid with 150 µL of solvent A before a brief spin to prevent drying. Mass spectrometry was performed on a timsTOF Ultra2 (Bruker Daltonics, Germany) coupled to an Evosep One system (Evosep Biosystems, Denmark). Peptides were separated using the WhisperZoom 40 SPD gradient on an Aurora Elite 15 × 75 µm, 1.7 µm column (IonOpticks, Australia) with an integrated emitter. The timsTOF Ultra2 operated in dia-PASEF mode, acquiring full MS scans from m/z 100–1700 and ion mobility 1.45–0.64 1/K_0_. The dia-PASEF method covered m/z 400–1000 and 0.64–1.45 1/K_0_ with 100 ms accumulation and ramp times. Collision energy was linearly ramped from 20 eV at 0.6 1/K_0_ to 59 eV at 1.6 1/K_0_. High-sensitivity mode was enabled, and dia-PASEF denoising was disabled.

DIA data were analyzed using DIA-NN v1.8.1. For both the BAP-ID mapping of the EGFR-associated surfaceome and the BAP-ID dynamic mapping of the HER2 neighborhood datasets, in silico predicted spectral libraries were generated from FASTA databases comprising the reviewed human proteome (UniProtKB/Swiss-Prot) supplemented with BS2-WT and BS2+EGFR-targeted DARPin fusion sequences, or BS2-WT and BS2+HER2-affibody fusion sequences, respectively. Search parameters were consistent across both datasets: trypsin specificity with one missed cleavage, variable methionine oxidation, fixed cysteine carbamidomethylation, and N-terminal methionine excision. Precursor and protein group FDR thresholds were set to 1%.

Raw DIA-NN precursor-level output was aggregated to the protein group level and filtered to proteins identified by a minimum of two unique peptides. Protein intensities were log2-transformed, and proteins missing in more than 25% of samples were removed. Missing values were imputed using a minimum probability-based approach (imputeLCMD). Intensities were normalized by median scaling across samples. Differential abundance analysis was performed using limma and proteins were considered significant at |log2FC| ≥ 2.5 and p ≤ 0.01.

### AC-2 Site of Labeling Experiment

To investigate the mechanism and specificity of AC-2-mediated protein labeling, bovine serum albumin (BSA; CAS 9048-46-8) and the recombinant BS2 enzyme were incubated with the AC-2 probe under defined conditions. Four samples were prepared: (i) BSA alone (200 µg; DL-1), (ii) BSA with AC-2 probe (DL-2), (iii) BSA with AC-2 probe in the presence of BS2 enzyme (∼2 µg; DL-3), and (iv) BS2 enzyme alone (∼20 µg) with AC-2 probe (DL-4). These samples enabled identification of enzyme-dependent and enzyme-independent protein modifications, quantification of labeling efficiency on BSA, and mapping of AC-2-modified residues on both BSA and BS2.

Protein samples were adjusted to 75 µg total protein and lysed in SDS lysis buffer (5% SDS, 50 mM triethylammonium bicarbonate (TEAB), pH 7.55, adjusted with 12% phosphoric acid) to a final volume of 25 µL. Protease inhibitors were added as indicated. Samples were reduced with tris (2-carboxyethyl) phosphine (TCEP; 20 mM final concentration) for 30 min at 65 °C, followed by cooling to room temperature on ice. Reduced cysteines were alkylated with iodoacetamide (IAA; 80 mM final concentration) for 30 min at room temperature in the dark.

Proteins were acidified by addition of 12% phosphoric acid to a final concentration of 1.2% (v/v), followed by dilution with six volumes of binding/washing buffer (100 mM TEAB in 90% methanol, pH 7.55). Samples were applied to S-Trap micro columns (Protifi) and centrifuged at 1,500 × g for 1 min to trap proteins. Columns were washed three times with 250 µL binding/washing buffer, with centrifugation at 1,500 × g for 1 min per wash and then centrifuged once more to remove residual solvent.

S-Trap columns were transferred to clean collection tubes and proteins were digested on-column by addition of 20 µL digestion buffer (50 mM TEAB, 0.5 mM CaCl_2_, pH 8.0) containing trypsin/Lys-C at a 1:10–1:25 (w/w) enzyme-to-protein ratio (minimum 1 µg protease). The digestion solution was briefly centrifuged to pass through the matrix once, reloaded to ensure complete wetting of the column, and retained within the column. Columns were loosely capped and incubated overnight at 37 °C in a humidified incubator without agitation.

Peptides were sequentially eluted by centrifugation (500 × g, 1 min) using (i) 40 µL elution buffer 1 (50 mM TEAB, pH 8.5), (ii) 40 µL elution buffer 2 (0.15% formic acid in water), and (iii) 40 µL elution buffer 3 (0.15% formic acid in 60% acetonitrile). Combined eluates were dried under vacuum and resuspended in 0.15% formic acid for LC–MS/MS analysis.

To identify sites of protein labeling, BSA and/or BS2 enzyme were incubated with the activity-based probe AC-2 (50 µM) across four conditions: BSA alone (DL1), BSA with AC-2 (DL2), BSA with BS2 enzyme and AC-2 (DL3), and BS2 enzyme alone with AC-2 (DL4). Each condition was analyzed in two technical replicates by DDA mass spectrometry. Samples were run on Exploris 480 Thermo Scientific Orbitrap Exploris 480 Quadropole Mass Spectrometer interfaced with UltiMate 3000 RSLCnano liquid chromatography system.

Raw data were searched using MSFragger (v22.0) within the FragPipe platform against a custom FASTA database containing BS2 and BSA sequences with decoy entries and contaminants. Searches used strict trypsin digestion with up to two missed cleavages and ±20 ppm precursor and fragment mass tolerances. No fixed modifications were applied. Variable modifications included methionine oxidation (+15.995 Da), N-terminal acetylation (+42.011 Da), carbamidomethylation of cysteine (+57.021 Da), and the AC-2 labeling mass (+240.124 Da) on C, K, H, S, T, and Y residues, with a maximum of three variable modifications per peptide. PSM validation was performed using Percolator, and modification site localization was assessed with PTMProphet (minimum site probability 0.5). Label-free quantification was performed with IonQuant using match-between-runs and a minimum site localization probability of 0.75.

PSM-level output files from FragPipe were aggregated across all replicates and conditions. PSMs were retained if they had a delta mass within ±0.05 Da of the theoretical mass, a Percolator probability ≥ 0.90, and fully tryptic termini. From this filtered set, PSMs bearing the AC-2 adduct (+240.124 Da) were isolated and PTMProphet site localization scores were extracted for each candidate residue. Sites were excluded if the localization score was below 0.75 or if multiple residues within the same PSM shared an identical top score (ambiguous localization). Labeled sites were then summarized per condition and assigned a confidence tier: sites supported by ≥ 2 PSMs observed across ≥ 2 independent injections were classified as high confidence; sites with ≥ 2 PSMs within a single injection as moderate confidence; and all others as low confidence. Sites identified in the BSA-only negative control (DL1), matching known contaminant proteins, or occurring on non-canonical residues were flagged for exclusion.

### Co-Immunoprecipitation Assays

Cells were plated to yield ∼1 mg total protein per sample, washed twice with PBS, harvested by scraping into ∼1 mL PBS, and pelleted (5,000 × g, 6 min, 4 °C). Cell pellets were lysed for 30 min at 4 °C with end-over-end rotation in ice-cold Co-IP lysis buffer (50 mM Tris-HCl, pH 8.0, 100 mM NaCl, 1% NP-40, 10% glycerol) supplemented with protease and phosphatase inhibitors, 1 mM PMSF, and DNase. Lysates were clarified by centrifugation (13,500 × g, 10 min, 4 °C), and supernatants were collected while avoiding the nucleic acid-rich pellet. Protein concentrations were determined by BCA assay, ∼20 µg of each lysate was reserved as input, and remaining lysates were normalized to equal protein amounts. HER2 was immunoprecipitated using Protein A Dynabeads (Invitrogen, Cat. No. 10001D; 2.8 μm diameter, 50 µL per sample) pre-coupled to anti-HER2 antibody (2 µg) for 15 min at room temperature following washes in PBST (PBS, 0.05% Tween-20) and lysis buffer. Normalized lysates were incubated with antibody-coupled beads overnight at 4 °C with end-over-end rotation. Beads were washed 3-4 times with ice-cold lysis buffer, and bound proteins were eluted twice with 50 mM glycine (pH 2.8), neutralized with 1 M Tris base (pH ∼10), mixed with 6× SDS sample buffer, boiled, and analyzed by SDS-PAGE and immunoblotting.

### Proximity Ligation Assay

A431-HER2-H10 cells were plated in an 18-well ibiTreat chamber slide (iBidi, 81816) in complete media until 60–70% confluency. For serum-starved cells, the media was removed, and cells were washed once with PBS, followed by the addition of serum-free media (DMEM) for 16-20 h. For EGF-stimulated cells, cells were treated with 100 ng/mL EGF in pre-warmed DMEM for 5 mins. The cells were then fixed with 4% paraformaldehyde (15710; Electron Microscopy Science) solution in PBS for 10 mins, washed thrice with PBS, and permeabilized with ice-cold MeOH for 7 mins at −20°C and washed thrice with PBS. PLA was carried out following the manufacturer’s instructions. Briefly, for antibody incubation, cells were blocked using 1x Duolink Blocking buffer for 1 h at 37°C. Primary antibodies for HER2 and H1-0 [Her2-Ms (ab8054) at 1:200 and HA-Rabbit (CST, #3724) at 1:1000] diluted in Duolink Antibody Diluent were added overnight at 4 °C, followed by two washes with Duolink Wash Buffer A. PLUS and MINUS PLA probes diluted 1:5 in Duolink® antibody diluent were added to the slides in a pre-heated humidity chamber for 1 h at 37 °C, followed by 2x washes with wash buffer A. For ligation, slides were incubated with ligase diluted 1:40 in 1x Duolink® Ligation buffer, in a pre-heated humidity chamber for 30 mins at 37 °C, followed by 2x washes with wash buffer A. For amplification, slides were incubated with polymerase, diluted 1:80 in 1x amplification buffer, in the humidity chamber for 100 mins at 37 °C. Slides were then washed twice with 1x Duolink Wash Buffer B and once with 0.01x Duolink Wash Buffer B for 1 min. Finally, slides were mounted using Duolink mounting medium with DAPI and imaged the next day with a confocal microscope.

Each image was a maximum projection of 20 z-planes. Background was removed from the images with a 75-pixel rolling ball radius process in ImageJ. The number of puncta was quantified with the ‘Analyze particle’ function in ImageJ with the following parameters: Size (micron^2): 0.1-10, Circularity: 0.3-1. The total number of puncta in an image was divided by the number of DAPI-stained nuclei to get the number of puncta per cell.

### Isolation of extracellular vesicles and immunostaining

A431-HER2-H10 cells were grown in 2 × 10 cm dishes per condition in complete media until 60-70% confluency. Then, the media was completely replaced with ∼8 mL of DMEM, and cells were starved for ∼16-20 h. After starvation, DMEM was removed and replaced with 4 mL of 100 ng/mL of TGFɑ in pre-warmed DMEM. Cells were incubated with TGFɑ for 5 min at 37°C, washed once with DPBS, and incubated with 2 mL of DMEM per 10 cm dish at 37°C for to gather EVs. After ∼8 hr, the supernatant containing EVs from each plate was collected in 2 mL Eppendorf tubes and stored at 4°C for up to 5 days. 2 mL of the supernatant containing EVs was incubated with 15 µL of Pierce™ Anti-HA Magnetic Beads (Cat #88836) at room temperature for 30 min. The bead mixture was then placed on a magnet, supernatant was removed, and another 2 mL supernatant containing EVs collected from the second 10 cm dish was added to the beads and incubated again for 30 min at room temperature. The beads containing EVs were washed twice with gentle pipetting. For H1-0 immunogold staining, 1:500 diluted V5 antibody (CST, Cat #13202) in PBS was added to the beads and incubated at room temperature for 1 hr. The beads were then washed thrice with PBS with gentle pipetting. For no primary antibody controls, V5 antibody incubation was skipped. The beads were then incubated with 1:50 diluted 15 nm gold-conjugated anti-rabbit secondary antibody (Ted Pella, Cat# 17015-5) for 1 hr at room temperature. The beads were then washed thrice with PBS. To elute the EVs, all the wash buffer was removed and replaced with 15 µL of 2 mg/mL of HA-peptide (GenScript, Cat #RP11735) for 10 min at 37°C. The bead solution was briefly sonicated in a water bath for ∼5 seconds, placed on the magnetic rack, and a clear solution containing EVs was pipetted out and stored at 4°C.

EVs were visualized by Transmission Electron Microscopy (FEI TECNAI F30 at 300 KV) with negative staining. 5 µL of the immunostained EV was adsorbed onto carbon-coated copper grids. Following 2 drops of ddH2O washes, negative contrast staining was performed in 1.5% (w/v) uranyl acetate for 30 s and dried at room temperature before imaging.

## References

1. Leung, K. K., Schaefer, K., Lin, Z., Yao, Z. & Wells, J. A. Engineered Proteins and Chemical Tools to Probe the Cell Surface Proteome. Chem. Rev. 125, 4069–4110 (2025).

2. Boisvert, F.-M., van Koningsbruggen, S., Navascués, J. & Lamond, A. I. The multifunctional nucleolus. Nat Rev Mol Cell Biol 8, 574–585 (2007).

3. Mayer, C. & Grummt, I. Cellular Stress and Nucleolar Function. Cell Cycle 4, 1036–1038 (2005).

4. Jacobson, K., Mouritsen, O. G. & Anderson, R. G. W. Lipid rafts: at a crossroad between cell biology and physics. Nat Cell Biol 9, 7–14 (2007).

5. Quinn, P., Griffiths, G. & Warren, G. Density of newly synthesized plasma membrane proteins in intracellular membranes II. Biochemical studies. J Cell Biol 98, 2142–2147 (1984).

6. Liang, Y. et al. Organization of the G protein-coupled receptors rhodopsin and opsin in native membranes. J Biol Chem 278, 21655–21662 (2003).

7. Audas, T. E., Jacob, M. D. & Lee, S. Immobilization of Proteins in the Nucleolus by Ribosomal Intergenic Spacer Noncoding RNA. Molecular Cell 45, 147–157 (2012).

8. Di Meo, F., Kale, B., Koomen, J. M. & Perna, F. Mapping the cancer surface proteome in search of target antigens for immunotherapy. Molecular Therapy 32, 2892–2904 (2024).

9. Dustin, M. L. The Immunological Synapse. Cancer Immunol Res 2, 1023–1033 (2014).

10. van Oostrum, M. et al. Surfaceome dynamics reveal proteostasis-independent reorganization of neuronal surface proteins during development and synaptic plasticity. Nat Commun 11, 4990 (2020).

11. Pelletier, J., Thomas, G. & Volarević, S. Ribosome biogenesis in cancer: new players and therapeutic avenues. Nat Rev Cancer 18, 51–63 (2018).

12. Vangoor, V. R. et al. Compartment-specific small non-coding RNA changes and nucleolar defects in human mesial temporal lobe epilepsy. Acta Neuropathol 148, 61 (2024).

13. Andersen, J. S. et al. Directed Proteomic Analysis of the Human Nucleolus. Current Biology 12, 1–11 (2002).

14. Scherl, A. et al. Functional proteomic analysis of human nucleolus. Mol Biol Cell 13, 4100–4109 (2002).

15. Lundberg, E. & Borner, G. H. H. Spatial proteomics: a powerful discovery tool for cell biology. Nat Rev Mol Cell Biol 20, 285–302 (2019).

16. Constantin, D., Dubuis, G., Conde-Rubio, M. D. C. & Widmann, C. APOBEC3C, a nucleolar protein induced by genotoxins, is excluded from DNA damage sites. The FEBS Journal 289, 808–831 (2022).

17. Liu, Y. et al. Proximity Chemistry in Living Systems. CCS Chem 5, 802–813 (2023).

18. Kim, D. I. et al. Probing nuclear pore complex architecture with proximity-dependent biotinylation. Proceedings of the National Academy of Sciences 111, E2453–E2461 (2014).

19. Rhee, H.-W. et al. Proteomic Mapping of Mitochondria in Living Cells via Spatially-Restricted Enzymatic Tagging. Science 339, 1328–1331 (2013).

20. Floyd, B. M. et al. Mapping the nanoscale organization of the human cell surface proteome reveals new functional associations and surface antigen clusters. Preprint at 10.1101/2025.02.12.637979 (2025).

21. Lee, S.-Y. et al. Directed evolution of LaccID for cell surface proximity labeling and electron microscopy. Nat Chem Biol 21, 1895–1905 (2025).

22. Go, C. D. et al. A proximity-dependent biotinylation map of a human cell. Nature 595, 120–124 (2021).

23. Qin, W. et al. Dynamic mapping of proteome trafficking within and between living cells by TransitID. Cell 186, 3307–3324.e30 (2023).

24. Roux, K. J., Kim, D. I., Raida, M. & Burke, B. A promiscuous biotin ligase fusion protein identifies proximal and interacting proteins in mammalian cells. J Cell Biol 196, 801–810 (2012).

25. Branon, T. C. et al. Efficient proximity labeling in living cells and organisms with TurboID. Nat Biotechnol 36, 880–887 (2018).

26. Gao, J. et al. Nucleolar beacon for monitoring nucleolar morphology and proteomics in living cells. Sci Adv 11, eadv7795 (2025).

27. Martell, J. D. et al. Engineered ascorbate peroxidase as a genetically encoded reporter for electron microscopy. Nat Biotechnol 30, 1143–1148 (2012).

28. Lam, S. S. et al. Directed evolution of APEX2 for electron microscopy and proximity labeling. Nat Methods 12, 51–54 (2015).

29. Dang, T. et al. Endogenous cell membrane interactome mapping for the GLP-1 receptor in different cell types. Nat Chem Biol 21, 256–267 (2025).

30. Kotani, N. et al. Biochemical visualization of cell surface molecular clustering in living cells. Proceedings of the National Academy of Sciences 105, 7405–7409 (2008).

31. Li, S. et al. Amplifying antigen-induced cellular responses with proximity labelling. Nature 647, 506–516 (2025).

32. Geri, J. B. et al. Microenvironment mapping via Dexter energy transfer on immune cells. Science 367, 1091–1097 (2020).

33. Lin, Z. et al. Multiscale photocatalytic proximity labeling reveals cell surface neighbors on and between cells. Science 385, eadl5763 (2024).

34. Lin, Z. et al. Temporal photoproximity labeling of ligand-activated EGFR neighborhoods using MultiMap. Nat Chem Biol 22, 192–204 (2026).

35. Liu, Z. et al. Spatially resolved cell tagging and surfaceome labeling via targeted photocatalytic decaging. Chem 8, 2179–2191 (2022).

36. Knutson, S. D. et al. Parallel Proteomic and Transcriptomic Microenvironment Mapping (μMap) of Nuclear Condensates in Living Cells. J Am Chem Soc 147, 488–497 (2025).

37. Pan, C. R., Knutson, S. D., Huth, S. W. & MacMillan, D. W. C. microMap proximity labeling in living cells reveals stress granule disassembly mechanisms. Nat Chem Biol 21, 490–500 (2025).

38. Wang, R., et al. Bioluminescence-Activated Proximity Labeling for Spatial Multi-Omics. Preprint at 10.2139/ssrn.5012217 (2024).

39. Zou, P. et al. Directed evolution of a genetically encoded photocatalyst for temporally resolved proximity labeling of subcellular RNAs and proteins. Preprint at 10.21203/rs.3.rs-6890342/v1 (2025).

40. Hananya, N., Ye, X., Koren, S. & Muir, T. W. A genetically encoded photoproximity labeling approach for mapping protein territories. Proc. Natl. Acad. Sci. U.S.A. 120, e2219339120 (2023).

41. Ogawa, L. M. & Baserga, S. J. Crosstalk between the nucleolus and the DNA damage response. Mol Biosyst 13, 443–455 (2017).

42. Pani, S., Qiu, T., Kentala, K., Azizi, S.-A. & Dickinson, B. C. Bioorthogonal masked acylating agents for proximity-dependent RNA labelling. Nat. Chem. 16, 717–726 (2024).

43. Thul, P. J. et al. A subcellular map of the human proteome. Science 356, eaal3321 (2017).

44. The UniProt Consortium et al. UniProt: the Universal Protein Knowledgebase in 2025. Nucleic Acids Research 53, D609–D617 (2025).

45. Ogorek, A. N. et al. Directed Evolution of Enzymes for Bioorthogonal Chemistry Using Acid Chloride Proximity Labeling. ACS Cent. Sci. 12, 185–196 (2026).

46. Chen, Z. et al. Mapping Core Components of Membrane-less Organelles in Living Cells by Phase-APEX2 Proximity Labeling. Preprint at 10.64898/2025.12.17.694854 (2025).

47. Sargiacomo, M., Lisanti, M., Graeve, L., Le Bivic, A. & Rodriguez-Boulan, E. Integral and peripheral protein composition of the apical and basolateral membrane domains in MDCK cells. J Membr Biol 107, 277–286 (1989).

48. Orlova, A. et al. Tumor Imaging Using a Picomolar Affinity HER2 Binding Affibody Molecule. Cancer Res 66, 4339–4348 (2006).

49. Steiner, D., Forrer, P. & Plückthun, A. Efficient Selection of DARPins with Sub-nanomolar Affinities using SRP Phage Display. Journal of Molecular Biology 382, 1211–1227 (2008).

50. Oughtred, R. et al. The BioGRID database: A comprehensive biomedical resource of curated protein, genetic, and chemical interactions. Protein Science 30, 187–200 (2021).

51. Bartholow, T. G. et al. Photoproximity Labeling from Single Catalyst Sites Allows Calibration and Increased Resolution for Carbene Labeling of Protein Partners In Vitro and on Cells. ACS Cent. Sci. 10, 199–208 (2024).

52. Knutson, S. D. et al. Micromapping (μMap) of HER2 Across Human Breast Cancers: Photocatalytic Proximity Labeling Identifies Primary Resistance Mechanisms and Functional Interactors. bioRxiv 2025.06.10.658685 (2025) doi:10.1101/2025.06.10.658685.

53. Stern, D. F. & Kamps, M. P. EGF-stimulated tyrosine phosphorylation of p185neu: a potential model for receptor interactions. EMBO J 7, 995–1001 (1988).

54. Wada, T., Qian, X. L. & Greene, M. I. Intermolecular association of the p185neu protein and EGF receptor modulates EGF receptor function. Cell 61, 1339–1347 (1990).

55. Goldman, R., Ben Levy, R., Peles, E. & Yarden, Y. Heterodimerization of the erbB-1 and erbB-2 receptors in human breast carcinoma cells: a mechanism for receptor transregulation. Biochemistry 29, 11024–11028 (1990).

56. Ritch, P. A., Carroll, S. L. & Sontheimer, H. Neuregulin-1 Enhances Motility and Migration of Human Astrocytic Glioma Cells*. Journal of Biological Chemistry 278, 20971–20978 (2003).

57. Ma, X. et al. CCT2 is an aggrephagy receptor for clearance of solid protein aggregates. Cell 185, 1325–1345.e22 (2022).

58. Guha, D. et al. Integrin-EGFR interaction regulates anoikis resistance in colon cancer cells. Apoptosis 24, 958–971 (2019).

59. Wang, B. et al. EGFR regulates iron homeostasis to promote cancer growth through redistribution of transferrin receptor 1. Cancer Letters 381, 331–340 (2016).

60. Wakahara, K. et al. Bikunin down-regulates heterodimerization between CD44 and growth factor receptors and subsequently suppresses agonist-mediated signaling. J of Cellular Biochemistry 94, 995–1009 (2005).

61. Zimmermann, M., Zouhair, A., Azria, D. & Ozsahin, M. The epidermal growth factor receptor (EGFR) in head and neck cancer: its role and treatment implications. Radiat Oncol 1, 11 (2006).

62. Miller, E. W., Tulyathan, O., Isacoff, E. Y. & Chang, C. J. Molecular imaging of hydrogen peroxide produced for cell signaling. Nat Chem Biol 3, 263–267 (2007).

63. Mehdi, M. Z., Pandey, N. R., Pandey, S. K. & Srivastava, A. K. H2O2-induced phosphorylation of ERK1/2 and PKB requires tyrosine kinase activity of insulin receptor and c-Src. Antioxid Redox Signal 7, 1014–1020 (2005).

64. Goldkorn, T. et al. EGF-Receptor phosphorylation and signaling are targeted by H2O2 redox stress. Am J Respir Cell Mol Biol 19, 786–798 (1998).

65. Song, S. et al. D-dopachrome tautomerase contributes to lung epithelial repair via atypical chemokine receptor 3-dependent Akt signaling. eBioMedicine 68, 103412 (2021).

66. Merk, M. et al. The D-dopachrome tautomerase (DDT) gene product is a cytokine and functional homolog of macrophage migration inhibitory factor (MIF). Proceedings of the National Academy of Sciences 108, E577–E585 (2011).

67. Zhong, S. et al. Lung Tumor Suppressor GPRC5A Binds EGFR and Restrains Its Effector Signaling. Cancer Res 75, 1801–1814 (2015).

68. Tao, Y. et al. Endogenous cGMP-dependent protein kinase reverses EGF-induced MAPK/ERK signal transduction through phosphorylation of VASP at Ser239. Oncol Lett 4, 1104–1108 (2012).

69. Carpenter, G. & Ji, Q. Phospholipase C-γ as a Signal-Transducing Element. Experimental Cell Research 253, 15–24 (1999).

70. Bellizzi, A. et al. The scaffolding protein NHERF1 sensitizes EGFR-dependent tumor growth, motility and invadopodia function to gefitinib treatment in breast cancer cells. Int J Oncol 46, 1214–1224 (2015).

71. Zhang, X. et al. Identifying novel targets of oncogenic EGF receptor signaling in lung cancer through global phosphoproteomics. Proteomics 15, 340–355 (2015).

72. Killarney, S. T. et al. PKN2 Is a Dependency of the Mesenchymal-like Cancer Cell State. Cancer Discov 15, 595–615 (2025).

73. Basset, J., Marchal, L. & Hovnanian, A. EGFR Signaling Is Overactive in Pachyonychia Congenita: Effective Treatment with Oral Erlotinib. Journal of Investigative Dermatology 143, 294–304.e8 (2023).

74. Tarcic, G. et al. An Unbiased Screen Identifies DEP-1 Tumor Suppressor as a Phosphatase Controlling EGFR Endocytosis. Current Biology 19, 1788–1798 (2009).

75. Wang, C. et al. PKCζ phosphorylates VASP to mediate chemotaxis in breast cancer cells. Experimental Cell Research 433, 113823 (2023).

76. Antonyak, M. A. et al. Tissue Transglutaminase Is an Essential Participant in the Epidermal Growth Factor-stimulated Signaling Pathway Leading to Cancer Cell Migration and Invasion. Journal of Biological Chemistry 284, 17914–17925 (2009).

77. Marshall, M. R. et al. VAMP8-dependent fusion of recycling endosomes with the plasma membrane facilitates T lymphocyte cytotoxicity. J Cell Biol 210, 1047–1063 (2015).

78. Getsios, S. et al. Coordinated expression of desmoglein 1 and desmocollin 1 regulates intercellular adhesion. Differentiation 72, 419–433 (2004).

79. Lapcik, P. et al. Desmocollin-1 is associated with pro-metastatic phenotype of luminal A breast cancer cells and is modulated by parthenolide. Cell Mol Biol Lett 28, 68 (2023).

80. Sepulveda, J. L. & Wu, C. The parvins. Cell Mol Life Sci 63, 25–35 (2005).

81. Lala, T. & Hall, R. A. Adhesion G protein-coupled receptors: structure, signaling, physiology, and pathophysiology. Physiol Rev 102, 1587–1624 (2022).

82. Guleria, V. S., Quadri, N., Prasad, K., Das, R. & Upadhyai, P. Early insights into the role of Exoc6B associated with spondyloepimetaphyseal dysplasia with joint laxity type 3 in primary ciliogenesis and chondrogenic differentiation in vitro. Mol Biol Rep 51, 274 (2024).

83. Ming, X.-Y. et al. RHCG Suppresses Tumorigenicity and Metastasis in Esophageal Squamous Cell Carcinoma via Inhibiting NF-κB Signaling and MMP1 Expression. Theranostics 8, 185–198 (2018).

84. Wang, D.-G., Li, T.-M. & Liu, X. RHCG suppresses cervical cancer progression through inhibiting migration and inducing apoptosis regulated by TGF-β1. Biochemical and Biophysical Research Communications 503, 86–93 (2018).

85. Garcia-Mata, R., Boulter, E. & Burridge, K. The ‘invisible hand’: regulation of RHO GTPases by RHOGDIs. Nat Rev Mol Cell Biol 12, 493–504 (2011).

86. DerMardirossian, C., Rocklin, G., Seo, J.-Y. & Bokoch, G. M. Phosphorylation of RhoGDI by Src Regulates Rho GTPase Binding and Cytosol-Membrane Cycling. MBoC 17, 4760–4768 (2006).

87. Lin, H. et al. BAG3 Regulation of RAB35 Mediates the Endosomal Sorting Complexes Required for Transport/Endolysosome Pathway and Tau Clearance. Biol Psychiatry 92, 10–24 (2022).

88. McClintock, J. L. & Ceresa, B. P. Transforming Growth Factor-α Enhances Corneal Epithelial Cell Migration by Promoting EGFR Recycling. Invest. Ophthalmol. Vis. Sci. 51, 3455 (2010).

89. Nászai, M. et al. RAL GTPases mediate EGFR-driven intestinal stem cell proliferation and tumourigenesis. eLife 10, e63807.

90. Weng, M.-S., Chang, J.-H., Hung, W.-Y., Yang, Y.-C. & Chien, M.-H. The interplay of reactive oxygen species and the epidermal growth factor receptor in tumor progression and drug resistance. J Exp Clin Cancer Res 37, 61 (2018).

91. Singh, B. et al. Extracellular Histones as Exosome Membrane Proteins Regulated by Cell Stress. Journal of Extracellular Vesicles 14, e70042 (2025).

92. Singh, A., Verma, S., Modak, S. B., Chaturvedi, M. M. & Purohit, J. S. Extra-nuclear histones: origin, significance and perspectives. Mol Cell Biochem 477, 507–524 (2022).

93. Wortzel, I. et al. Unique structural configuration of EV-DNA primes Kupffer cell-mediated antitumor immunity to prevent metastatic progression. Nat Cancer 5, 1815–1833 (2024).

94. Swaney, D. L. et al. A protein network map of head and neck cancer reveals PIK3CA mutant drug sensitivity. Science 374, eabf2911 (2021).

95. Keerthikumar, S. et al. ExoCarta: A Web-Based Compendium of Exosomal Cargo. Journal of Molecular Biology 428, 688–692 (2016).

96. Hughes, C. S. et al. Single-pot, solid-phase-enhanced sample preparation for proteomics experiments. Nat Protoc 14, 68–85 (2019).

97. Yang, Z. et al. Spatial barcoding reveals reaction radii and contact-dependent mechanism of proximity labeling. Nat Chem Biol 1–10 (2025) doi:10.1038/s41589-025-02086-w.

98. Zhang, Z. et al. Spatiotemporally resolved mapping of extracellular proteomes via in vivo-compatible TyroID. Nat Commun 16, 2553 (2025).

99. Boskovic, F., Gupta, P. D., Zhang, J., Krishnan, Y. & Szostak, J. W. A nucleic acid labeling chemistry reveals surface DNA on exosomes. bioRxiv 2025.11.18.689134 (2025) doi:10.1101/2025.11.18.689134.

100. Flynn, R. A. et al. Small RNAs are modified with N-glycans and displayed on the surface of living cells. Cell 184, 3109–3124.e22 (2021).

