## Supplementary material for "Acid chloride-based proximity labeling maps dynamic protein neighborhoods": SI

**ryan.mcclure@biohub.org, dickinson@uchicago.edu*



**Supplementary Table 1.** Comparison of cell surface proximity labeling technologies
**Supplementary Fig. 1.** In vitro protein labeling by BS2/AC-2
**Supplementary Fig. 2.** BS2 activity after self-labeling with AC-2
**Supplementary Fig. 3.** Proximity-dependent labeling assessed by BSA titration
**Supplementary Table 2.** LC-MS/MS identification of AC-2 modification sites in BSA and BS2
**Supplementary Fig. 4**. AC-2-labeled BSA peptides identified by LC-MS/MS
**Supplementary Fig. 5**. GO analysis of nuclear and nucleolar proteins
**Supplementary Fig. 6**. AC-2 and AC-6 labeling of BSA in vitro
**Supplementary Fig. 7:** Cytosolic labeling by AC-2, but not AC-6
**Supplementary Fig. 8.** Expression and purification of BS2-binder fusions
**Supplementary Fig. 9.** Activity of BS2-binder fusions
**Supplementary Fig. 10.** HER2-specific labeling in HEK293T cells
**Supplementary Fig. 11.** Quantification of HER2-specific labeling in HEK293T cells
**Supplementary Fig. 12.** Colocalization of HER2, BS2-binder and AC-6 in HEK293T cells
**Supplementary Fig. 13**. Optimization of post-BS2 wash conditions
**Supplementary Fig. 14.** EGFR-specific labeling in HEK293T cells
**Supplementary Fig. 15.** Quantification of EGFR-specific labeling in HEK293T-EGFR cells
**Supplementary Fig. 16.** Colocalization of EGFR, BS2-binder and AC-6 in HEK293T-EGFR cells
**Supplementary Fig. 17.** HER2-specific labeling in BT474 cells
**Supplementary Fig. 18.** Quantification of HER2-specific labeling in BT474 cells
**Supplementary Fig. 19.** Colocalization of HER2, BS2-binder and AC-6 in BT474 cells
**Supplementary Fig. 20.** HER2-specific labeling in SKBR3 cells
**Supplementary Fig. 21.** Quantification of HER2-specific labeling in SKBR3 cells
**Supplementary Fig. 22.** Colocalization of HER2, BS2-binder and AC-6 in SKBR3 cells
**Supplementary Fig. 23.** EGFR-specific labeling in A431 cells
**Supplementary Fig. 24.** Quantification of EGFR-specific labeling in A431 cells
**Supplementary Fig. 25.** Colocalization of EGFR, BS2-binder and AC-6 in A431 cells
**Supplementary Fig. 26.** Line scans of AC-6 labeling in BT474 cells with H2a-BS2
**Supplementary Fig. 27.** Line scans of AC-6 labeling in BT474 cells with H2d-BS2
**Supplementary Fig. 28.** Line scans of AC-6 labeling in SKBR3 cells with H2a-BS2
**Supplementary Fig. 29.** Line scans of AC-6 labeling in SKBR3 cells with H2d-BS2
**Supplementary Fig. 30.** Line scans of AC-6 labeling in A431 cells with Ed-BS2
**Supplementary Fig. 31.** Cell-surface labeling by BAP-ID vs trastuzumab-HRP
**Supplementary Fig. 32.** Quantification of BAP-ID vs trastuzumab-HRP labeling
**Supplementary Fig. 33.** Western blot of BAP-ID vs trastuzumab-HRP labeling
**Supplementary Fig. 34.** AC-6 labeling with BS2-HER2 fusions in SKBR3 cells
**Supplementary Fig. 35.** Streptavidin IP of BAP-labeled SKBR3 lysates
**Supplementary Fig. 36.** Streptavidin blot of BAP labeling in A431 cells
**Supplementary Fig. 37.** Streptavidin IP of BAP-labeled A431 lysates

**Supplementary Fig. 38.** Streptavidin blot of BT474 lysates used for proteomics
**Supplementary Fig. 39.** Categorization of BT474 BAP-ID proteins
**Supplementary Fig. 40.** GO analysis of BS2-H2a-exclusive HER2 BAP-ID proteins
**Supplementary Fig. 41.** GO analysis of enriched HER2 BAP-ID proteins in BT474 cells
**Supplementary Fig. 42.** Overlap of HER2 neighbors across proximity labeling technologies
**Supplementary Fig. 43.** HER2 neighbors across proximity labeling technologies
**Supplementary Fig. 44.** HER2 BioGRID interactors across proximity labeling technologies
**Supplementary Fig. 45.** CCT2 immunofluorescence in BT474 cells
**Supplementary Fig. 46.** Streptavidin blot of A431 lysates used for proteomics
**Supplementary Fig. 47.** Categorization of A431 BAP-ID proteins
**Supplementary Fig. 48.** Streptavidin pulldown of ITGB1 and TFRC in A431 cells
**Supplementary Fig. 49.** GO analysis of EGFR BAP-ID proteins in A431 cells
**Supplementary Fig. 50.** EGFR neighbors across proximity labeling technologies
**Supplementary Fig. 51.** EGFR and HER2 interactors across proximity labeling technologies
**Supplementary Fig. 52.** Overlap of EGFR neighbors across proximity labeling technologies
**Supplementary Fig. 53.** HER2-directed BAP labeling in A431-HER2 cells
**Supplementary Fig. 54.** Quantification of HER2-directed BAP labeling in A431-HER2 cells
**Supplementary Fig. 55.** Volcano plot of HER2-proximal proteins in A431-HER2 cells
**Supplementary Fig. 56.** EGFR neighbors in A431 vs HER2 neighbors in A431-HER2 cells
**Supplementary Fig. 57.** BAP labeling of starved and stimulated A431-HER2 cells
**Supplementary Fig. 58.** Streptavidin blot of A431-HER2 lysates used for dynamic proteomics
**Supplementary Fig. 59.** pERK blot of starved and stimulated A431-HER2 lysates
**Supplementary Fig. 60.** Dynamic HER2 neighbors in A431-HER2 cells
**Supplementary Fig. 61.** Dynamic labeling in the EGF 2-min dataset
**Supplementary Fig. 62.** Dynamic labeling in the EGF 5-min dataset
**Supplementary Fig. 63.** Dynamic labeling in the TGFα 5-min dataset
**Supplementary Fig. 64.** Dynamic labeling in the $H_2O_2$ 5-min dataset
**Supplementary Fig. 65.** Stimulant-specific dynamic HER2 neighbors
**Supplementary Fig. 66.** A431-HER2-H1-0 cell line expressing dual-tagged H1-0
**Supplementary Fig. 67.** Dual-tagged H1-0 in non-permeabilized cells
**Supplementary Fig. 68.** GLP1R-specific labeling in HEK293T cells with BS2-exenatide
**Supplementary Table 3.** List of plasmids used in this work
**Supplementary Table 4.** List of antibodies used in this work
**Supplementary Fig. 69.** Synthesis of AC-6
**Supplementary Fig. 70.** LC-MS spectrum of AC-6
**Supplementary Fig. 71.** $^1H$–$^1H$ COSY spectrum of AC-6
**Supplementary Fig. 72.** $^1H$ NMR spectrum of AC-6
**Supplementary Fig. 73.** $^{13}C$ NMR spectrum of AC-6
**References**

<table>
<tr><th colspan="9">Extracellular Proximity labeling (PL) overview</th></tr>
<tr><th>PL</th><th>Catalyst</th><th>Kcat/Km $M^{-1}s^{-1}$</th><th>Reactive intermediate</th><th>Modification sites</th><th>Example</th><th>Labeling steps: catalyst/probe</th><th># of Washes</th><th>Limitations to study dynamic interactors on cell surface</th></tr>
<tr><td>APEX2</td><td rowspan="3">Peroxidase</td><td>$1.8 \times 10^5$</td><td rowspan="4">phenoxyl radicals</td><td rowspan="4">Mostly Y,<br>in some cases, W, H, C</td><td>APEX2-LPETG(1)</td><td>cholesterol - 1h<br>purified protein - 1h<br>probe labeling - 1min</td><td>9x</td><td>Toxicity of $H_2O_2$</td></tr>
<tr><td>APEX</td><td>$6.1 \times 10^4$</td><td>GLP-1-APEX(2)</td><td>purified protein - 5min probe labeling - 1min</td><td>3x</td><td rowspan="2">Dissociated cells-pretreatment, $H_2O_2$ toxicity</td></tr>
<tr><td>HRP</td><td>$2.4 \times 10^5$</td><td>WGA-HRP(3)</td><td>WGA-HRP - 5min<br>probe labeling - 1min</td><td>5x</td></tr>
<tr><td>Lacc ID</td><td>Laccase</td><td>0.73</td><td>LaccID (4)</td><td>Transfection, probe labeling 1-2h, $O_2$</td><td>4x</td><td>Slow kinetics, poor temporal resolution</td></tr>
<tr><td>BioID</td><td rowspan="2">Biotin ligase</td><td rowspan="6">Unreported</td><td rowspan="2">activated carboxylates</td><td rowspan="2">K</td><td>AirID: FabEGFR (5)</td><td>Purified protein & probe labeling - 2h</td><td rowspan="2">2x</td><td rowspan="2">Slow kinetics, ATP-toxicity, endogenous biotin, limited temporal resolution</td></tr>
<tr><td>Turbo ID</td><td>ePL: TIMP2 (6)</td><td>Transfection, probe labeling: BioID2 -16h, TurboID -1h</td></tr>
<tr><td>Tyro ID</td><td>Tyrosinase</td><td>quinone methides</td><td>K, H, C</td><td>ZHER-BmTYR (7)</td><td>Purified protein-30min<br>probe labeling-20 min</td><td>5x</td><td>Low temporal resolution</td></tr>
<tr><td>µMap</td><td rowspan="2">Iridium complex (Ir)</td><td>carbene (diazirine)</td><td rowspan="3">All</td><td>HER2_ Fab-Ir (8)</td><td>Fab-Ir - 30min<br>probe; blue light - 10min</td><td rowspan="3">7x</td><td rowspan="3">High background necessitates extensive washing, Light-toxicity, dissociated cells</td></tr>
<tr><td>Cat-Ex</td><td>quinone methide</td><td>Cat-Ex (9)</td><td>Fab-Ir - 30min<br>probe; blue light - 15min</td></tr>
<tr><td>Multimap</td><td>Eosin Y</td><td>Diazirine, azide, phenol</td><td>eMultimap (10)</td><td>Ab-Ey - 15min<br>probe labeling - 15min<br>blue light - 10min</td></tr>
<tr><td>BAP</td><td>BS2 Esterase</td><td>$6.2 \times 10^5$</td><td>acyl chlorides</td><td>K,H,C, Y, T, S</td><td>BAP-ID</td><td>purified protein - 2min, probe labeling -20s</td><td>2x</td><td>unexplored</td></tr>
</table>

**Supplementary Table 1**: **Comparison of cell surface proximity labeling technologies.**

This Supplementary Table ummarizes the biochemical characteristics, temporal resolution, and experimental trade-offs of various enzyme- and chemical-based proximity labeling methods. Modification sites are indicated by single-letter amino acid codes (Y: Tyrosine; W: Tryptophan; H: Histidine; C: Cysteine; K: Lysine; T: Threonine; S: Serine). Abbreviations: HRP, horseradish peroxidase;

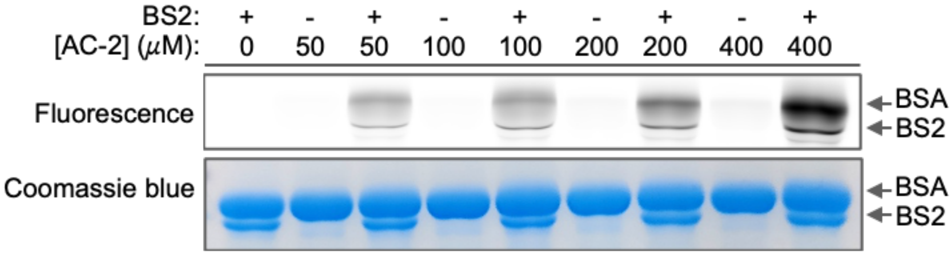


**Supplementary Fig. 1: *In-vitro* protein labeling with BS2/AC-2 probe.**

In vitro labeling of BSA across a concentration gradient of the AC-2 probe. BS2 (300nM) is incubated with AC-2 (0-400 μM) for 5 min. Reactions are quenched via acetone precipitation at -20°C for 12 h. Pellets are suspended and subjected to copper-catalyzed azide-alkyne cycloaddition (click chemistry) with $TAMRA\text{-}N_3$. Samples are resolved by SDS-PAGE, and labeling activity was monitored by fluorescence imaging. Total protein loading is visualized by Coomassie Brilliant Blue staining.

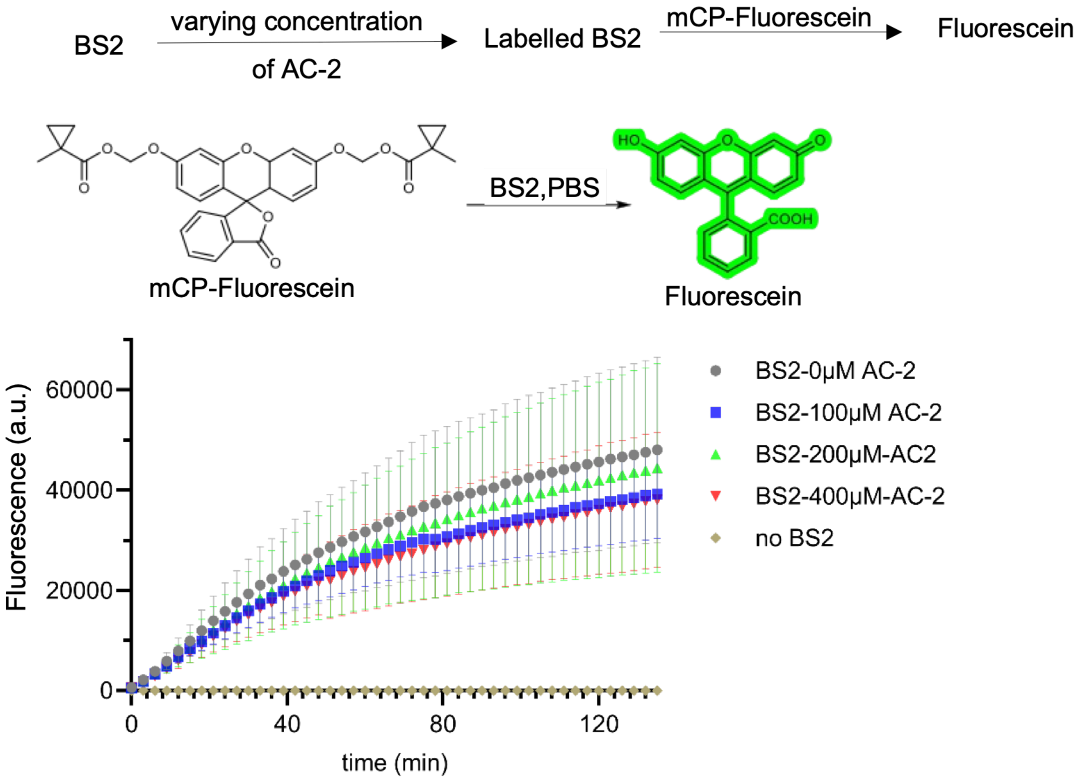


**Supplementary Fig. 2: BS2 activity after self-labeling with AC-2**

Plate-reader-based kinetic assay of BS2 activity. 200 nM BS2 is incubated with varied concentrations of AC-2 probe for 15 min. Labelled BS2 was then incubated with 20 μM mCp-fluorescein substrate, and unmasking activity (fluorescence) was measured every 3 min up to 2h in a microplate reader. n = 4 different experiments, run in parallel. Error bars represent standard deviation. a.u. refers to arbitrary units.

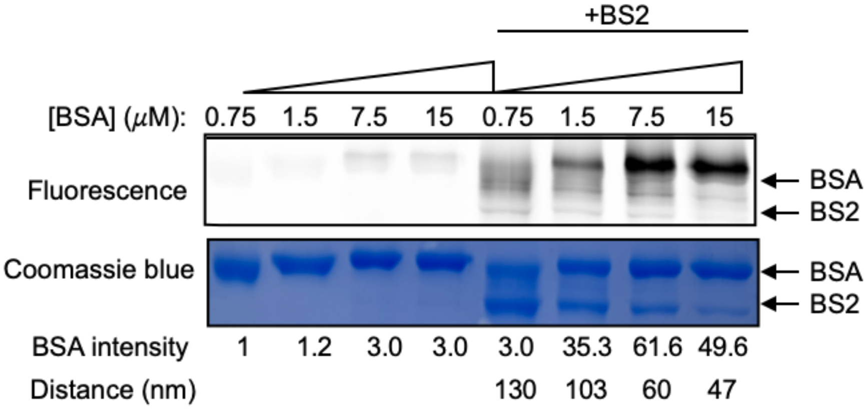


**Supplementary Fig. 3: Proximity-dependent BS2 labeling assessed by BSA titration**

Representative in-gel fluorescence (TAMRA channel) and Coomassie staining of a BS2/AC-2 labelling with varying concentration of BSA. BSA was titrated from 0.75 µM to 15 µM with fixed concentrations of BS2 (200 µM) and AC-2 (100 µM). Post labeling, samples were clicked with TAMRA-azide and concentrations were normalized to equivalent amount of BSA prior to gel loading. TAMRA intensity is normalized to the background signal of the 0.75 µM BSA control in the absence of BS2. The average intermolecular distance (d, in nanometers) is calculated as a function of molar concentration (C) using the formula d = 1.18 / {C^(1/3)}(*11*)

| | **BSA + BS2 + AC-2** | | | **BS2 + AC-2** | | |
| --- | --- | --- | --- | --- | --- | --- |
| | confidence sites | | | confidence sites | | |
| Modified residue | High | Low | Total sites | High | Low | Total sites |
| Lys (K) | 2 | 5 | 7 | 5 | 1 | 6 |
| Ser (S) | 0 | 1 | 1 | 1 | 4 | 5 |
| Thr (T) | 1 | 0 | 1 | 1 | 1 | 2 |
| Tyr (Y) | 0 | 0 | 0 | 1 | 0 | 1 |
| His (H) | 0 | 0 | 0 | 1 | 0 | 1 |
| Cys (C) | 1 | 0 | 1 | 0 | 0 | 0 |
| Total | 4 | 6 | 10 | 9 | 6 | 15 |

**Supplementary Table 2.** LC–MS/MS identification of AC-2 modification sites in BSA and BS2. Summary of AC-2 modification sites identified by LC–MS/MS. Confidence scores were assigned based on reproducibility across two technical replicate LC–MS/MS injections. Modification sites detected in only one replicate were classified as low confidence, whereas those detected in both replicates were classified as high confidence.

**a**

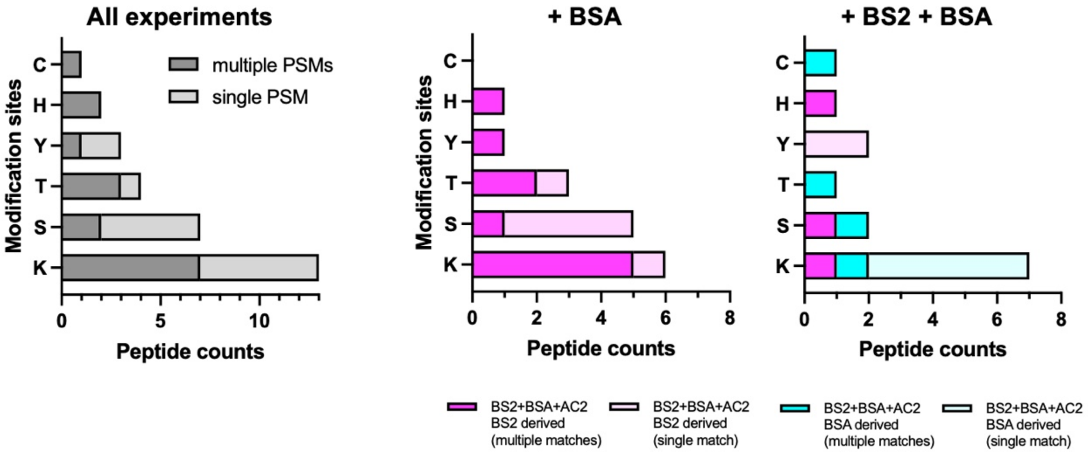



**b,**

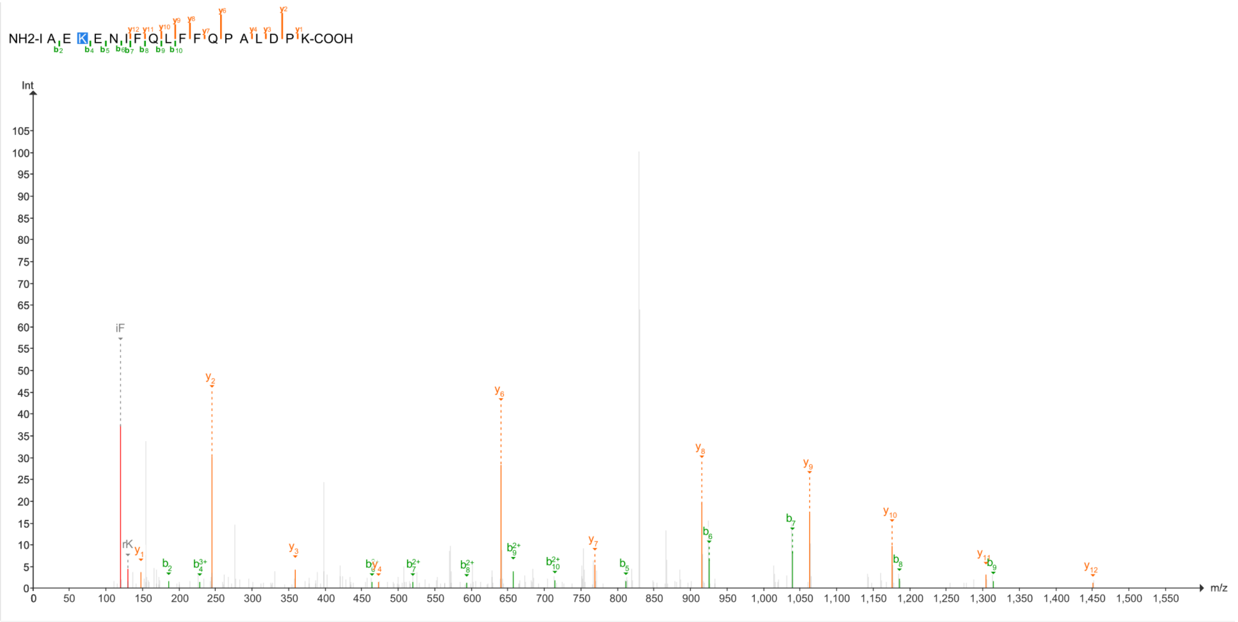



K287 (IAEKENIFQLFFQPALDPK)
Scan 131013, DL4_1
In this spectrum, compare the b2 and b4 ions. The b2 ion (covering I-A) appears at its normal, unmodified mass. The b4 ion (covering I-A-E-K) is heavier by 240.12 Da. Since only two residues — E and K — separate these two ions, and glutamate cannot carry this modification, the mass jump pinpoints the label to K287.

**c,**

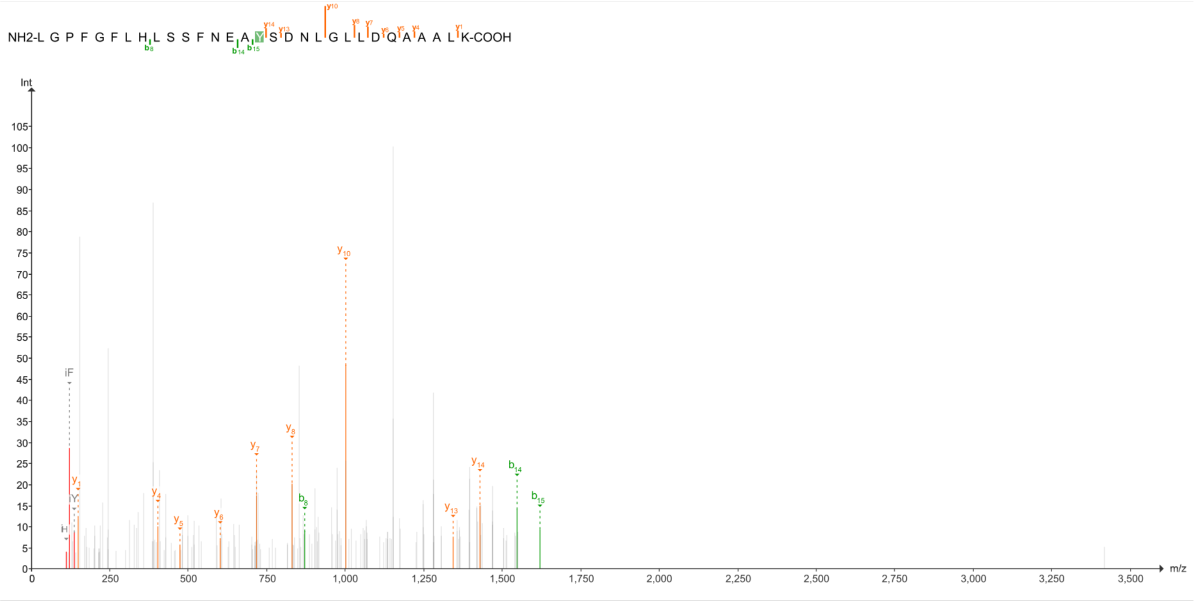


Y173 (LGPFGFLHLSSFNEAYSDNLGLLDQAAALK)
Scan 128600, DL4_2
Similarly, this spectrum doesn't show one ion spanning the modified site directly. b15 (residues 1–15) and y14 (residues 17–30) are both present at their unmodified masses, and together they cover the entire peptide except residue 16 — the tyrosine. With the precursor mass confirming exactly one modification on the peptide, the only unaccounted-for residue, Y173, is where it must sit.

**d,**

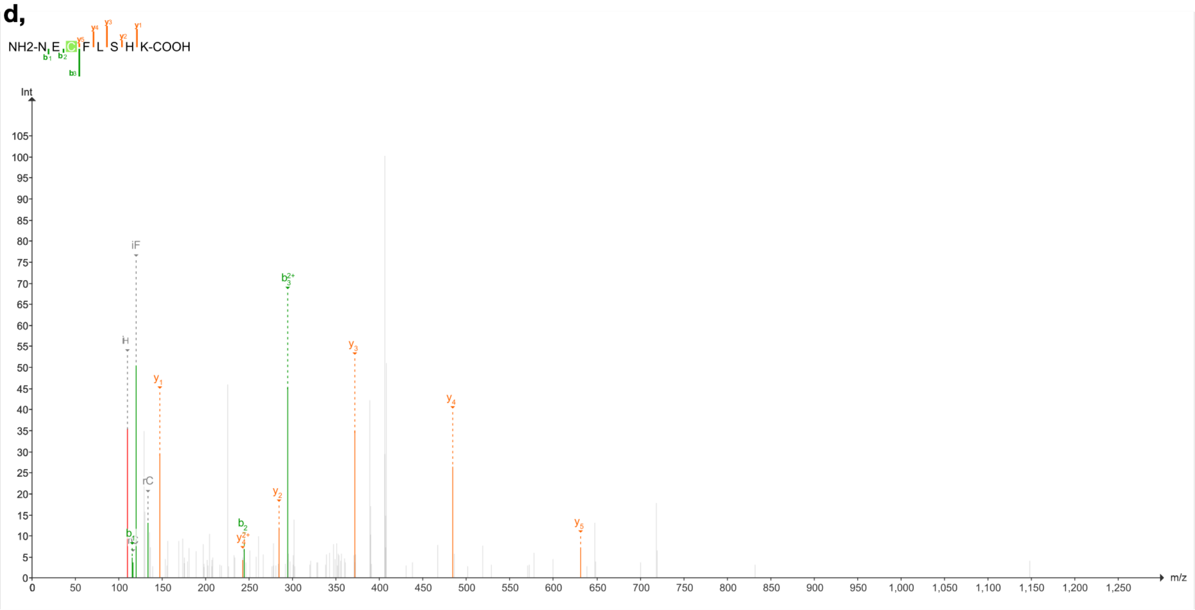


C125 (NECFLSHK)
Scan 13310, DL2_2
This spectrum shows a complete run of consecutive ions — b1, b2, and b3 — rising step by step. The step between b2 (N-E) and b3 (N-E-C) is where the mass jumps by 240.12 Da (on top of the fixed +57.02 Da carbamidomethyl already on the cysteine). Because b1, b2, and b3 are all visible together, the reader can see the shift occur at exactly one residue, with no gap in the ladder.

**e,**

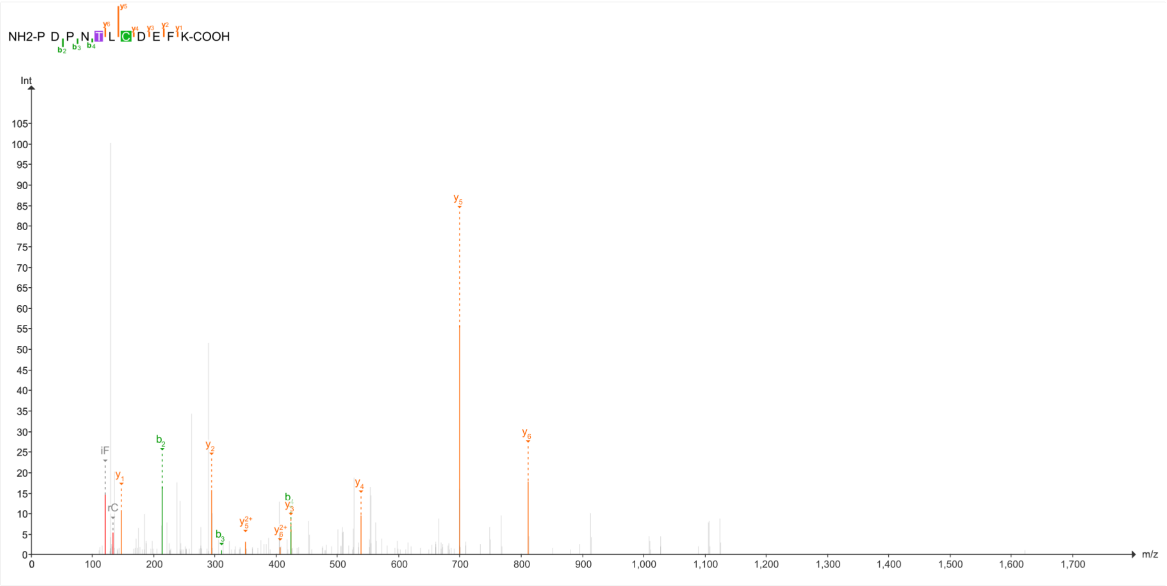


T145 (PDPNTLCDEFK)
Scan 88150, DL2_1
Here, no single ion pair straddles the modified residue directly. Instead, look at b4 (covering P-D-P-N) and y6 (covering L-C-D-E-F-K): both match their normal, unmodified calculated masses. Between them, they account for every residue in the peptide except one — T5. Since the intact precursor mass confirms a single +240.12 Da modification is present somewhere on this peptide, and every other residue has been shown to be unmodified by b4 and y6, the one residue left over, T145, must carry it.

**f,**

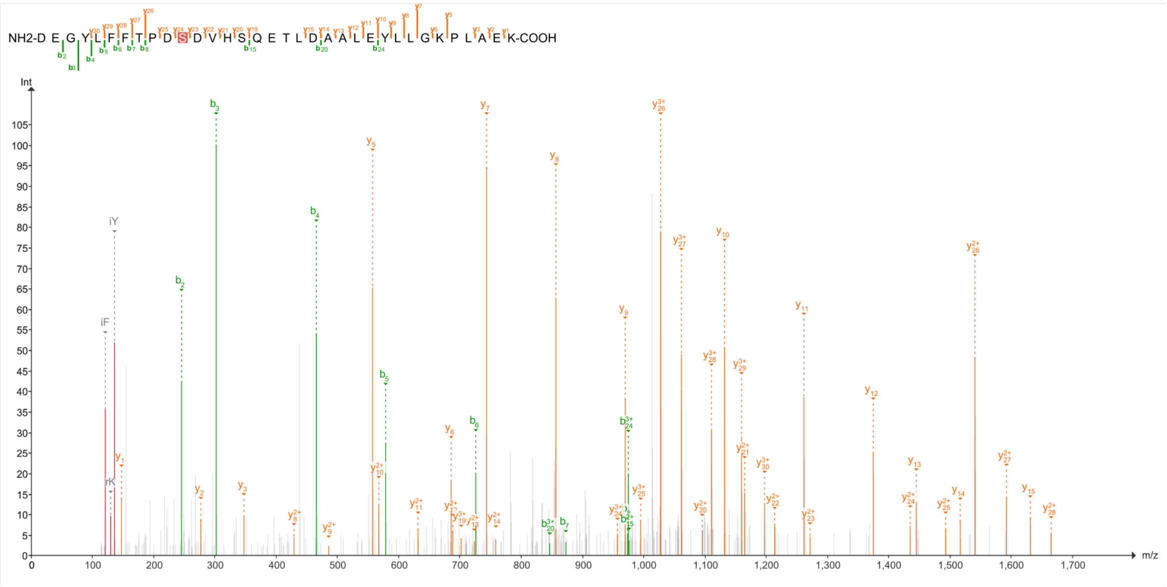


S339 (DEGYLFFTPDSDVHSQETLDAALEYLLGKPLAEK)
Scan 131387, DL4_1
Look at the adjacent y23 and y24 ions. y23 is at its normal unmodified mass; y24, which adds exactly one more residue going toward the N-terminus, is heavier by 240.12 Da. That single added residue is S339, so the shift is directly visible as a one-step jump between two neighboring ions.

**g,**

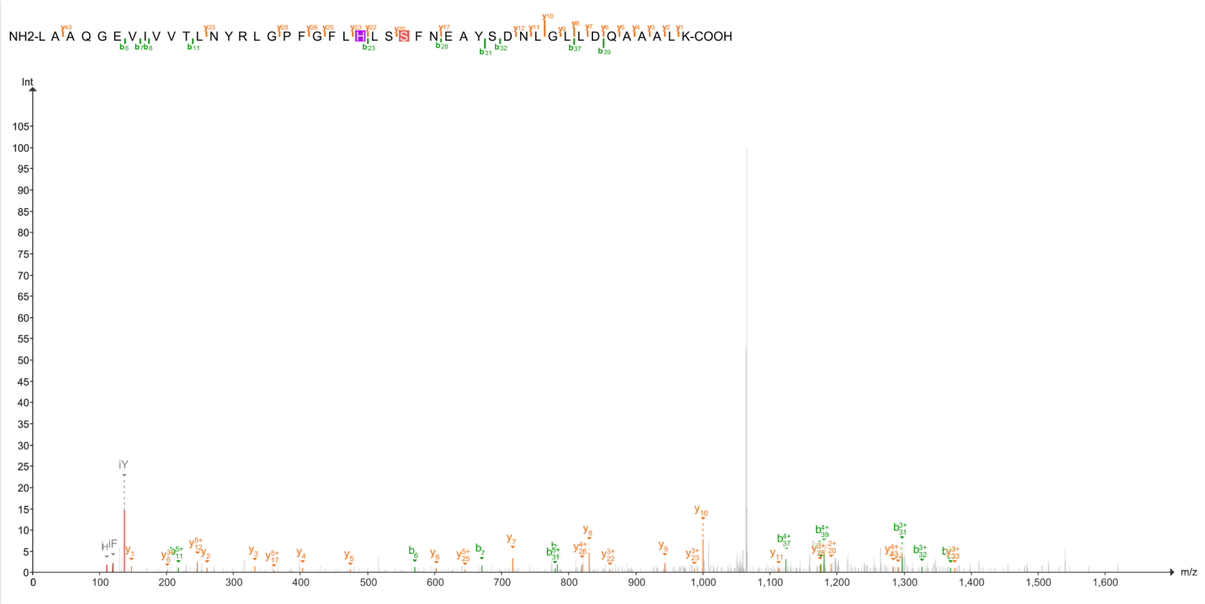



H165 (LAAQGEVIVVTLNYRLGPFGFLHLSSFNEAYSDNLGLLDQAAALK)
Scan 135407, DL4_2
Focus on the y22/y23 pair and the b23 ion. y22 is unmodified; y23, one residue further, is heavier by 240.12 Da — that residue is H165, so the shift is localized directly at this step. Note that this particular peptide carries a second modification elsewhere (S168), which is supported by the overall identification but isn't shown as a separate bracketed step in this image — what the spectrum visually demonstrates is the H165 site specifically.

**Supplementary Fig. 4**. The identification of AC2-labeled BSA peptides by LC/MS/MS

a, A summary of modification-site frequencies by residue type

b-g. Representative MS/MS spectra of AC-2-labeled amino acid residues

**a**, Gene Ontology **biological processes** analysis of **nuclear** BAP enriched proteins

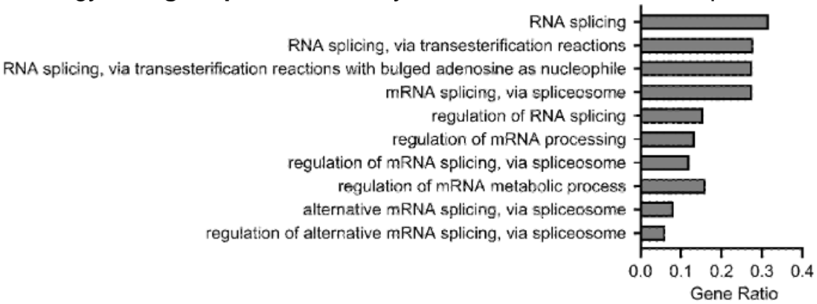


**b**, Gene Ontology **molecular function** analysis of **nuclear** BAP enriched proteins

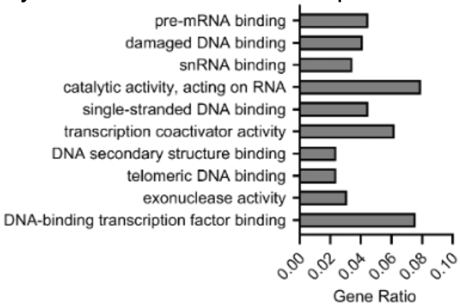


**c**, Gene Ontology biological processes analysis of nucleolar BAP enriched proteins

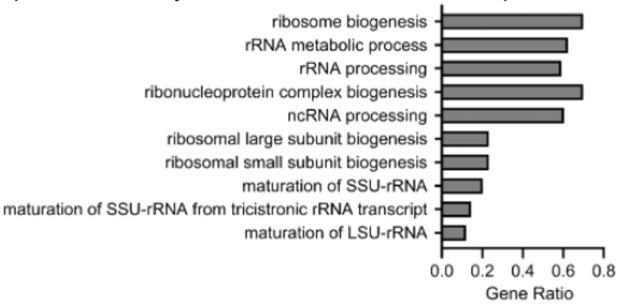


**d**, Gene Ontology **molecular function** analysis of **nucleolar** BAP enriched proteins

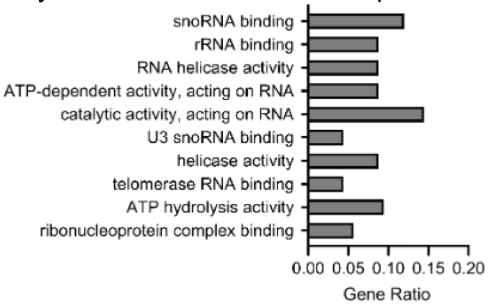


**Supplementary Fig. 5.** Gene Ontology analysis of **f**, nuclear (negatively enriched) and **g**, nucleolar (positively enriched) proteins in volcano plot **Fig 2d**. Top 10 terms with the lowest adj. p-value are plotted, all p.adj < 0.05.

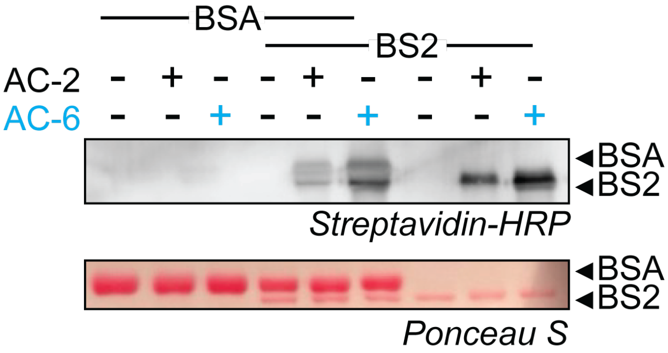


**Supplementary Fig. 6. In vitro comparison of AC-2 and AC-6 labeling of BSA.**

AC-2 and AC-6 labeling of BSA in. BSA (9 μM) is labeled with 50 μM of AC-2 or AC-6 and 200 nM BS2 under identical *in vitro* conditions. AC-2 labeled samples are conjugated to a biotin via click chemistry reaction. Streptavidin-HRP western blot shows probe labeling, and Ponceau S stain shows total protein loading.

**a** **FOV1**

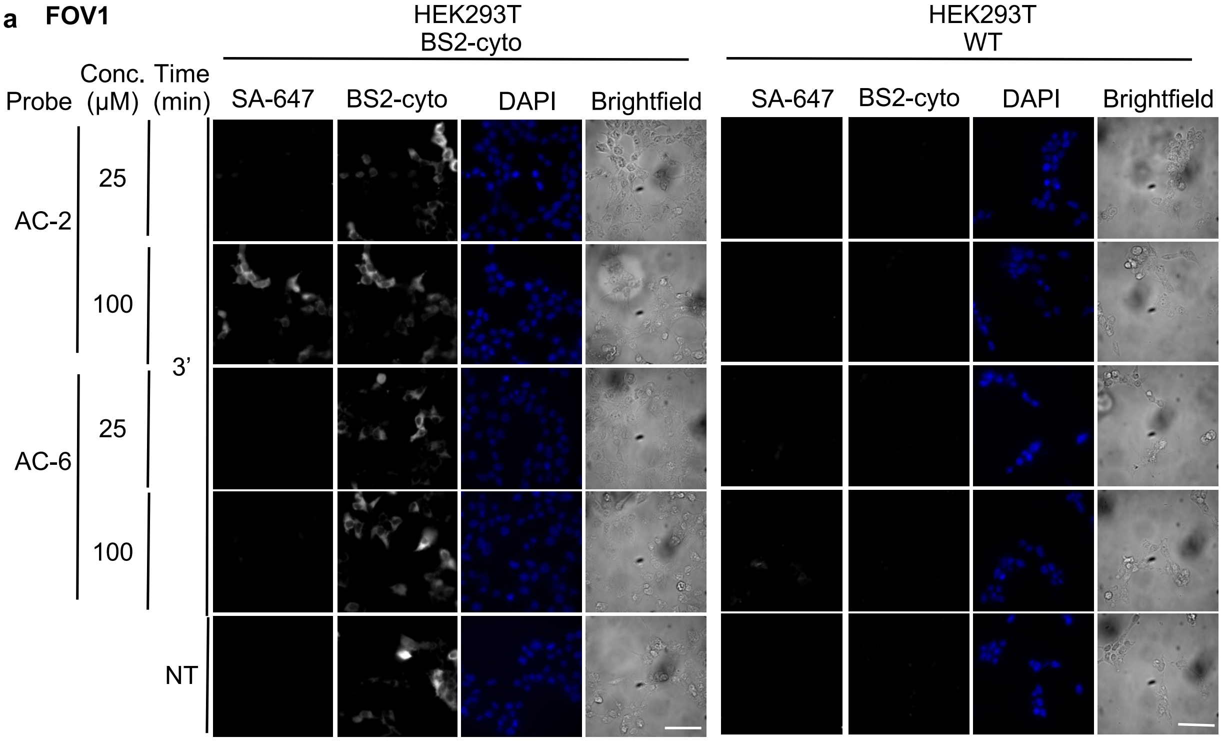

HEK293T BS2-cyto
HEK293T WT
Probe
Conc. (μM)
Time (min)
SA-647
BS2-cyto
DAPI
Brightfield
SA-647
BS2-cyto
DAPI
Brightfield
AC-2
25
100
AC-6
25
100
3’
NT


**b** **FOV2**

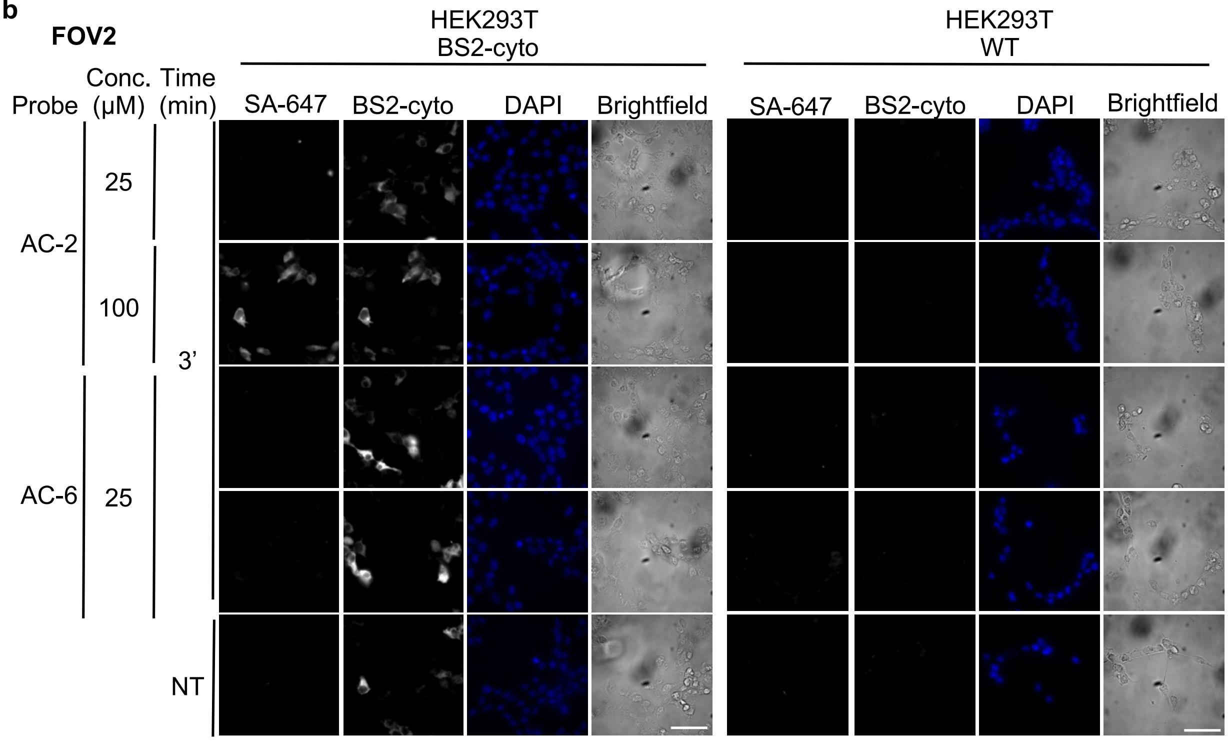

HEK293T BS2-cyto
HEK293T WT
Probe
Conc. (μM)
Time (min)
SA-647
BS2-cyto
DAPI
Brightfield
SA-647
BS2-cyto
DAPI
Brightfield
AC-2
25
100
AC-6
25
3’
NT

**c**

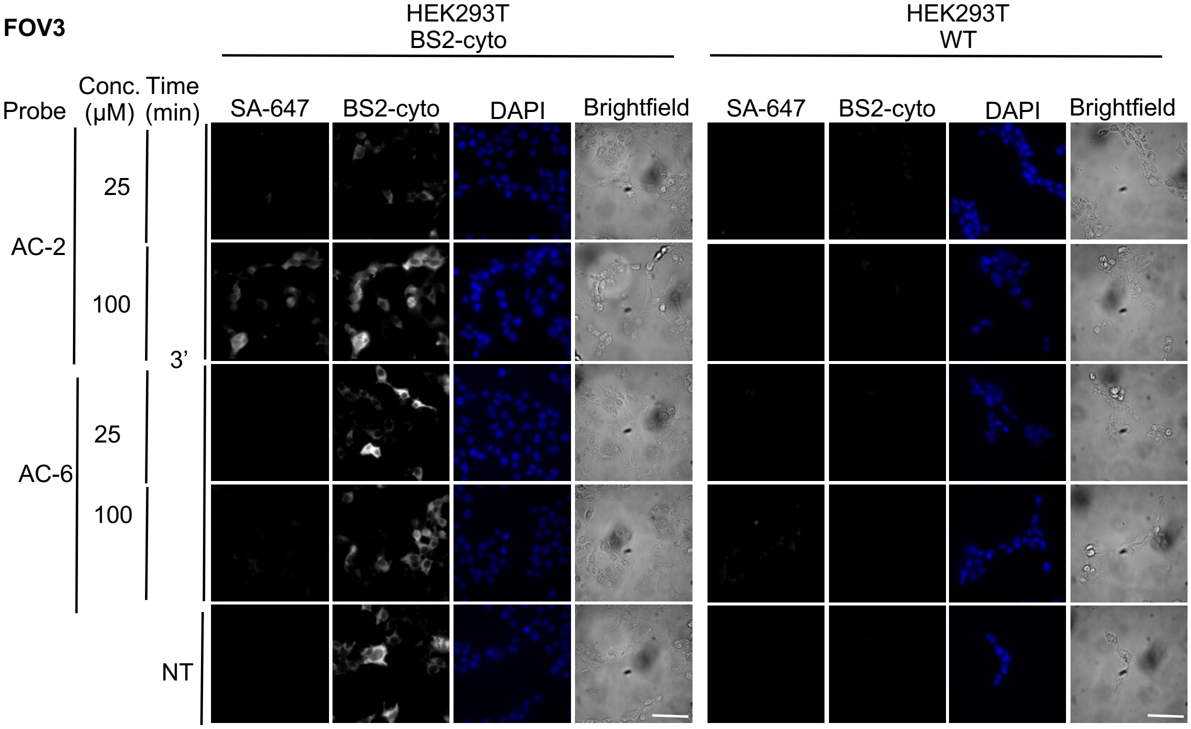


**d**

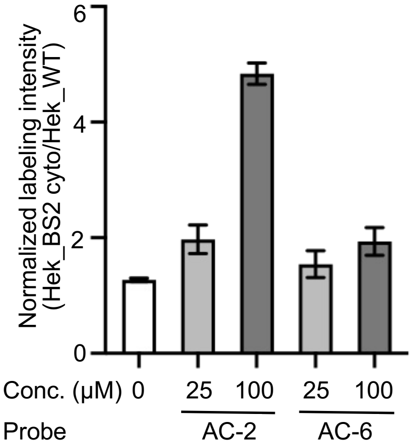


**Supplementary Fig. 7: BS2-dependent cytosolic labeling by AC-2, but not AC-6.**

HEK293T cells, either Wild Type (WT) or stably expressing cytoplasmic BS2 (BS2-cyto), are treated with the indicated enol-ester probes (AC-2 or AC-6) at concentrations of 25 µM and 100 µM to evaluate dose-dependent labeling. Representative images are captured, and the Scale bar on brightfield images = 50 µm. **a-c** = different fields of view (FOV). **d,** Quantification of AC-2 labelling across all conditions. Data is presented as normalized intensity, calculated as the ratio of Mean Fluorescence Intensity (MFI) in BS2-cyto cells to the corresponding WT control for each treatment group. Statistical analysis and visualization are performed using GraphPad Prism.

**a**

| | Protein | kDa | Design | Binding affinity | Ref. |
|---|---|---|---|---|---|
| BS2 | WT-BS2-V5 | 57 | **BS2**—v5—His | | |
| H2a | HER2-Affibody-BS2-V5 | 64.5 | **Affibody(Zher2:342)** — GGS—**BS2**—v5—His | Kd=22pM (domain III of Her2) | PMID: 16618759 |
| H2d | HER2-Darpin-BS2-V5 | 70.8 | **DARPin_G3** — GGS—**BS2**—v5—His | Kd=91pM (domain IV of Her2) | PMID: 18706916 |
| Ed | EGFR-Darpin1-BS2-V5 | 74.3 | **DARPin_EO1**— GGS—**BS2**—v5—His | Kd=0.5nM (Domain III of EGFR) | PMID: 18706916 |

**b**

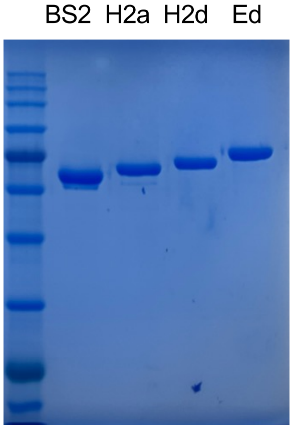


**Supplementary Fig. 8: Expression and purification of BS2-binder fusion proteins.**

**a,** Supplementary Table ummarizing binder domains used in each fusion (e.g., HER2-Affibody, EGFR-DARPin).

**b,** Coomassie-stained SDS-PAGE of recombinantly expressed and purified BS2-binder fusions.

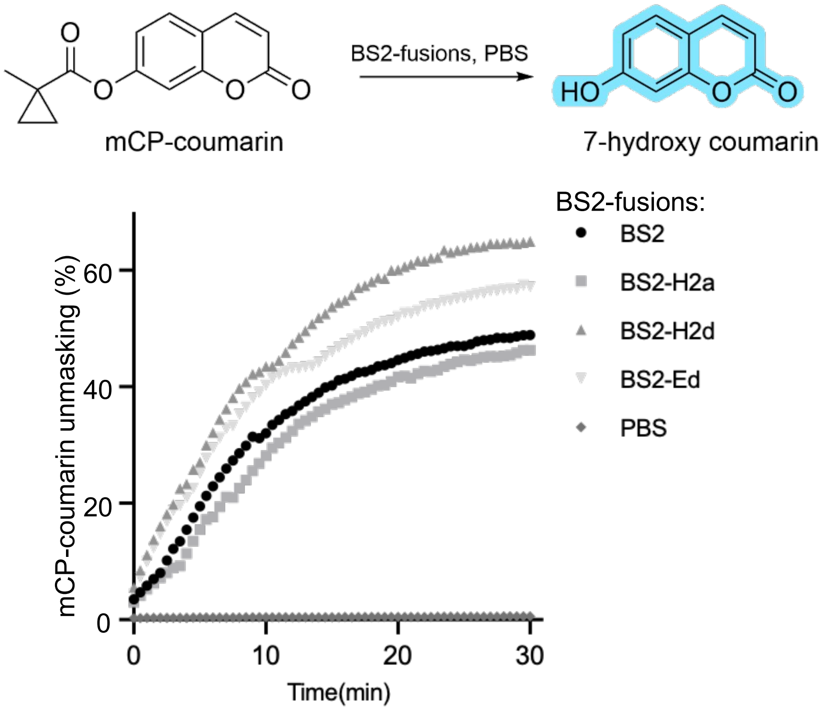


**Supplementary Fig. 9: Activity of BS2-binder fusion proteins**

Fluorogenic activity assay using a masked-coumarin substrate was used to assess BS2 enzymatic activity post fusion with binders. 20 nM of corresponding BS2 fusions were incubated with 100 µM mCP-coumarin and unmasking activity (fluorescence) was measured every 30 sec for 30 min at 37°C. Samples treated with 0.3 M NaOH resulted in complete unmasking and were considered as 100% unmasked reference for the assay. n =3 replicates corresponding to 3 independent wells in the plate.

**a**

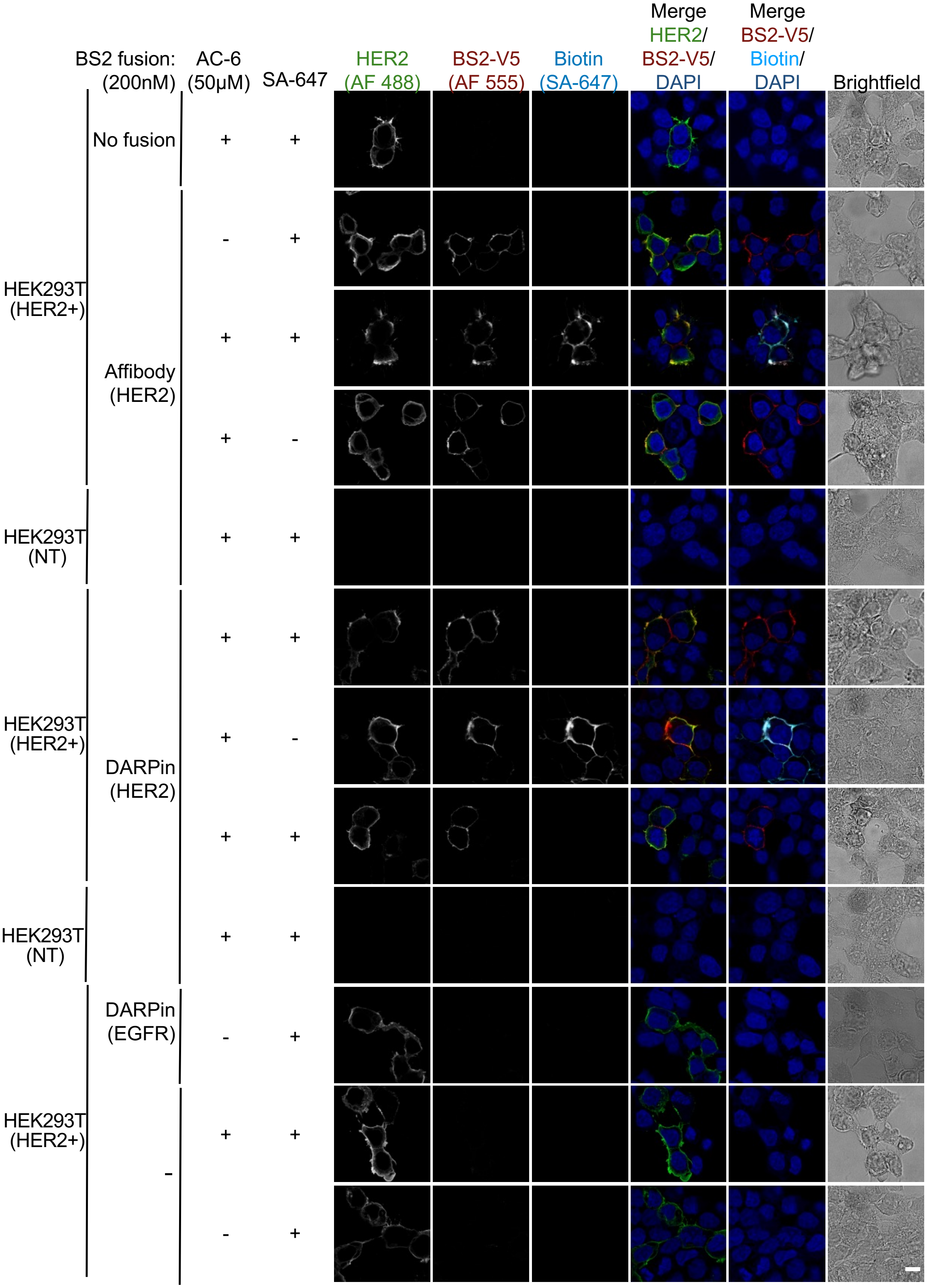


BS2 fusion: (200nM)
AC-6 (50µM)
SA-647
HER2 (AF 488)
BS2-V5 (AF 555)
Biotin (SA-647)
Merge HER2/ BS2-V5/ DAPI
Merge BS2-V5/ Biotin/ DAPI
Brightfield
HEK293T (HER2+)
No fusion
+ +
Affibody (HER2)
- +
+ +
+ -
HEK293T (NT)
+ +
HEK293T (HER2+)
DARPin (HER2)
+ +
+ -
+ +
HEK293T (NT)
+ +
HEK293T (HER2+)
DARPin (EGFR)
- +
-
+ +
- +

**b**

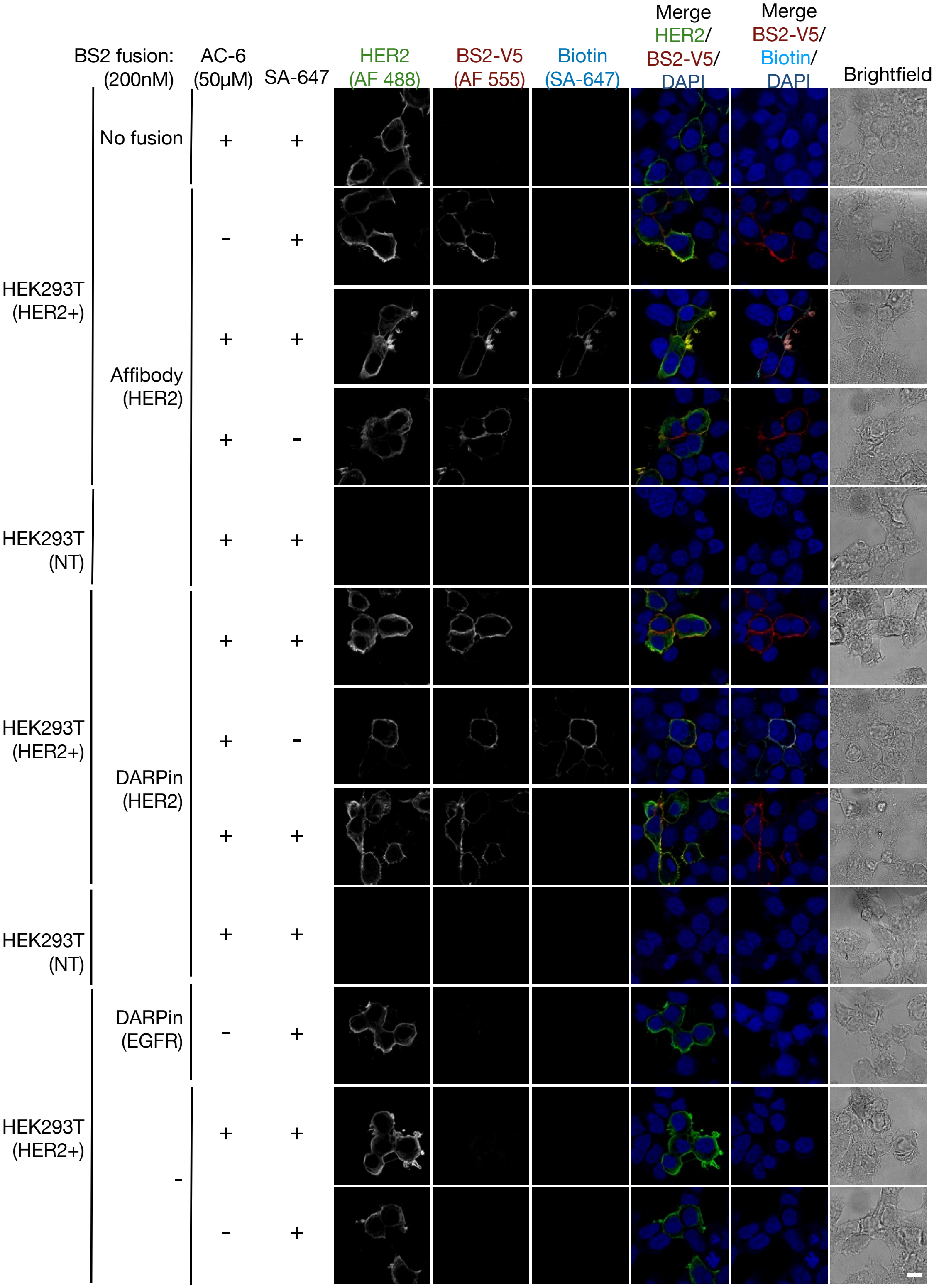

BS2 fusion: (200nM)
AC-6 (50µM)
SA-647
HER2 (AF 488)
BS2-V5 (AF 555)
Biotin (SA-647)
Merge HER2/ BS2-V5/ DAPI
Merge BS2-V5/ Biotin/ DAPI
Brightfield
HEK293T (HER2+)
No fusion
+ +
Affibody (HER2)
- +
+ +
+ -
HEK293T (NT)
+ +
HEK293T (HER2+)
DARPin (HER2)
+ +
+ -
+ +
HEK293T (NT)
+ +
HEK293T (HER2+)
DARPin (EGFR)
- +
-
+ +
- +

**c**

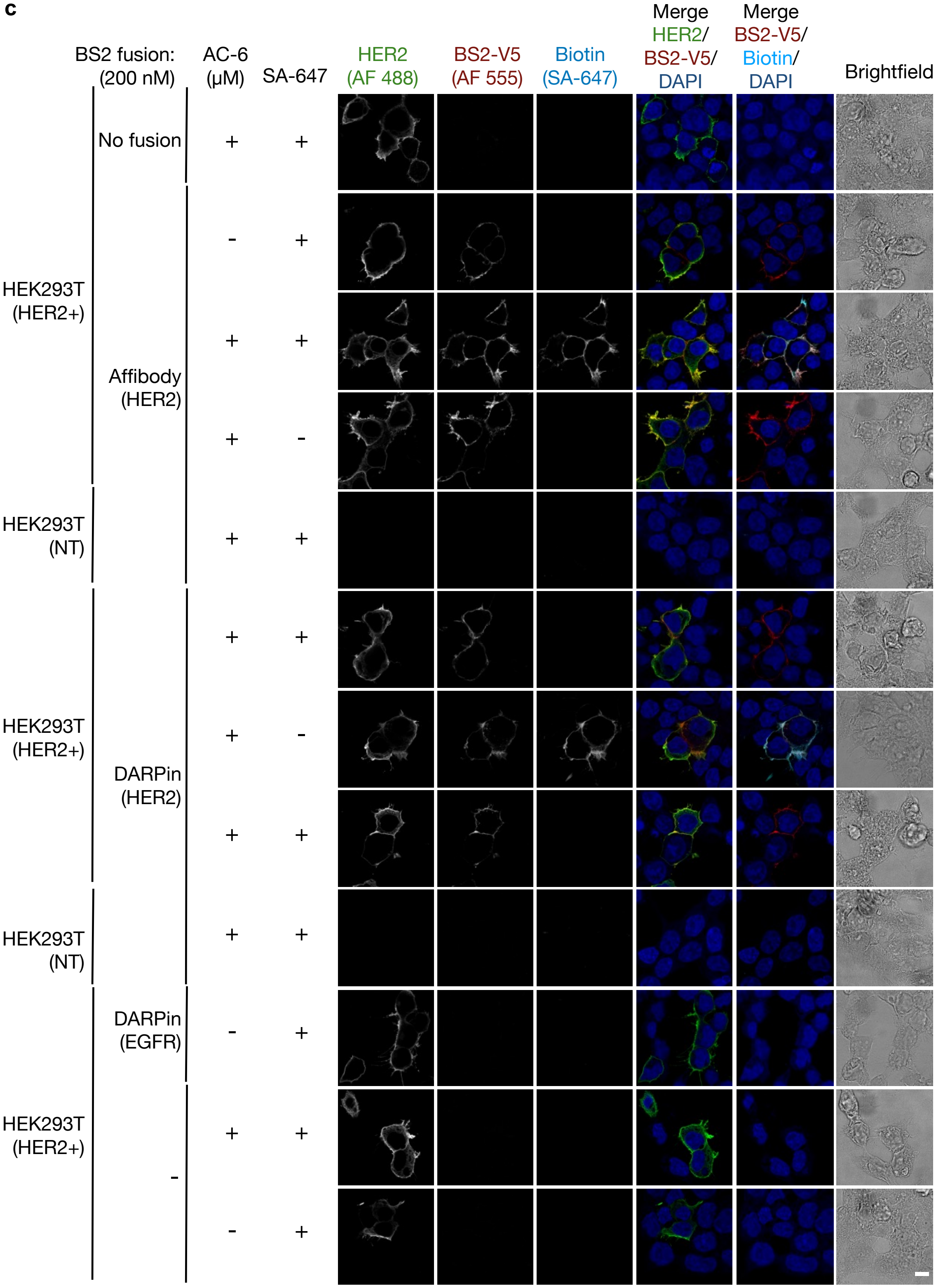

BS2 fusion: (200 nM)
AC-6 (µM)
SA-647
HER2 (AF 488)
BS2-V5 (AF 555)
Biotin (SA-647)
Merge HER2/ BS2-V5/ DAPI
Merge BS2-V5/ Biotin/ DAPI
Brightfield
HEK293T (HER2+)
No fusion
+ +
Affibody (HER2)
- +
+ +
+ -
HEK293T (NT)
+ +
HEK293T (HER2+)
DARPin (HER2)
+ +
+ -
+ +
HEK293T (NT)
+ +
HEK293T (HER2+)
DARPin (EGFR)
- +
-
+ +
- +

**d**

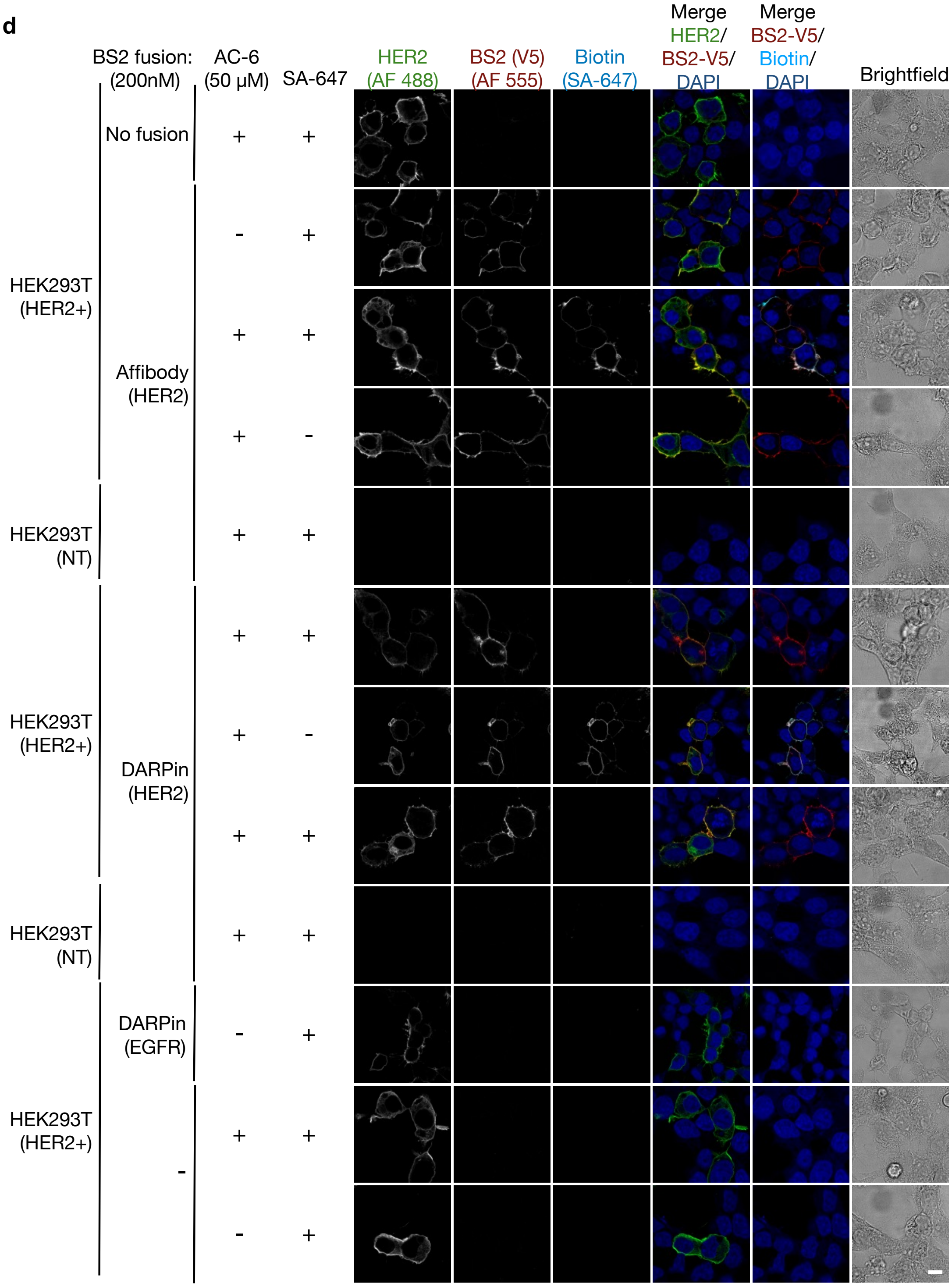


**Supplementary Fig. 10: HER2-specific labeling in HEK293T cells using BS2-HER2 fusions.**

Confocal images of HEK293T cells transiently expressing HER2, labeled with 200 nM of BS2-HER2-Affibody or BS2–HER2-Darpin and 50 μM of AC-6 for 20 seconds. Channels: HER2 (AF-488, green), BS2 fusion (V5/AF-555, red), biotin (Streptavidin-AF647, cyan), DAPI (blue). Merge 1: HER2/BS2 (yellow); Merge 2: BS2/Biotin (white). Scale bar, 10 μm. **a-d** = different fields of view (FOV).

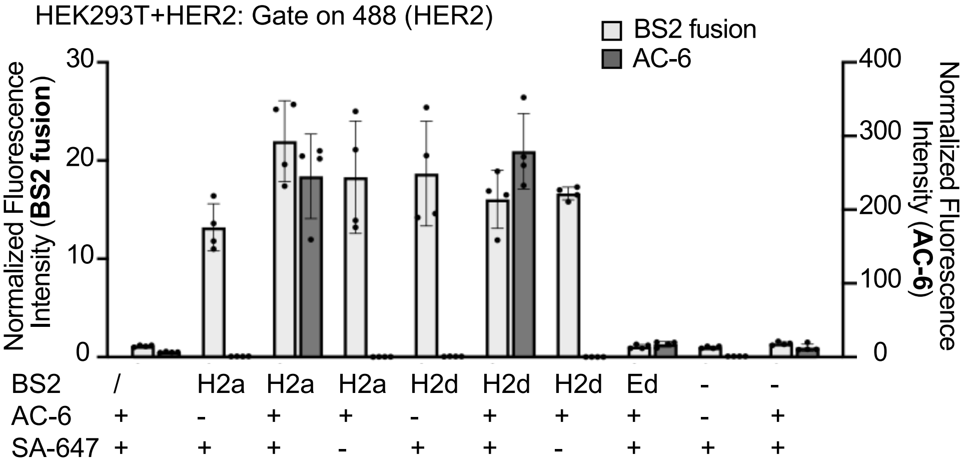


**Supplementary Fig. 11. Quantification of Immunofluorescence imaging of HER2-specific labeling in HEK293T cells using BS2-HER2 fusions.**

Normalized fluorescence intensity of protein expression (light gray) and AC-6 labeling (dark gray) was calculated using ImageJ. An auto-threshold was applied to identify HER2-transfected cells in the AF-488 channel of each image, and the labeled area was used to measure signal intensity in the BS2 protein channel (Alexa-555) and the AC-6 probe channel (Streptavidin-AF647).

Abbreviations: H2a, HER2-Affibody; H2d, HER2-DARPin; Ed, EGFR-DARPin; SA-647, Streptavidin-AF647.

**a** Quantitative analysis: Correlation via Cell Profiler

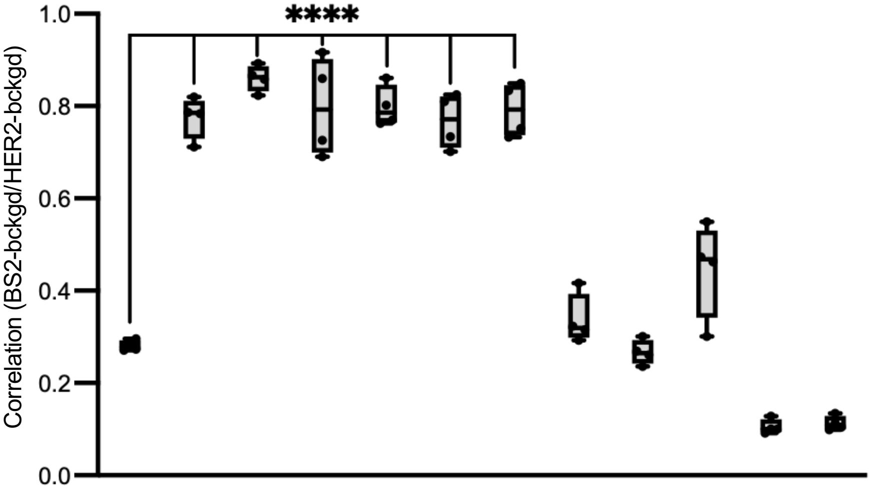


| | | | | | | | | | | | | |
|---|---|---|---|---|---|---|---|---|---|---|---|---|
| BS2 | / | H2a | H2a | H2a | H2d | H2d | H2d | Ed | - | - | H2a | H2d |
| AC-6 | + | - | + | + | - | + | + | + | - | + | + | + |
| SA-647 | + | + | + | - | + | + | - | + | + | + | + | + |
| Transfection | | HER2 | | | | | | | | | NT | |

**b**

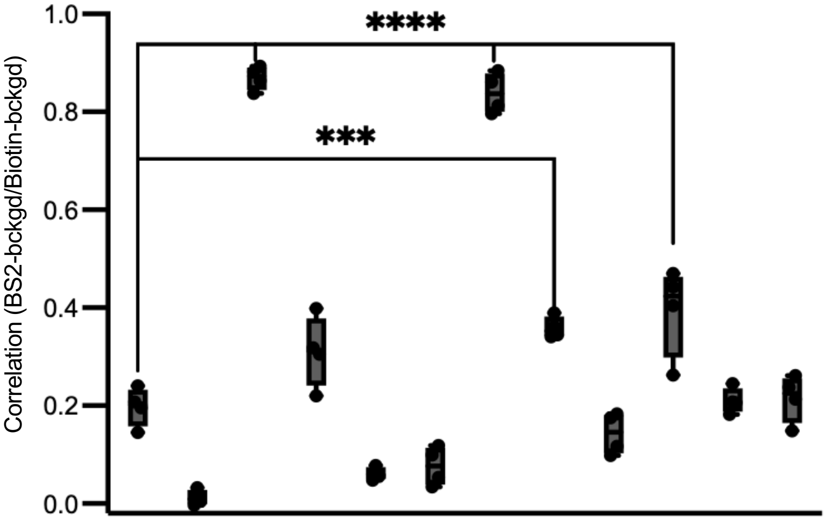


| | | | | | | | | | | | | |
|---|---|---|---|---|---|---|---|---|---|---|---|---|
| BS2 | / | H2a | H2a | H2a | H2d | H2d | H2d | Ed | - | - | H2a | H2d |
| AC-6 | + | - | + | + | - | + | + | + | - | + | + | + |
| SA-647 | + | + | + | - | + | + | - | + | + | + | + | + |
| Transfection | | HER2 | | | | | | | | | NT | |

**Supplementary Fig. 12. Colocalization analysis of HER2, BS2-binders and AC-6 labelling in HEK293T cells using BS2-HER2 fusions.**

Correlation analysis between HER2 and BS2-binder (**a**) and BS2-binder and AC-6 labeling (**b**) channels was performed using CellProfiler. Data represent the mean values from all replicates, with error bars indicating standard deviation (n = 4 fields of view). Controls include non-transfected, BS2-only, and EGFR-binder constructs. Abbreviations: H2a, HER2-Affibody; H2d, HER2-DARPin; Ed, EGFR-DARPin; SA-647, Streptavidin-AF647.

**a**

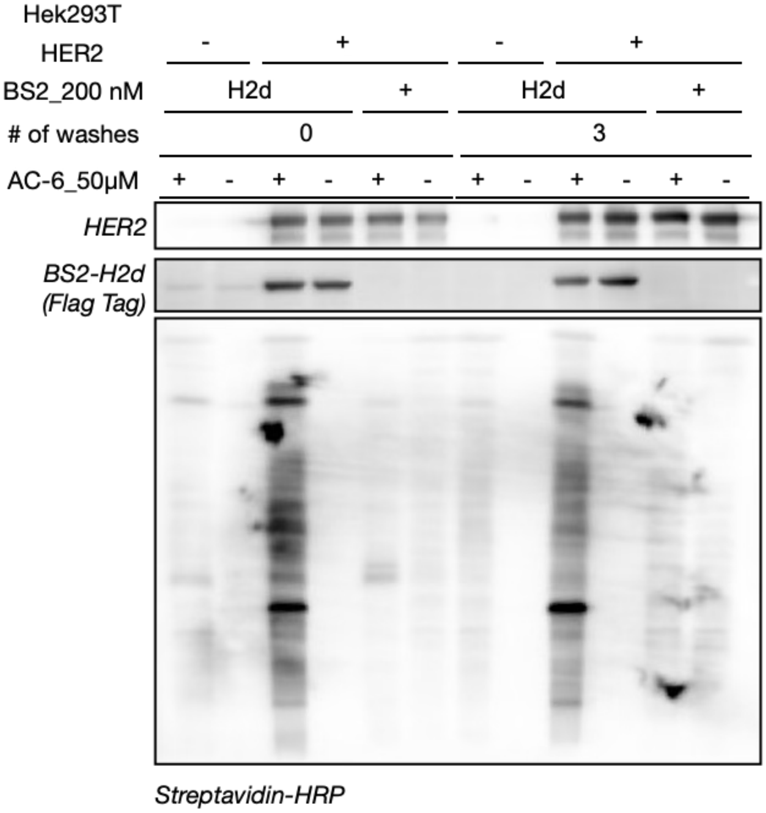


**b**

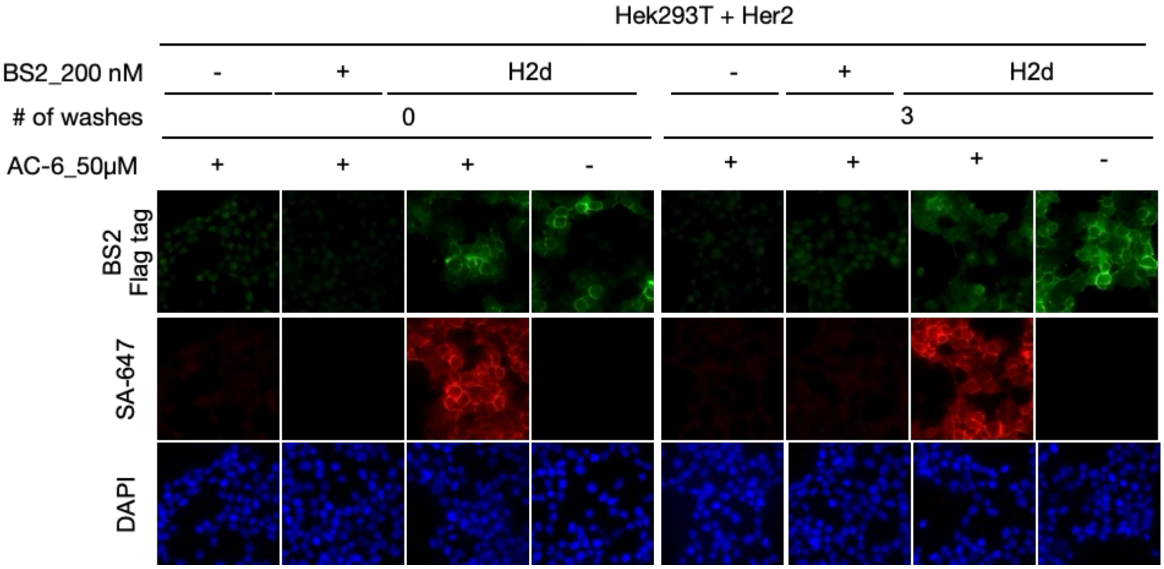


**Supplementary Fig. 13**. **Optimization of post-BS2 wash conditions.**
**a,** Streptavidin-HRP blot **b,** Immunoflourescence. (Note: this initial optimization used a BS2-FLAG construct which was later switched to BS2-V5 for more consistent immunofluorescence imaging with the V5 epitope.)

**a**

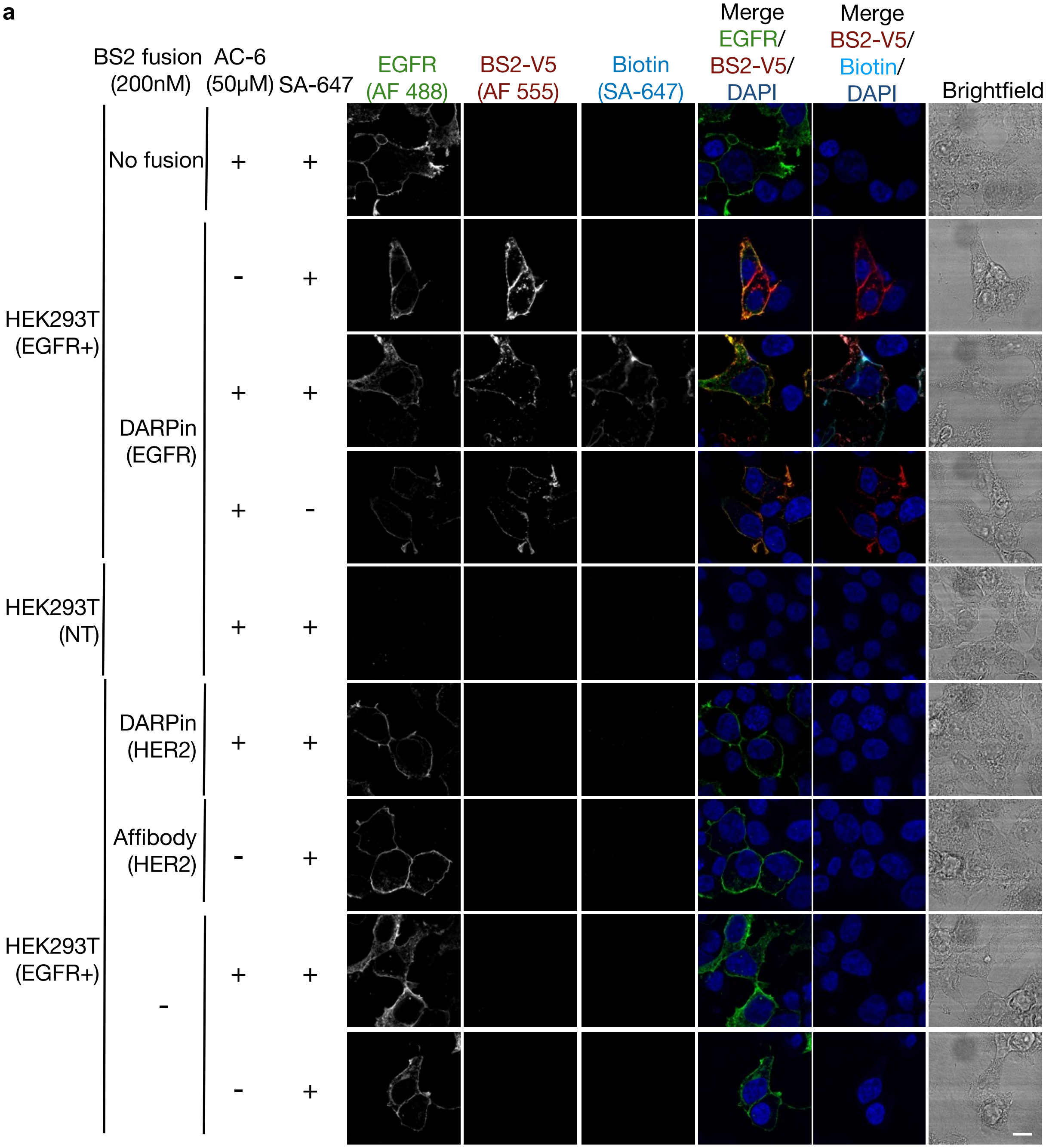

BS2 fusion (200nM)
AC-6 (50µM)
SA-647
EGFR (AF 488)
BS2-V5 (AF 555)
Biotin (SA-647)
Merge EGFR/ BS2-V5/ DAPI
Merge BS2-V5/ Biotin/ DAPI
Brightfield
HEK293T (EGFR+)
No fusion
+ +
DARPin (EGFR)
- +
+ +
+ -
HEK293T (NT)
+ +
HEK293T (EGFR+)
DARPin (HER2)
+ +
Affibody (HER2)
- +
-
+ +
- +

**b**

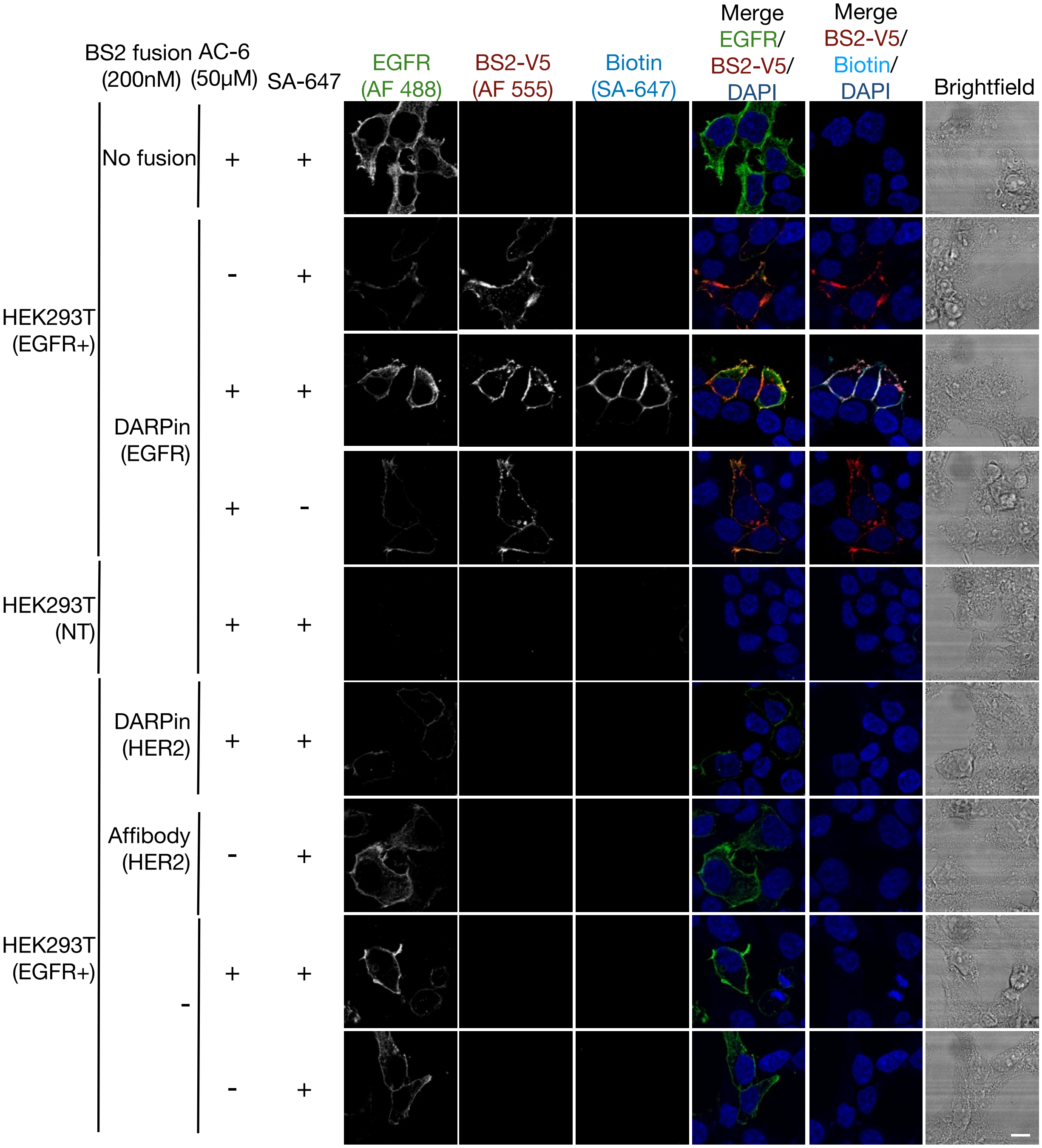

BS2 fusion (200nM)
AC-6 (50µM)
SA-647
EGFR (AF 488)
BS2-V5 (AF 555)
Biotin (SA-647)
Merge EGFR/ BS2-V5/ DAPI
Merge BS2-V5/ Biotin/ DAPI
Brightfield
HEK293T (EGFR+)
No fusion
+ +
DARPin (EGFR)
- +
+ +
+ -
HEK293T (NT)
+ +
HEK293T (EGFR+)
DARPin (HER2)
+ +
Affibody (HER2)
- +
-
+ +
- +

**c**

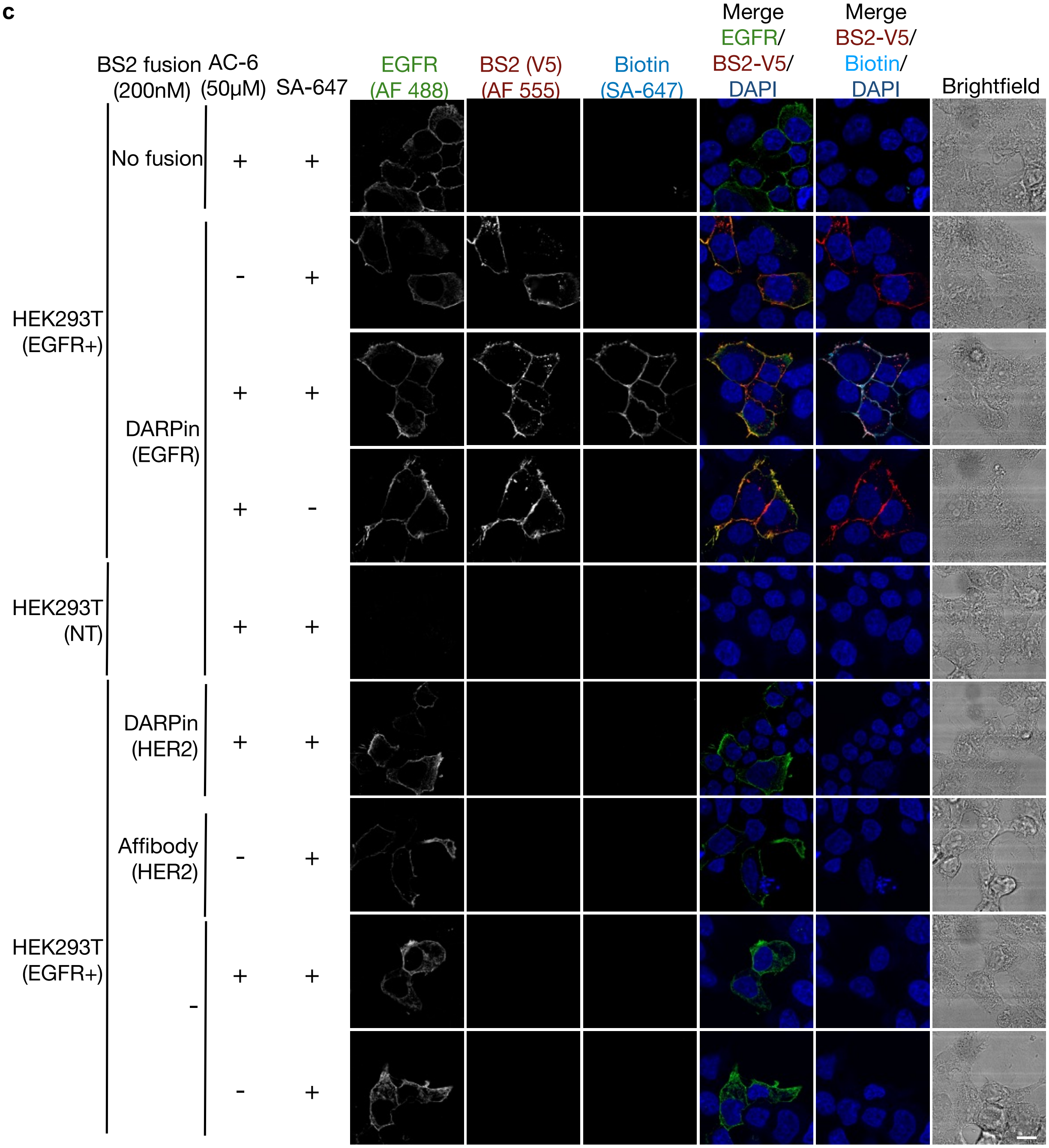

BS2 fusion (200nM)
AC-6 (50µM)
SA-647
EGFR (AF 488)
BS2 (V5) (AF 555)
Biotin (SA-647)
Merge EGFR/ BS2-V5/ DAPI
Merge BS2-V5/ Biotin/ DAPI
Brightfield
HEK293T (EGFR+)
No fusion
+ +
DARPin (EGFR)
- +
+ +
+ -
HEK293T (NT)
+ +
HEK293T (EGFR+)
DARPin (HER2)
+ +
Affibody (HER2)
- +
-
+ +
- +

**d**

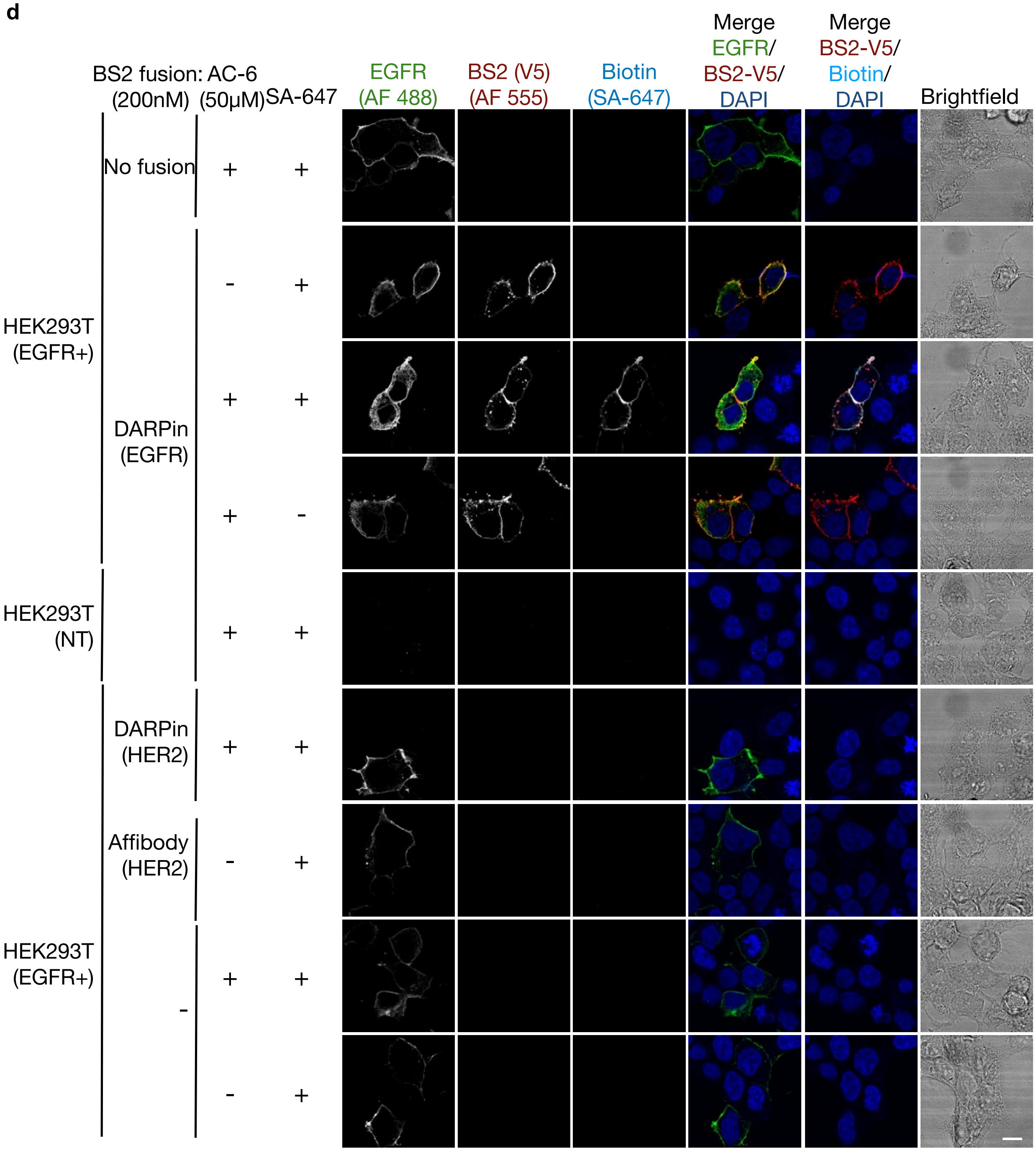


**Supplementary Fig. 14. Immunofluorescence imaging of EGFR-specific labeling in HEK293T cells using BS2-EGFR fusion.** Confocal images of HEK293T cells transiently expressing EGFR, labeled with 200 nM of BS2-EGFR-DARPin and 50 μM of AC-6 for 20 seconds. Channels: EGFR (AF-488, green), BS2 fusion (V5/AF-555, red), biotin (Streptavidin-AF647, cyan), DAPI (blue). Merge 1: EGFR/BS2 (yellow); Merge 2: BS2/Biotin (white). Scale bar, 10 μm. **a-d** = different fields of view (FOV)

Quantitative analysis: Gate on 488 (EGFR)

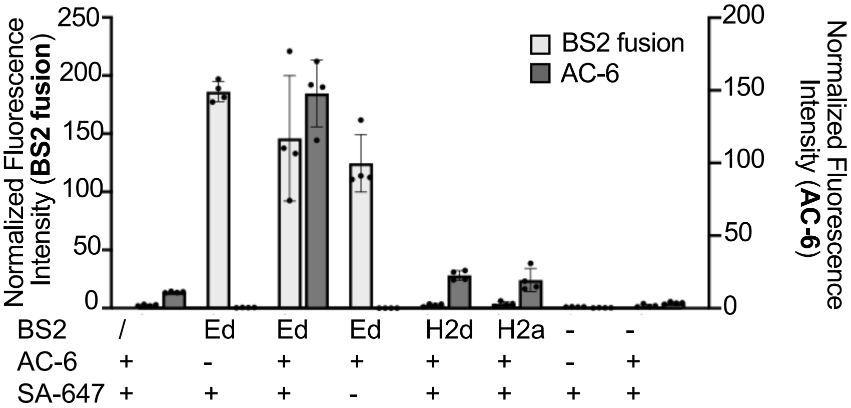


**Supplementary Fig. 15. Quantification of Immunofluorescence imaging of EGFR-specific labeling in HEK293T-EGFR cells using BS2-EGFR-binder fusion.**

Normalized fluorescence intensity of protein expression (light gray) and AC-6 labeling (dark gray) was calculated using ImageJ. An auto-threshold was applied to identify EGFR-transfected cells in the AF-488 channel of each image, and the labeled area was used to measure signal intensity in the BS2 protein channel (Alexa-555) and the AC-6 probe channel (Streptavidin-AF647). n = 4 different fields of view, error bars denote standard deviation.

**a**

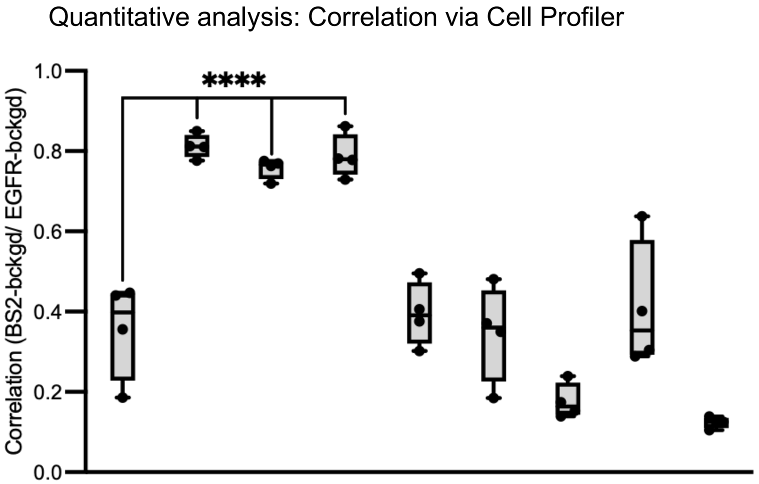



| BS2 | / | Ed | Ed | Ed | H2d | H2a | - | - | Ed |
|---|---|---|---|---|---|---|---|---|---|
| AC-6 | + | - | + | + | - | + | - | + | + |
| SA-647 | + | + | + | - | + | + | + | + | + |
| Transfection | | EGFR | | | | | | | NT |

**b**

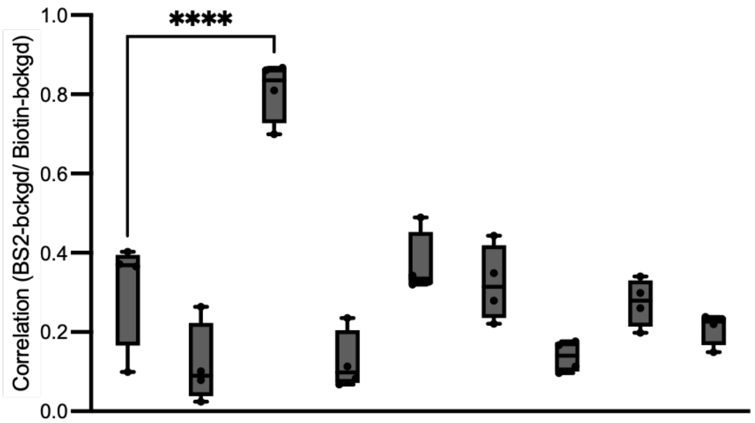



| BS2 | / | Ed | Ed | Ed | H2d | H2a | - | - | Ed |
|---|---|---|---|---|---|---|---|---|---|
| AC-6 | + | - | + | + | - | + | - | + | + |
| SA-647 | + | + | + | - | + | + | + | + | + |
| Transfection | | EGFR | | | | | | | NT |

**Supplementary Fig. 16. Colocalization analysis of EGFR, BS2-binder, and AC-6 labeling in HEK293T-EGFR cells using BS2-EGFR-binder fusions.**

Correlation analysis between EGFR and BS2-binder (**a**) and Biotin labeling and BS2-binder (**b**) channels was performed using CellProfiler. Controls include non-transfected, BS2-only, and HER2-binder constructs. Data represent the mean values from all replicates, with error bars indicating standard deviation ($n = 4$ fields of view).

**a**

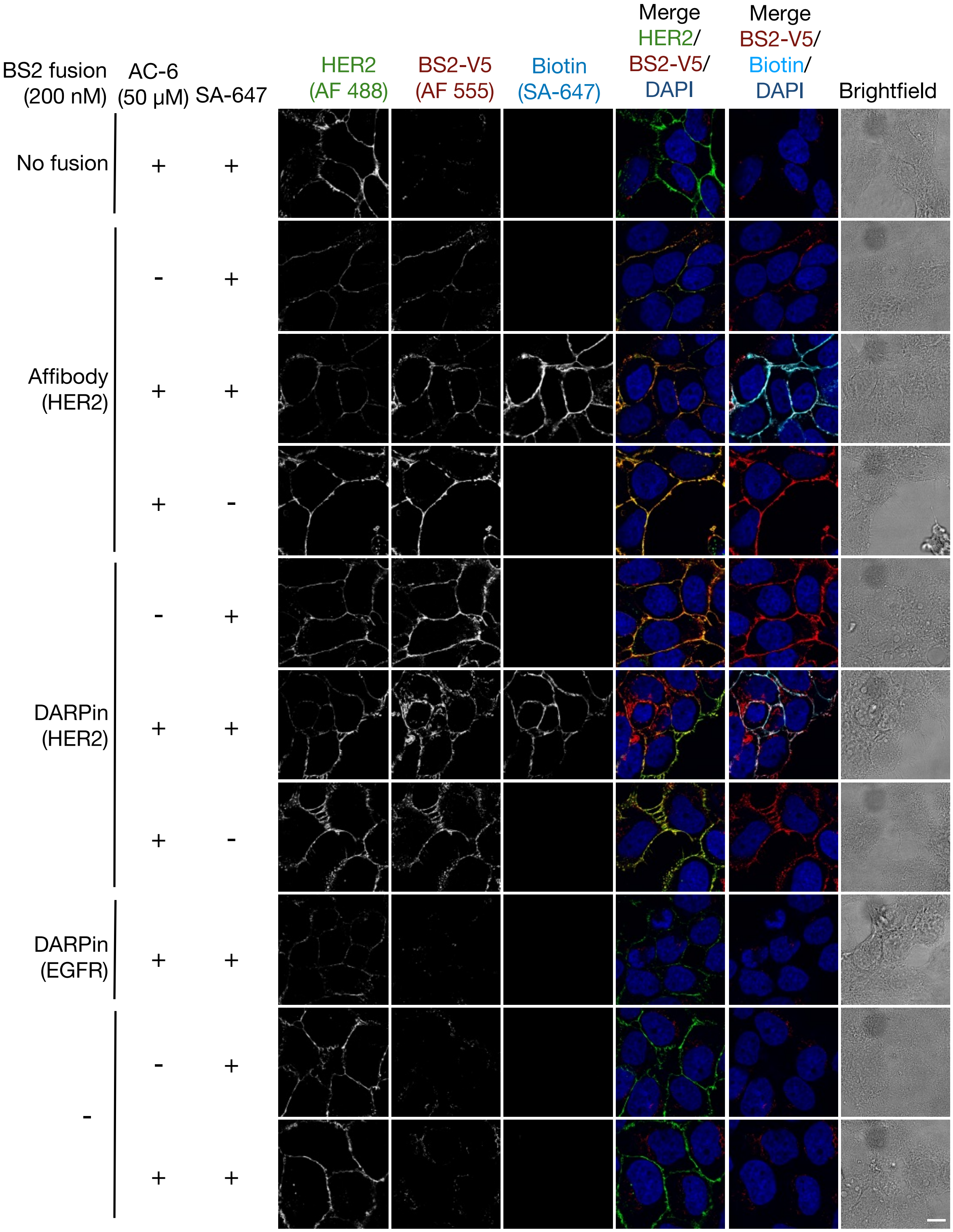

BS2 fusion (200 nM)
AC-6 (50 μM)
SA-647
HER2 (AF 488)
BS2-V5 (AF 555)
Biotin (SA-647)
Merge HER2/ BS2-V5/ DAPI
Merge BS2-V5/ Biotin/ DAPI
Brightfield
No fusion
+ +
Affibody (HER2)
- +
+ +
+ -
DARPin (HER2)
- +
+ +
+ -
DARPin (EGFR)
+ +
-
- +
+ +

**b**

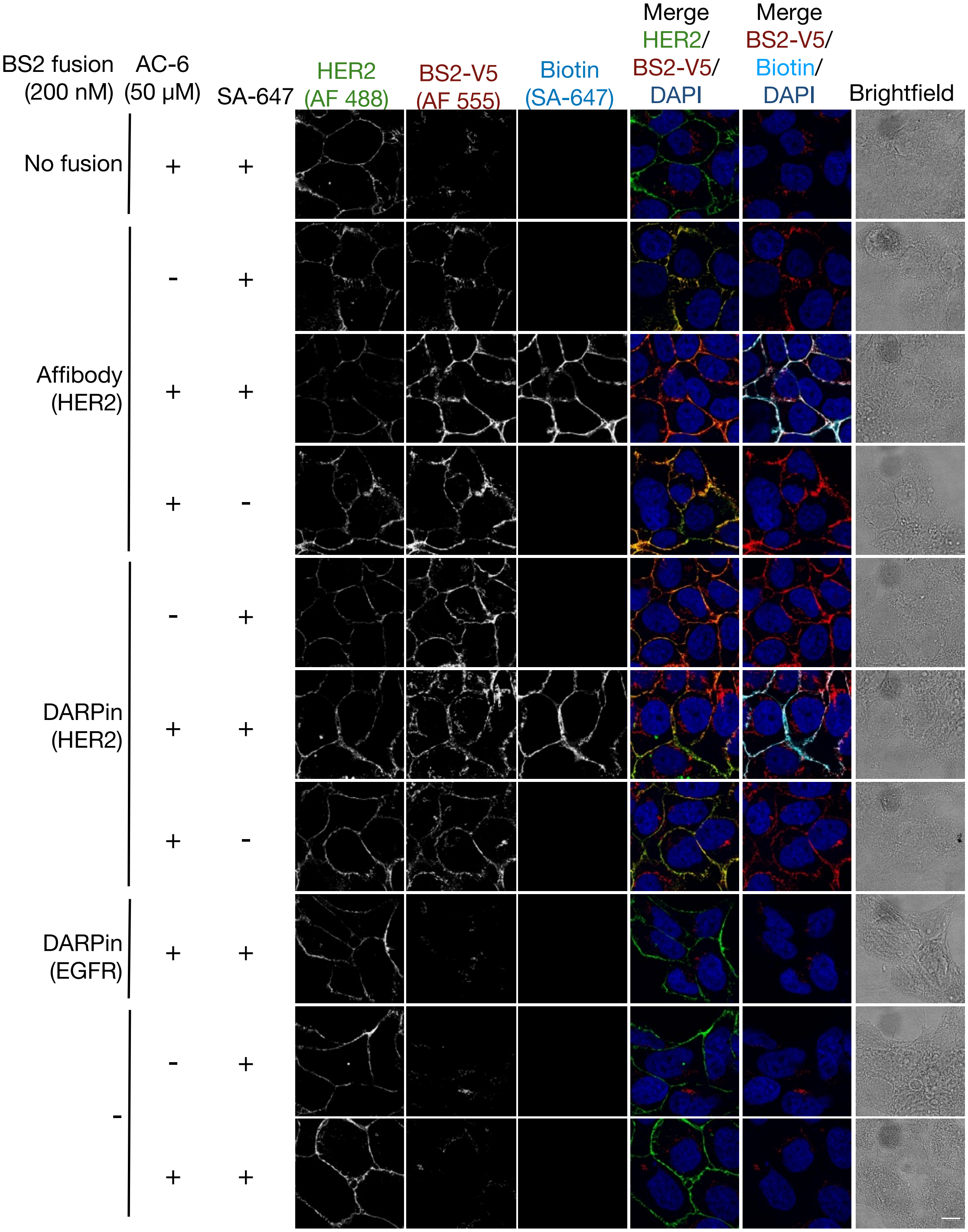


BS2 fusion (200 nM)
AC-6 (50 µM)
SA-647
HER2 (AF 488)
BS2-V5 (AF 555)
Biotin (SA-647)
Merge HER2/ BS2-V5/ DAPI
Merge BS2-V5/ Biotin/ DAPI
Brightfield
No fusion
+ +
Affibody (HER2)
- +
+ +
+ -
DARPin (HER2)
- +
+ +
+ -
DARPin (EGFR)
+ +
-
- +
+ +

**c**

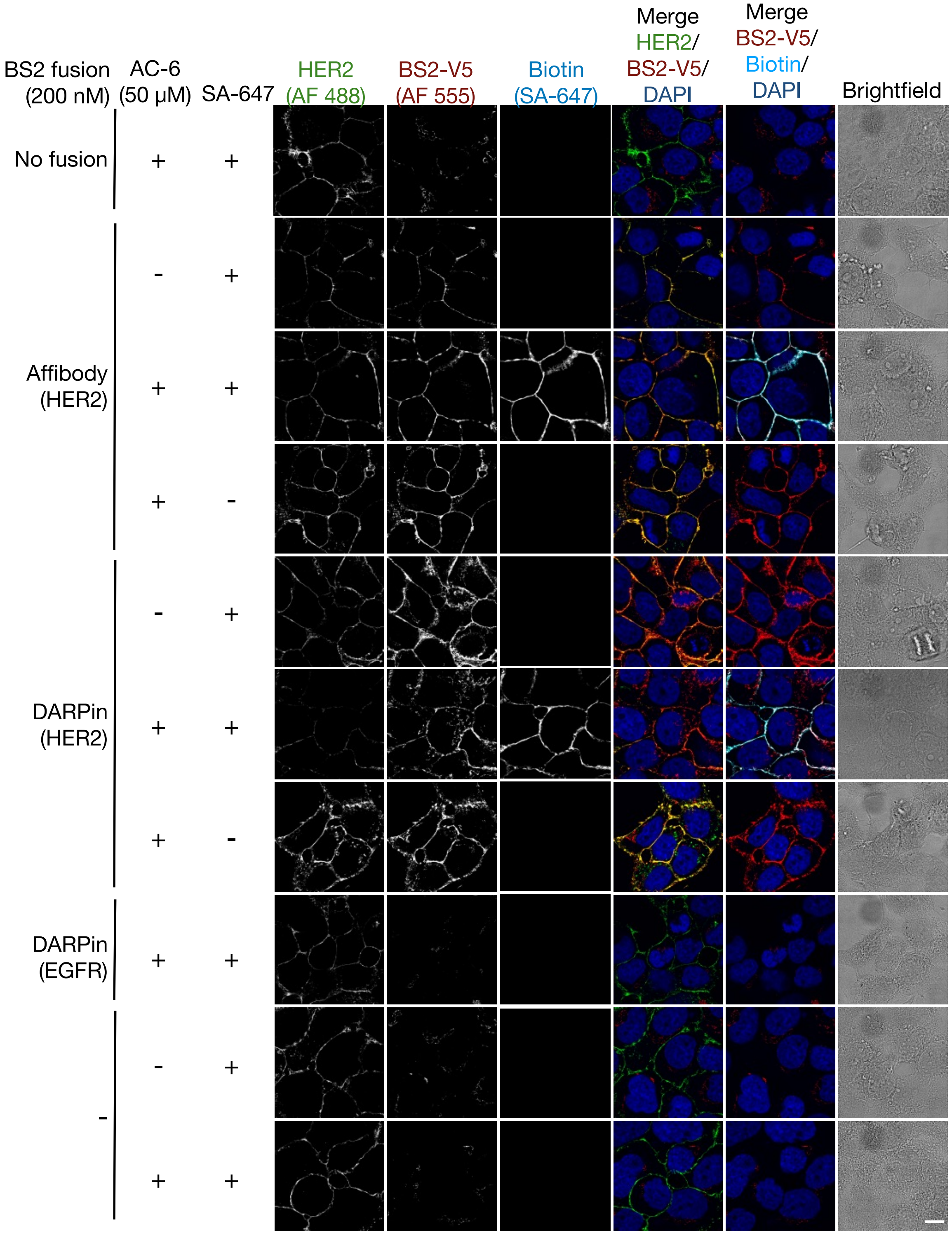

BS2 fusion (200 nM)
AC-6 (50 µM)
SA-647
HER2 (AF 488)
BS2-V5 (AF 555)
Biotin (SA-647)
Merge HER2/ BS2-V5/ DAPI
Merge BS2-V5/ Biotin/ DAPI
Brightfield
No fusion
+ +
Affibody (HER2)
- +
+ +
+ -
DARPin (HER2)
- +
+ +
+ -
DARPin (EGFR)
+ +
-
- +
+ +

**d**

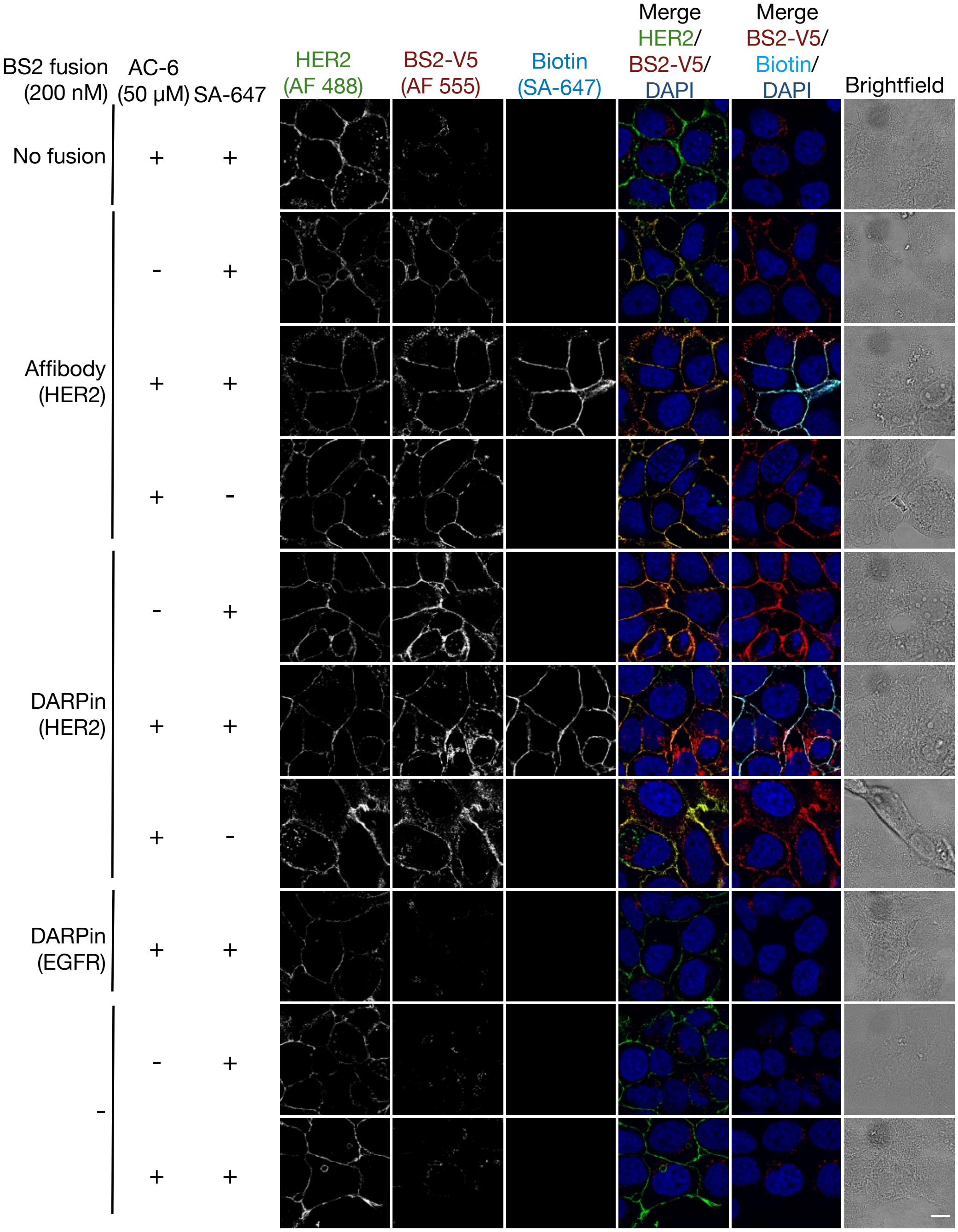


**Supplementary Fig. 17. Immunofluorescence imaging of HER2-specific labeling in BT474 cells using BS2-HER2 fusions.** A, Confocal images of BT474 cells endogenously expressing HER2, labeled with 200 nM of BS2-HER2-Affibody or BS2–HER2-DARPinand 50 μM AC-6 for 20 seconds. Channels: HER2 (AF-488, green), BS2 fusion (V5/AF-555, red), biotin (Streptavidin-AF647, cyan), DAPI (blue). Merge 1: HER2/BS2 (yellow); Merge 2: BS2/Biotin (white). Scale bar, 10 μm. **a-d** = different fields of view (FOV)

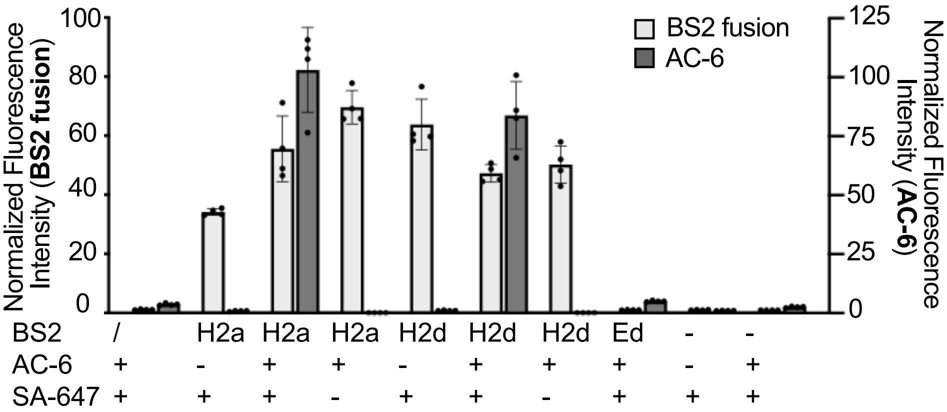


**Supplementary Fig. 18. Quantification of immunofluorescence imaging of HER2-specific labeling in BT474 cells using BS2-HER2-binder fusions.**

Normalized fluorescence intensity of protein expression (light gray) and AC-6 labeling (dark gray) was calculated using ImageJ. An auto-threshold was applied to identify the HER2 area in the AF-488 channel of each image, and the labeled area was used to measure signal intensity in the BS2 protein channel (Alexa-555) and the AC-6 probe channel (Streptavidin-AF647). n = 4 different fields of view, error bars denote standard deviation.

**a** Quantitative analysis: Correlation via Cell Profiler

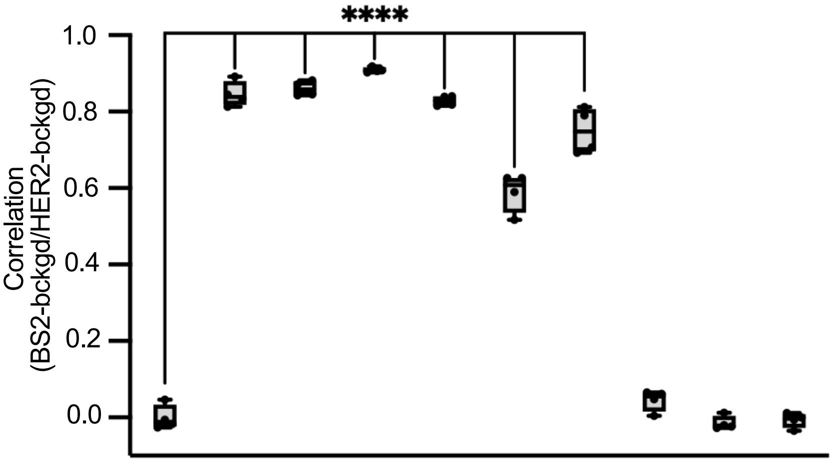


| | | | | | | | | | | |
|---|---|---|---|---|---|---|---|---|---|---|
| BS2 | / | H2a | H2a | H2a | H2d | H2d | H2d | Ed | - | - |
| AC-6 | + | - | + | + | - | + | + | + | - | + |
| SA-647 | + | + | + | - | + | + | - | + | + | + |

**b**

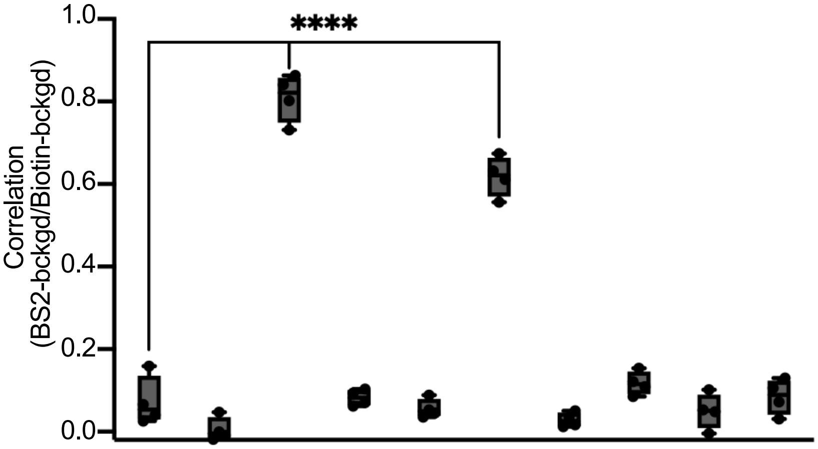


| | | | | | | | | | | |
|---|---|---|---|---|---|---|---|---|---|---|
| BS2 | / | H2a | H2a | H2a | H2d | H2d | H2d | Ed | - | - |
| AC-6 | + | - | + | + | - | + | + | + | - | + |
| SA-647 | + | + | + | - | + | + | - | + | + | + |

**Supplementary Fig. 19. Quantification of colocalization of HER2, BS2-binder, and AC-6 labeling in BT474 cells using BS2-HER2-binder fusions.**

Correlation analysis between HER2 and BS2-binder (**a**) and Biotin labeling and BS2-binder (**b**) channels was performed using CellProfiler. Controls include non-transfected, BS2-only, and EGFR-binder constructs. Data represent the mean values from all replicates, with error bars indicating standard deviation (n = 4 fields of view).

**a**

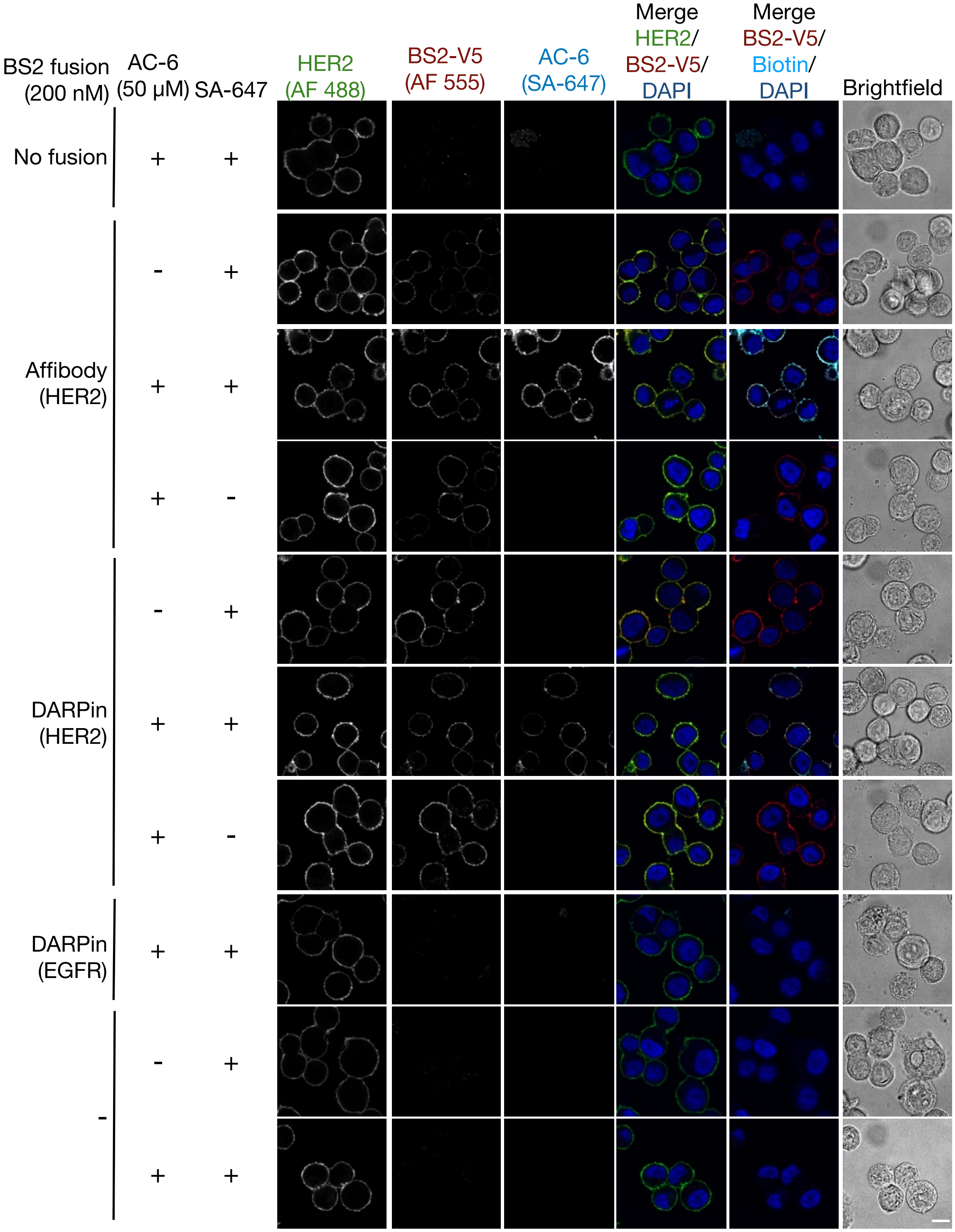

BS2 fusion (200 nM)
AC-6 (50 μM)
SA-647
HER2 (AF 488)
BS2-V5 (AF 555)
AC-6 (SA-647)
Merge HER2/ BS2-V5/ DAPI
Merge BS2-V5/ Biotin/ DAPI
Brightfield
No fusion
+ +
Affibody (HER2)
- +
+ +
+ -
DARPin (HER2)
- +
+ +
+ -
DARPin (EGFR)
+ +
-
- +
+ +

**b**

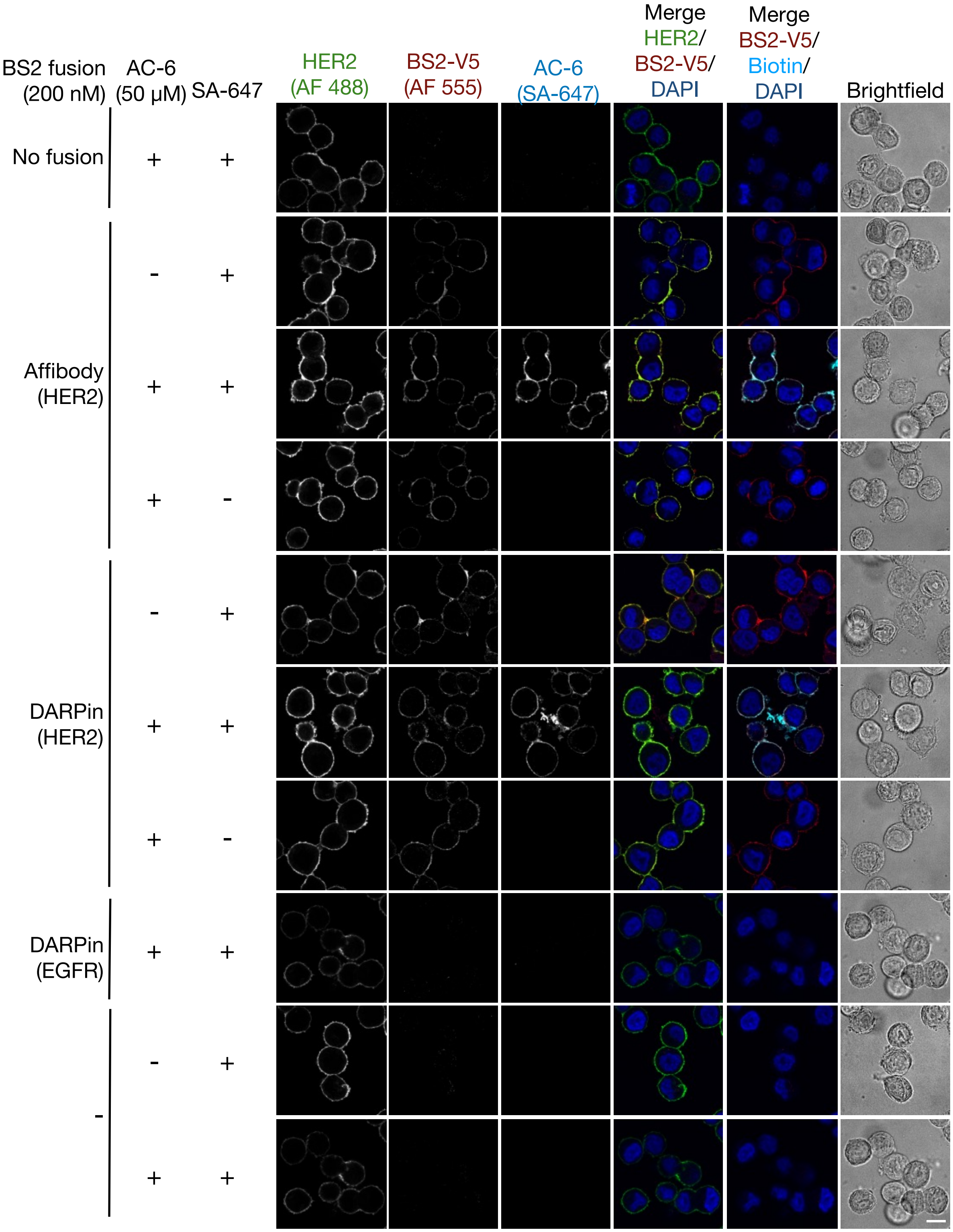

BS2 fusion (200 nM)
AC-6 (50 μM)
SA-647
HER2 (AF 488)
BS2-V5 (AF 555)
AC-6 (SA-647)
Merge HER2/ BS2-V5/ DAPI
Merge BS2-V5/ Biotin/ DAPI
Brightfield
No fusion
+ +
Affibody (HER2)
- +
+ +
+ -
DARPin (HER2)
- +
+ +
+ -
DARPin (EGFR)
+ +
-
- +
+ +

**c**

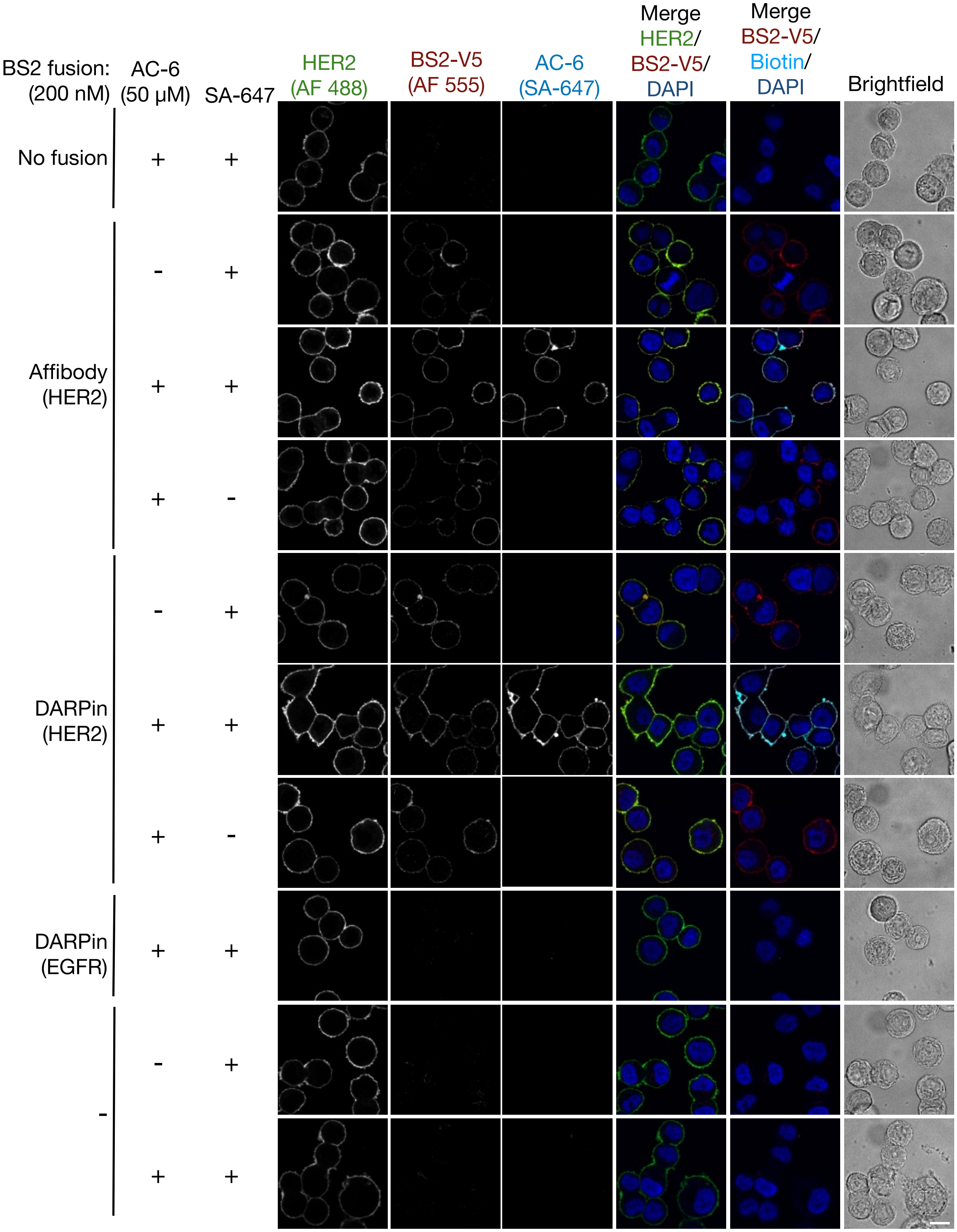

BS2 fusion: (200 nM)
AC-6 (50 µM)
SA-647
HER2 (AF 488)
BS2-V5 (AF 555)
AC-6 (SA-647)
Merge HER2/ BS2-V5/ DAPI
Merge BS2-V5/ Biotin/ DAPI
Brightfield
No fusion
+ +
Affibody (HER2)
- +
+ +
+ -
DARPin (HER2)
- +
+ +
+ -
DARPin (EGFR)
+ +
-
- +
+ +

**d**

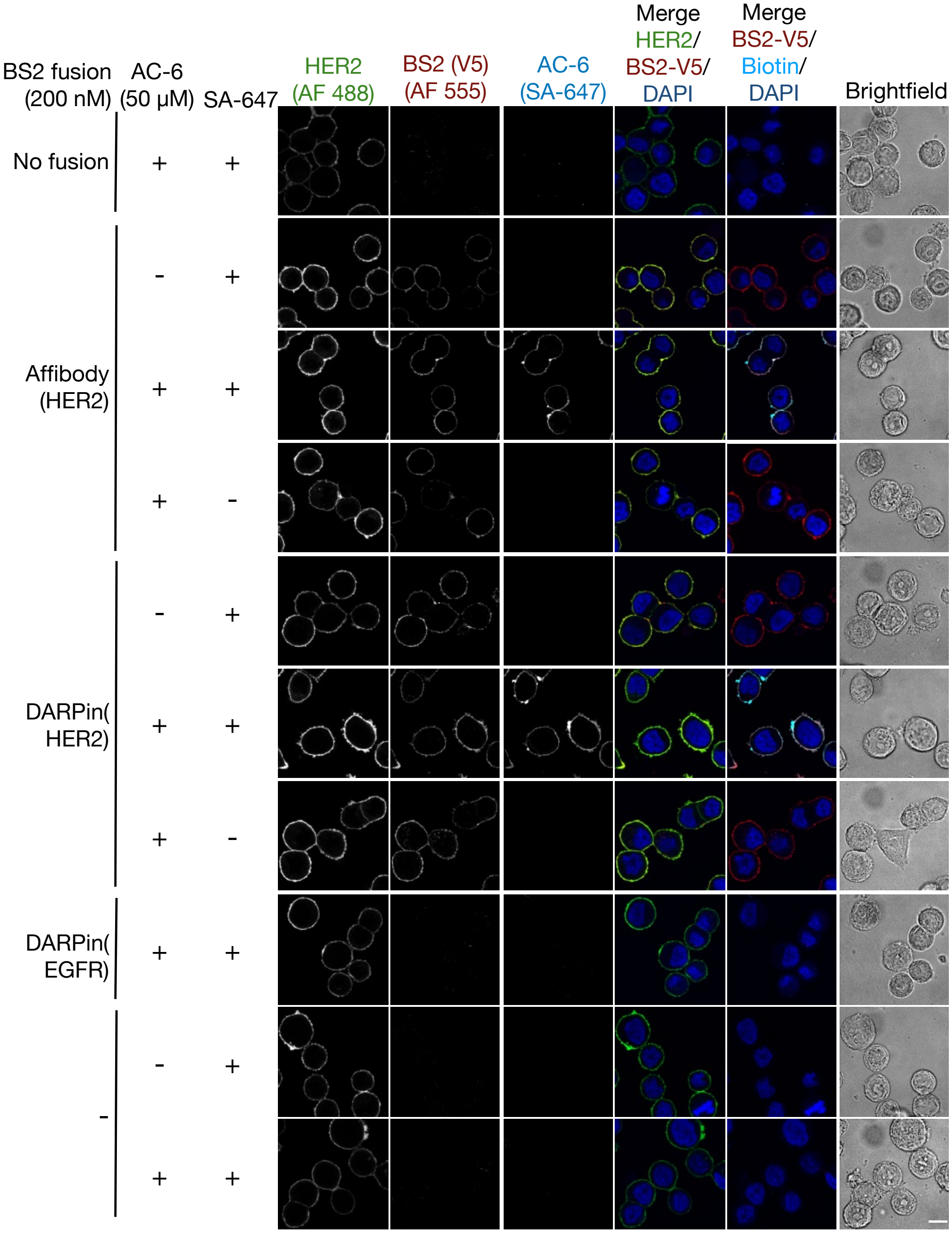



**Supplementary Fig. 20. Immunofluorescence imaging of HER2-specific labeling in SKBR3 cells using BS2-HER2 fusions.**

Confocal images of SKBR3 endogenously expressing HER2, labeled with 200 nM of BS2-HER2-Affibody or BS2–HER2-DARPin and 50 µM AC-6 for 20 seconds. Channels: HER2 (AF-488, green), BS2 fusion (V5/AF-555, red), biotin (Streptavidin-AF647, cyan), DAPI (blue). Merge 1: HER2/BS2 (yellow); Merge 2: BS2/Biotin (white). Scale bar, 10 µm. **a-d** = different fields of view (FOV)

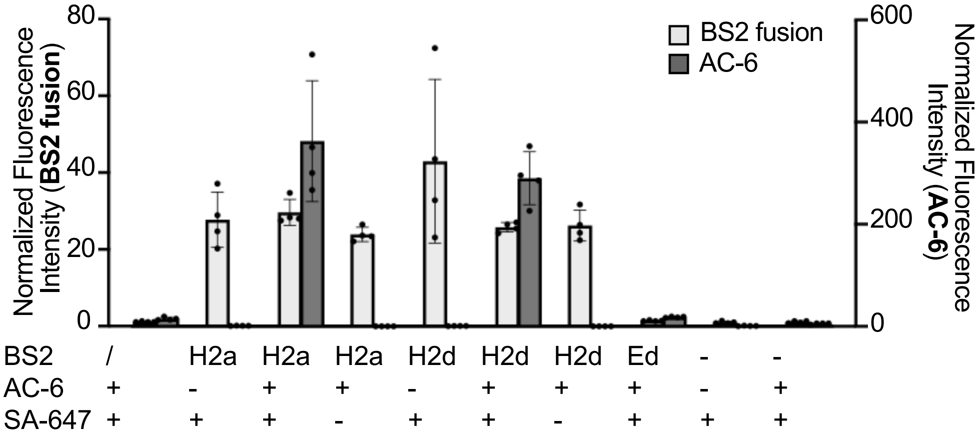


**Supplementary Fig. 21. Quantification of immunofluorescence imaging of HER2-specific labeling in SKBR3 cells using BS2-HER2-binder fusions.**

Normalized fluorescence intensity of protein expression (light gray) and AC-6 labeling (dark gray) was calculated using ImageJ. An auto-threshold was applied to identify the HER2 area in the AF-488 channel of each image, and the labeled area was used to measure signal intensity in the BS2 protein channel (Alexa-555) and the AC-6 probe channel (Streptavidin-AF647). n = 4 different fields of view, error bars denote standard deviation.

Quantitative analysis: Correlation via Cell Profiler

**a**

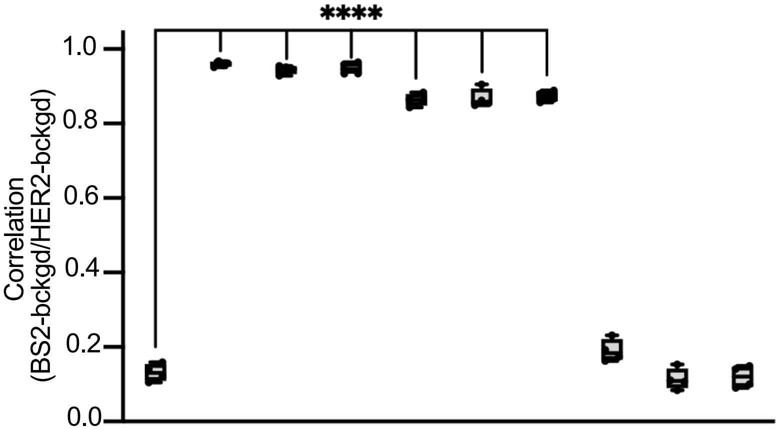



| | | | | | | | | | | |
|---|---|---|---|---|---|---|---|---|---|---|
| BS2 | / | H2a | H2a | H2a | H2d | H2d | H2d | Ed | - | - |
| AC-6 | + | - | + | + | - | + | + | + | - | + |
| SA-647 | + | + | + | - | + | + | - | + | + | + |

**b**

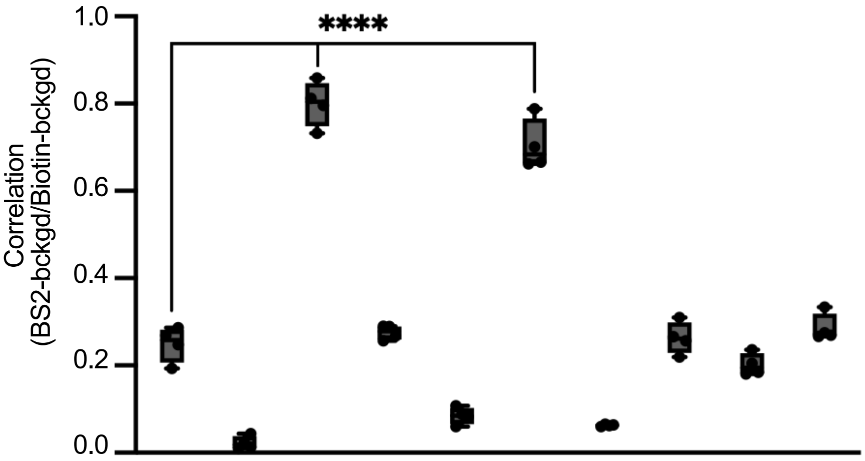



| | | | | | | | | | | |
|---|---|---|---|---|---|---|---|---|---|---|
| BS2 | / | H2a | H2a | H2a | H2d | H2d | H2d | Ed | - | - |
| AC-6 | + | - | + | + | - | + | + | + | - | + |
| SA-647 | + | + | + | - | + | + | - | + | + | + |

**Supplementary Fig. 22. Colocalization of HER2, BS2-binder, and AC-6 labeling in SKBR3 cells using BS2-HER2-binder fusions.**

Correlation analysis between HER2 and BS2-binder (**a**) and Biotin labeling and BS2-binder (**b**) channels was performed using CellProfiler. Controls include non-transfected, BS2-only, and EGFR-binder constructs. Data represent the mean values from all replicates, with error bars indicating standard deviation ($n = 4$ fields of view).

**a**

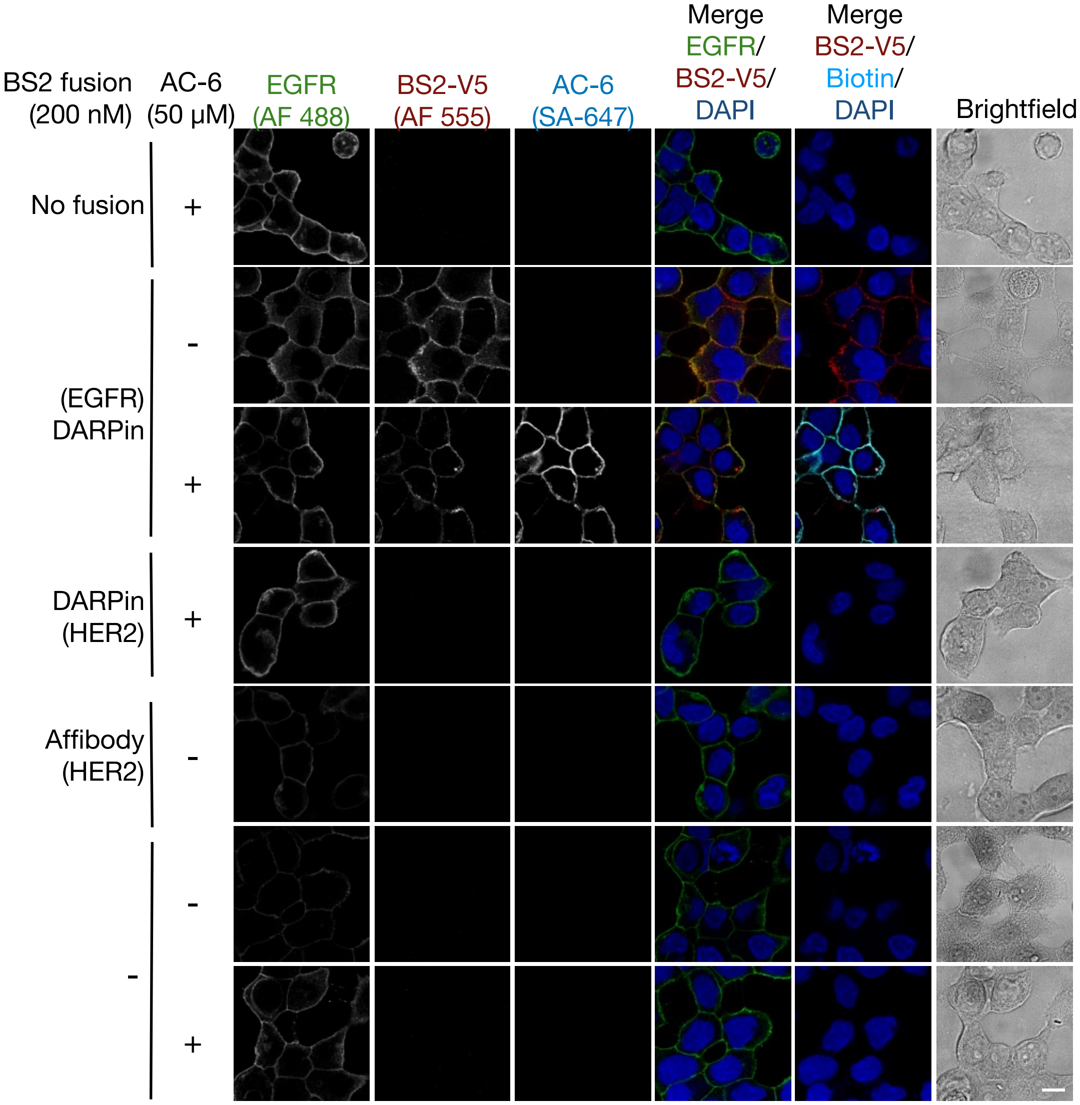

BS2 fusion (200 nM)
AC-6 (50 µM)
EGFR (AF 488)
BS2-V5 (AF 555)
AC-6 (SA-647)
Merge EGFR/ BS2-V5/ DAPI
Merge BS2-V5/ Biotin/ DAPI
Brightfield
No fusion
+
(EGFR) DARPin
-
+
DARPin (HER2)
+
Affibody (HER2)
-
-
-
+

**b**

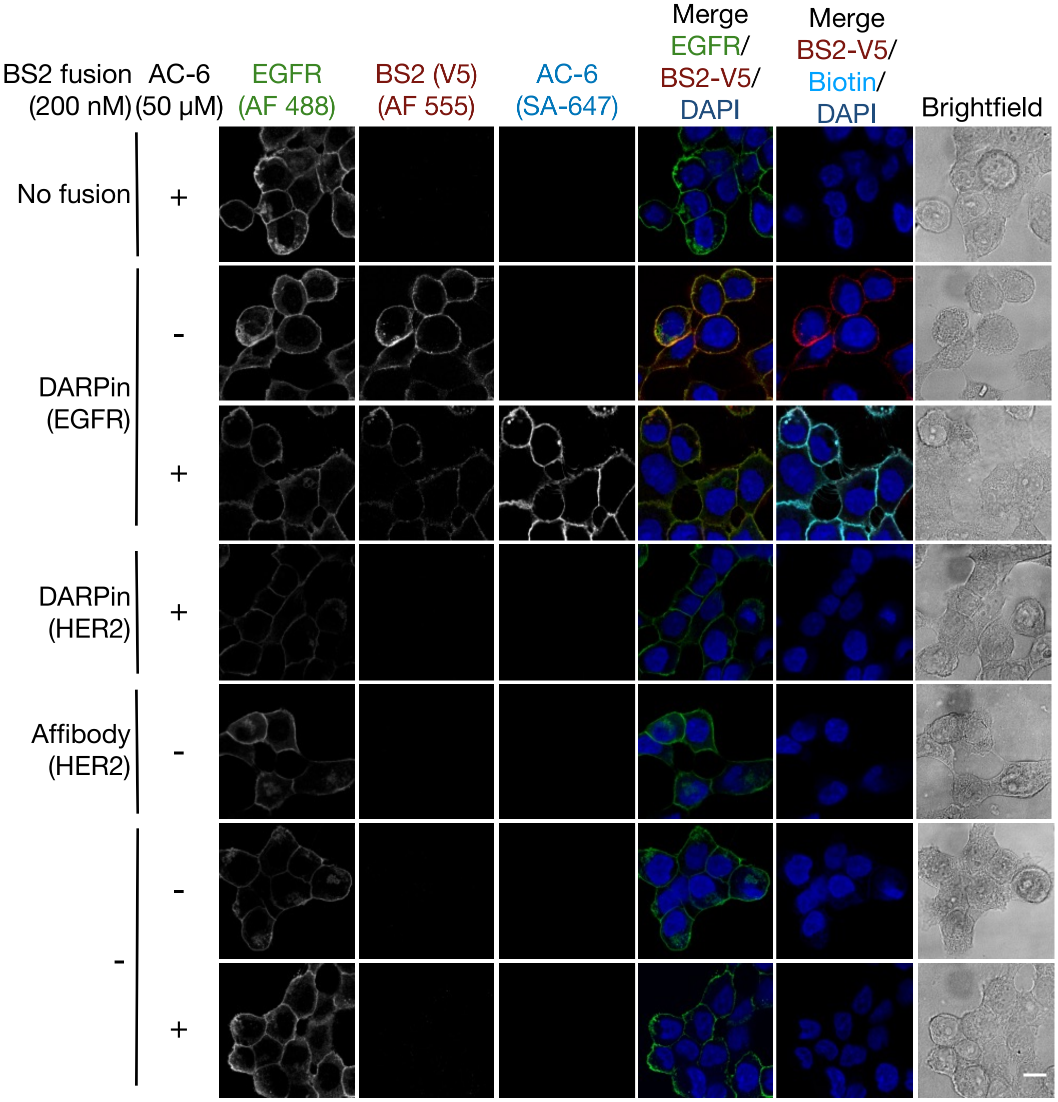

BS2 fusion (200 nM)
AC-6 (50 µM)
EGFR (AF 488)
BS2 (V5) (AF 555)
AC-6 (SA-647)
Merge EGFR/ BS2-V5/ DAPI
Merge BS2-V5/ Biotin/ DAPI
Brightfield
No fusion
+
DARPin (EGFR)
-
+
DARPin (HER2)
+
Affibody (HER2)
-
-
-
+

**c**

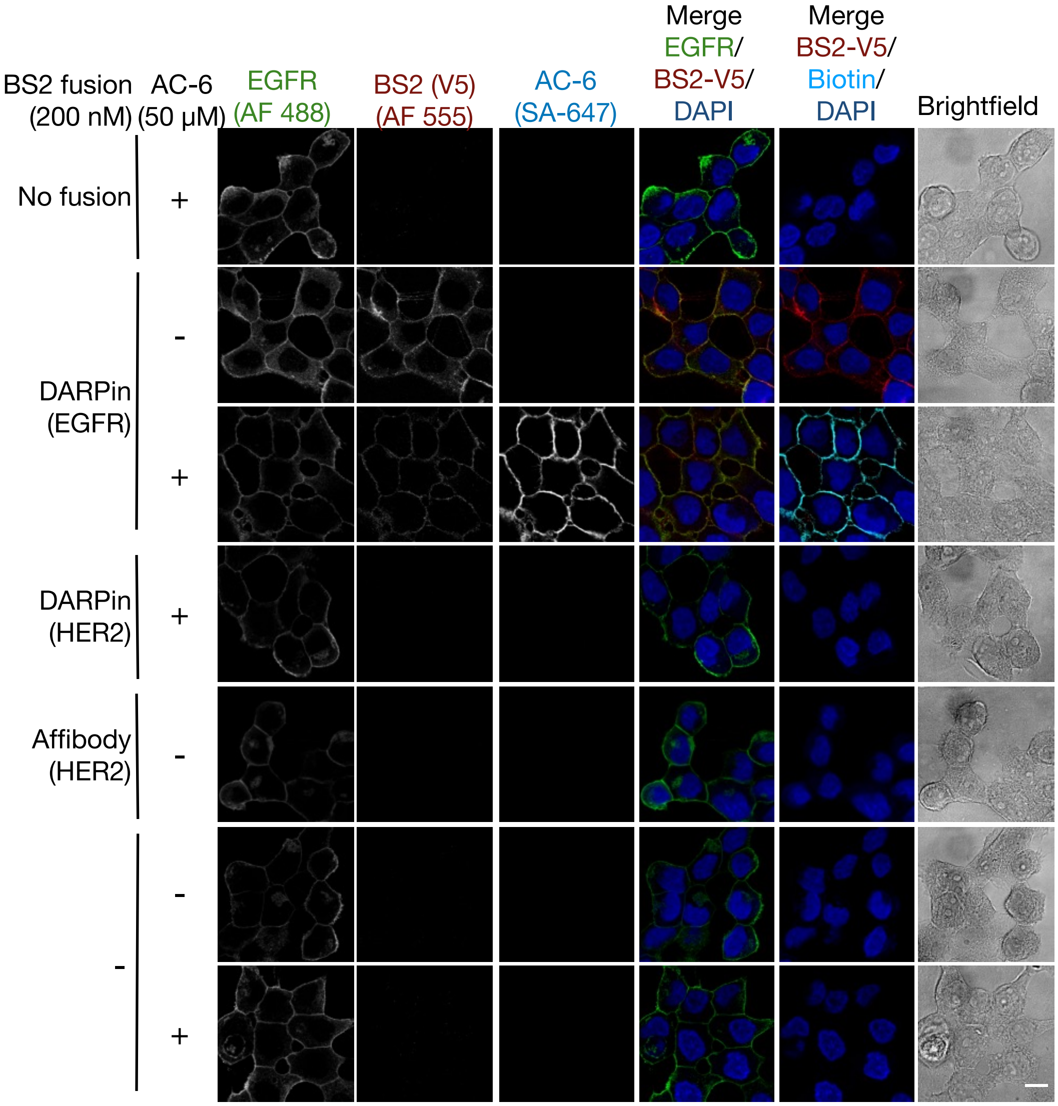

BS2 fusion (200 nM)
AC-6 (50 µM)
EGFR (AF 488)
BS2 (V5) (AF 555)
AC-6 (SA-647)
Merge EGFR/ BS2-V5/ DAPI
Merge BS2-V5/ Biotin/ DAPI
Brightfield
No fusion
+
DARPin (EGFR)
-
+
DARPin (HER2)
+
Affibody (HER2)
-
-
-
+

**d**

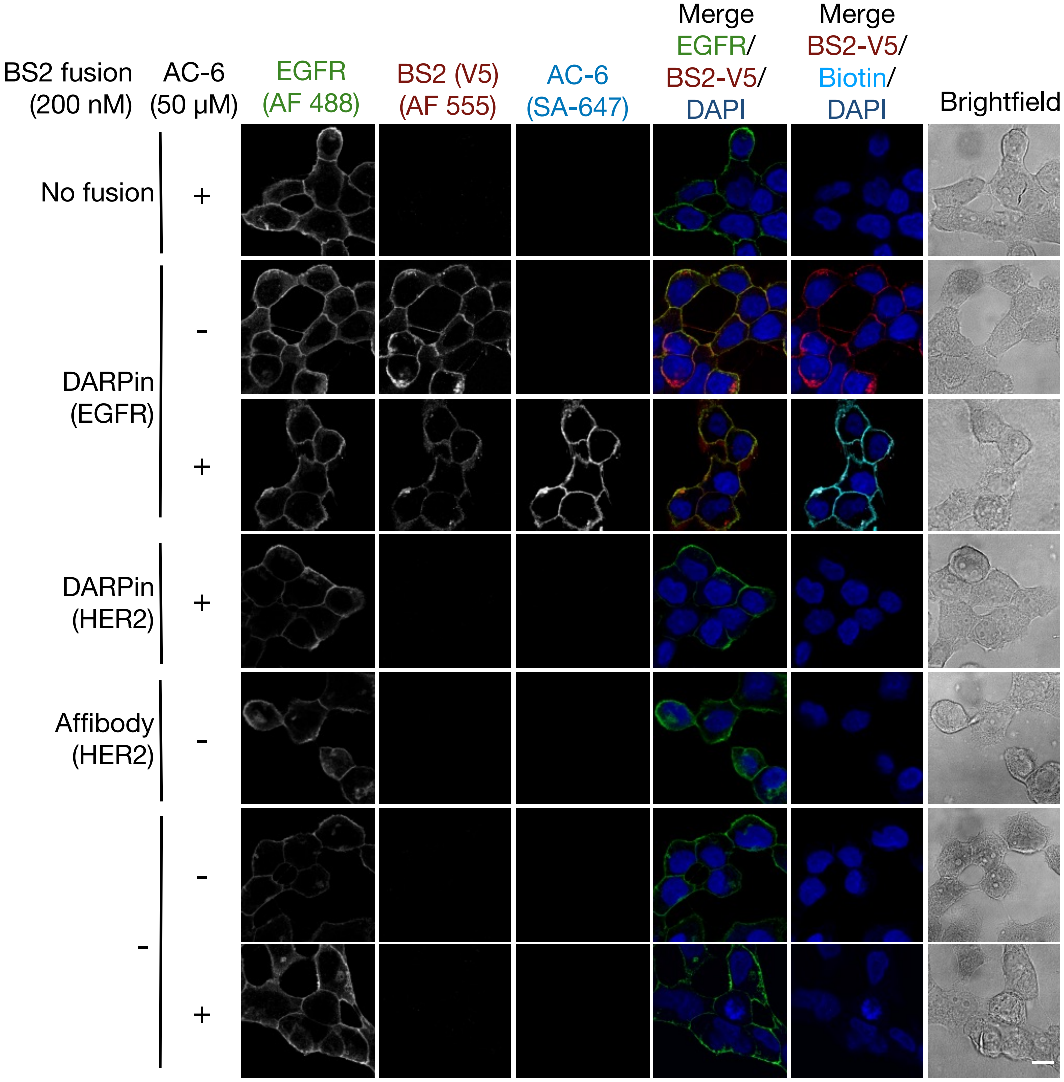


**Supplementary Fig. 23. Immunofluorescence imaging of EGFR-specific labeling in A431 cells using BS2-EGFR-binder fusions.** A, Confocal images of A431 cells endogenously expressing EGFR, labeled with 200 nM of BS2-EGFR-DARPinor BS2 without binders and 50 µM AC-6 for 20 seconds. Channels: EGFR (AF-488, green), BS2 fusion (V5/AF-555, red), AC-6/biotin (Streptavidin-AF647, cyan), DAPI (blue). Merge 1: EGFR/BS2 (yellow); Merge 2: BS2/Biotin (white). Scale bar, 10 µm. **a-d** = different fields of view (FOV)

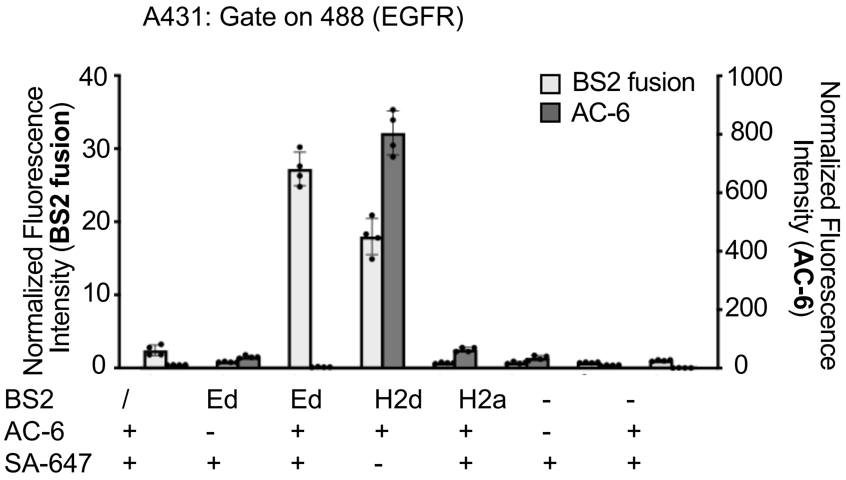


**Supplementary Fig. 24. Quantification of immunofluorescence imaging of EGFR-specific labeling in A431 cells using BS2-EGFR-binder fusions.**

Normalized fluorescence intensity of protein expression (light gray) and AC-6 labeling (dark gray) was calculated using ImageJ. An auto-threshold was applied to identify the EGFR area in the AF-488 channel of each image, and the labeled area was used to measure signal intensity in the BS2 protein channel (Alexa-555) and the AC-6 probe channel (Streptavidin-AF647). n = 4 different fields of view, error bars denote standard deviation.

Quantitative analysis: Correlation via Cell Profiler

**a**

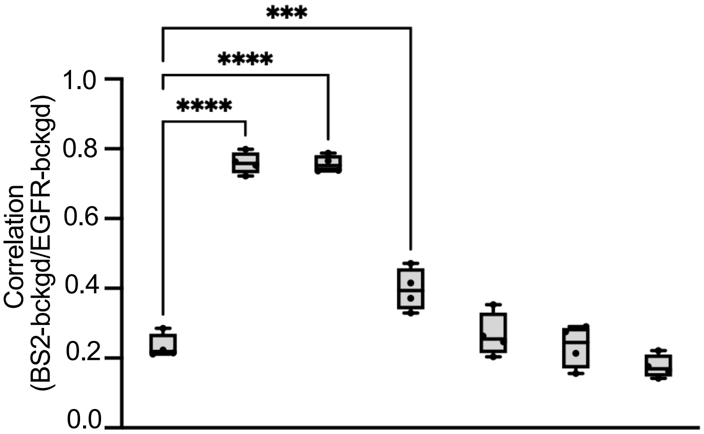


| | | | | | | | |
|---|---|---|---|---|---|---|---|
| BS2 | / | Ed | Ed | H2d | H2a | - | - |
| AC-6 | + | - | + | + | + | - | + |
| SA-647 | + | + | + | - | + | + | + |

**b**

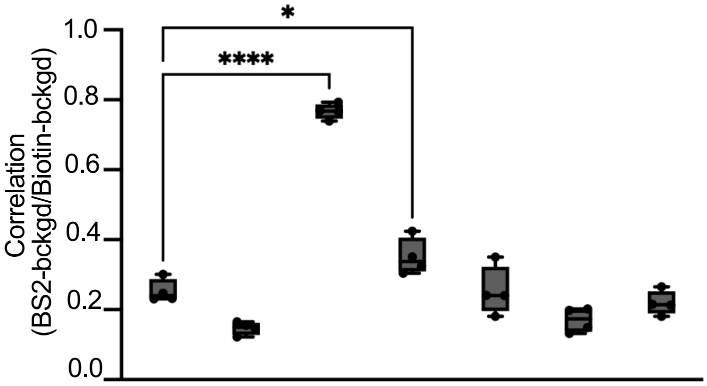


| | | | | | | | |
|---|---|---|---|---|---|---|---|
| BS2 | / | Ed | Ed | H2d | H2a | - | - |
| AC-6 | + | - | + | + | + | - | + |
| SA-647 | + | + | + | - | + | + | + |

**Supplementary Fig. 25. Colocalization of EGFR, BS2-Ed, and AC-6 labeling in A431 cells using BS2-EGFR-binder fusion.** Correlation analysis between HER2 and BS2-binder (**a**) and Biotin labeling and BS2-binder (**b**) channels was performed using CellProfiler. Controls include non-transfected, BS2-only, and EGFR-binder constructs. Data represent the mean values from all replicates, with error bars indicating standard deviation (n = 4 fields of view).

**a**

**FOV 1**

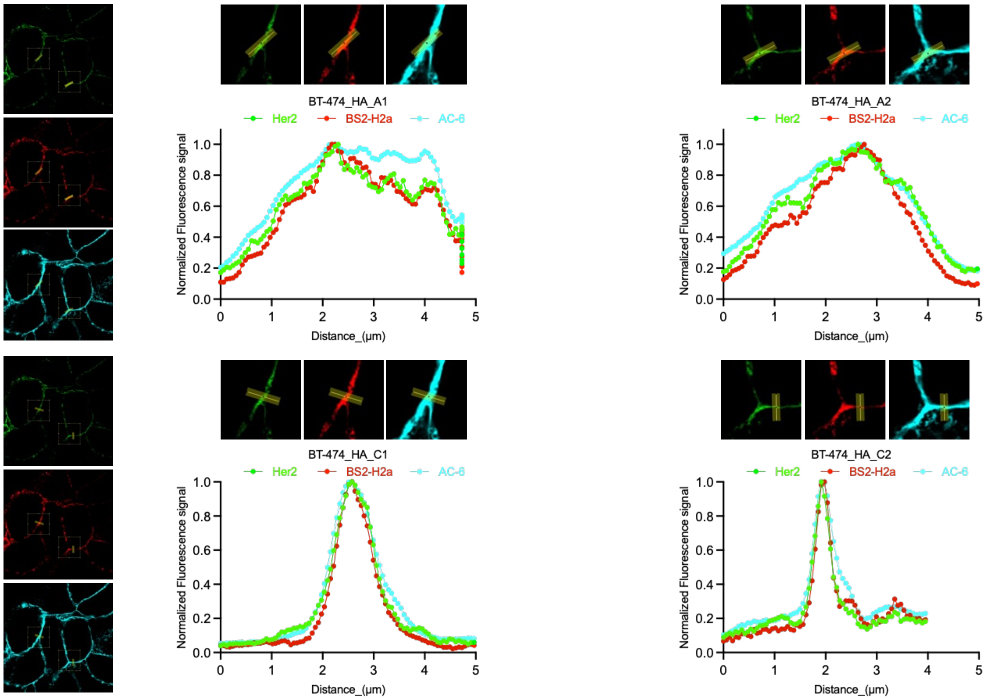

BT-474_HA_A1
Her2
BS2-H2a
AC-6
Normalized Fluorescence signal
0.0 0.2 0.4 0.6 0.8 1.0
0 1 2 3 4 5
Distance_(µm)
BT-474_HA_A2
Her2
BS2-H2a
AC-6
Normalized Fluorescence signal
0.0 0.2 0.4 0.6 0.8 1.0
0 1 2 3 4 5
Distance_(µm)
BT-474_HA_C1
Her2
BS2-H2a
AC-6
Normalized Fluorescence signal
0.0 0.2 0.4 0.6 0.8 1.0
0 1 2 3 4 5
Distance_(µm)
BT-474_HA_C2
Her2
BS2-H2a
AC-6
Normalized Fluorescence signal
0.0 0.2 0.4 0.6 0.8 1.0
0 1 2 3 4 5
Distance_(µm)


**b**

**FOV 2**

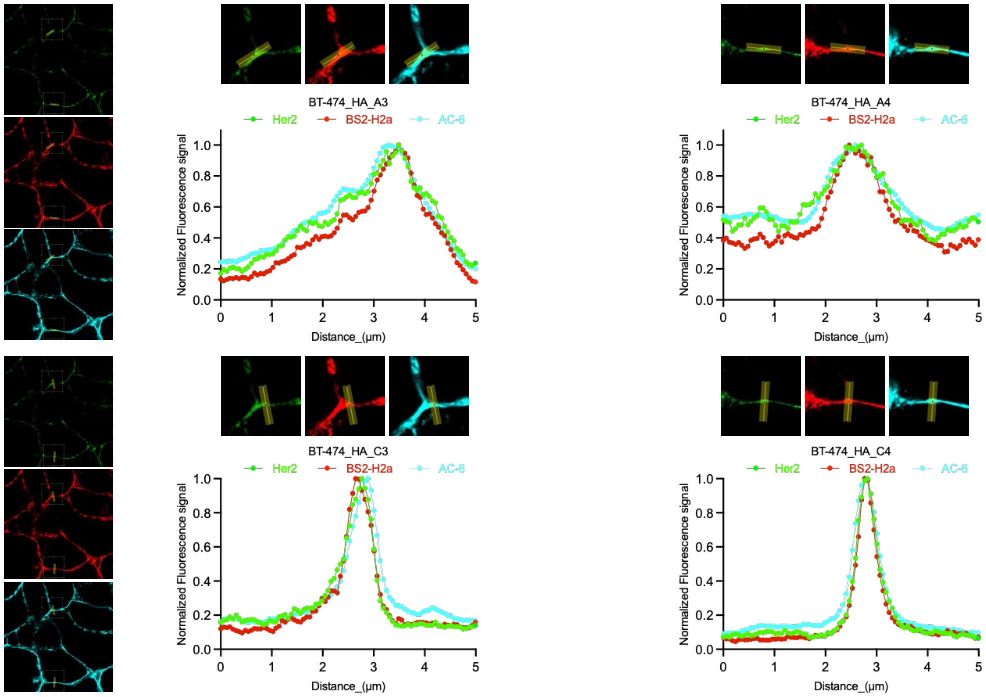

BT-474_HA_A3
Her2
BS2-H2a
AC-6
Normalized Fluorescence signal
0.0 0.2 0.4 0.6 0.8 1.0
0 1 2 3 4 5
Distance_(µm)
BT-474_HA_A4
Her2
BS2-H2a
AC-6
Normalized Fluorescence signal
0.0 0.2 0.4 0.6 0.8 1.0
0 1 2 3 4 5
Distance_(µm)
BT-474_HA_C3
Her2
BS2-H2a
AC-6
Normalized Fluorescence signal
0.0 0.2 0.4 0.6 0.8 1.0
0 1 2 3 4 5
Distance_(µm)
BT-474_HA_C4
Her2
BS2-H2a
AC-6
Normalized Fluorescence signal
0.0 0.2 0.4 0.6 0.8 1.0
0 1 2 3 4 5
Distance_(µm)

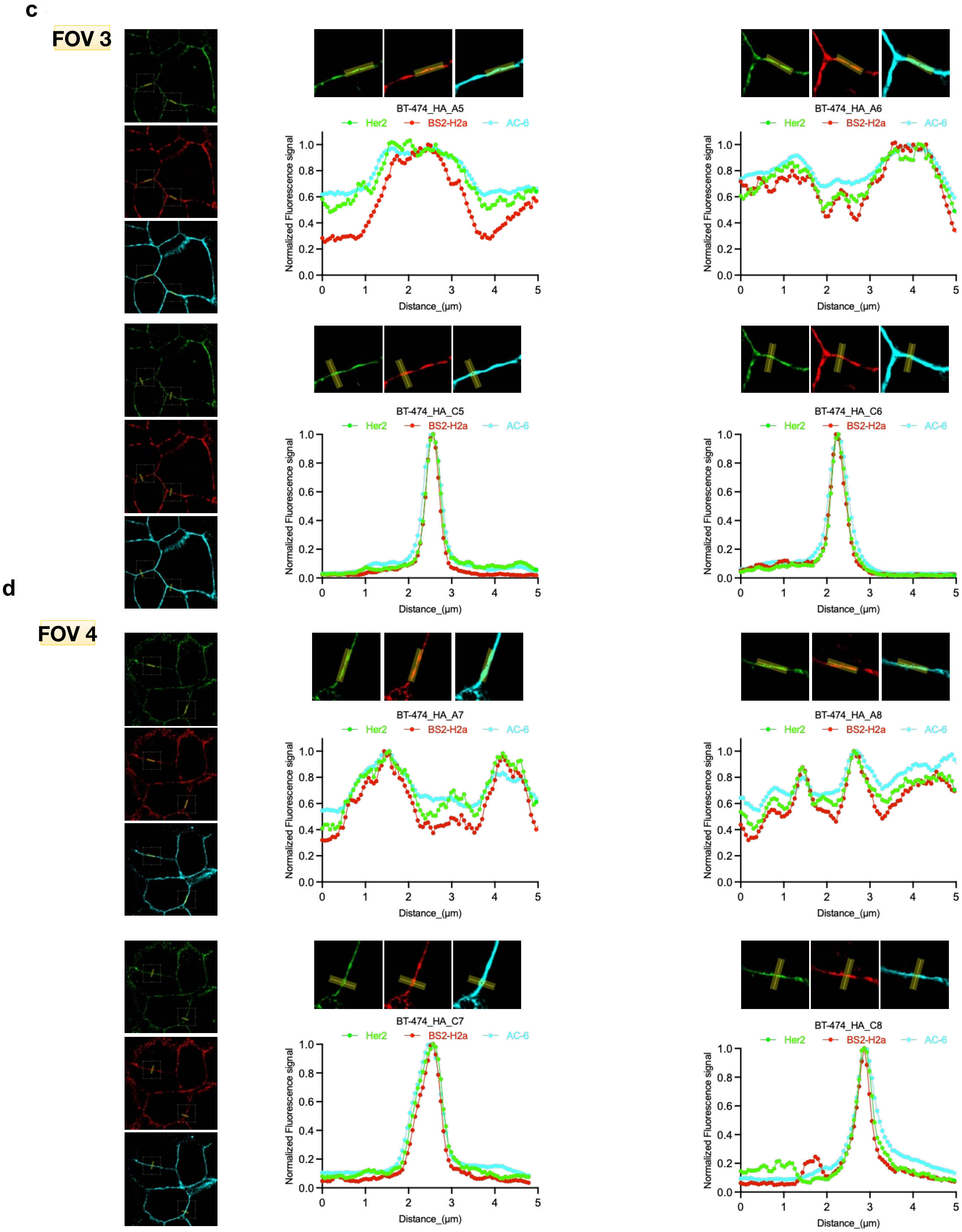


**Supplementary Fig. 26. High-resolution line plots analysis of HER2-targeted AC-6 labeling in BT474 cells with HER2-Affibody BS2.** Plot profiles of HER2 expression (green), BS2-H2a (red), and AC-6 labeling (cyan) are extracted from two representative BT474 cells, across and along four different sections. Normalized fluorescence intensity profiles demonstrate precise membrane co-localization of the three signals. Images represent a single z-plane.**a-d** represent 4 different fields of view.

**a**

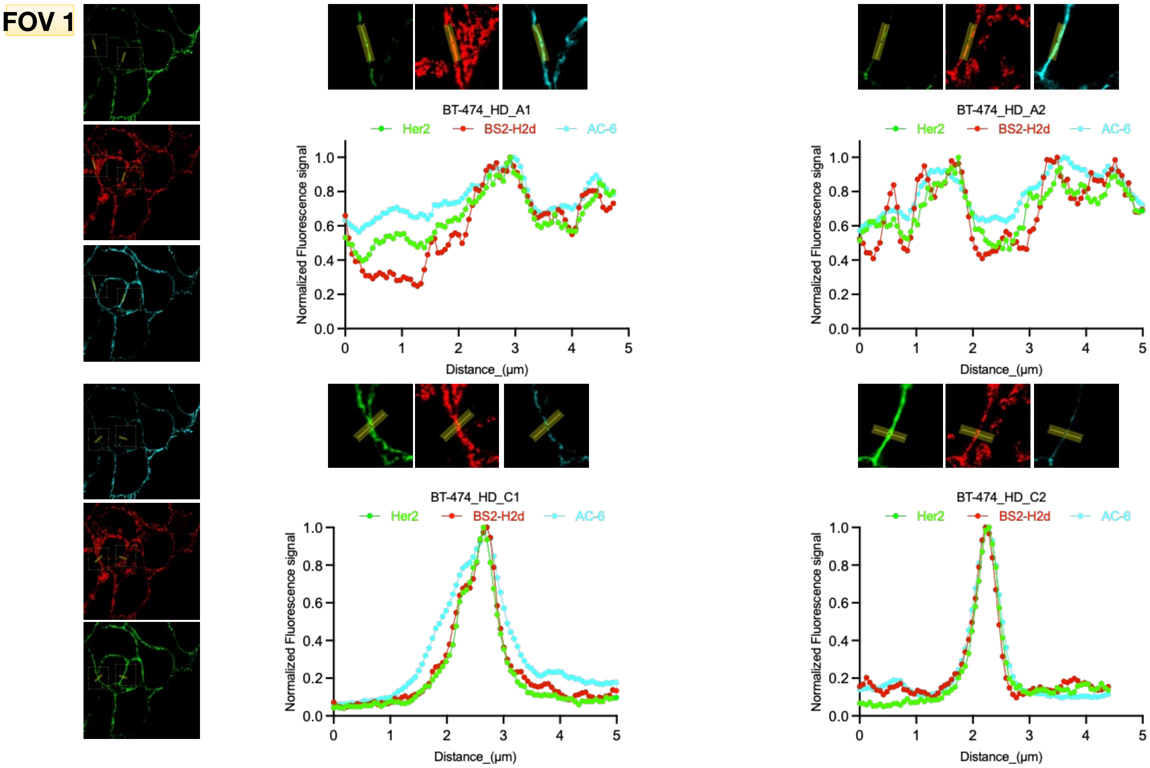


FOV 1
BT-474_HD_A1
Her2
BS2-H2d
AC-6
Normalized Fluorescence signal
0.0 0.2 0.4 0.6 0.8 1.0
0 1 2 3 4 5
Distance_(µm)
BT-474_HD_A2
Her2
BS2-H2d
AC-6
Normalized Fluorescence signal
0.0 0.2 0.4 0.6 0.8 1.0
0 1 2 3 4 5
Distance_(µm)
BT-474_HD_C1
Her2
BS2-H2d
AC-6
Normalized Fluorescence signal
0.0 0.2 0.4 0.6 0.8 1.0
0 1 2 3 4 5
Distance_(µm)
BT-474_HD_C2
Her2
BS2-H2d
AC-6
Normalized Fluorescence signal
0.0 0.2 0.4 0.6 0.8 1.0
0 1 2 3 4 5
Distance_(µm)


**b**

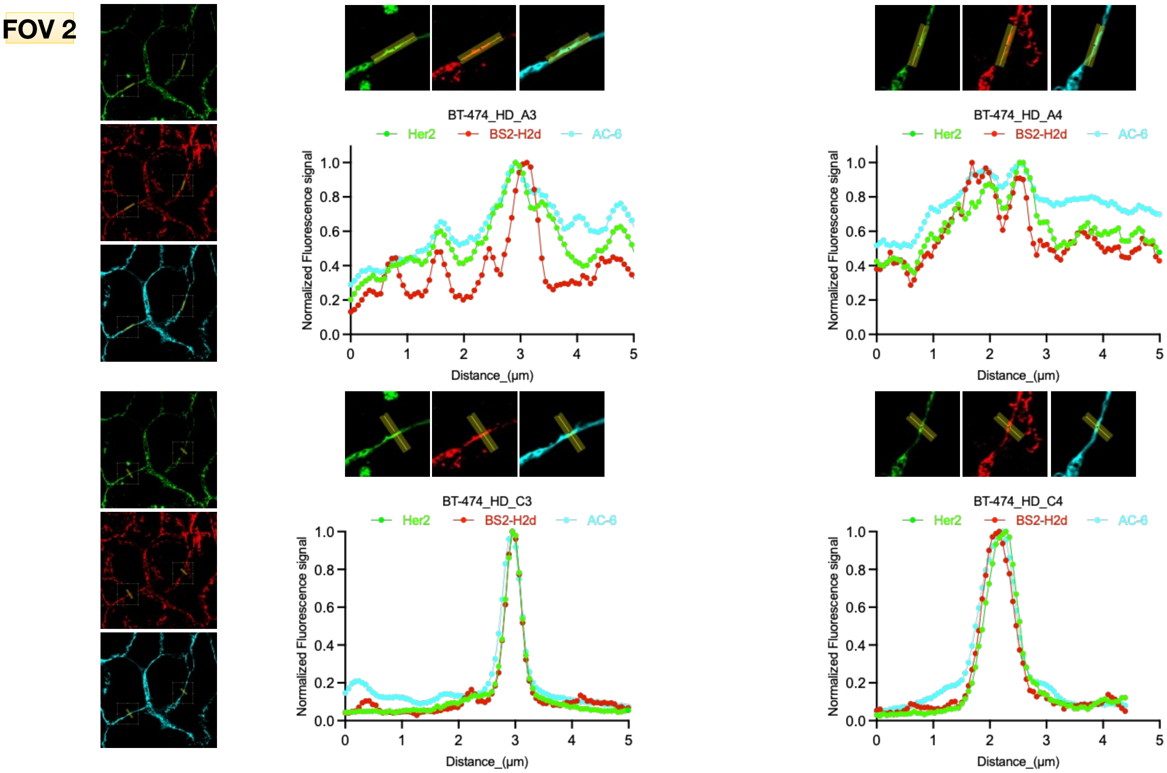


FOV 2
BT-474_HD_A3
Her2
BS2-H2d
AC-6
Normalized Fluorescence signal
0.0 0.2 0.4 0.6 0.8 1.0
0 1 2 3 4 5
Distance_(µm)
BT-474_HD_A4
Her2
BS2-H2d
AC-6
Normalized Fluorescence signal
0.0 0.2 0.4 0.6 0.8 1.0
0 1 2 3 4 5
Distance_(µm)
BT-474_HD_C3
Her2
BS2-H2d
AC-6
Normalized Fluorescence signal
0.0 0.2 0.4 0.6 0.8 1.0
0 1 2 3 4 5
Distance_(µm)
BT-474_HD_C4
Her2
BS2-H2d
AC-6
Normalized Fluorescence signal
0.0 0.2 0.4 0.6 0.8 1.0
0 1 2 3 4 5
Distance_(µm)

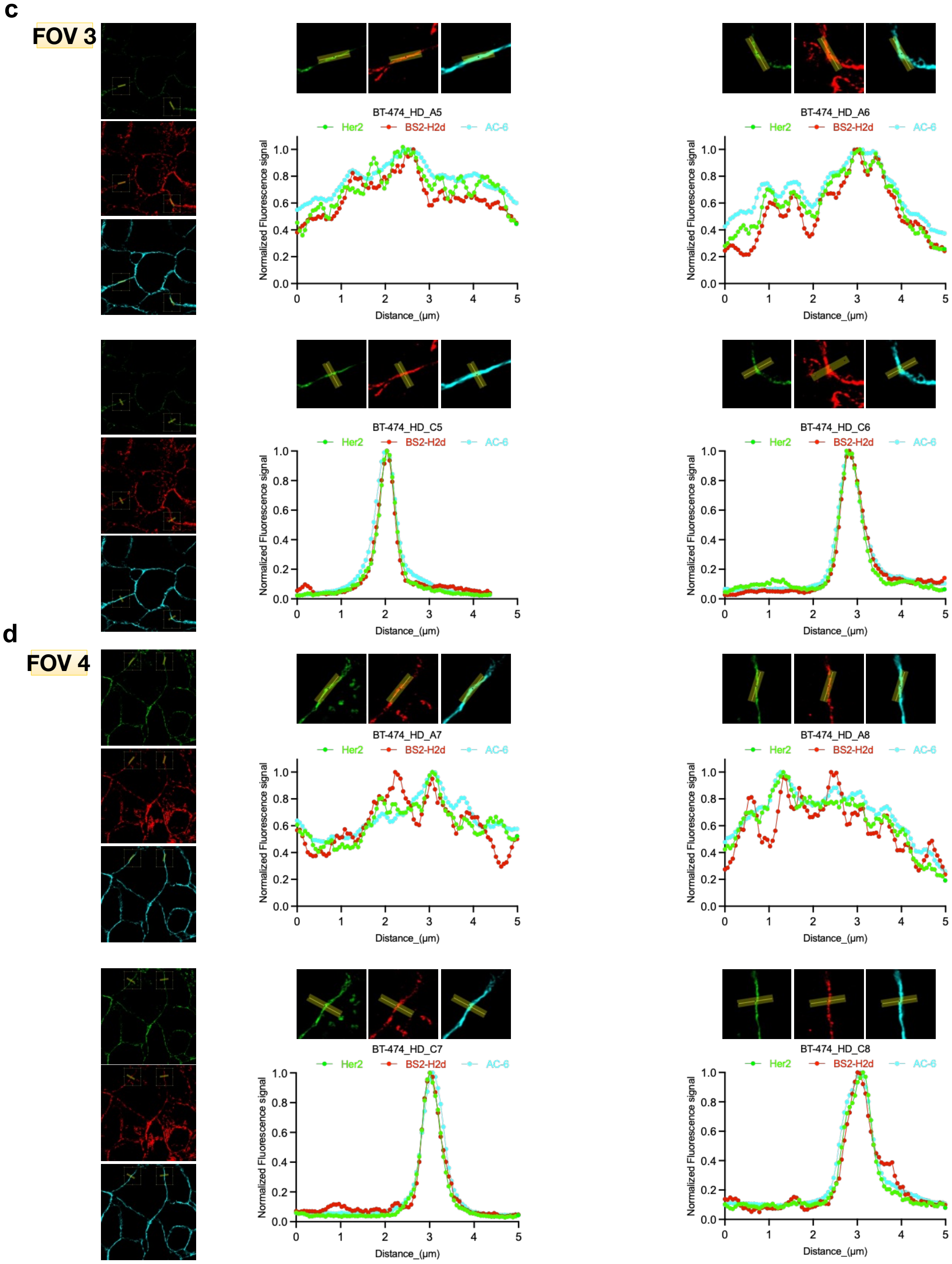


**Supplementary Fig. 27. High-resolution line plots analysis of HER2-targeted AC-6 labeling in BT474 cells with HER2-DARPin BS2.**

Plot profiles of HER2 expression (green), BS2-H2d (red), and AC-6 labeling (cyan) are extracted from two representative BT474 cells, across and along four sections. Normalized fluorescence intensity profiles demonstrate precise membrane co-localization of the three signals. Images represent a single z-plane. **a-d** represent 4 different fields of view.

**a**

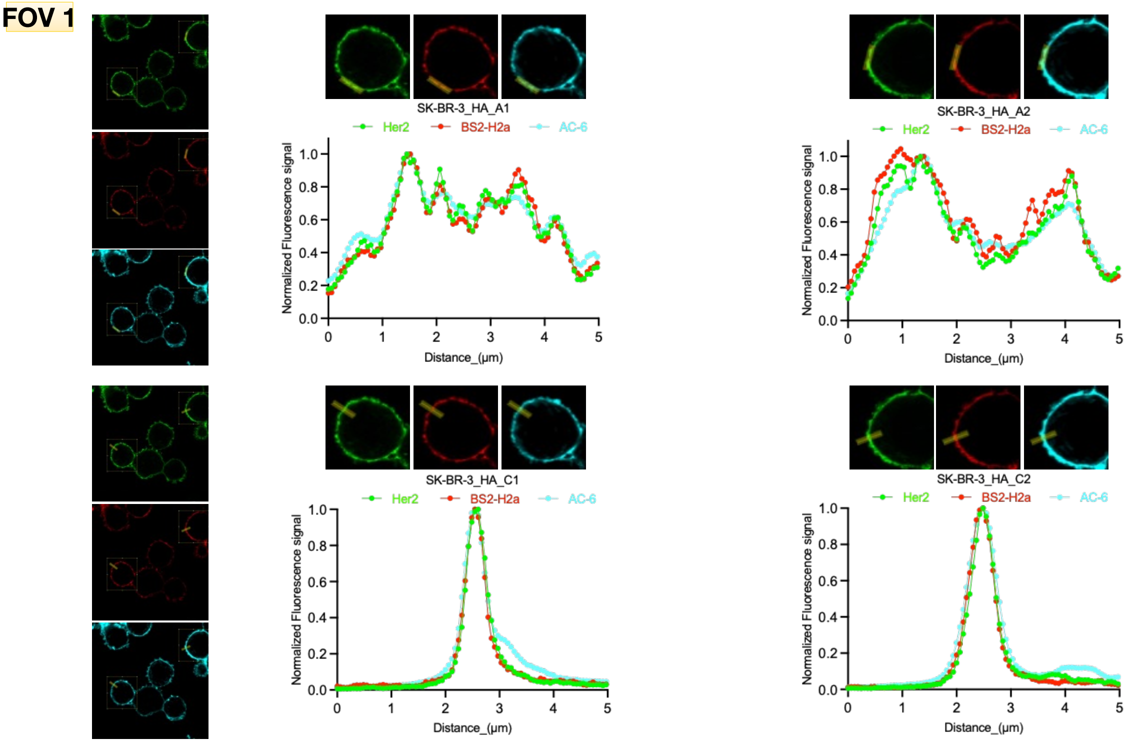

FOV 1
SK-BR-3_HA_A1
Her2
BS2-H2a
AC-6
Normalized Fluorescence signal
0.0 0.2 0.4 0.6 0.8 1.0
0 1 2 3 4 5
Distance_(µm)
SK-BR-3_HA_A2
Her2
BS2-H2a
AC-6
Normalized Fluorescence signal
0.0 0.2 0.4 0.6 0.8 1.0
0 1 2 3 4 5
Distance_(µm)
SK-BR-3_HA_C1
Her2
BS2-H2a
AC-6
Normalized Fluorescence signal
0.0 0.2 0.4 0.6 0.8 1.0
0 1 2 3 4 5
Distance_(µm)
SK-BR-3_HA_C2
Her2
BS2-H2a
AC-6
Normalized Fluorescence signal
0.0 0.2 0.4 0.6 0.8 1.0
0 1 2 3 4 5
Distance_(µm)


**b**

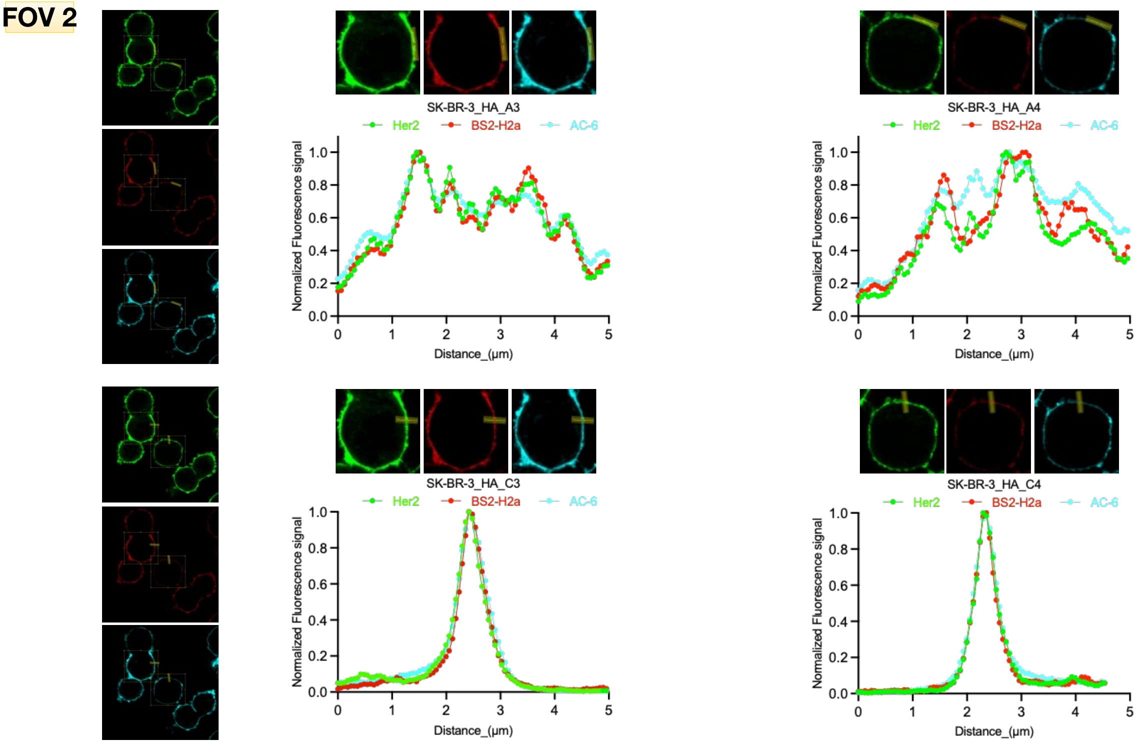

FOV 2
SK-BR-3_HA_A3
Her2
BS2-H2a
AC-6
Normalized Fluorescence signal
0.0 0.2 0.4 0.6 0.8 1.0
0 1 2 3 4 5
Distance_(µm)
SK-BR-3_HA_A4
Her2
BS2-H2a
AC-6
Normalized Fluorescence signal
0.0 0.2 0.4 0.6 0.8 1.0
0 1 2 3 4 5
Distance_(µm)
SK-BR-3_HA_C3
Her2
BS2-H2a
AC-6
Normalized Fluorescence signal
0.0 0.2 0.4 0.6 0.8 1.0
0 1 2 3 4 5
Distance_(µm)
SK-BR-3_HA_C4
Her2
BS2-H2a
AC-6
Normalized Fluorescence signal
0.0 0.2 0.4 0.6 0.8 1.0
0 1 2 3 4 5
Distance_(µm)

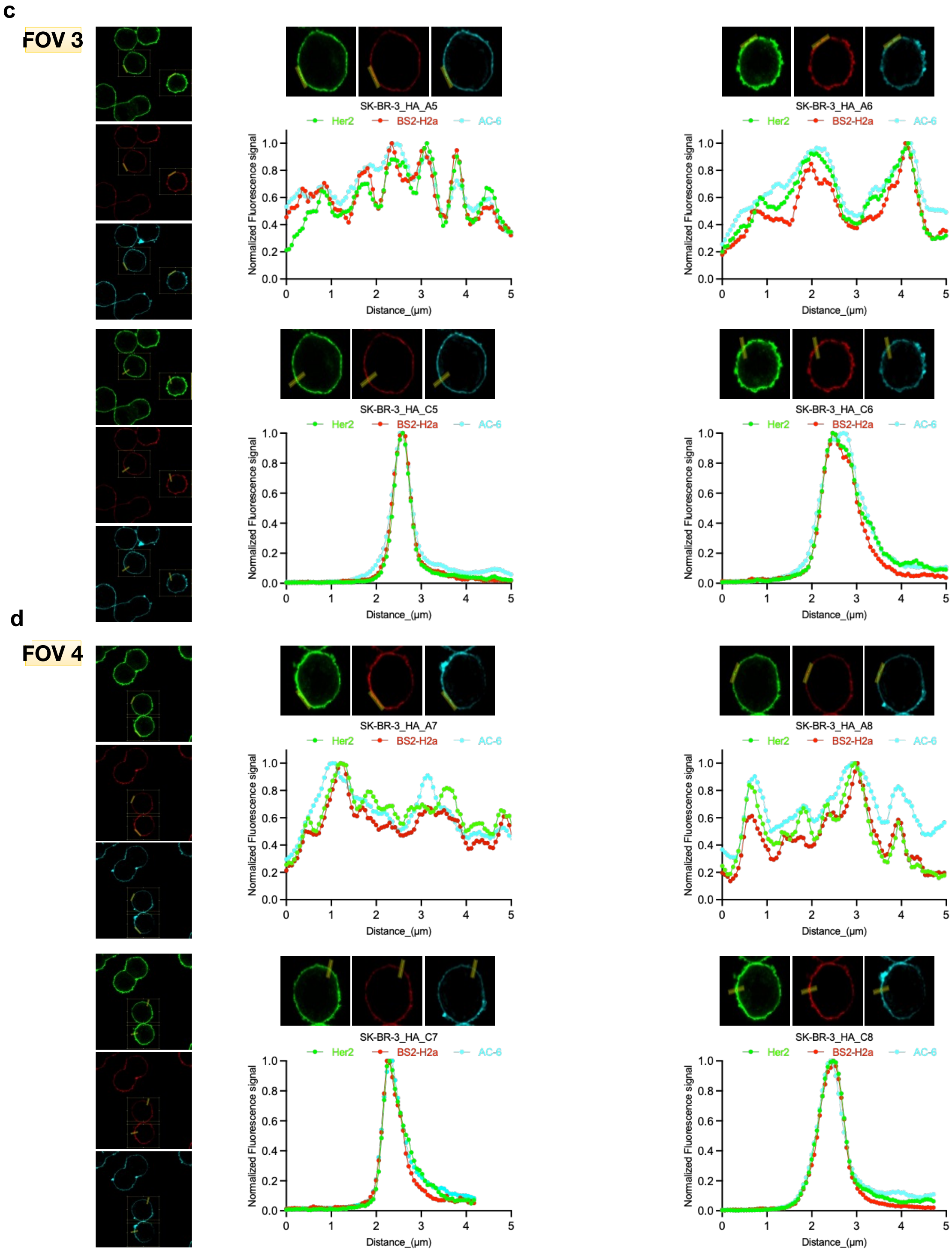


**Supplementary Fig. 28. High-resolution line plots analysis of HER2-targeted AC-6 labeling in SKBR3 cells with HER2-Affibody BS2.**Plot profiles of HER2 expression (green), BS2-H2a (red), and AC-6 labeling (cyan) are extracted from two representative SKBR3 cells, across and along four sections. Normalized fluorescence intensity profiles demonstrate precise membrane co-localization of the three signals. Images represent a single z-plane. **a-d** represent 4 different fields of view.

**a**

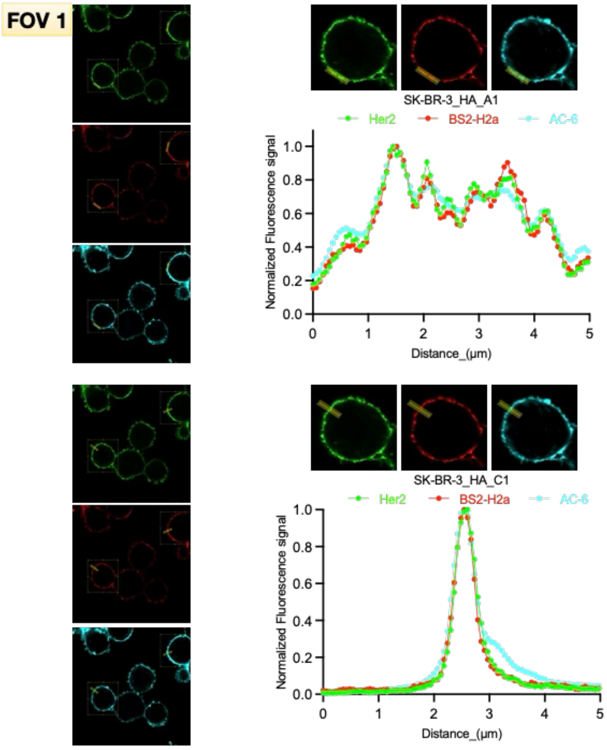

FOV 1
SK-BR-3_HA_A1
Her2
BS2-H2a
AC-6
Normalized Fluorescence signal
0.0 0.2 0.4 0.6 0.8 1.0
0 1 2 3 4 5
Distance_(µm)
SK-BR-3_HA_A2
Her2
BS2-H2a
AC-6
Normalized Fluorescence signal
0.0 0.2 0.4 0.6 0.8 1.0
0 1 2 3 4 5
Distance_(µm)
SK-BR-3_HA_C1
Her2
BS2-H2a
AC-6
Normalized Fluorescence signal
0.0 0.2 0.4 0.6 0.8 1.0
0 1 2 3 4 5
Distance_(µm)
SK-BR-3_HA_C2
Her2
BS2-H2a
AC-6
Normalized Fluorescence signal
0.0 0.2 0.4 0.6 0.8 1.0
0 1 2 3 4 5
Distance_(µm)


**b**

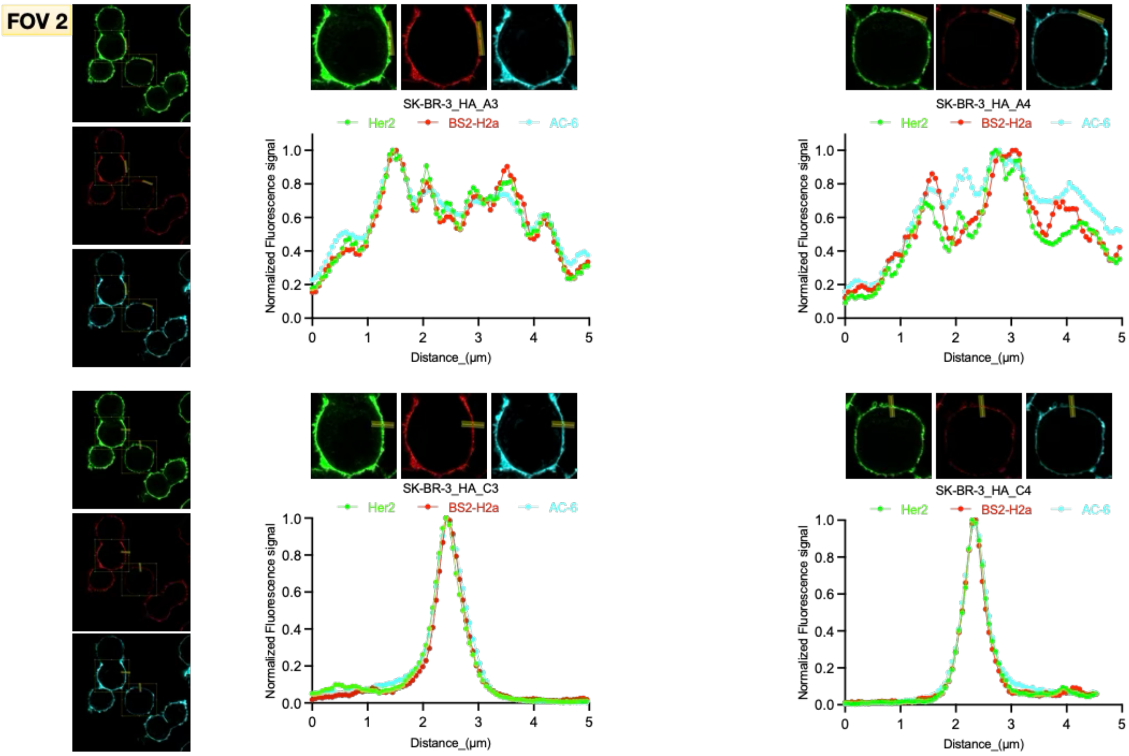

FOV 2
SK-BR-3_HA_A3
Her2
BS2-H2a
AC-6
Normalized Fluorescence signal
0.0 0.2 0.4 0.6 0.8 1.0
0 1 2 3 4 5
Distance_(µm)
SK-BR-3_HA_A4
Her2
BS2-H2a
AC-6
Normalized Fluorescence signal
0.0 0.2 0.4 0.6 0.8 1.0
0 1 2 3 4 5
Distance_(µm)
SK-BR-3_HA_C3
Her2
BS2-H2a
AC-6
Normalized Fluorescence signal
0.0 0.2 0.4 0.6 0.8 1.0
0 1 2 3 4 5
Distance_(µm)
SK-BR-3_HA_C4
Her2
BS2-H2a
AC-6
Normalized Fluorescence signal
0.0 0.2 0.4 0.6 0.8 1.0
0 1 2 3 4 5
Distance_(µm)

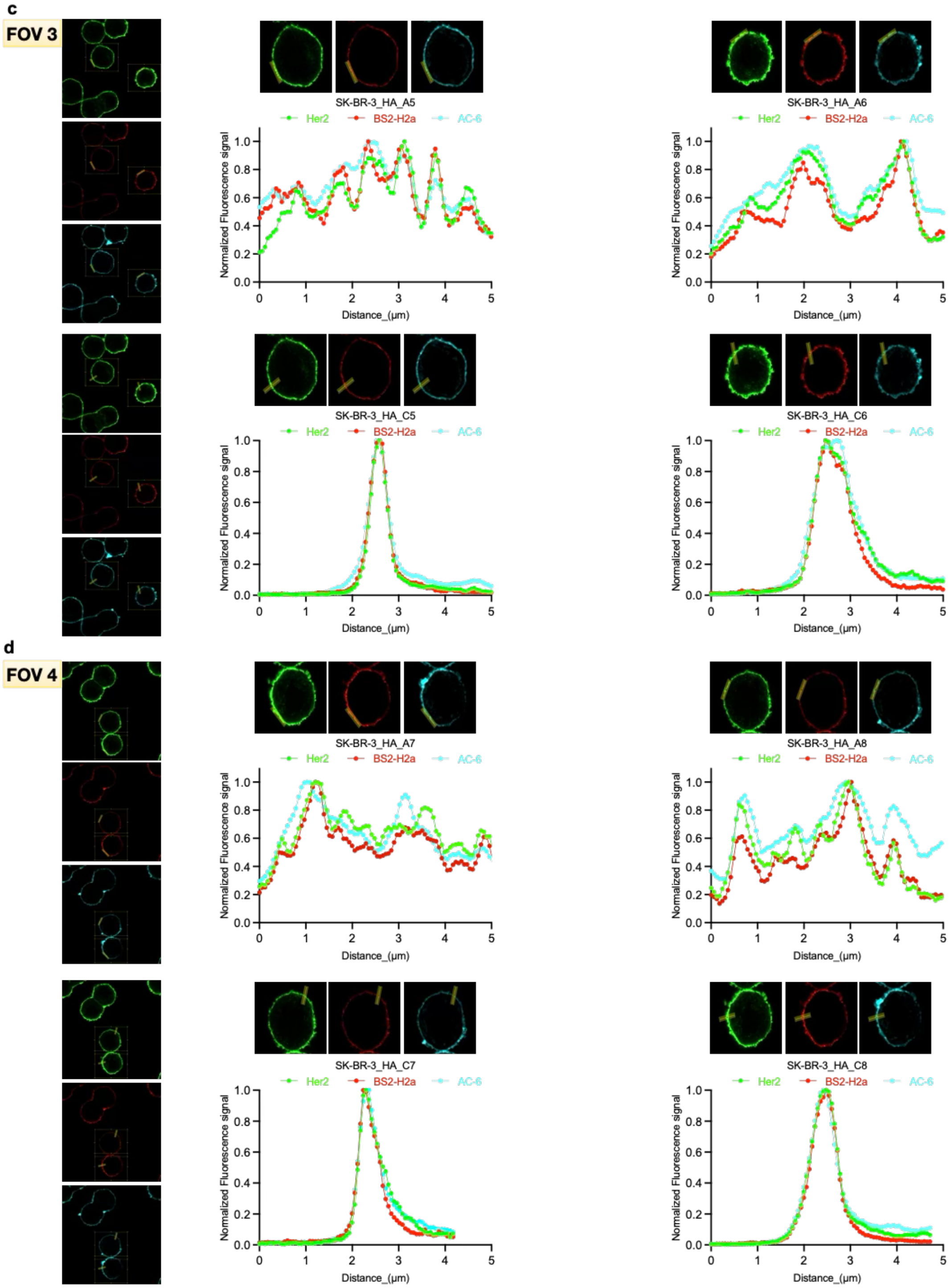


**Supplementary Fig. 29. High-resolution line plots analysis of HER2-targeted AC-6 labeling in SKBR3 cells with HER2-DARPin BS2.**Plot profiles of HER2 expression (green), BS2-H2d (red), and AC-6 labeling (cyan) are extracted from two representative SKBR3 cells, across and along four sections. Normalized fluorescence intensity profiles demonstrate precise membrane co-localization of the three signals. Images represent a single z-plane. **a-d** represent 4 different fields of view.

**a**

**FOV 1**

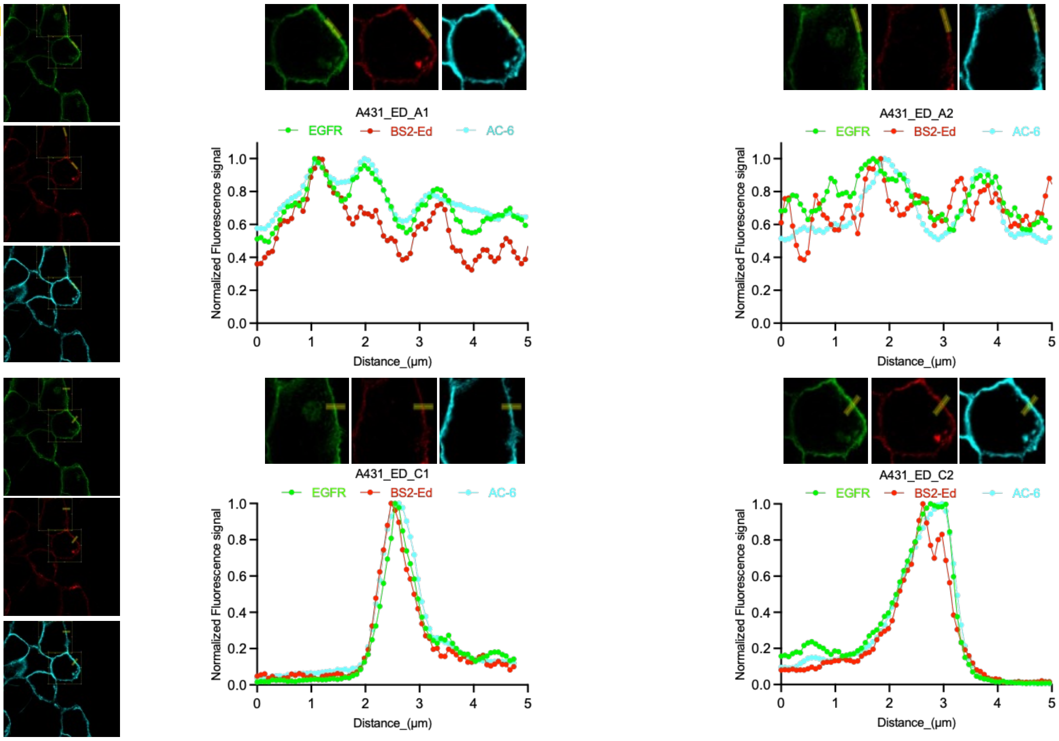

A431_ED_A1
EGFR
BS2-Ed
AC-6
Normalized Fluorescence signal
0.0 0.2 0.4 0.6 0.8 1.0
0 1 2 3 4 5
Distance_(µm)
A431_ED_A2
EGFR
BS2-Ed
AC-6
Normalized Fluorescence signal
0.0 0.2 0.4 0.6 0.8 1.0
0 1 2 3 4 5
Distance_(µm)
A431_ED_C1
EGFR
BS2-Ed
AC-6
Normalized Fluorescence signal
0.0 0.2 0.4 0.6 0.8 1.0
0 1 2 3 4 5
Distance_(µm)
A431_ED_C2
EGFR
BS2-Ed
AC-6
Normalized Fluorescence signal
0.0 0.2 0.4 0.6 0.8 1.0
0 1 2 3 4 5
Distance_(µm)


**b**

**FOV 2**

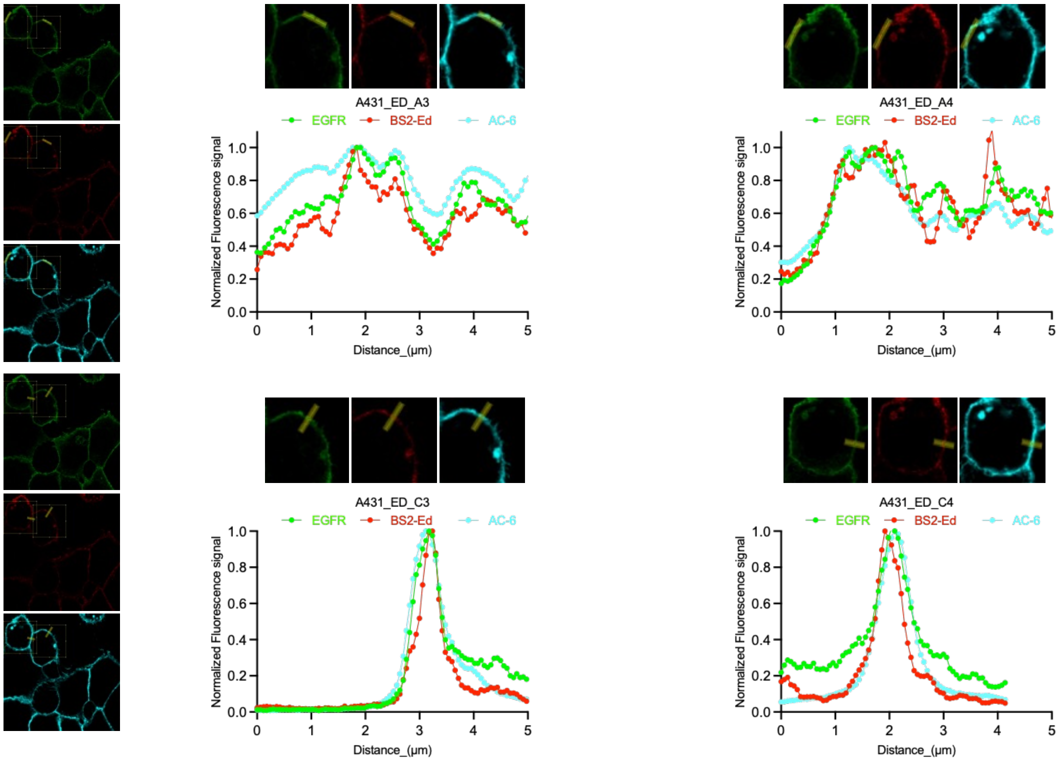

A431_ED_A3
EGFR
BS2-Ed
AC-6
Normalized Fluorescence signal
0.0 0.2 0.4 0.6 0.8 1.0
0 1 2 3 4 5
Distance_(µm)
A431_ED_A4
EGFR
BS2-Ed
AC-6
Normalized Fluorescence signal
0.0 0.2 0.4 0.6 0.8 1.0
0 1 2 3 4 5
Distance_(µm)
A431_ED_C3
EGFR
BS2-Ed
AC-6
Normalized Fluorescence signal
0.0 0.2 0.4 0.6 0.8 1.0
0 1 2 3 4 5
Distance_(µm)
A431_ED_C4
EGFR
BS2-Ed
AC-6
Normalized Fluorescence signal
0.0 0.2 0.4 0.6 0.8 1.0
0 1 2 3 4 5
Distance_(µm)

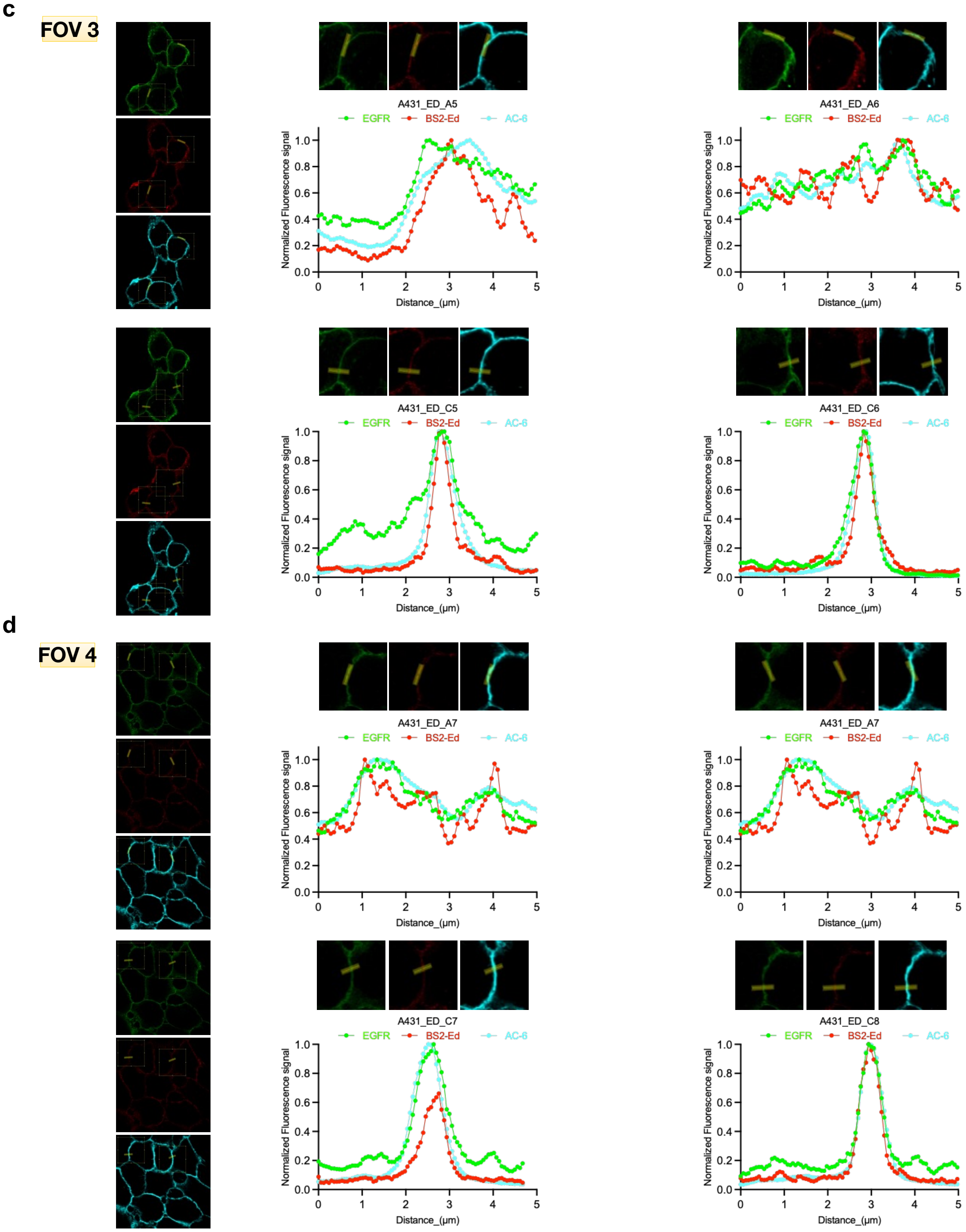



**Supplementary Fig. 30. High-resolution line plots analysis of EGFR-targeted AC-6 labeling in A431 cells with EGFR-DarpIN-BS2.**

Plot profiles of EGFR expression (green), BS2-Ed (red), and AC-6 labeling (cyan) are extracted from two representative A431 cells, across and along four sections. Normalized fluorescence intensity profiles demonstrate precise membrane co-localization of the three signals. Images represent a single z-plane. **a-d** represent 4 different fields of view.

**a**

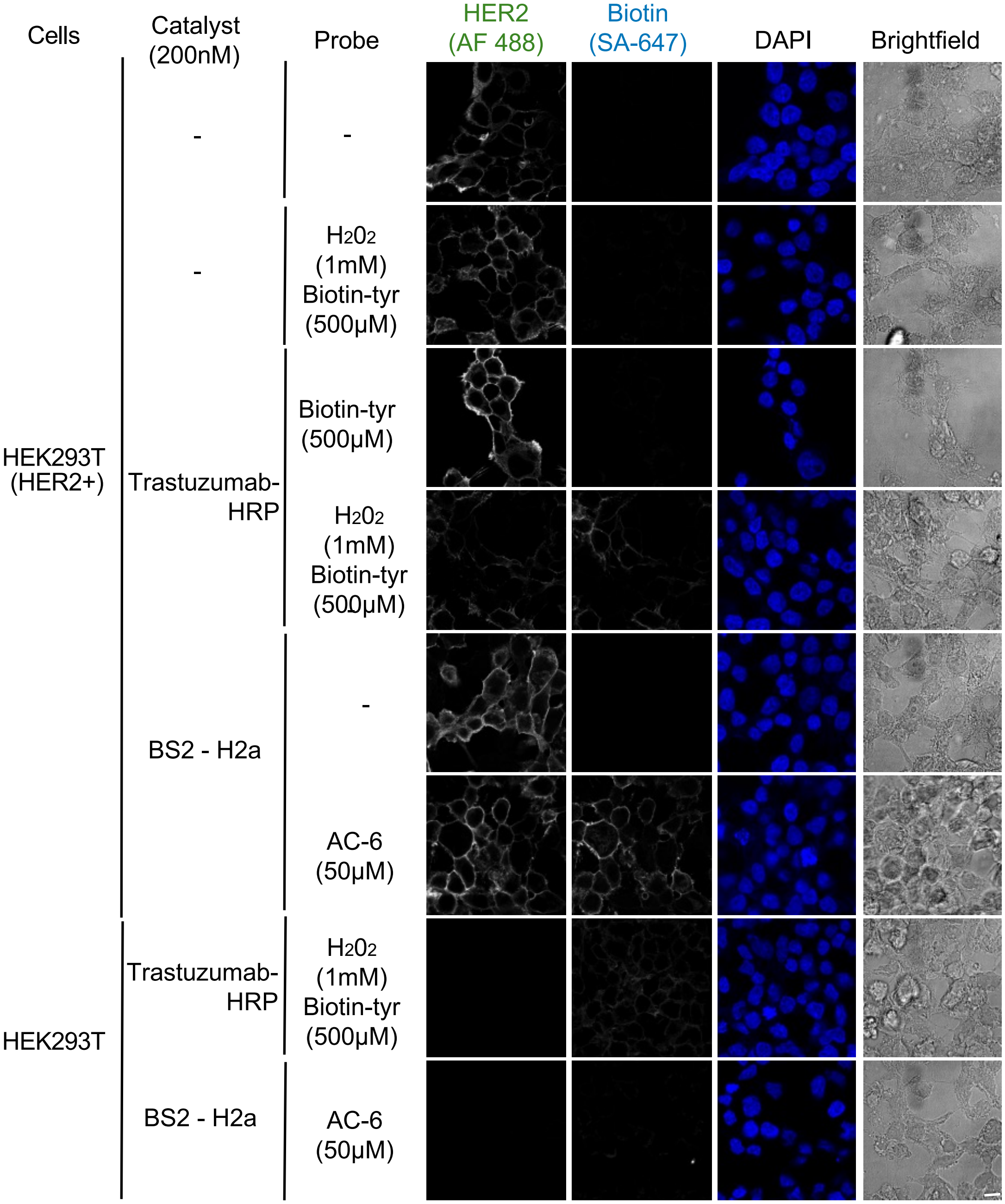

Cells
Catalyst (200nM)
Probe
HER2 (AF 488)
Biotin (SA-647)
DAPI
Brightfield
HEK293T (HER2+)
-
-
-
$H_20_2$ (1mM) Biotin-tyr (500µM)
Trastuzumab-HRP
Biotin-tyr (500µM)
$H_20_2$ (1mM) Biotin-tyr (500µM)
BS2 - H2a
-
AC-6 (50µM)
HEK293T
Trastuzumab-HRP
$H_20_2$ (1mM) Biotin-tyr (500µM)
BS2 - H2a
AC-6 (50µM)

**b**

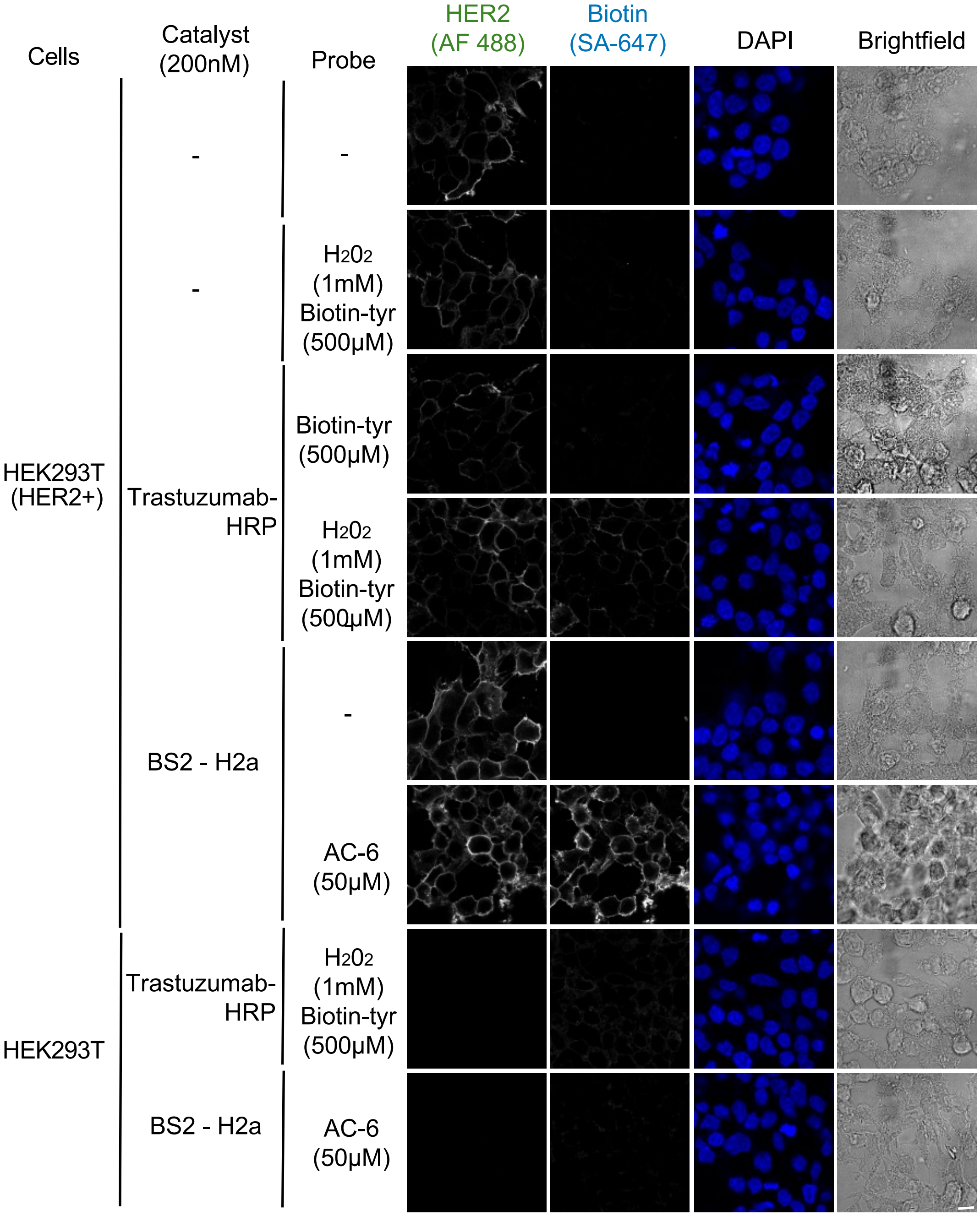

Cells
Catalyst (200nM)
Probe
HER2 (AF 488)
Biotin (SA-647)
DAPI
Brightfield
HEK293T (HER2+)
-
-
-
$H_2O_2$ (1mM) Biotin-tyr (500µM)
Trastuzumab-HRP
Biotin-tyr (500µM)
$H_2O_2$ (1mM) Biotin-tyr (500µM)
-
BS2 - H2a
-
AC-6 (50µM)
HEK293T
Trastuzumab-HRP
$H_2O_2$ (1mM) Biotin-tyr (500µM)
BS2 - H2a
AC-6 (50µM)

**c**

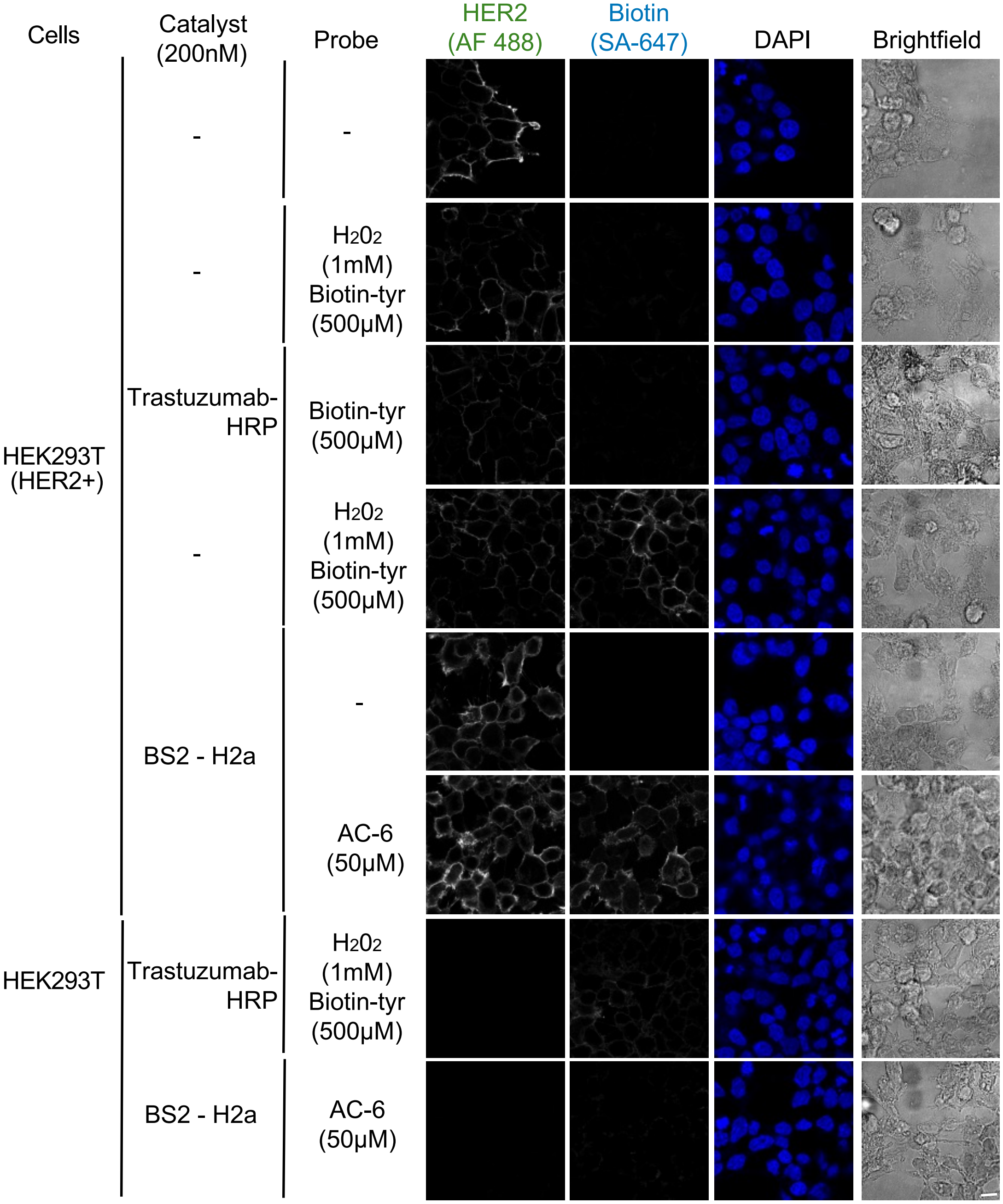


Cells
Catalyst (200nM)
Probe
HER2 (AF 488)
Biotin (SA-647)
DAPI
Brightfield
HEK293T (HER2+)
-
-
-
$H_20_2$ (1mM) Biotin-tyr (500µM)
Trastuzumab-HRP
Biotin-tyr (500µM)
-
$H_20_2$ (1mM) Biotin-tyr (500µM)
BS2 - H2a
-
AC-6 (50µM)
HEK293T
Trastuzumab-HRP
$H_20_2$ (1mM) Biotin-tyr (500µM)
BS2 - H2a
AC-6 (50µM)

**d**

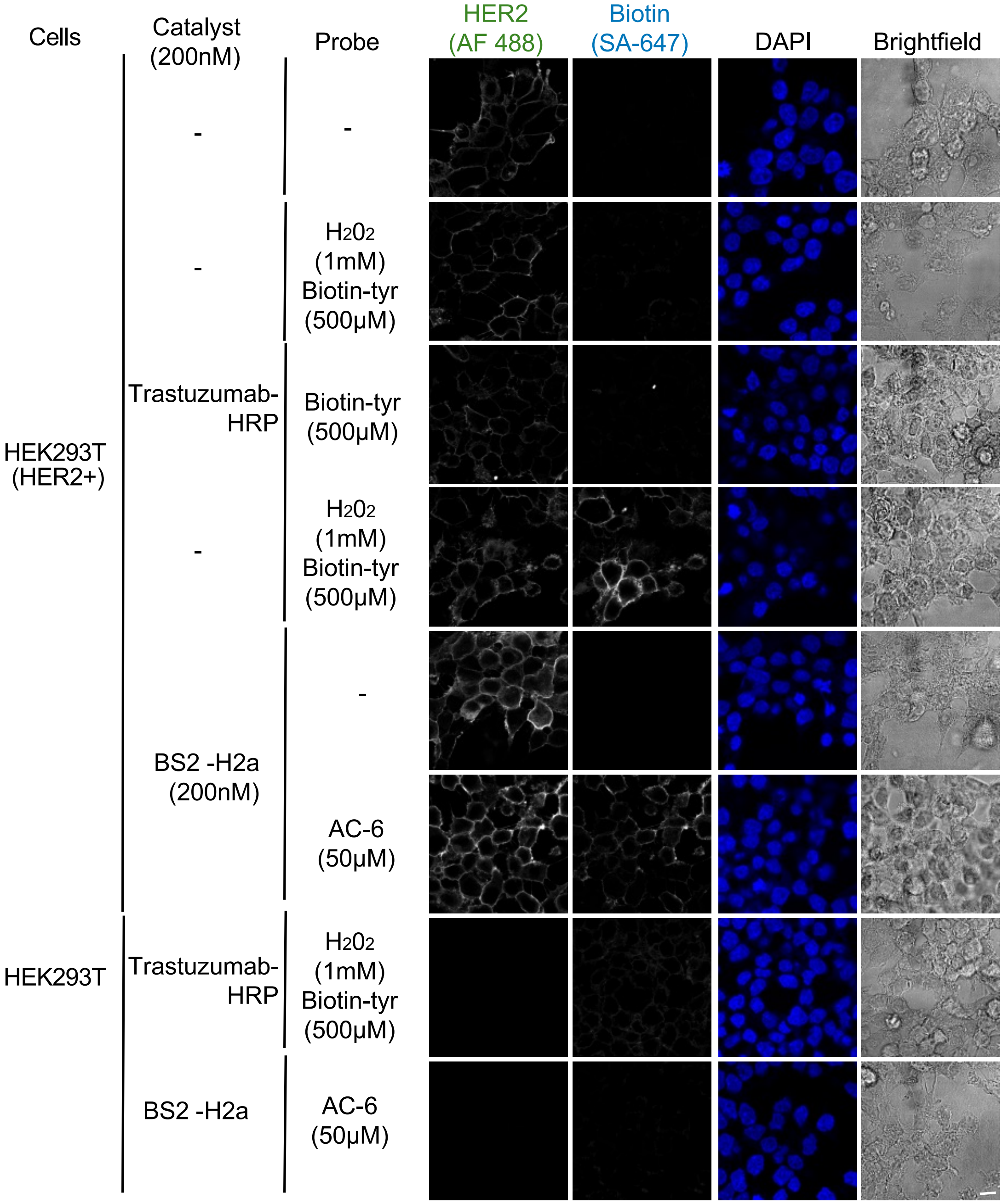



**Supplementary Fig. 31. Immunofluorescence imaging comparing cell-surface labeling using BAP-ID and Trastuzumab-HRP**

HEK293T cells stably expressing HER2 are incubated with either 200 nm of BS2-H2a or Trastuzumab-HRP for 2 min, followed by 50 μM AC-6 or 500 μM biotin-tyramide/1 mM $H_2O_2$, respectively. HER2 expression was visualized with anti-HER2 antibody (Alexa 488); biotinylation with Streptavidin-AF647. DAPI served as nuclear counterstain. Scale bar = 10 μm. **a-d** = different fields of view (FOV)

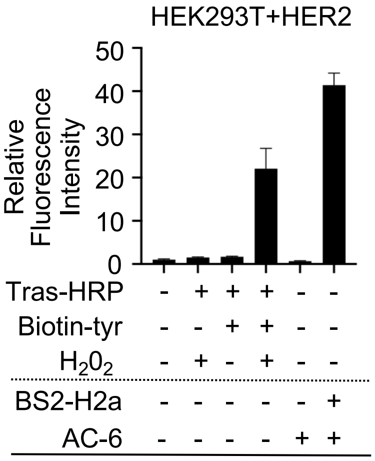


**Supplementary Fig. 32. Quantification of immunofluorescence images showing cell-surface labeling with BAP-ID and Trastuzumab HRP.** Quantified fluorescence intensities of images shown in Fig S31. n = 4 unique fields of view. Error bars show standard deviation. Abbreviations: Tras-HRP, Trastuzumab-HRP; Biotin-tyr, Biotin tyramide ;

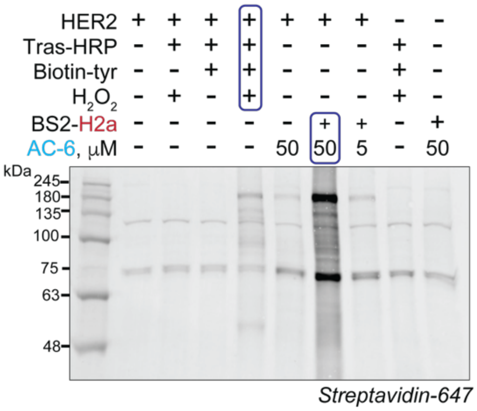



**Supplementary Fig. 33. Western blot comparison of BAP and Trastuzumab-HRP labeling.**

HEK293T cells stably expressing HER2 are incubated with either 200nM BS2-H2a or Trastuzumab-HRP for 2 min, followed by 50 μM AC-6 or 500 μM biotin-tyramide/1 mM $H_2O_2$, respectively. Biotinylation is visualized by Streptavidin-647 staining.

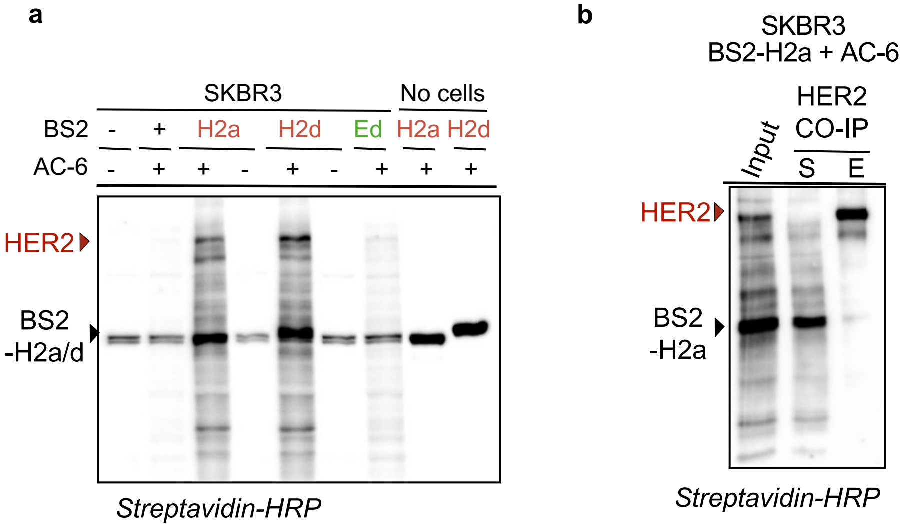


**Supplementary Fig. 34. Assessment of AC-6 labeling with BS2-HER2 binder fusion in SKBR3 cells.**

**a**, Streptavidin-Western blot showing BAP-labeling with 200 nM BS2-binders and 50 μM AC-6 in SKBR3 cells. *In vitro* AC-6 labeled BS2-H2a and BS2-H2d were added to the right lanes for size reference.

**b,** Streptavidin-Western blot of HER2 Immunoprecipitated BAP-labelled SKBR3 lysates. SKBR3 cells were labeled with 200 nM BS2-H2a and 50 μM AC-6, followed by HER2 pull-down from the labeled lysates. Lane ‘S’ shows supernatant, and lane ‘E’ shows eluate of HER2 IP.

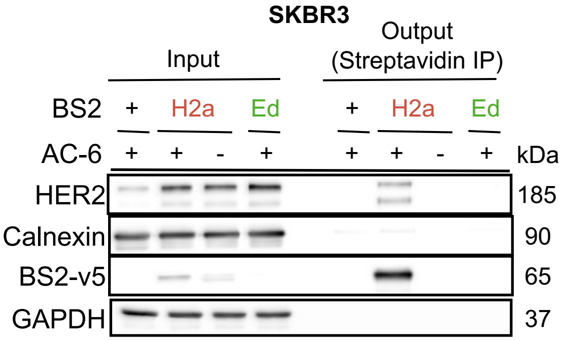


**Supplementary Fig. 35. Streptavidin immunoprecipitation of BAP-labeled SKBR3 cell lysates**

Western-blot showing streptavidin immunoprecipitation of BAP labelled (200 nM BS2-HER2-binder and 50 µM AC-6) SKBR3 cell lysates. Abbreviations: H2a= HER2-affibody; H2d= HER2-DARPin; Ed= EGFR-DARPin;

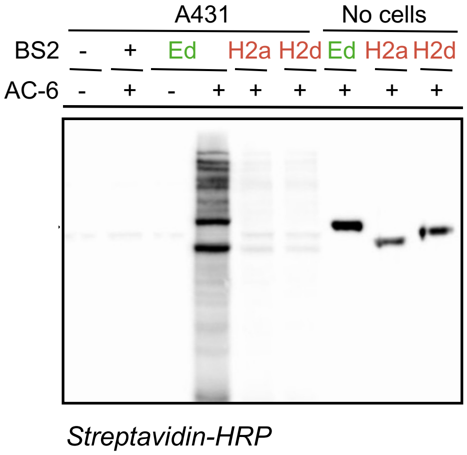


**Supplementary Fig. 36. Streptavidin blot analysis of BAP labeling in A431 cells**

Streptavidin-Western blot showing BAP-labeling with 200 nM BS2-EGFR-binder and 50 µM AC-6 in A431 cells. *In vitro* AC-6 labeled BS2-H2a and BS2-H2d were added to the right lanes for size reference.

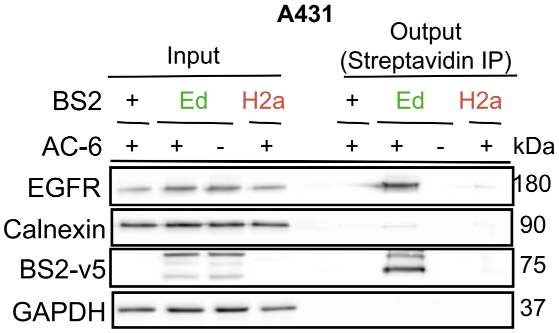


**Supplementary Fig. 37. Streptavidin immunoprecipitation of BAP-labeled A431 cell lysates**

Western-blot showing streptavidin immunoprecipitation of BAP-labelled (200 nM BS2-HER2-binder and 50 µM AC-6) A431 cell lysates. Abbreviations: H2a= HER2-Affibody; H2d= HER2-DARPin; Ed= EGFR-DARPin;

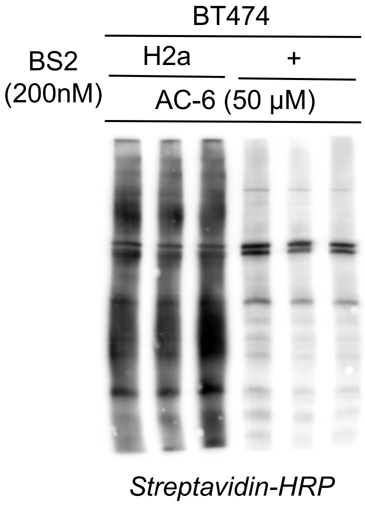


**Supplementary Fig. 38. Streptavidin blot of AC-6 labelled BT474 cell lysates used for proteomics analyses.**

Cells were labelled with AC-6 after incubation with BS2 or BS2-H2a. After lysis, proteins were extracted and streptavidin blot was run on a fraction of the sample after reduction and alkylation.

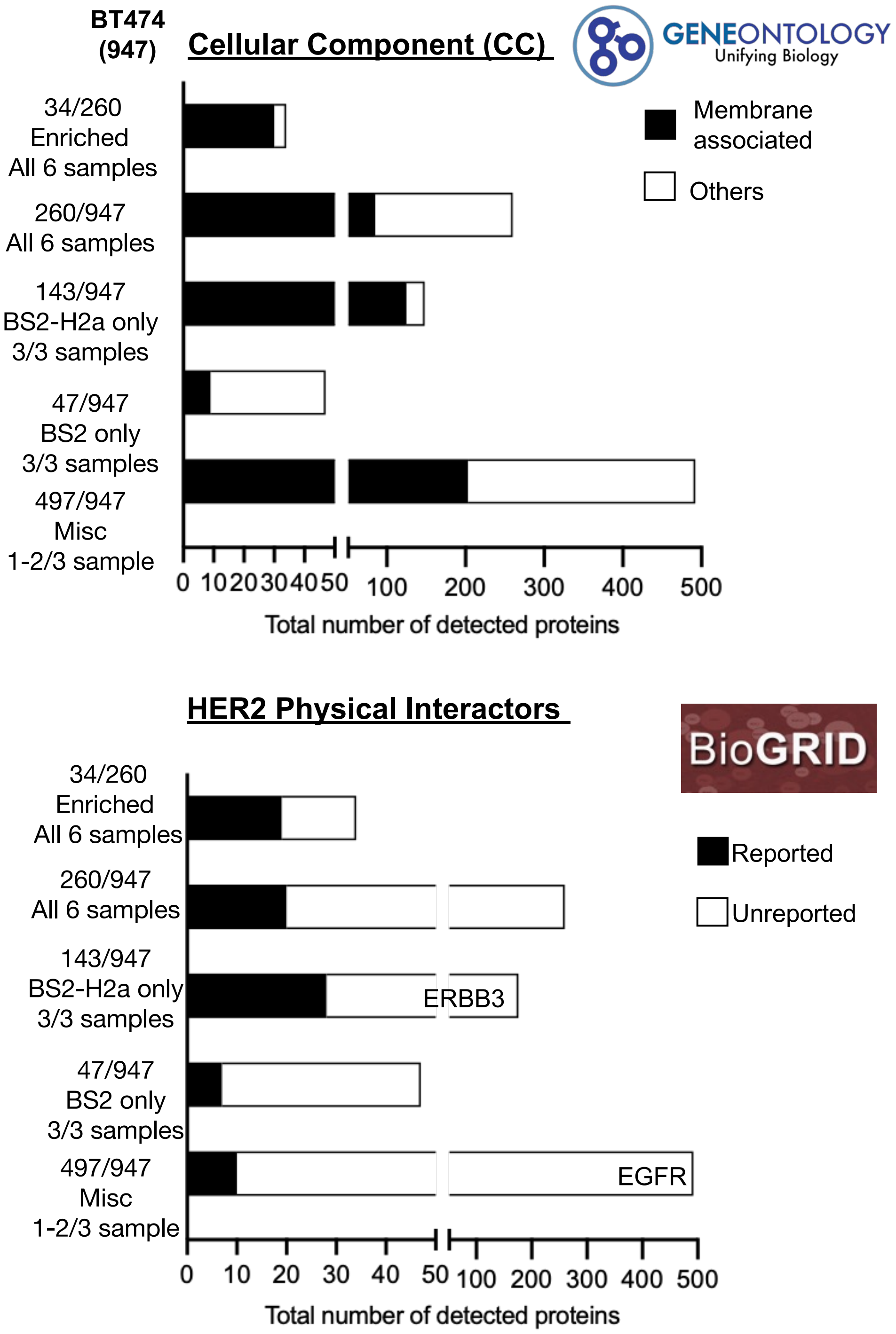



**Supplementary Fig. 39. Categorization of proteins enriched in BT474 BAP-ID datasets across all samples**.

Chart showing initial dataset, 947 proteins were detected and stratified into 4 categories based on detection frequency across samples. Proteins in each category were cross-referenced against BioGRID to assess reported HER2 physical interactions and subjected to Gene Ontology (GO) analysis to evaluate cellular localization. Highlighted proteins (ERBB3 and EGFR) are known HER2 interactors.

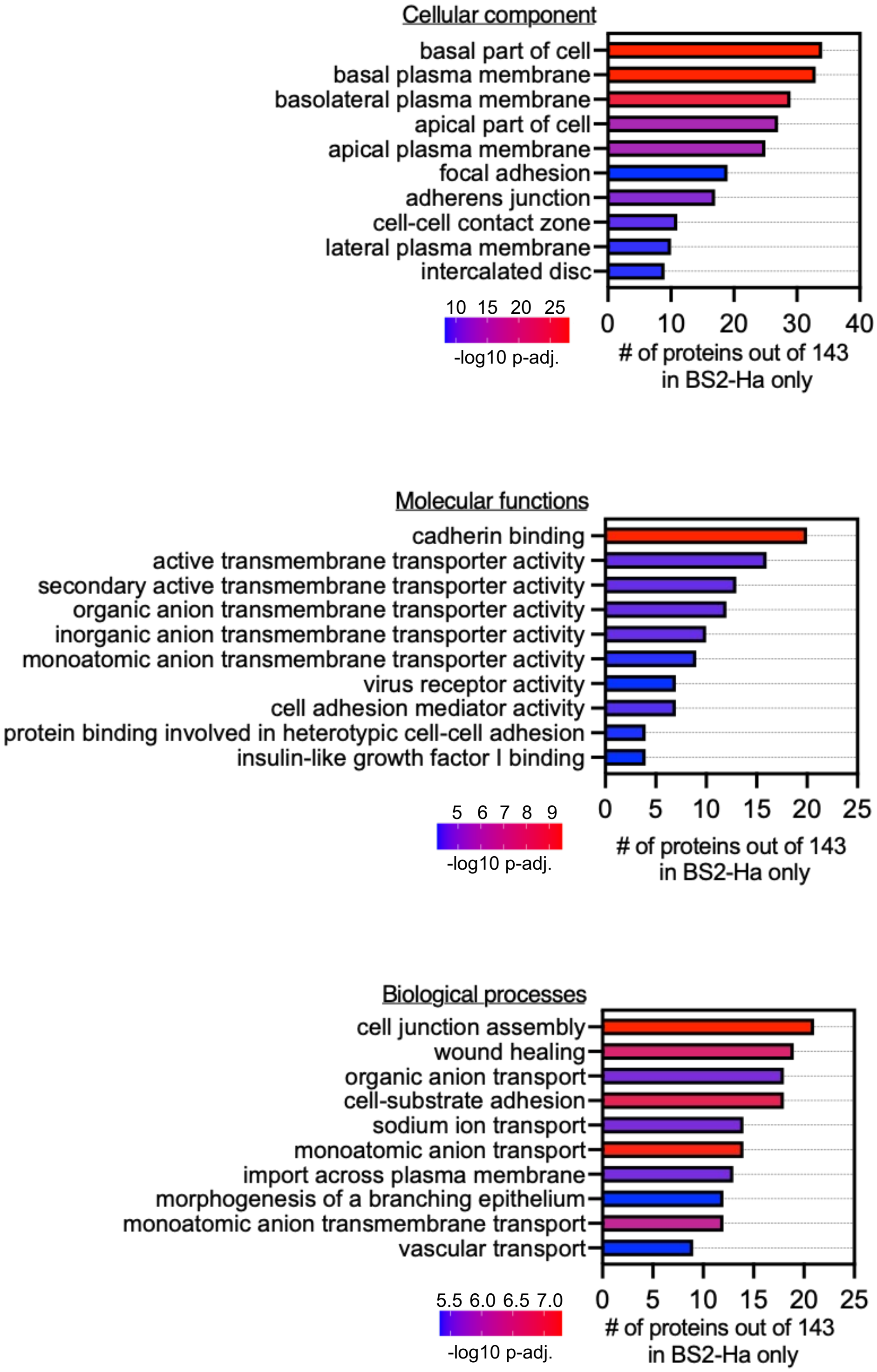


**Supplementary Fig. 40. Gene ontology analysis of HER2-targeted BAP-ID proteins detected in BS2-H2a samples only**.Gene Ontology analyses of HER2 targeted BAP-ID enriched proteins in BT474 cells (only detected in all 3 BS2-H2a samples (143 proteins). Top 10 cellular components, molecular functions and biological processes with lowest $p$-value are shown.

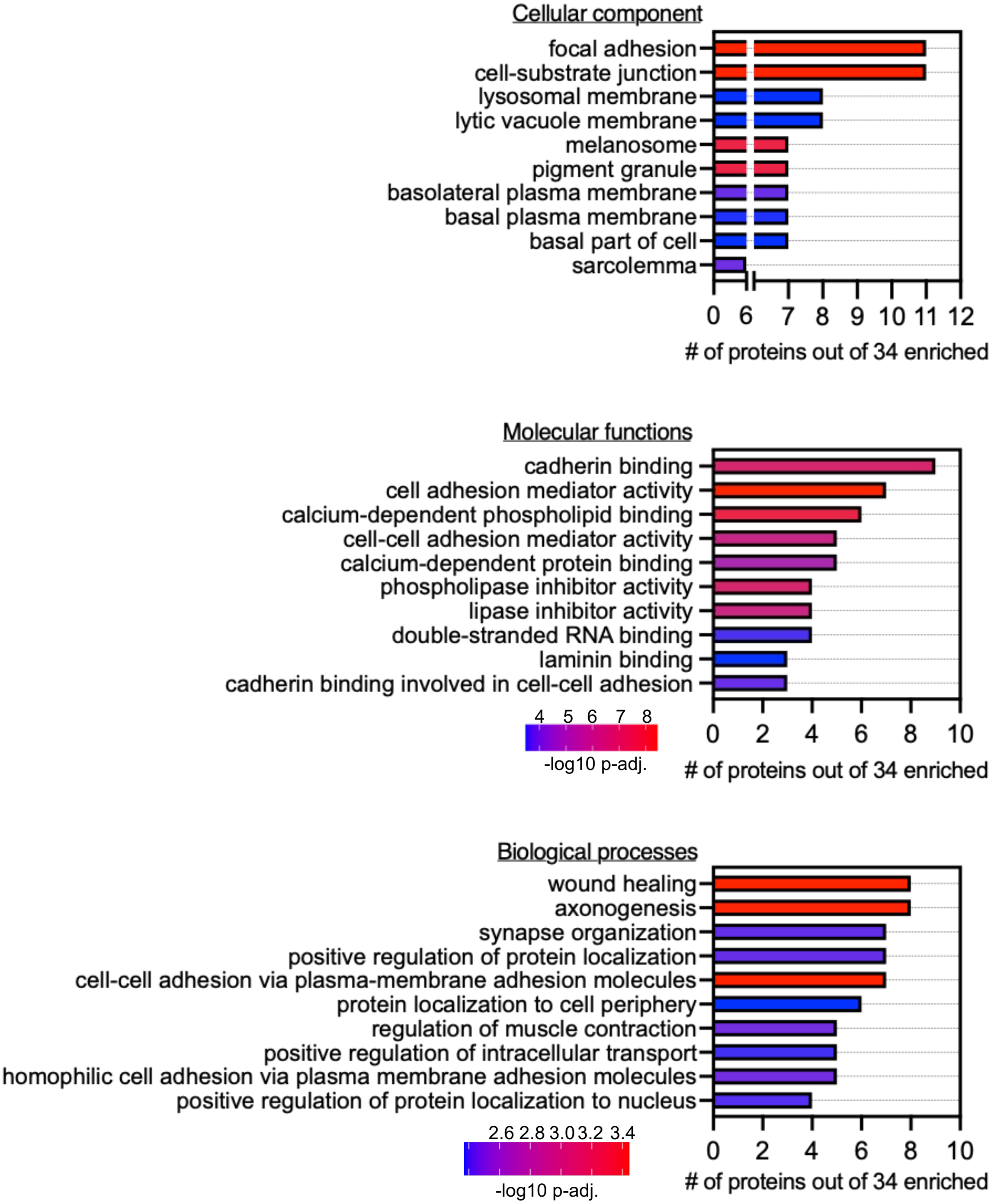



**Supplementary Fig. 41. Gene ontology analysis of enriched HER2-targeted BAP-ID proteins in BT474 cells**

Gene Ontology analyses of HER2 targeted BAP-ID enriched proteins in BT474 cells (34 enriched proteins). Top 10 cellular components, molecular functions and biological processes with lowest *p*-value are shown.

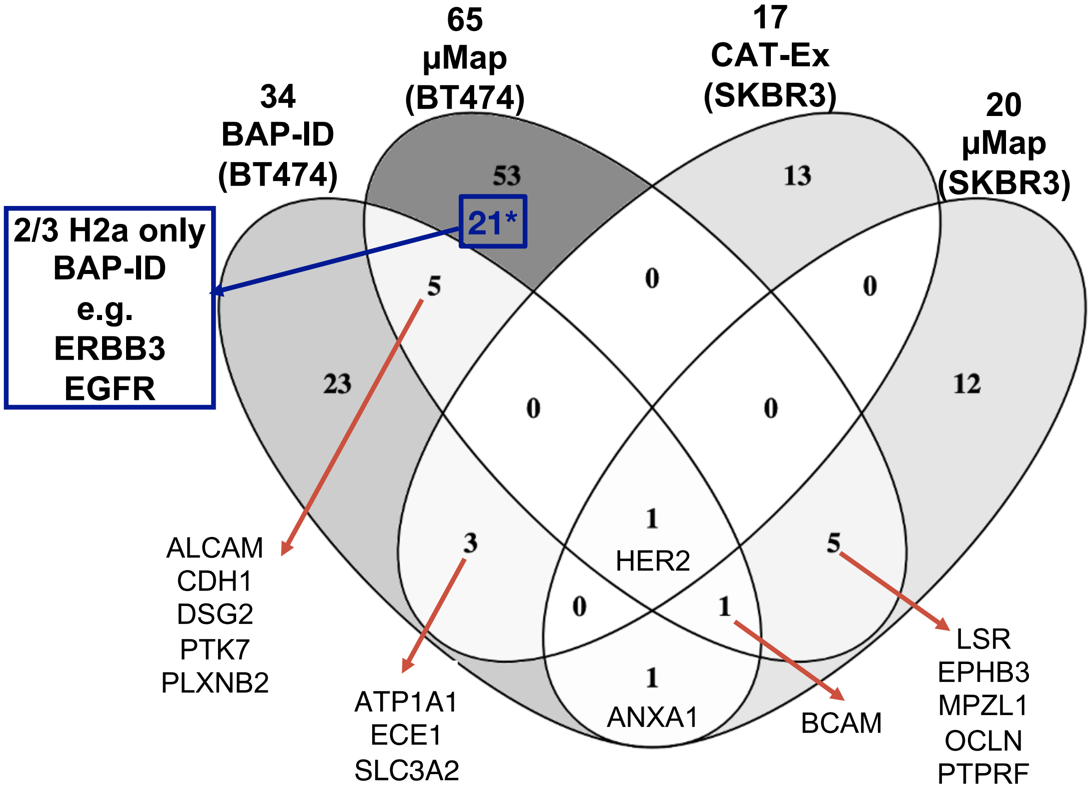


**Supplementary Fig. 42. Overlap of HER2 neighborhood proteins identified by different proximity labeling technologies**

Venn diagram showing overlap of HER2 neighborhood proteins obtained by different proximity labeling technologies**.** * denotes the overlap between proteins detected only in BS2-H2a/AC-6 treated samples and exclusive BT474 µMap datasets.

<u>**HER2 Lit comparison**</u>

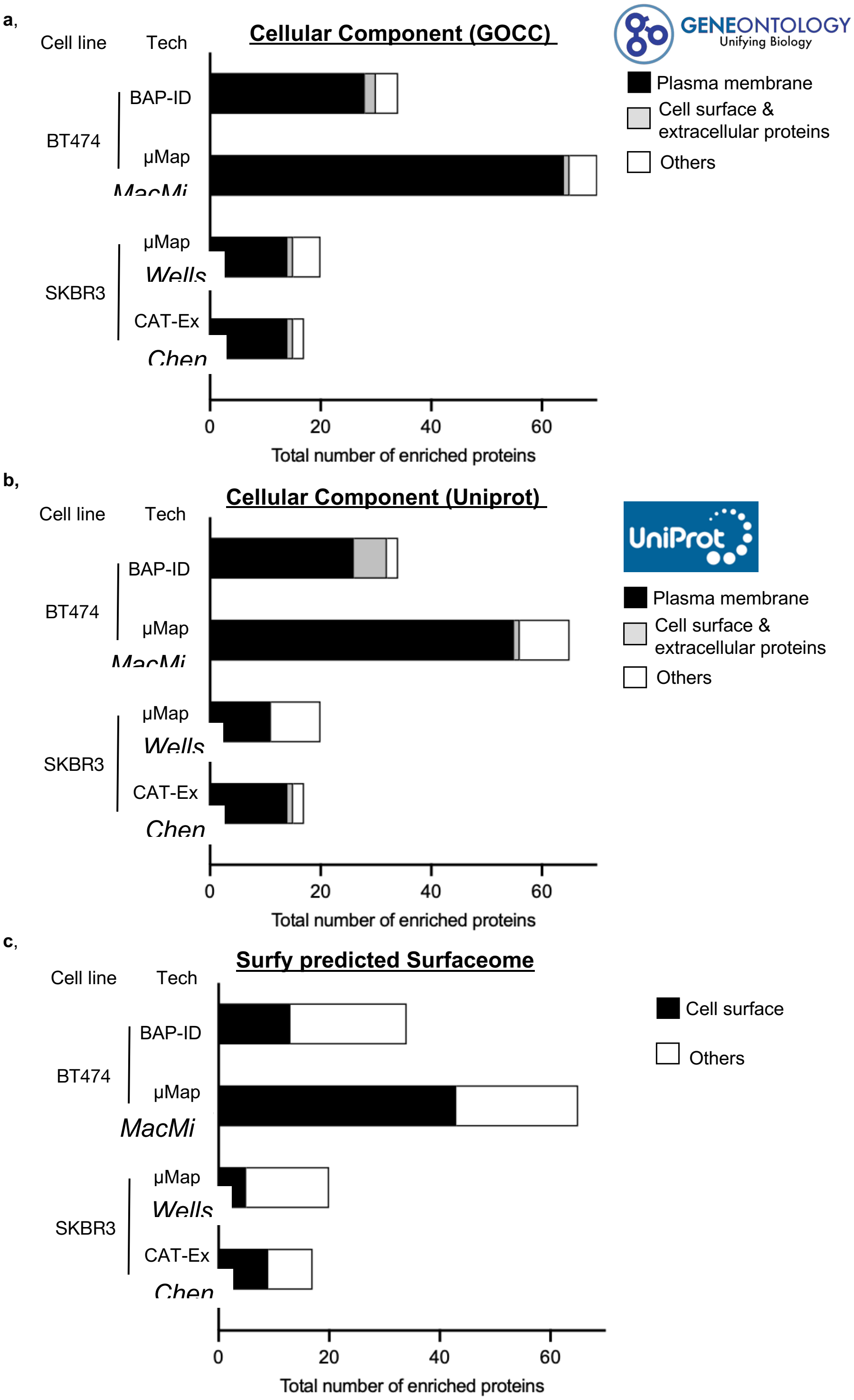



**Supplementary Fig. 43. Characterization of HER2 neighbors identified by different proximity labeling technologies.** Cellular Localization characterization based on a, Gene Ontology Cellular Component (GOCC) analysis, b, UniProt c, Surfy. Others refers to intracellular proteins including cytosolic and mitochondrial proteins.

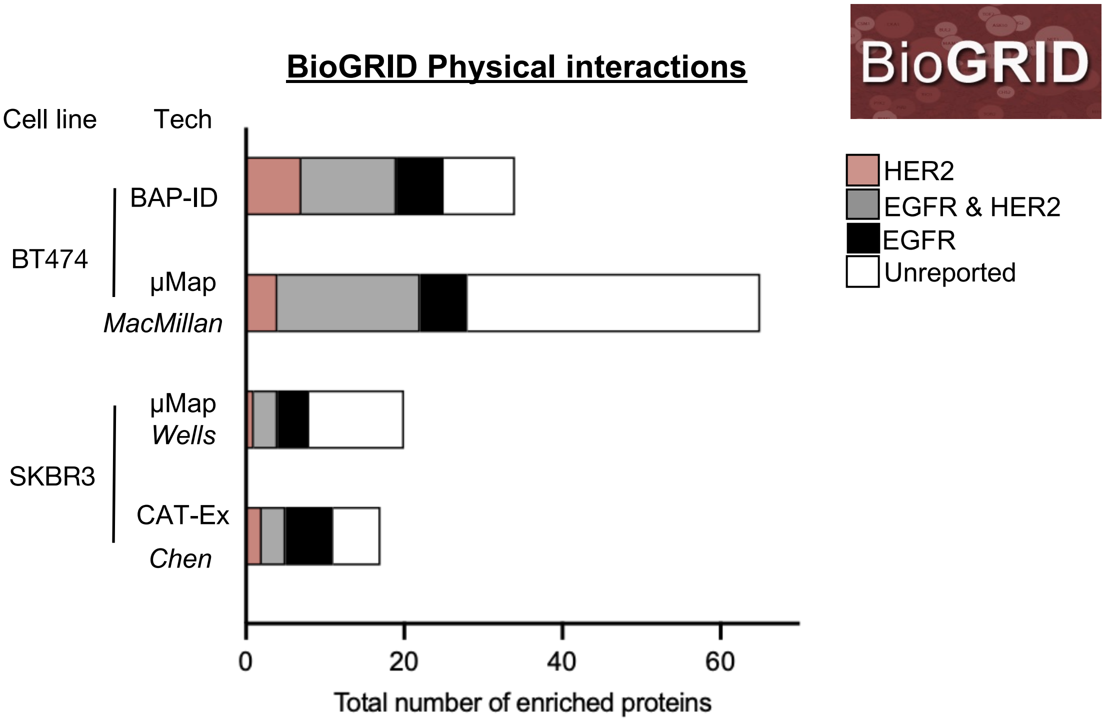



**Supplementary Fig. 44. Characterization of HER2 interactors by BioGRID identified by different proximity labeling technologies.**

Overlap of proximity labeling datasets with BioGRID reported HER2 physical interactions.

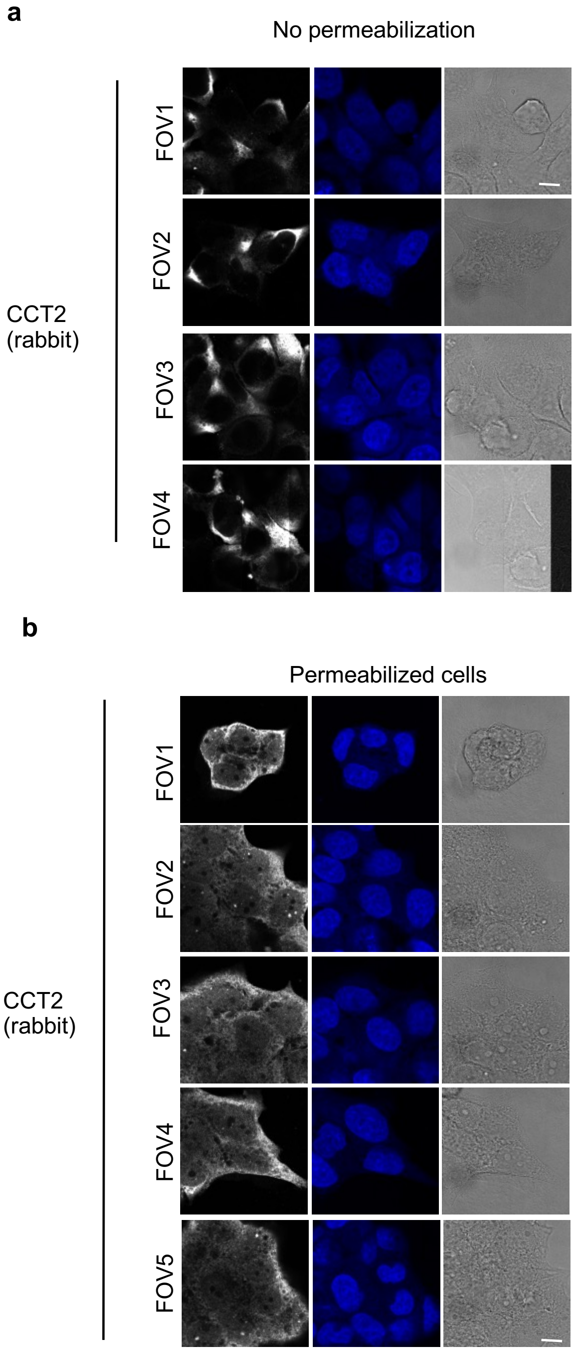


**Supplementary Fig. 45. Immunofluorescence imaging of CCT2 in BT474 cells.**

**a**, Cells were fixed and imaged for CCT2 antibody without permeabilization.

**b,** Cells were fixed, permeabilized and then imaged for CCT2.

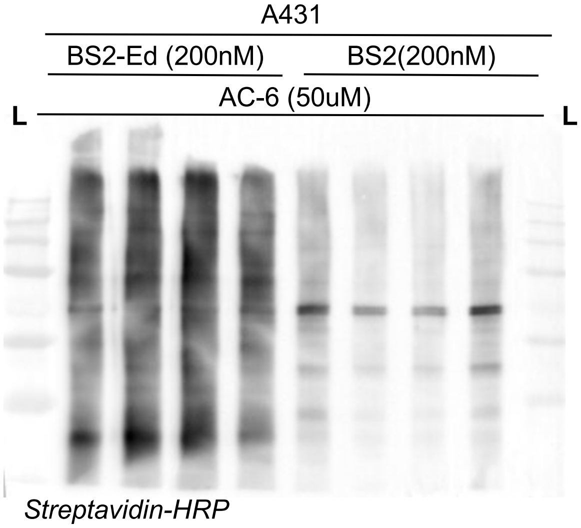


**Supplementary Fig. 46. Streptavidin blot of AC-6 labelled A431 cell lysates used for proteomics analyses**.

Cells were labelled with AC-6 after incubation with BS2 or BS2-Ed. After lysis, proteins were extracted and streptavidin blot was run on a fraction of the sample after reduction and alkylation.

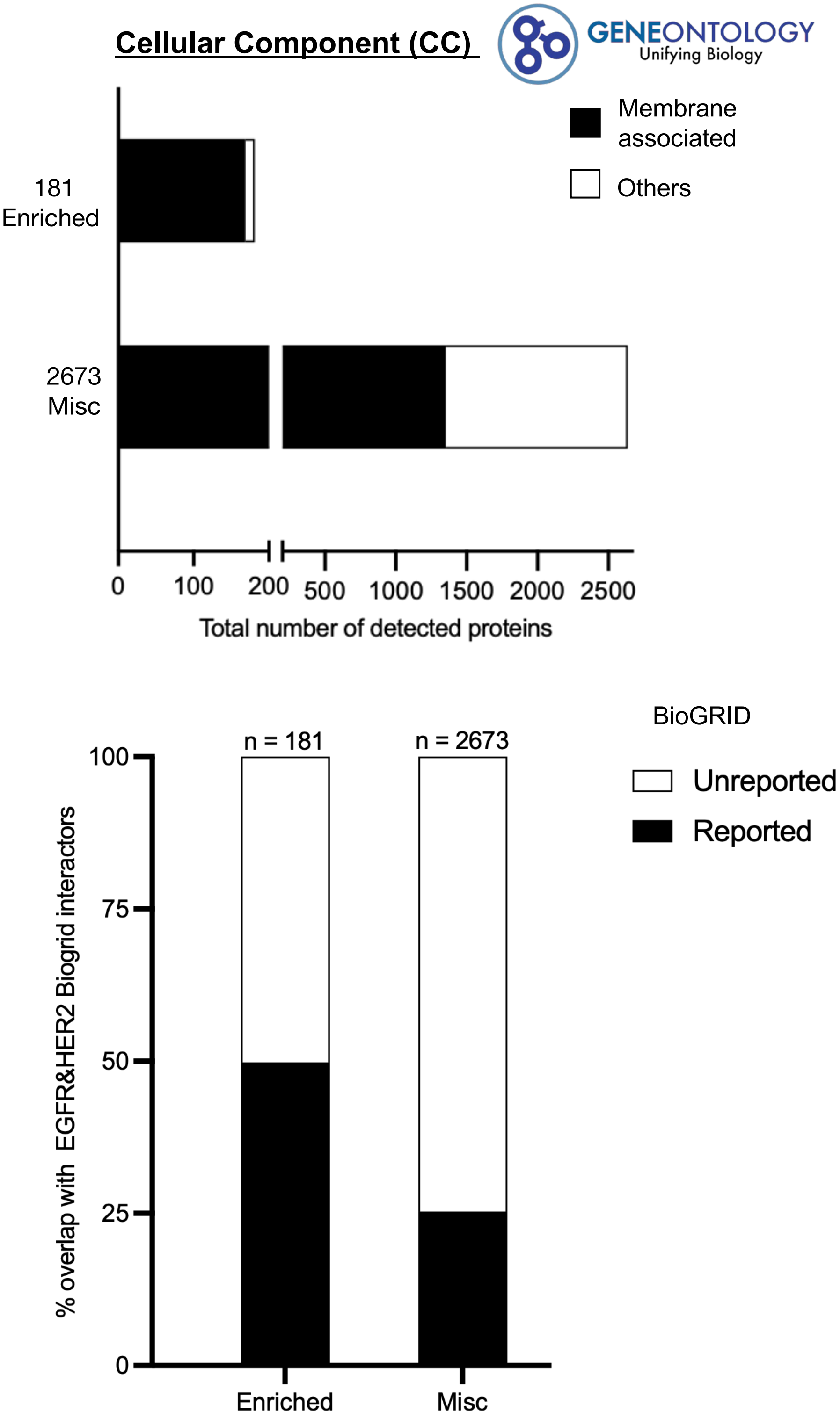



**Supplementary Fig. 47. Functional categorization of proteins enriched in A431 BAP-ID datasets**

Proteins in each category were cross-referenced against BioGRID to assess reported HER2 and EGFR physical interactions and subjected to Gene Ontology (GO) analysis to evaluate cellular localization.

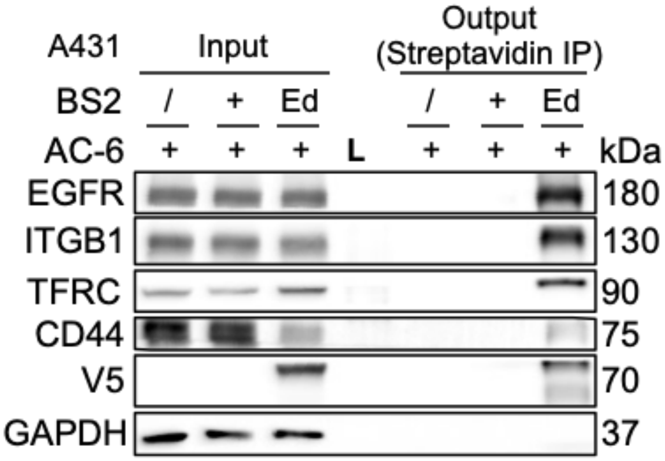


**Supplementary Fig. 48. Streptavidin pulldown of ITGB1 and TFRC in A431 cells**

Western-blot showing streptavidin immunoprecipitation of BAP-labelled (200 nM BS2-EGFR-DARPin and 50 µM AC-6) A431 cell lysates. Abbreviations: Ed= EGFR-DARPin;

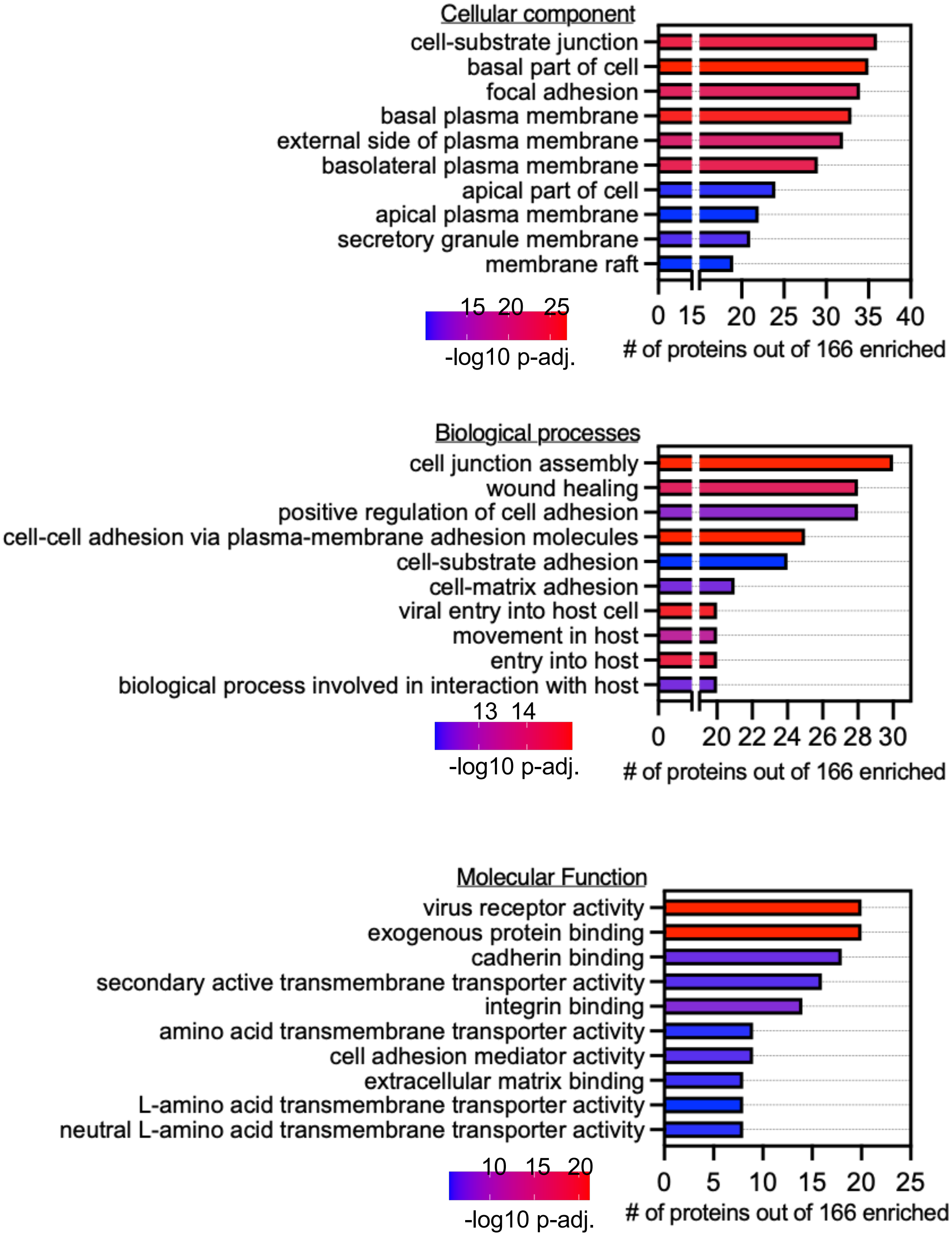


**Supplementary Fig. 49. Gene Ontology analyses of EGFR targeted BAP-ID enriched proteins in A431 cells.** Top 10 cellular components, molecular functions and biological processes with lowest *p*-value are shown.

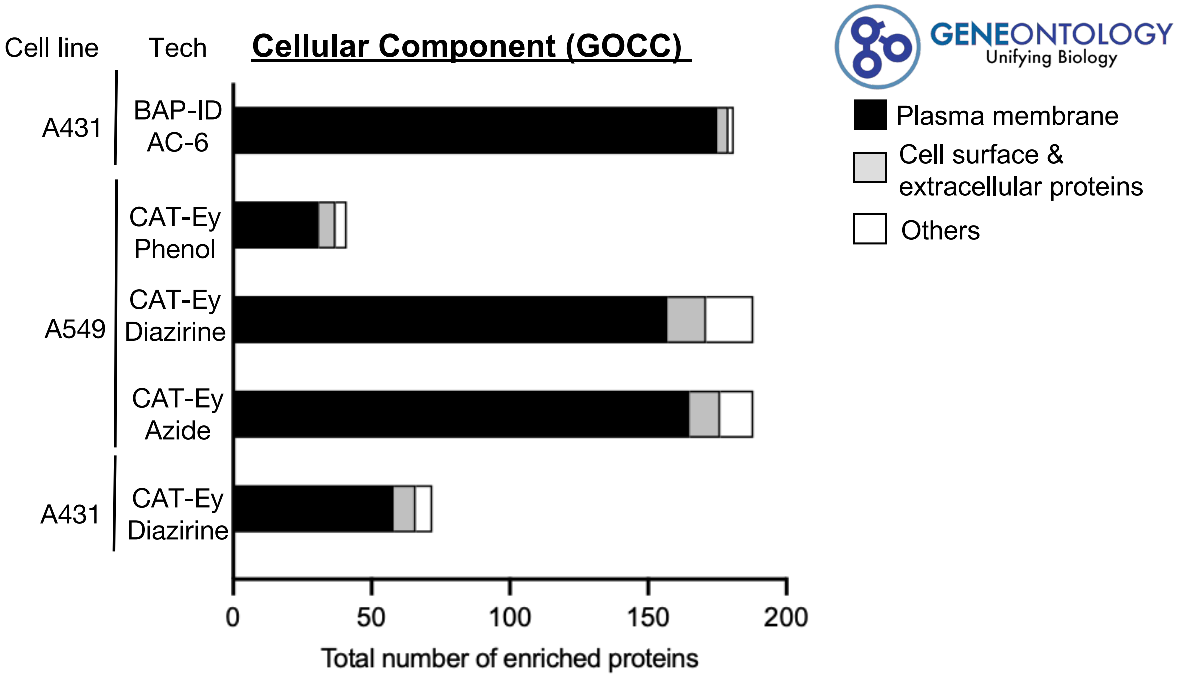


**Supplementary Fig. 50. Characterization of EGFR neighbors identified by different proximity labeling technologies**.

Cellular Localization characterization based on Gene Ontology Cellular Component (GOCC) analysis. Others refers to intracellular proteins including cytosolic and mitochondrial proteins.

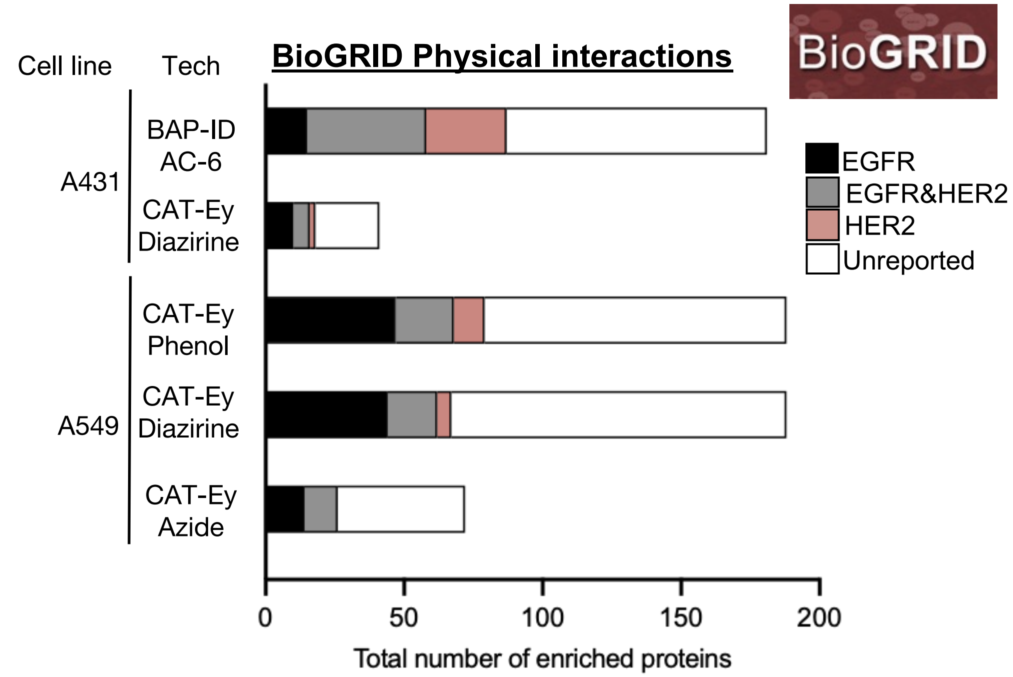


**Supplementary Fig. 51. Characterization of EGFR & HER2 interactors identified by different proximity labeling technologies.**

Overlap of proximity labeling datasets with BioGRID reported physical interactions.

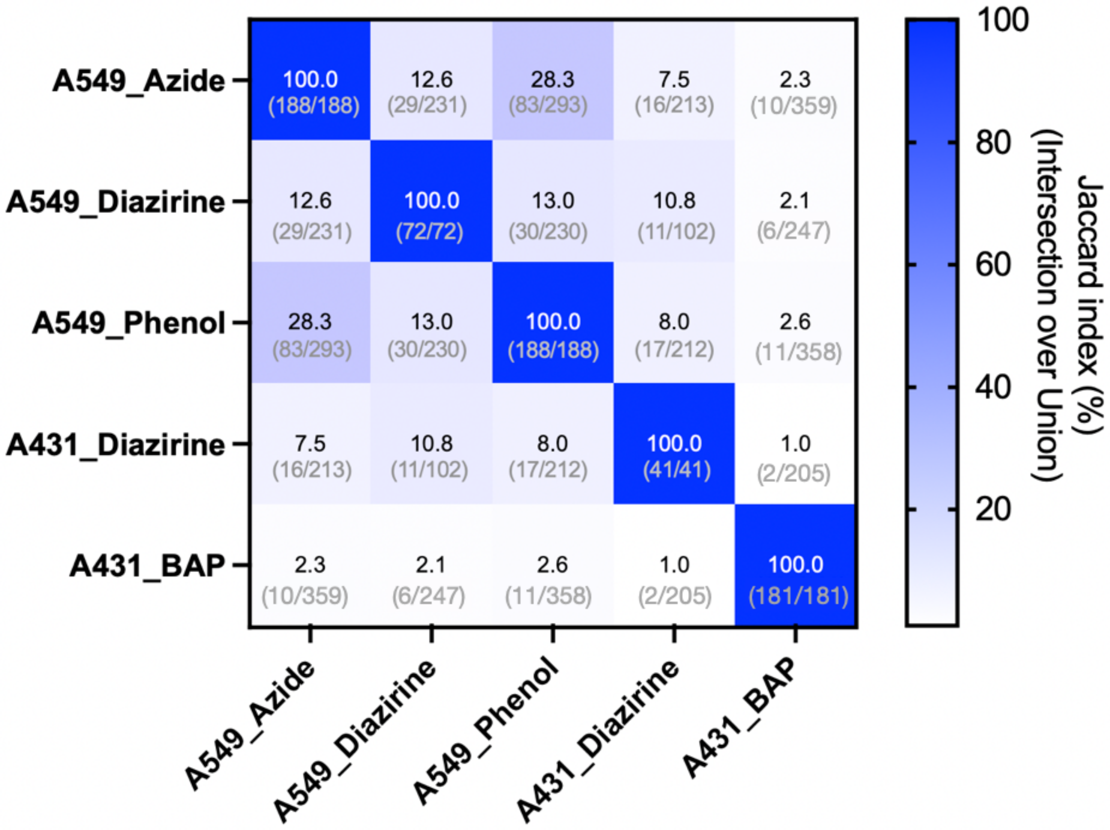


**Supplementary Fig. 52. Overlap of EGFR neighborhood proteins identified by different proximity labeling technologies**

Jaccard plot showing overlap of EGFR neighborhood proteins obtained by BAP-ID versus Multimap labeling technologies**.**

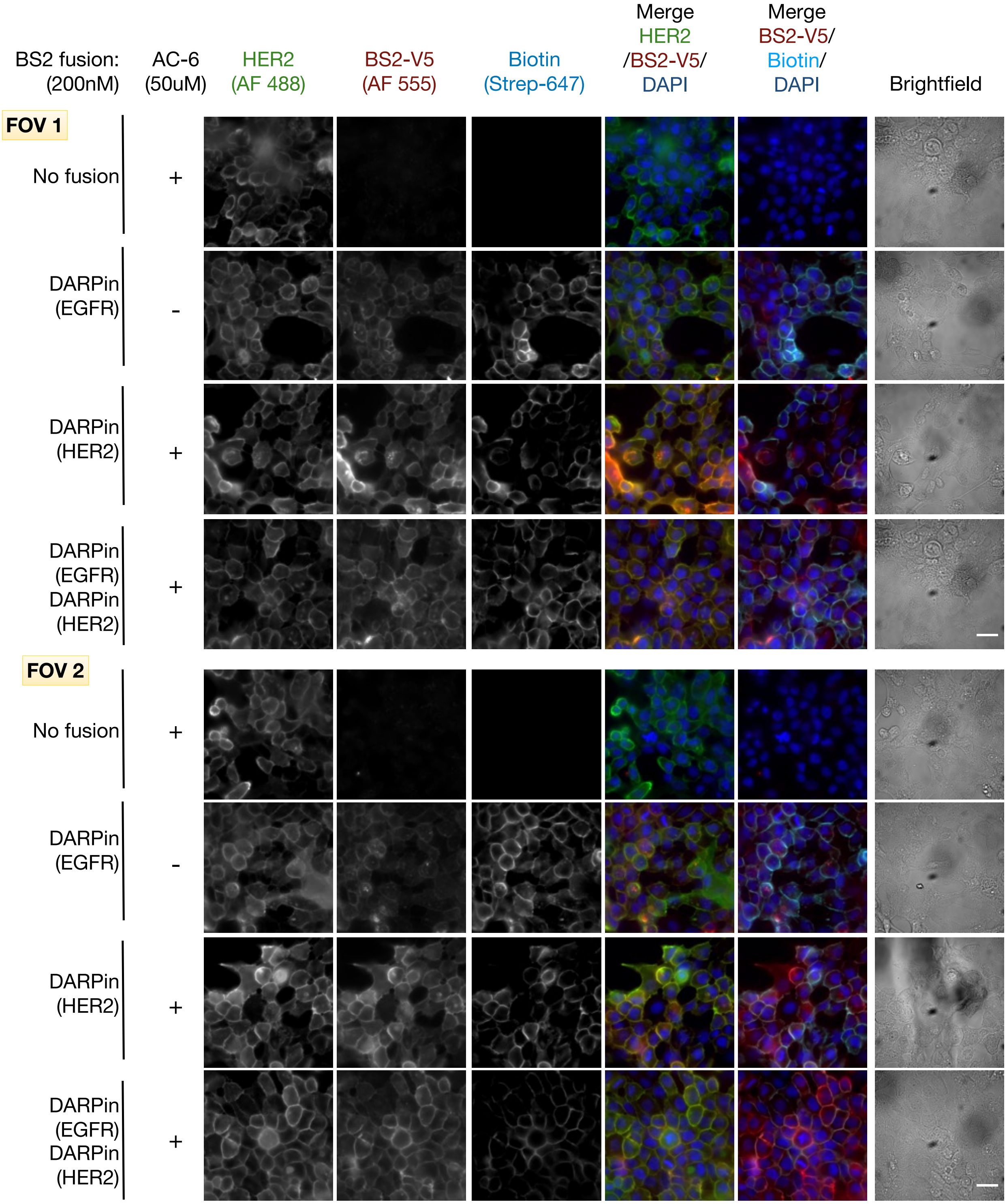


**Supplementary Fig. 53. Immunofluorescence imaging of HER2 directed BAP labeling in A431-HER2 cell line.** BS2 or BS2-fusion was incubated for 2min followed by 20 s treatment of AC-6 probe. Cells were then fixed, permeabilized and immunostained for biotin (AC-6), v5 (BS2) and HER2. Scale bar shows 10 μm.

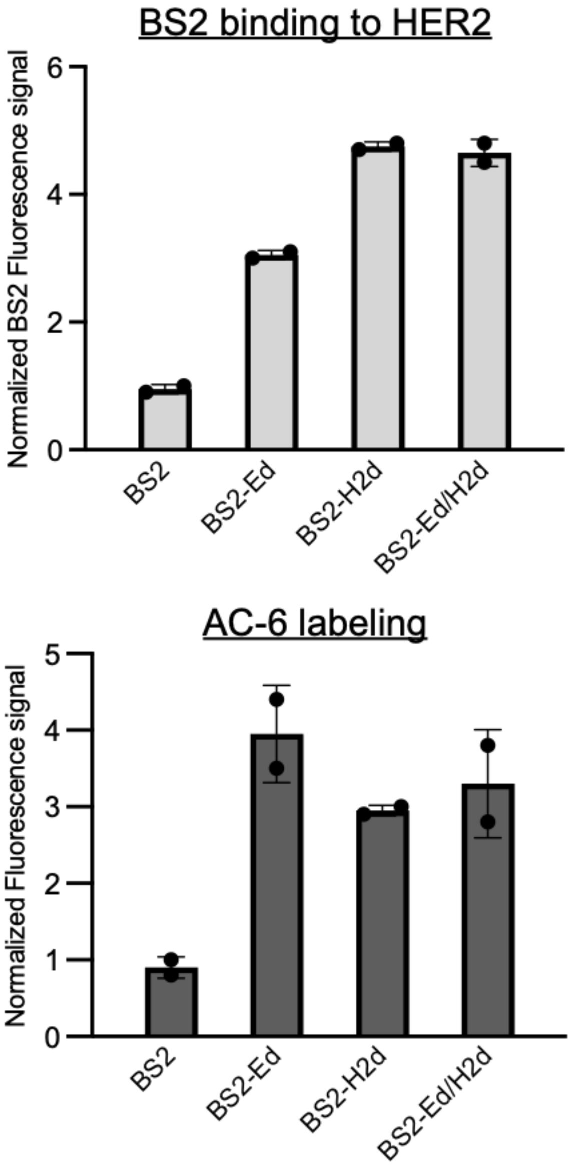


**Supplementary Fig. 54. Quantification of fluorescence intensities from images in Supplementary Fig. 53.** Normalized fluorescence intensity of BS2 (light gray) and AC-6 labeling (dark gray) was calculated using ImageJ. Error bars represent standard deviation. n = 2.

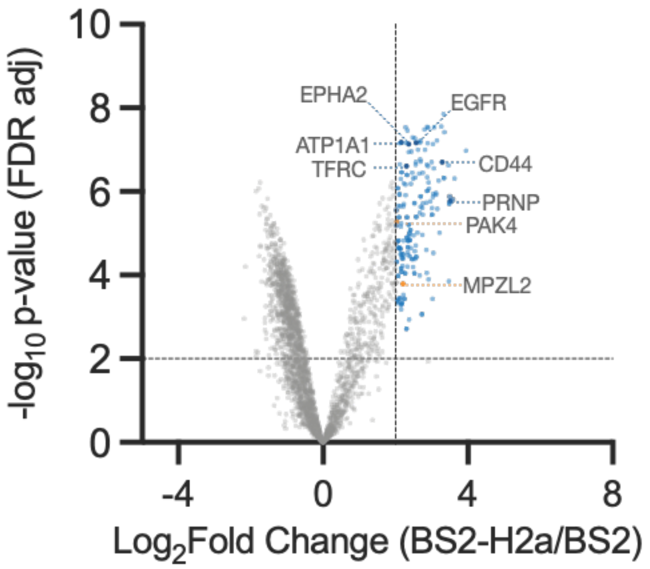


**Supplementary Fig. 55. Volcano plot of A431-HER2 highlighting 53 specific HER2-proximal proteins**

Volcano plot of A431-HER2 showing membrane (blue) versus others (orange) and highlighting known HER2 interactors EGFR, CD44,ATP1A1,EPHA2,TFRC, PRNP

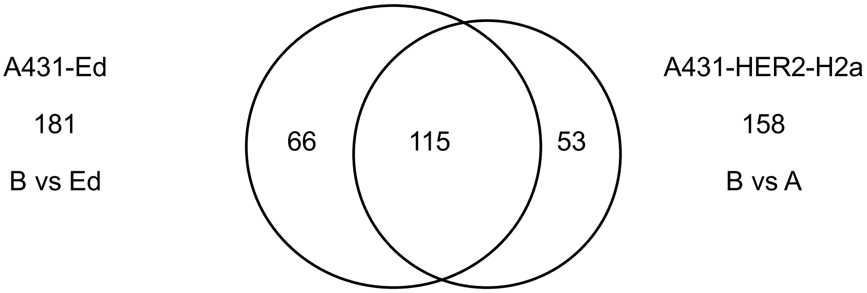


**Supplementary Fig. 56. Comparison of EGFR neighbors in A431 cells and HER2 neighbors in A431-HER2 cells identified by BAP-ID**

Overlap of EGFR neighborhood in A431 cell line and HER2 neighborhood in A431-HER2 cell line identified by BAP-ID. Abbreviations: B = BS2, Ed = BS2-EGFR-DARPin, A = BS2-HER2-Affibody.

**a**

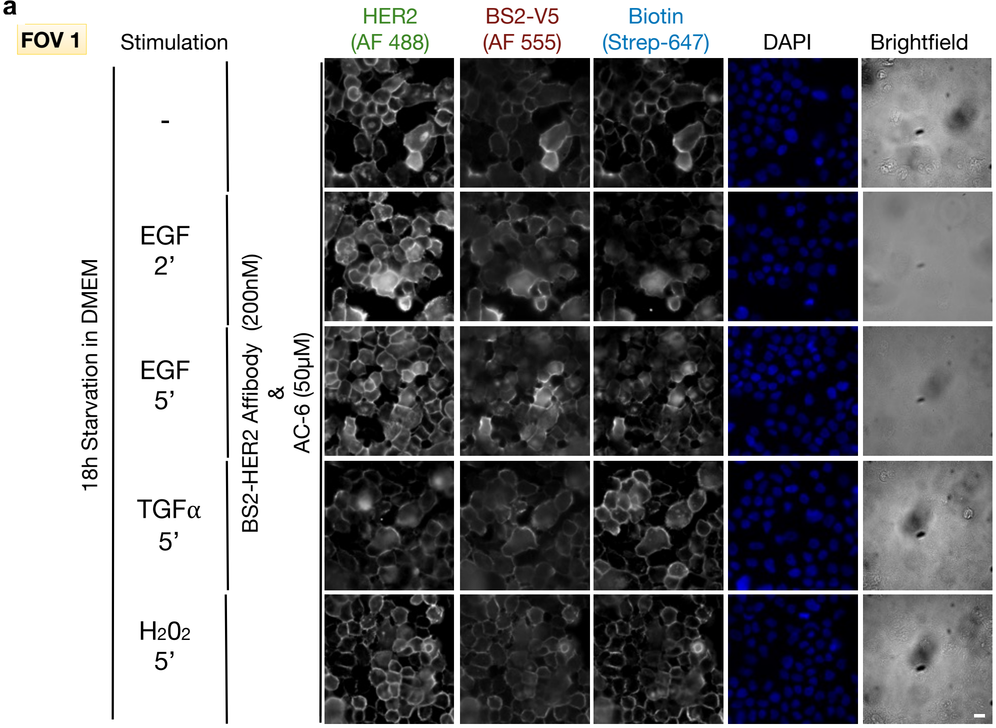

FOV 1
Stimulation
HER2 (AF 488)
BS2-V5 (AF 555)
Biotin (Strep-647)
DAPI
Brightfield
18h Starvation in DMEM
-
EGF 2’
EGF 5’
TGFα 5’
$H_2O_2$ 5’
BS2-HER2 Affibody (200nM) & AC-6 (50μM)


**b**

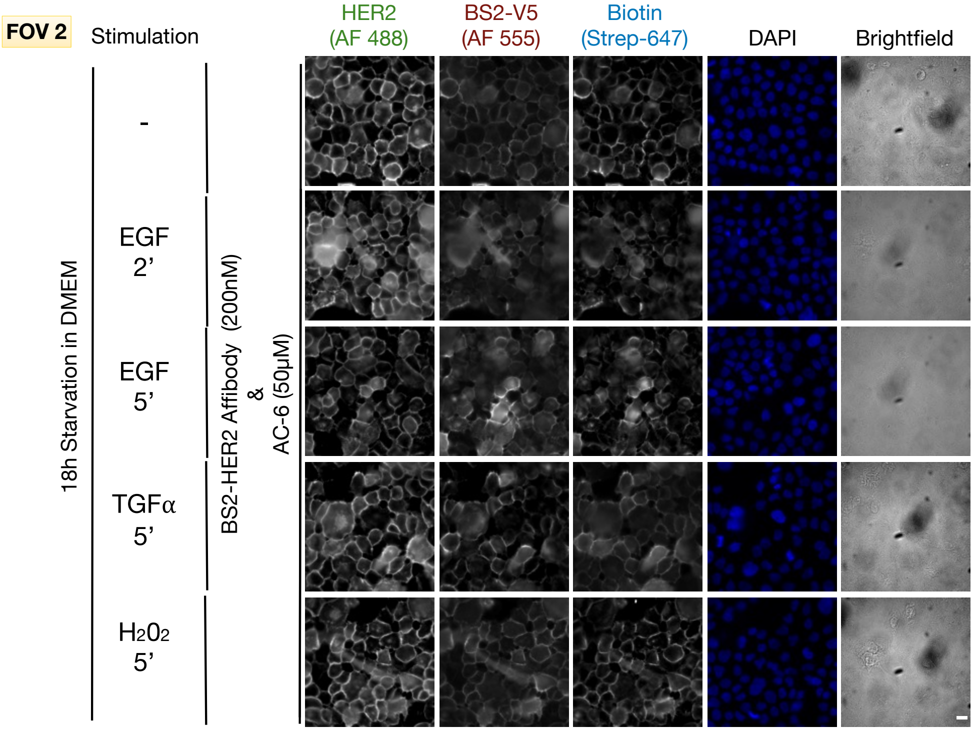

FOV 2
Stimulation
HER2 (AF 488)
BS2-V5 (AF 555)
Biotin (Strep-647)
DAPI
Brightfield
18h Starvation in DMEM
-
EGF 2’
EGF 5’
TGFα 5’
$H_2O_2$ 5’
BS2-HER2 Affibody (200nM) & AC-6 (50μM)

**c**

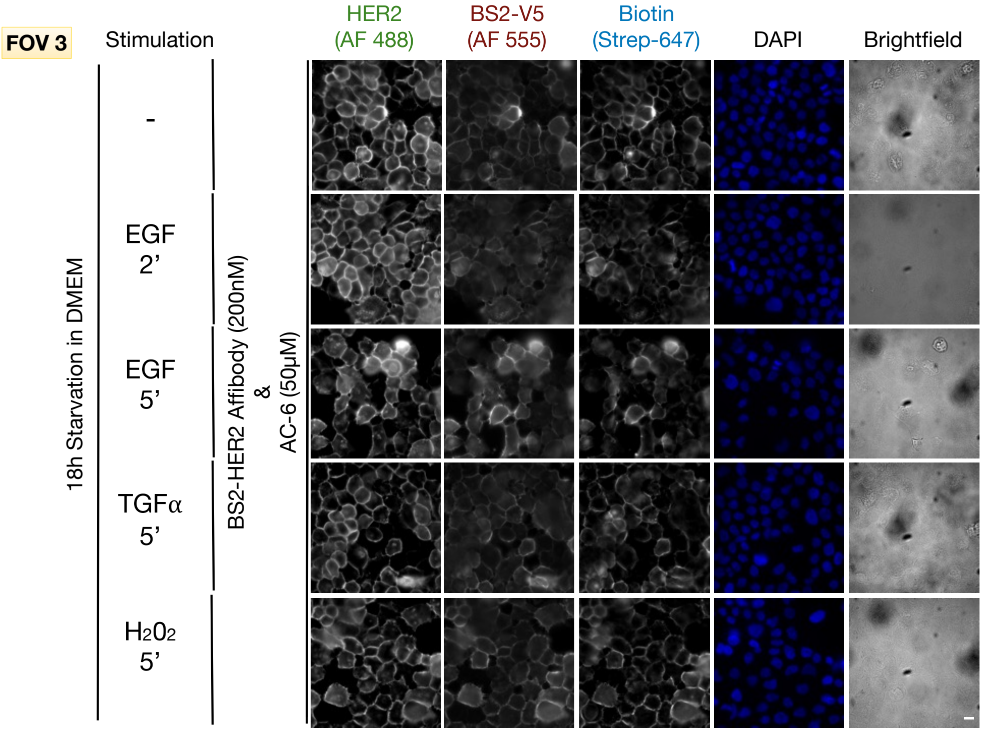


**d**

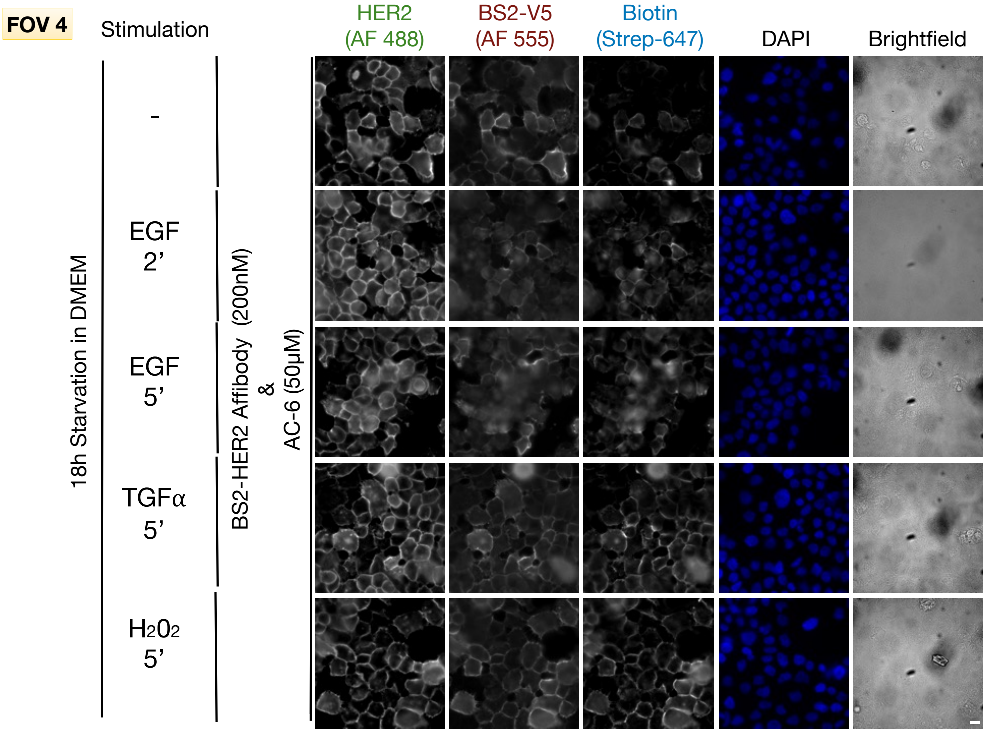


**Supplementary Fig. 57. Immunofluorescence imaging showing starved and stimulated A431-HER2 cells treated by BAP labeling.**

After 18h starvation in DMEM only, cells were treated with 100ng/µL of EGF/TGFα or 1mM H2O2 for either 2 or 5 min. 0BS2-fusion was incubated for 2min followed by 20 s treatment of AC-6 probe. Cells were then fixed, permeabilized and immunostained for biotin (AC-6), v5 (BS2) and HER2. Scale bar shows 10 µm.

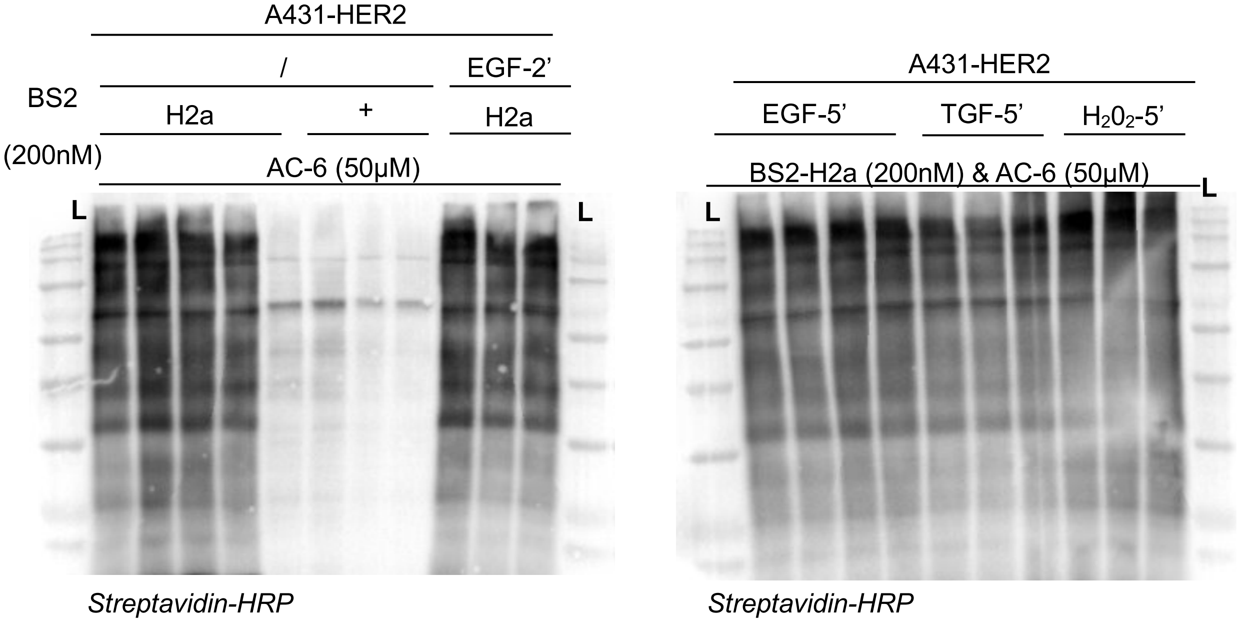



**Supplementary Fig. 58. Streptavidin blot of AC-6 labelled A431-HER2 cell lysates used for dynamic proteomics analyses**.

Cells were labelled with AC-6 after incubation with BS2 or BS2-H2a. After lysis, proteins were extracted and streptavidin blot was run on a fraction of the sample after reduction and alkylation.

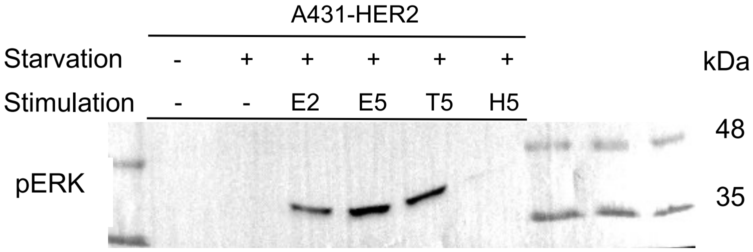


**Supplementary Fig. 59. pERK blot of starved and stimulated A431-HER2 cell lysates used for dynamic proteomics analyses.**

Cells were starved for 18h and stimulated with EGF for either 2 or 5min, TGFα or $H_2O_2$ for 5 min. After lysis, proteins were extracted and western blot was run.

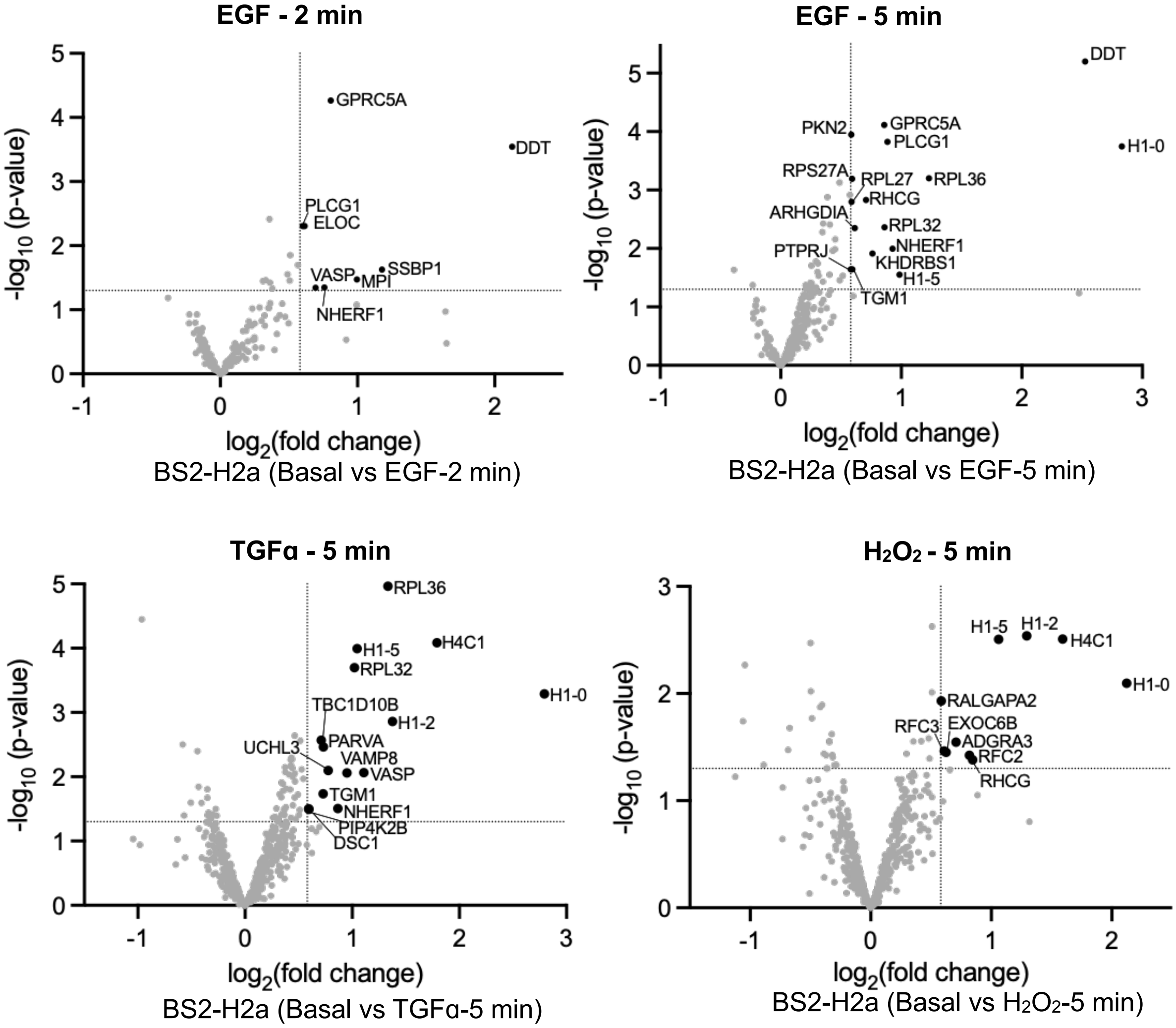


**Supplementary Fig. 60. Volcano plots showing dynamic HER2 neighbors in A431-HER2 cells**.

Significantly enriched proteins are highlighted based on thresholds of Fold change $\geq 1.5$, $p < 0.05$, against starved cells (basal condition) and $> 2$ unique peptides ($n = 3$). Datasets were additionally filtered against BS2-treated samples at basal state (Fold change $\geq 1.5$).

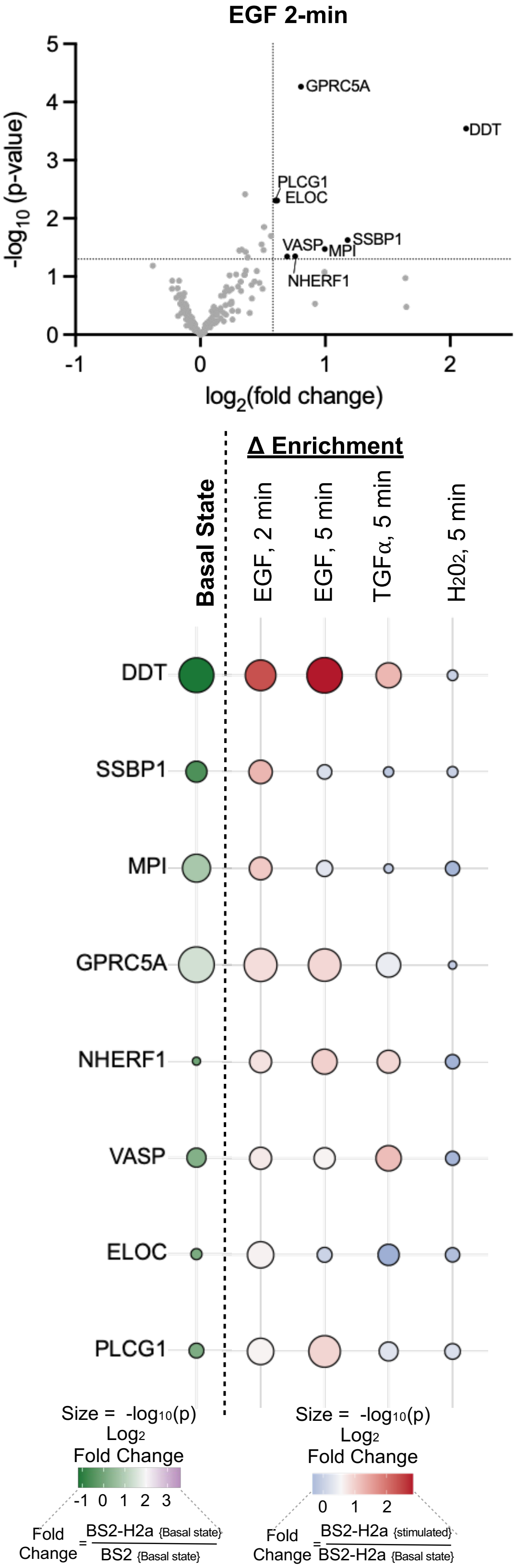


**Supplementary Fig. 61. Volcano plot and a bubble plot of dynamically labeled proteins in the EGF 2-min dataset across stimulation conditions**.

Basal state represents proteins detected on the unstimulated cell surface, comparing BS2-H2a–treated samples to BS2 without binder. Δ enrichment represents changes in protein labeling between unstimulated and stimulated cell surfaces, both treated with BS2-H2a. A fold-change cutoff of 2 was applied for basal comparisons, and 0.65 for Δ enrichment analyses. H2a denotes a HER2 affibody.

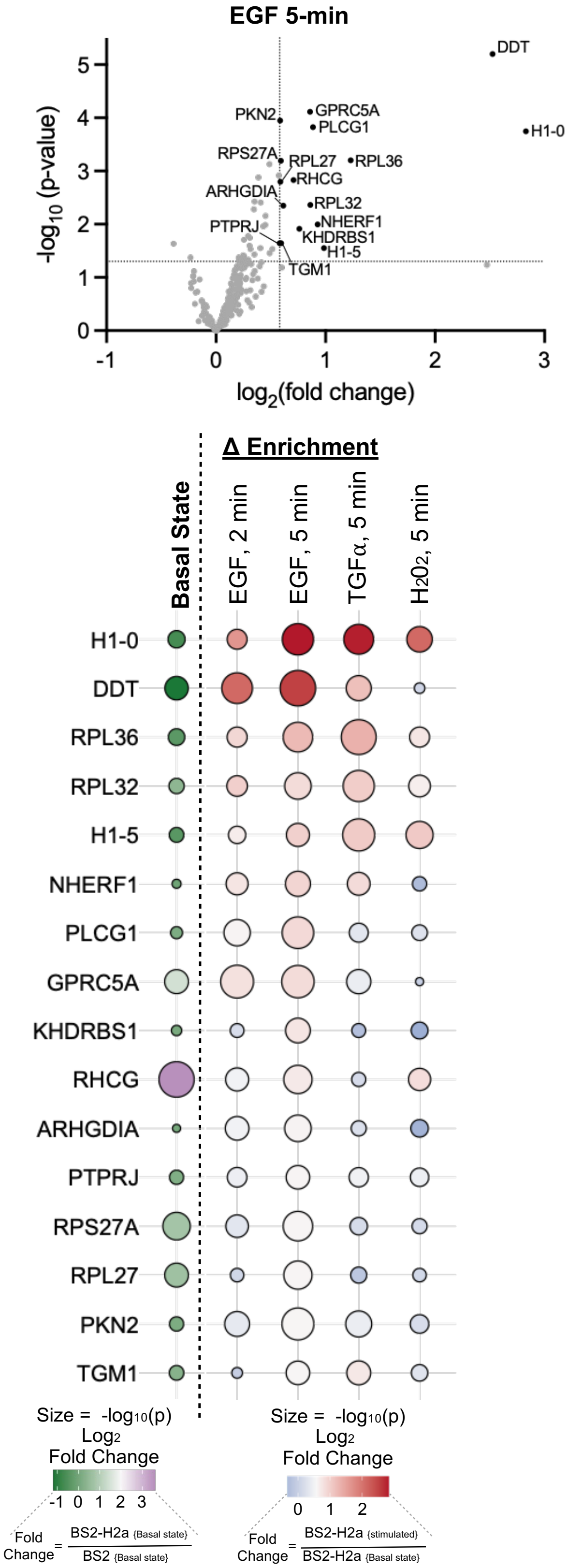


**Supplementary Fig. 62. Volcano plot and a bubble plot of dynamically labeled proteins in the EGF 5-min dataset across stimulation conditions.**

Basal state represents proteins detected on the unstimulated cell surface, comparing BS2-H2a–treated samples to BS2 without binder. Δ enrichment represents changes in protein labeling between unstimulated and stimulated cell surfaces, both treated with BS2-H2a. A fold-change cutoff of 2 was applied for basal comparisons, and 0.65 for Δ enrichment analyses. H2a denotes a HER2 affibody.

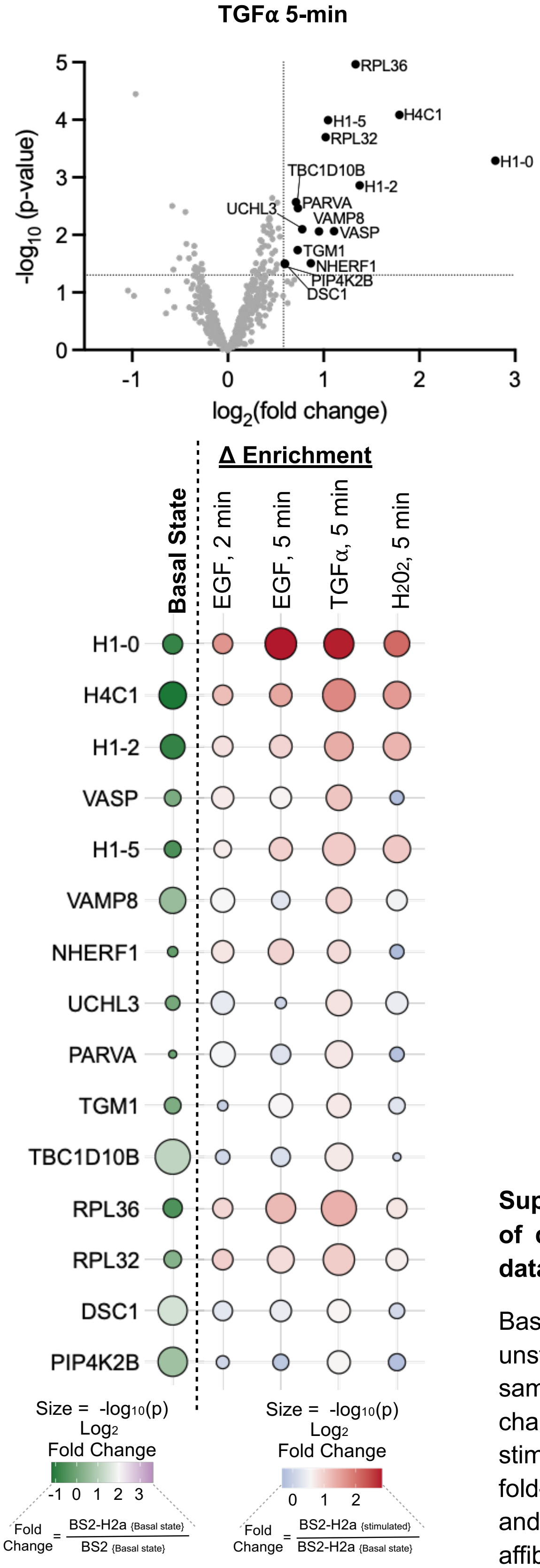


**Supplementary Fig. 63. Volcano plot and a bubble plot of dynamically labeled proteins in the TGFα 5-min dataset across stimulation conditions.**

Basal state represents proteins detected on the unstimulated cell surface, comparing BS2-H2a–treated samples to BS2 without binder. Δ enrichment represents changes in protein labeling between unstimulated and stimulated cell surfaces, both treated with BS2-H2a. A fold-change cutoff of 2 was applied for basal comparisons, and 0.65 for Δ enrichment analyses. H2a denotes a HER2 affibody.

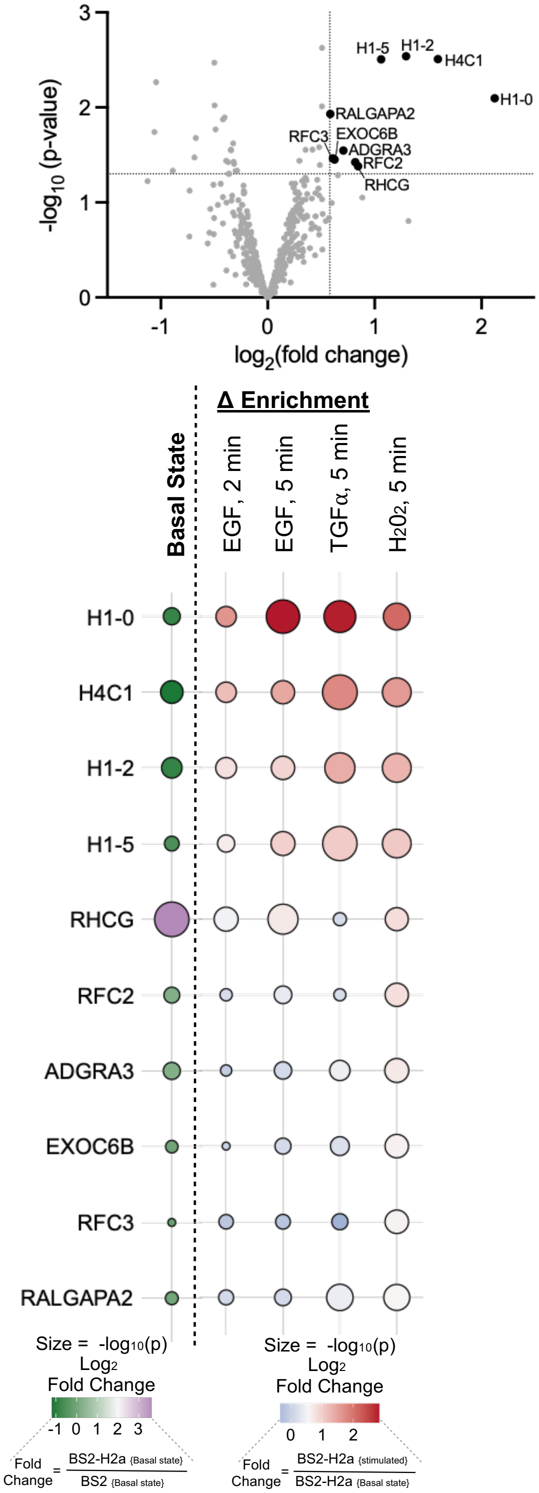


**Supplementary Fig. 64. Volcano plot and a bubble plot of dynamically labeled proteins in the $H_2O_2$ 5-min dataset across stimulation conditions.**

Basal state represents proteins detected on the unstimulated cell surface, comparing BS2-H2a–treated samples to BS2 without binder. Δ enrichment represents changes in protein labeling between unstimulated and stimulated cell surfaces, both treated with BS2-H2a. A fold-change cutoff of 2 was applied for basal comparisons, and 0.65 for Δ enrichment analyses. H2a denotes a HER2 affibody.

| **EGF** | **Extracellular Multimap** |
| --- | --- |
| **5min** | PTPRJ,NHRF1, VASP |
| **60min** | PTPRJ |

| **E2** | **E5** | **H5** | **T5** |
| --- | --- | --- | --- |
| DOPD | H10 | H10 | H10 |
| SSBP | DOPD | H4 | H4 |
| MPI | RL36 | H12 | H12 |
| RAI3 | RL32 | H15 | VASP |
| NHRF1 | H15 | RHCG | H15 |
| VASP | NHRF1 | RFC2 | VAMP8 |
| ELOC | PLCG1 | AGRA3 | NHRF1 |
| PLCG1 | RAI3 | EXC6B | UCHL3 |
| | KHDR1 | RFC3 | PARVA |
| | RHCG | RGPA2 | TGM1 |
| | GDIR1 | | TB10B |
| | PTPRJ | | RL36 |
| | RS27A | | RL32 |
| | RL27 | | DSC1 |
| | PKN2 | | PI42B |
| | TGM1 | | |

| Protein | Genes | Accession # | Protein Description |
| --- | --- | --- | --- |
| NHRF1 | NHERF1 | O14745 | Na(+)/H(+) exchange regulatory cofactor NHE-RF1 |
| PTPRJ | PTPRJ | Q12913 | Receptor-type tyrosine-protein phosphatase eta |
| VASP | VASP | P50552 | Vasodilator-stimulated phosphoprotein |

**Supplementary Fig. 65. Stimulant-specific dynamic HER2 neighbors in A431-HER2 cells**

List of stimulant-specific dynamic HER2 neighbors in A431-HER2 cells. Significantly enriched proteins are from Fig S60. Direct comparison of our dataset with published EGFR eMultimap (*10*) (proteins labeled in green)

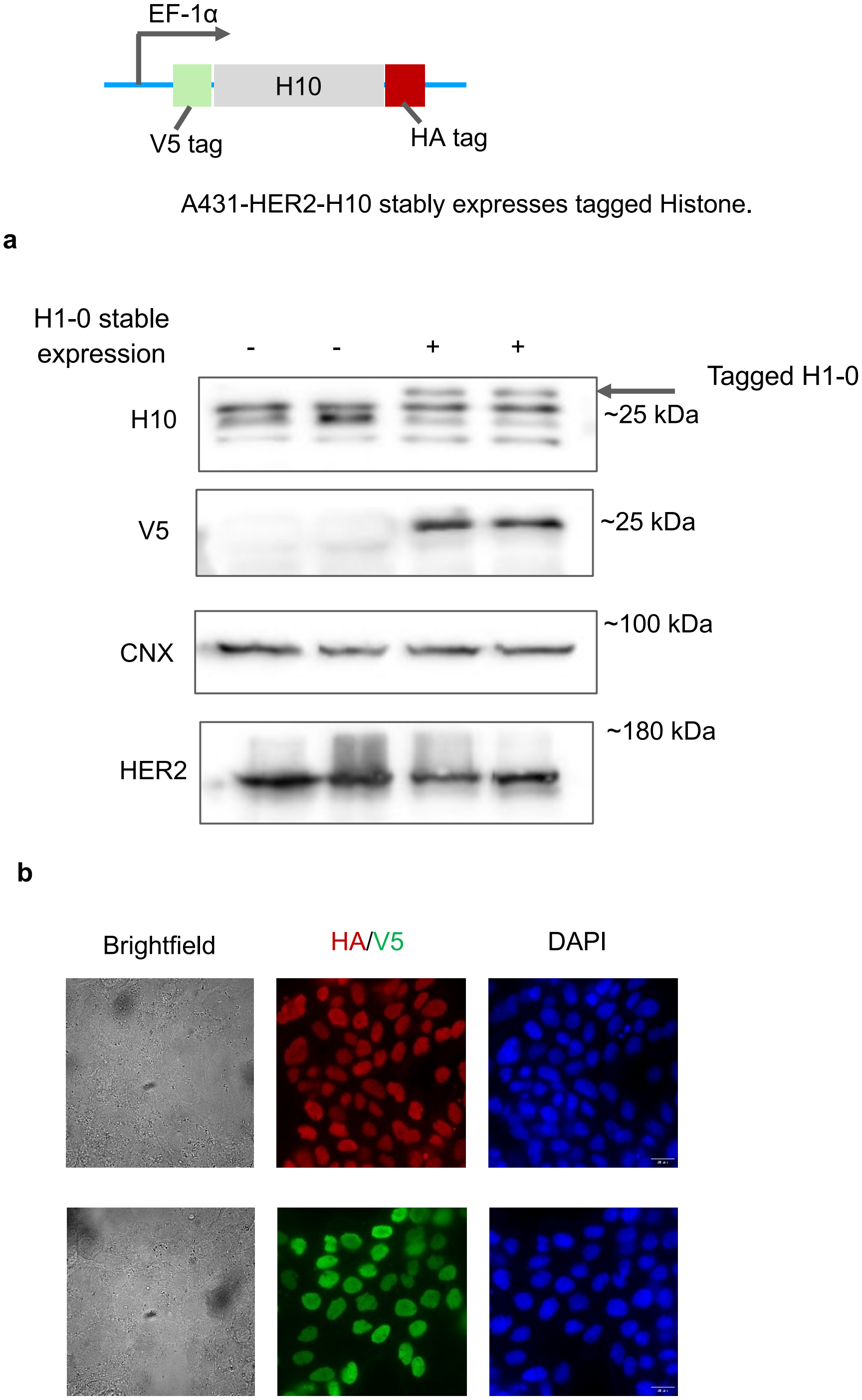


**Supplementary Fig. 66. Characterization of A431-HER2-H1-0 cell line stably expressing dual-tagged H1-0.**
**a**, Western blot comparing the expression of H1-0 between the parent cell line (A431-HER2) and the stable cell line. H10 and V5 blots were run in parallel on the same gel with equal sample loading. **b,** Immunofluorescence imaging of stable cells using anti-HA or anti-V5 antibody post fixation and permeabilization. DAPI is a nuclear marker. Scale bar represents 20 μm.

HA (C-term H10) V5 (N-term H10) Hoechst

TGFα 5min

EGF 5min

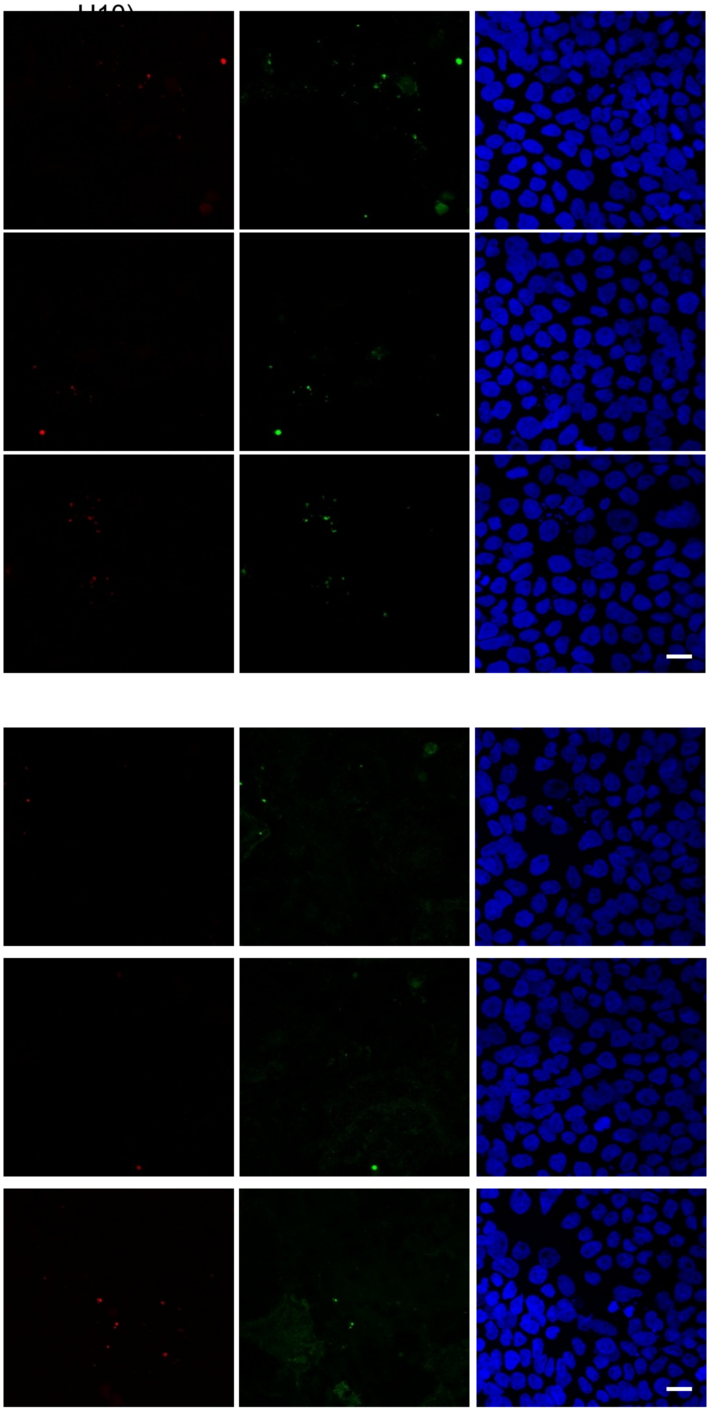

**Supplementary Fig. 67. Confocal imaging of dual-tagged H1-0 in non-permeabilized cells**.

A431-HER2 cells stably expressing V5_H1-0_HA were starved, followed by growth factor stimulation for 5 min. Cells were fixed and stained with anti-HA antibody and anti-V5 antibody without permeabilization, and then imaged in a confocal microscope. Images represent a max-projection of ~15 z planes. Hoechst is a nuclear marker. Scale bar represents 20 μm.

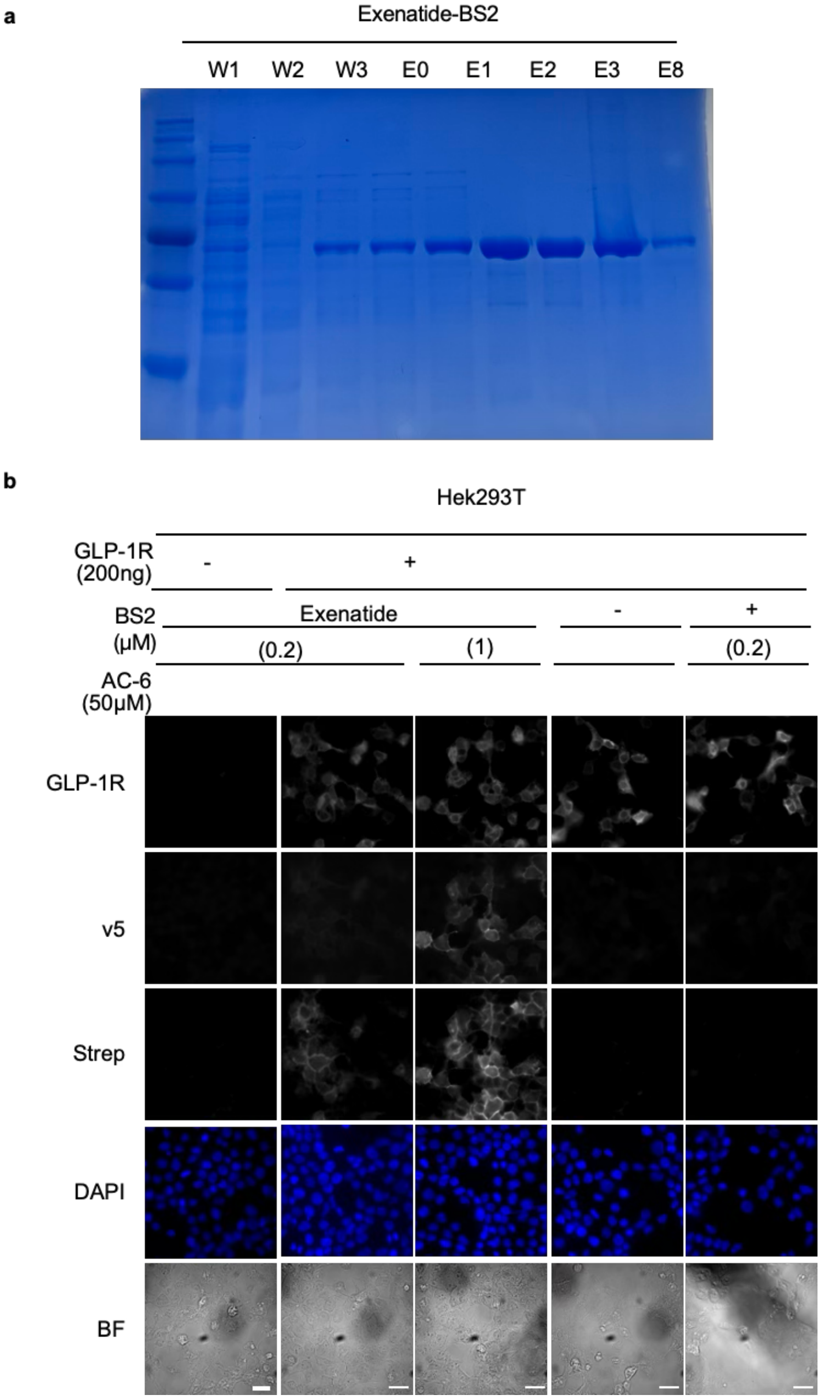



**Supplementary Fig. 68.** GLP1R-specific labeling in HEK293T cells with BS2-exenatide. HEK293T cells, either Wild Type (WT) or transiently expressing cytoplasmic GLP-1R, are treated with the BS2-exenatide at concentrations of 0.1 µM and 1 µM for 10 minutes to evaluate dose-dependent labeling and treated with AC-6 (50 µM) for 20 seconds. Representative images are shown, and the scale bar on brightfield images = 10 µm.

| Vector name | Benchling | Vector name/ | Benchling link |
|---|---|---|---|
| Her2 plasmid #16257 | Addgene | BS2-V5 | BS2-V5 |
| EGFR plasmid #11011 | Addgene-EGFR | H2a-BS2-V5 | H2a-BS2-V5 |
| Her2 Lenti plasmid | Her2-Lenti | H2d-BS2-V5 | H2d-BS2-V5 |
| BS2-cytoplasm | BS2-Cyto | Ed-BS2-V5 | Ed-BS2-V5 |
| BS2-tranmembrane | BS2-tm | Turbo-ID-transmembrane | TurboID-tm |
| APEX2-transmembrane | APEX2-tm | | |
| GLP-1R | Addgene | BS2-Exenatide | BS2-Ex |

**Supplementary Table 3.** List of plasmids used in this work

| Antibodies | Manufacturer | Calatog # | Host | Dilution | Used for |
|---|---|---|---|---|---|
| HER2/ErbB2(29D8) | Cell signaling | #2165: | Rabbit mAb | 1:2000 | IF, WB |
| Anti-EGFR [EP38Y] | Abcam | ab52894 | Rabbit mAb | 1:200 | IF |
| EGFR (D38B1) XP® | Cell signaling | #4267 | Rabbit mAb | 1:1000 | WB |
| Anti-V5 (SV5-Pk1) | Invitrogen | #R960-25 | Mouse mAb | 1:2000 | IF, WB |
| Streptavidin AF-647 | Invitrogen | S21374 | Streptomyces avidinii | 1:2000 | IF |
| Streptavidin HRP | Abcam | ab7403 | | 1:3000 | WB |
| Anti-rabbit AF-488 | Abcam | ab150077 | Goat | 1:1000 | IF |
| Anti-mouse AF-555 | Abcam | ab150114 | Goat | 1:1000 | IF |
| Anti-rabbit IgG, HRP | Cell signaling | #7074 | Goat | 1:1000 | WB |
| Anti-mouse IgG, HRP | Cell signaling | 7076P2 | Rabbit | 1:1000 | WB |
| Anti-Calnexin | Abcam | ab22595 | Rabbit mAb | 1:1000 | WB |
| GAPDH-HRP | Proteintech | HRP60004 | Mouse | 1:2000 | WB |
| Anti-HA-tag | Santa Cruz | sc-7392 | Rabbit mAb | 1:1000 | IF, WB |
| Anti-GLP-1R | Abcam | ab218532 | Rabbit mAb | 1:1000 | IF, WB |
| Anti-human Her2 Trastuzumab-HRP | Leinco | LT1502 | Human | 1:200 | Labeling |
| Calnexin | Abcam | ab22595 | Rabbit mAb | 1:1000 | WB |
| GAPDH | Cell signaling | 2118 | Rabbit mAb | 1:5000 | WB |
| ITGB1 | Proteintech | 125941AP | Rabbit mAb | 1:1000 | WB |
| TFRC | Proteintech | 100842AP | Rabbit mAb | 1:1000 | WB |
| IDH1 | Proteintech | 123321AP | Rabbit mAb | 1:5000 | IF, WB |
| CCT2 | Proteintech | 248961AP | Rabbit mAb | 1:1000 | IF, WB |
| CD44 | Abcam | ab254530 | Mouse mAb | 1:1000 | IF, WB |
| H1-0 | Boster | A08821-1 | Rabbit | 1:1000 | IF, WB |
| Anti-rabbit-Gold-15nm | Ted pella | 17015-5 | Goat | 1:50 | EM |

**Supplementary Table 4.** List of antibodies used in this work

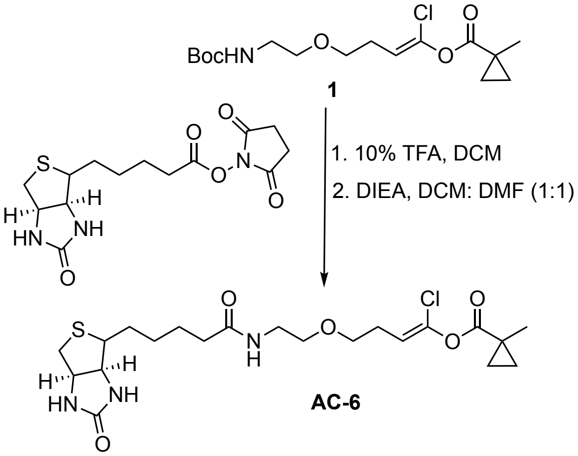


**Supplementary Fig. 69. Synthesis of AC-6.**
Compound **1** from reference (*12*) (208.5 mg, 0.60 mmol, 1.0 equiv) was stirred in 10% TFA in DCM (5 mL) at room temperature for 15 min. After complete Boc deprotection, as confirmed by TLC, the solvent was removed under reduced pressure and the crude residue was dried. The material was redissolved in a 1:1 mixture of DMF (3 mL) and DCM (3 mL). To this solution, biotin–NHS ester (246 mg, 0.720 mmol, 1.2 equiv) was added, followed by DIEA (180 µL, 0.90 mmol, 1.5 equiv). The reaction mixture was stirred at room temperature for 45 min, then diluted with DCM and extracted three times with water containing dilute HCl. The combined organic layers were dried, concentrated, and purified by flash column chromatography to afford **AC-6** (165 mg, 68%) as a colorless oil.
*Rf* = 0.67 (silica; 10% MeOH/DCM).

**$^1$H NMR** (400 MHz, $CDCl_3$) δ = 0.75, 0.76, 0.77, 0.78, 1.27, 1.28, 1.28, 1.35, 1.37, 1.39, 1.57, 1.59, 1.61, 1.61, 1.63, 1.64, 1.66, 1.67, 1.69, 2.16, 2.18, 2.20, 2.65, 2.68, 2.81, 2.83, 2.85, 2.86, 3.07, 3.08, 3.34, 3.35, 3.37, 3.44, 3.45, 3.46, 4.23, 4.25, 4.26, 4.42, 4.43, 4.45, 5.31, 5.33, 5.35, 5.62, 6.46, 6.59, 6.61, 6.62.

**$^{13}$C NMR** (101 MHz, $CDCl_3$) δ = 17.61, 18.63, 19.14, 25.66, 28.05, 28.16, 28.26, 29.70, 35.88, 39.19, 40.57, 55.62, 60.20, 61.82, 68.96, 69.54, 76.73, 77.05, 77.36, 114.94, 135.76, 164.02, 173.23, 173.44.

**HRMS (ESI)**: Calculated for $C_{21}H_{32}ClN_3O_5S$ [$M^+$] 473.1751; found 473.1752.

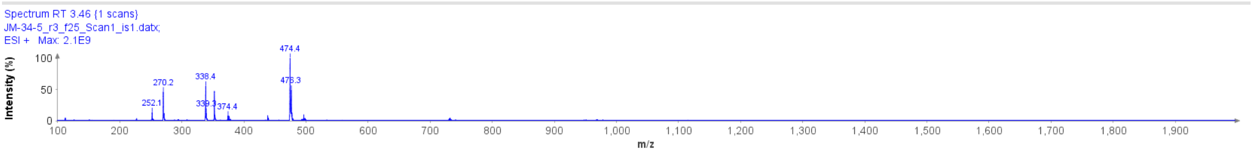

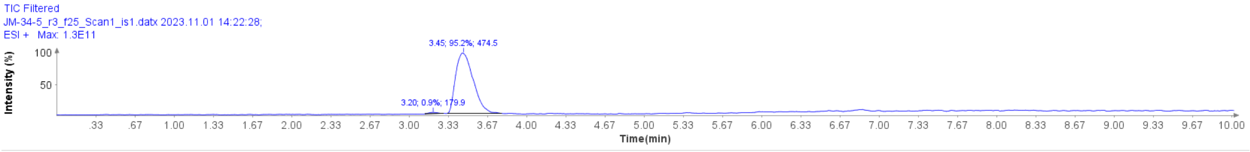


**Supplementary Fig. 70. LC-MS spectrum of AC-6**

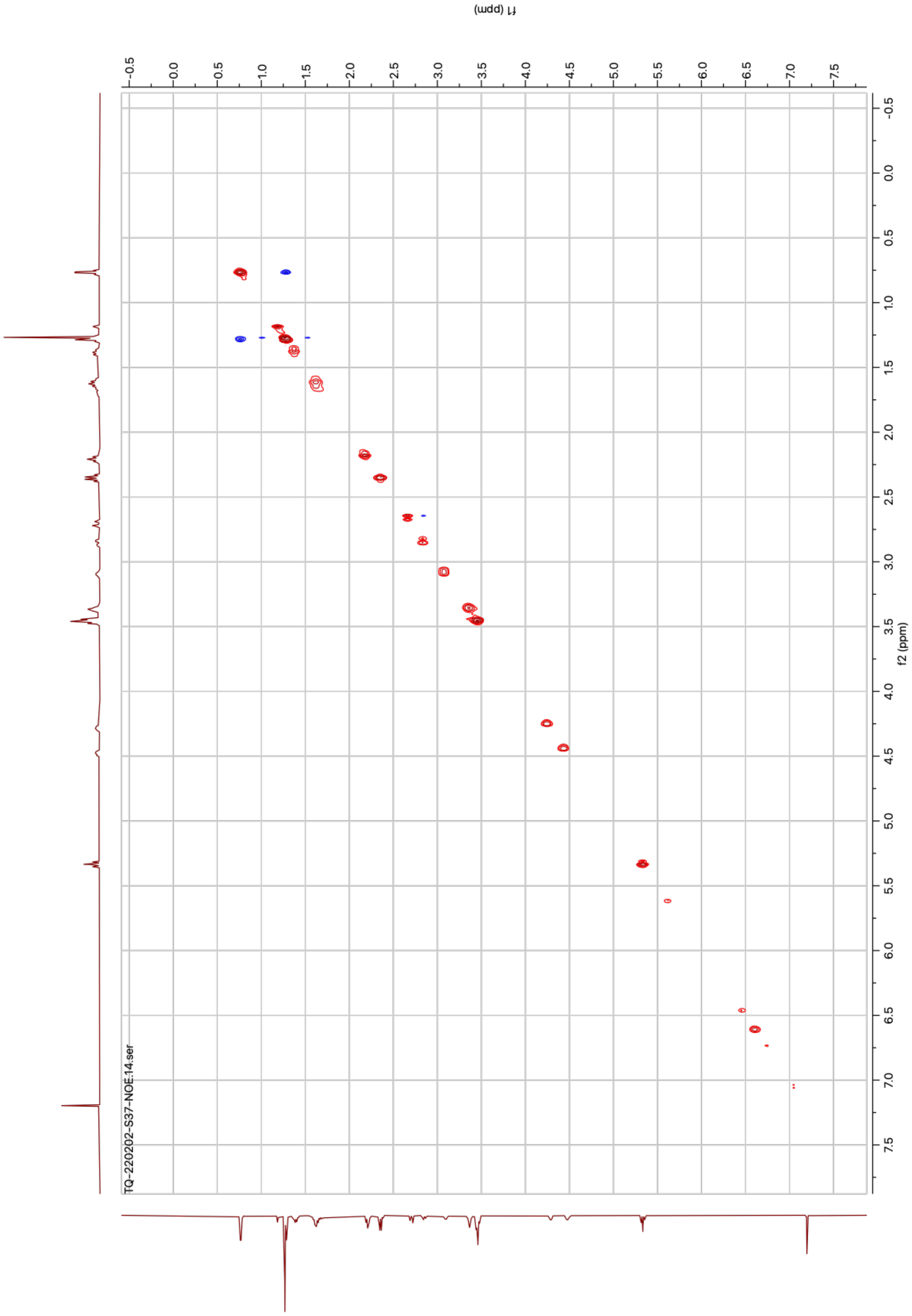


**Supplementary Fig. 71. $^1H$-$^1H$ COSY spectrum of AC-6**

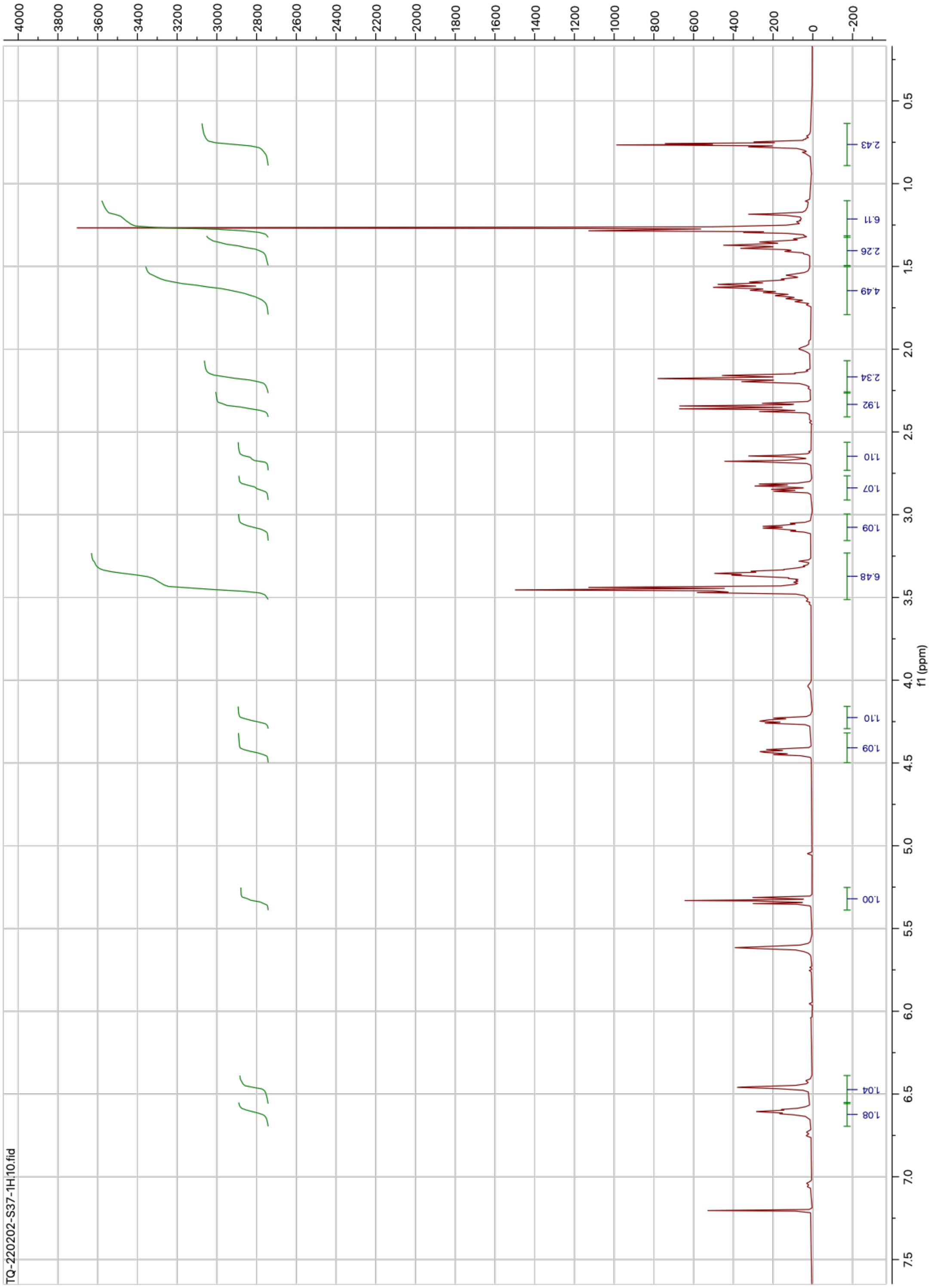


**Supplementary Fig. 72. $^1H$ NMR spectrum of AC-6**

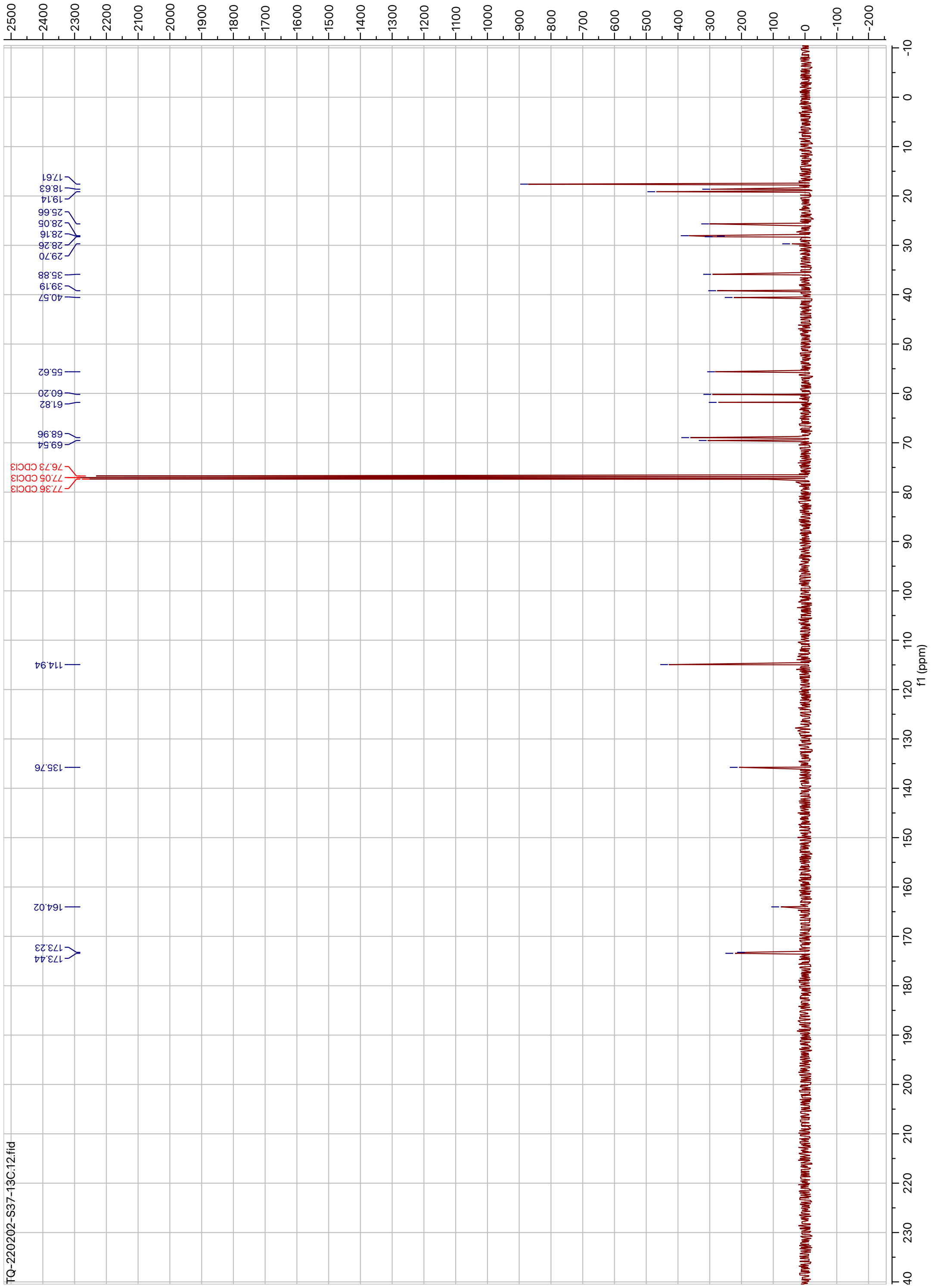


**Supplementary Fig. 73. $^{13}C$ NMR spectrum of AC-6**

### References


1. Z. Vilen, A. E. Reeves, T. R. O’Leary, E. Joeh, N. Kamasawa, M. L. Huang, Cell Surface Engineering Enables Surfaceome Profiling. *ACS Chem. Biol.* **18**, 701–710 (2023).

2. T. Dang, J. Yu, Z. Cao, B. Zhang, S. Li, Y. Xin, L. Yang, R. Lou, M. Zhuang, W. Shui, Endogenous cell membrane interactome mapping for the GLP-1 receptor in different cell types. *Nat Chem Biol* **21**, 256–267 (2025).

3. L. L. Kirkemo, S. K. Elledge, J. Yang, J. R. Byrnes, J. E. Glasgow, R. Blelloch, J. A. Wells, Cell-surface tethered promiscuous biotinylators enable comparative small-scale surface proteomic analysis of human extracellular vesicles and cells. *eLife* **11**, e73982 (2022).

4. S.-Y. Lee, H. Roh, D. Gonzalez-Perez, M. R. Mackey, D. Hoces, C. N. McLaughlin, C. Lin, S. R. Adams, K. Nguyen, K.-Y. Kim, D. J. Luginbuhl, L. Luo, N. D. Udeshi, S. A. Carr, R. A. Hernández-López, M. H. Ellisman, M. Alcalde, A. Y. Ting, Directed evolution of LaccID for cell surface proximity labeling and electron microscopy. *Nat Chem Biol* **21**, 1895–1905 (2025).

5. K. Yamada, R. Shioya, K. Nishino, H. Furihata, A. Hijikata, M. K. Kaneko, Y. Kato, T. Shirai, H. Kosako, T. Sawasaki, Proximity extracellular protein-protein interaction analysis of EGFR using AirID-conjugated fragment of antigen binding. *Nat Commun* **14**, 8301 (2023).

6. D. Peeney, S. Gurung, J. A. Rich, S. Coates-Park, Y. Liu, J. Toor, J. Jones, C. T. Richie, L. M. Jenkins, W. G. Stetler-Stevenson, Mapping Extracellular Protein–Protein Interactions Using Extracellular Proximity Labeling (ePL). *J. Proteome Res.* **23**, 4715–4728 (2024).

7. Z. Zhang, Y. Wang, W. Lu, X. Wang, H. Guo, X. Pan, Z. Liu, Z. Wu, W. Qin, Spatiotemporally resolved mapping of extracellular proteomes via in vivo-compatible TyroID. *Nat Commun* **16**, 2553 (2025).

8. T. G. Bartholow, P. Burroughs, S. K. Elledge, J. R. Byrnes, L. L. Kirkemo, V. Garda, K. K. Leung, J. A. Wells, Site-specific proximity labeling at single residue resolution for identification of protein partners *in vitro* and on cells. Biochemistry [Preprint] (2023). https://doi.org/10.1101/2023.07.27.550738.

9. X. Zhang, Q. Tang, J. Sun, Y. Guo, S. Zhang, S. Liang, P. Dai, X. Chen, Cellular-scale proximity labeling for recording cell spatial organization in mouse tissues. *Sci. Adv.* **9**, eadg6388 (2023).

10. Z. Lin, W. Ngo, Y.-T. Chou, H. Wu, K. J. Susa, Y. Jun, T. G. Bivona, J. A. Doudna, J. A. Wells, Temporal photoproximity labeling of ligand-activated EGFR neighborhoods using MultiMap. *Nat Chem Biol* **22**, 192–204 (2026).

11. H. P. Erickson, Size and Shape of Protein Molecules at the Nanometer Level Determined by Sedimentation, Gel Filtration, and Electron Microscopy. *Biol Proced Online* **11**, 32–51 (2009).

12. S. Pani, T. Qiu, K. Kentala, S.-A. Azizi, B. C. Dickinson, Bioorthogonal masked acylating agents for proximity-dependent RNA labelling. *Nat. Chem.* **16**, 717–726 (2024).
